# Independent origins of convergent scent chemistry in butterflies

**DOI:** 10.64898/2026.12.01.770524

**Authors:** Z. Rebholz, K. Reish, K. Darragh

## Abstract

Distantly related organisms often independently evolve the ability to make the same chemical compounds, but whether such biochemical innovations arise via similar genetic mechanisms remains unclear^1–4^. Insects have repeatedly evolved the ability to produce terpenes, a diverse group of compounds involved in communication and defense, by co-opting primary metabolic enzymes^5–14^. In butterflies, terpene production is widespread, yet the enzymes responsible have only been identified in one species^7^, leaving the evolutionary origins of terpene synthesis across the group unresolved. Here we show that two distinct butterfly lineages have evolved terpene-producing enzymes independently. Although these alternative pathways recruit two distinct primary metabolic enzyme families, enzymes from the two lineages produce many of the same terpenes found naturally across butterflies. By reconstructing and experimentally characterizing ancestral enzymes, we show that both lineages followed similar functional trajectories. Early reconstructed enzymes retained their ancestral activity while producing terpenes, whereas later ancestors exhibited reduced ancestral activity and expanded terpene product diversity. Site-directed mutagenesis reveals that different substitutions reduced ancestral activity in the two lineages, but only in one did these substitutions also enable substantial production of terpene hydrocarbons. Our results show that similar chemical phenotypes can arise through recruitment of different gene families, while similar functional transitions can be driven by distinct amino-acid substitutions, revealing the flexibility of biochemical evolution.

---

Convergent evolution provides an opportunity to better understand the genetic basis of adaptation and the predictability of evolution ^1,2,15–17^. Similar phenotypes can evolve through identical substitutions in the same proteins^18^, different mutations affecting the same genes^19–21^, different genes in the same pathway^22,23^, or entirely distinct gene families^24^. Thus, phenotypic convergence can reflect different degrees of molecular constraint and evolutionary flexibility. Organisms across the tree of life produce diverse chemical compounds that mediate ecological interactions, playing important roles in communication and defense^25,26^. Despite this diversity, the capacity to synthesize similar compounds has evolved repeatedly in distantly related lineages^3,4^. Repeated origins of the same biochemical function provide natural replicates of evolution, revealing whether phenotypic convergence evolves via similar genetic and molecular mechanisms^27–30^.

Terpenes are one of the largest and most structurally diverse classes of chemical compounds, yet this diversity arises from just a small number of precursors through the action of terpene synthase enzymes (TPSs)^31^. In plants, fungi, and bacteria, terpenes are synthesized by canonical terpene synthases^32–34^. In contrast, insects generally lack these canonical enzymes. Instead, they have repeatedly evolved terpene biosynthesis through independent co-option of primary metabolic enzymes (isoprenyl diphosphate synthases, IDSs). Interestingly, different insect lineages have co-opted different IDS families for TPS function, including farnesyl diphosphate synthases (FPPSs) and geranylgeranyl diphosphate synthases (GGPPSs)^5–14^. These repeated evolutionary origins make insects a powerful system for directly testing the repeatability of biochemical innovation.

Among insects, butterflies are a powerful system for studying the evolution of terpene biosynthesis because terpenes are widespread and play crucial roles in both communication and defense (Fig. 1). Despite their ecological importance, the genetic basis of terpene synthesis in butterflies remains largely unknown. Terpene synthases have been described in only a single species, *Heliconius melpomene,* where a specialized (*E*)-β-ocimene synthase produces an anti-aphrodisiac pheromone^7^, leaving the broader evolutionary origins of butterfly terpene synthesis unresolved. Here, we combine comparative genomics, biochemical characterization, ancestral sequence reconstruction, and site-directed mutagenesis to investigate the evolution of terpene biosynthesis across butterflies. We show that different butterfly lineages independently evolved terpene synthesis through the co-option of different ancestral IDS gene families. By resurrecting ancestral enzymes, we show that there is more than one molecular route from an IDS to a terpene synthase, with repeated co-option of the same enzyme superfamily achieved through lineage-specific substitutions.

**Figure 1:**
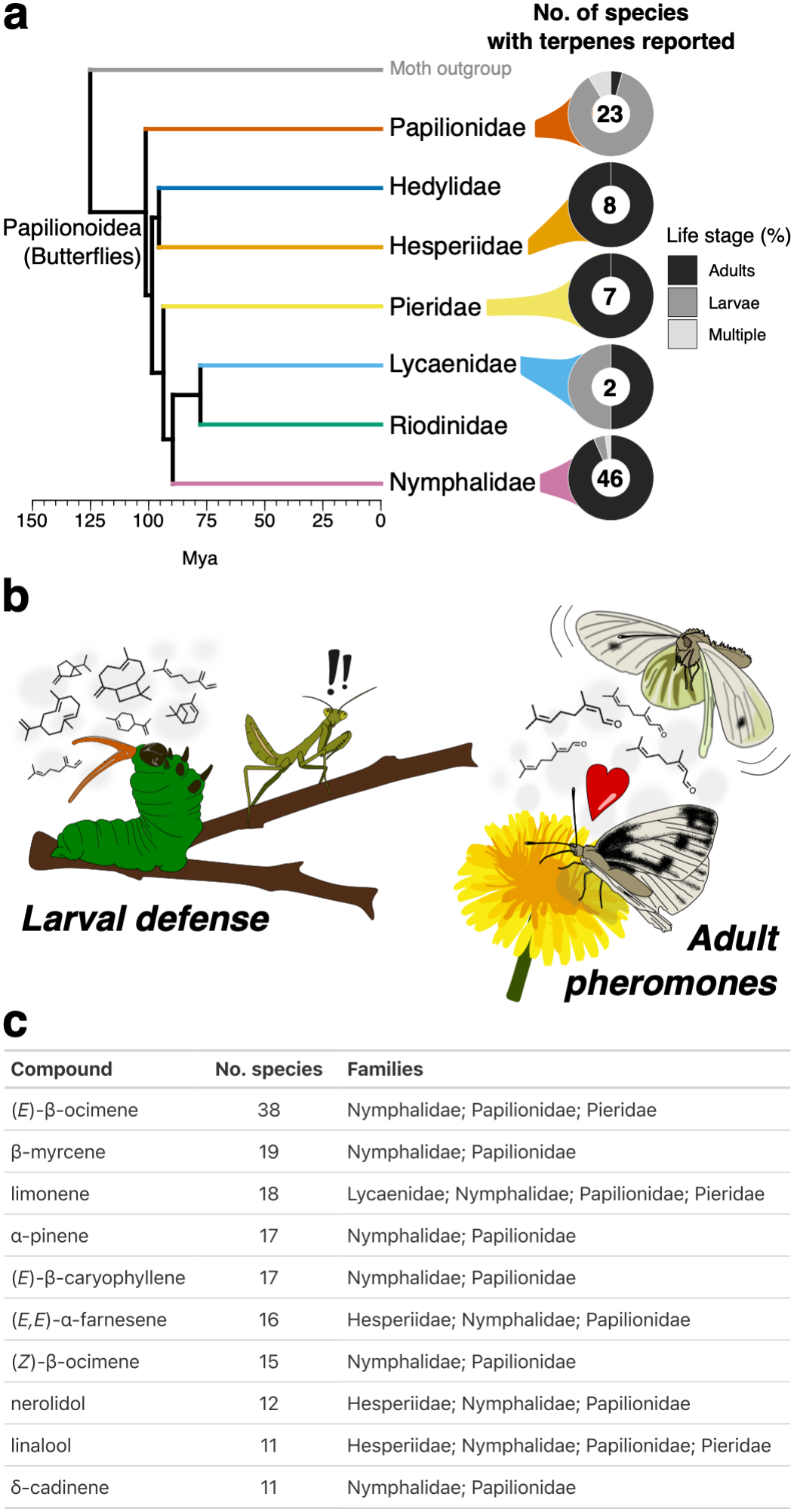
Phylogenetic distribution and biological functions of terpene compounds in butterflies. **a**, Butterfly species with reported terpene compounds mapped onto a dated family-level phylogeny of Papilionoidea^35,36^. Pie charts show the proportion of species with reports from adults, larvae, or multiple life stages. Center labels indicate the total number of species with reports in each family. **b,** Conceptual illustrations of terpene-associated ecological functions. Left, a generalized papilionid caterpillar fending off a predator by releasing repellent terpenes from its osmeterium (an eversible papilionid-specific defensive organ); right, a mating pair of pierid adults with the male engaged in a terpene-mediated chemical display. **c,** The ten most frequently reported compounds, ranked by the number of species in which each was reported.

## Results

### Convergence in terpene chemistry across butterflies

To investigate the extent of terpene emission across butterflies, we searched for literature reports across families. We found terpenes reported in 86 butterfly species, spanning five butterfly families (Fig. 1a, Table S1). We identified reports of 92 terpene compounds, the majority being monoterpenes, sesquiterpenes, and their derivatives. Terpenes are associated with diverse ecological functions, most commonly described as adult sex pheromones or larval defense compounds (Fig. 1b). Reports of larval defense compounds are concentrated in Papilionidae, the sister group to all other butterflies (Fig. 1). In contrast, most reports in Hesperiidae, Nymphalidae and Pieridae are from adults, with some confirmed as mating pheromones with either aphrodisiac or anti-aphrodisiac functions (Fig. 1). These observations indicate that terpenes have been recruited for multiple ecological functions throughout butterfly evolution.

Despite differences in ecological function, there is convergence in the types of terpene compounds produced across butterfly families. Almost one third (29%) of reported terpenes are shared across more than one family. The most frequently reported compound, (*E*)-β-ocimene, was found in 38 species across three families, with other common compounds including limonene, β-myrcene, α-pinene, and (*E*)*-*β-caryophyllene (Fig. 1c). The best-sampled families, Papilionidae and Nymphalidae, represent two distantly related lineages in which terpenes are used primarily for larval defense and adult reproductive communication, respectively. Despite these ecological differences, some terpenes are broadly shared across families (Fig. S1). Conversely, other compounds have so far been reported from only a single family, including several cyclic sesquiterpenes in Papilionidae and monoterpene derivatives in Nymphalidae. Overall, the recurrent use of the same compounds in distantly related butterfly lineages raises the question of whether the terpene-producing enzymes underpinning these phenotypes share a single evolutionary origin or arose independently.

### Gene family expansions reveal two candidate terpene synthase lineages

To determine whether butterfly terpene synthases share a common evolutionary origin or arose through independent recruitment of different primary metabolic IDS families, we annotated FPPS and GGPPS genes in 112 species spanning all seven butterfly families (Table S2). The previously characterized terpene synthases in *Heliconius melpomene* evolved from GGPPS enzymes, while terpene synthases in other insects have either GGPPS or FPPS origins^5–14^. It remains unclear whether the *Heliconius* GGPPS-derived lineage is shared across butterflies.

The two gene families showed contrasting patterns of duplication across butterflies (Fig. 2). In the six sampled butterfly families outside Papilionidae, we identified an expanded, monophyletic GGPPS clade that included the previously characterized *Heliconius* ocimene synthase^7^. In contrast, Papilionidae lacked a comparable GGPPS expansion but exhibited a highly duplicated, monophyletic FPPS clade. The expanded FPPS clade was found in all sampled papilionid species, including *Baronia brevicornis*, the sister species to the remaining Papilionidae, suggesting the expansion occurred early in papilionid evolution. In a broader phylogenetic analysis, the expanded butterfly IDS lineages were distinct from known IDS-derived terpene synthase enzymes in other insect taxa, consistent with independent origins of these expansions in butterflies (Fig. S2). These contrasting expansions suggested that different ancestral IDS families may have been recruited for terpene synthesis in the two major butterfly lineages.

**Figure 2:**
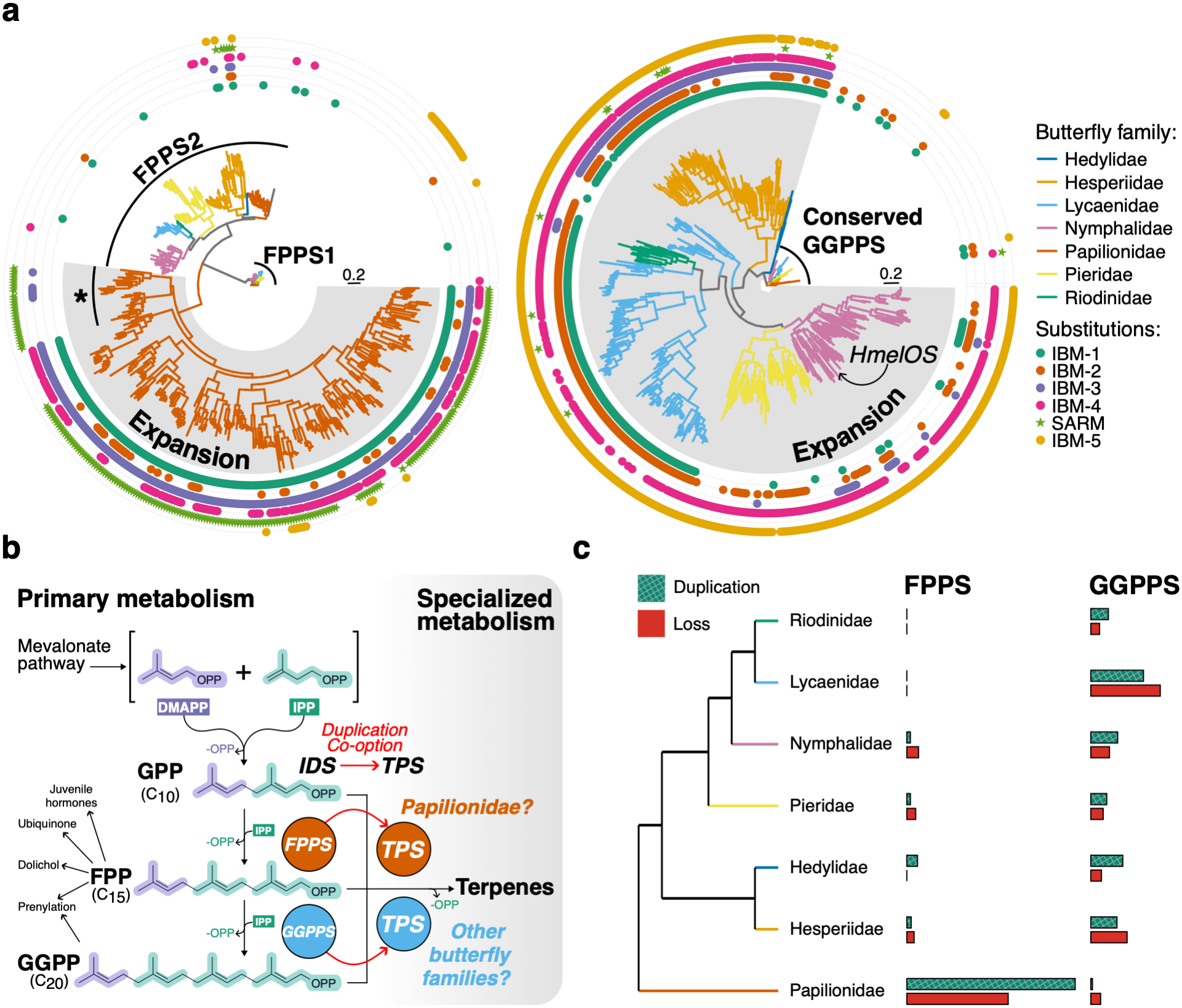
Gene duplication patterns in butterfly genomes suggest two independent origins of terpene biosynthesis. **a**, Maximum likelihood phylogenies of butterfly farnesyl diphosphate synthase (FPPS) and geranylgeranyl diphosphate synthase (GGPPS) protein families from our genome annotations. FPPS and GGPPS trees were rooted using previously characterized FPPS1 and GGPPS sequences of the moth *Choristoneura fumiferana*^37,38^. Branch colors indicate butterfly families, and branch lengths are scaled to amino acid substitutions per site. Highlighted clades indicate lineage-specific protein family expansions with hypothesized terpene synthase function. Circles and stars around the perimeters of phylogenies indicate substitutions in the majority of defined substrate-interacting positions in isopentenyl diphosphate (IPP)-binding motifs (IBMs) and the second aspartate-rich motif (SARM), respectively. Substitutions at these positions are associated with terpene synthase function in insect IDS enzymes^5^. A sister clade within the expanded FPPS lineage exhibited fewer substitutions at these sites and is marked with an asterisk. **b,** Terpene biosynthetic pathway in insects and hypothesized lineage-specific enzyme recruitment in butterflies. **c,** Branch length-normalized duplication (green, hatched) and loss (red) events for FPPS and GGPPS summed within each butterfly family shown as bar charts mapped onto a simplified butterfly phylogeny.

To test whether the contrasting expansions reflected differences in gene-family evolutionary dynamics, we used Computational Analysis of gene Family Evolution (CAFE) to compare models with a single rate of gene gain and loss across butterflies or separate rates in Papilionidae and the remaining families. Analyses supported different rates of gene family evolution between Papilionidae and the other butterfly families for both FPPS (likelihood-ratio test, df=1, *p* < 0.0001; simulation, *p* < 0.01) and GGPPS (likelihood-ratio test, df=1, *p* < 0.01; simulation, *p* < 0.01). The FPPS family showed an approximately fivefold higher rate in Papilionidae than in other families (Table S3). The GGPPS family showed the opposite pattern, with an approximately elevenfold higher rate outside Papilionidae than within (Table S3). Gene tree–species tree reconciliation recovered the same pattern, placing most FPPS duplications within Papilionidae and most GGPPS duplications in the other butterfly families (Fig. 2c, Figs. S3-4).

As gene duplication alone does not necessarily imply functional innovation, we next investigated whether the expanded lineages exhibited molecular signatures consistent with divergence from ancestral IDS function. Selection was significantly relaxed in both expanded clades relative to conserved IDS reference lineages (Table S4). This shift in selection was widespread across the coding sequences, with d_N_/d_S_ generally elevated across codons in the expanded clades (Fig. S5). Furthermore, proteins in both expanded lineages exhibited substitutions at substrate-interacting positions that are conserved among canonical IDS enzymes^5^. However, one clade within the expanded FPPS lineage exhibited fewer substitutions (Fig. 2a). Similar substitutions have previously been associated with the evolution of IDS-derived insect terpene synthases^5^, further supporting these expanded clades as candidate terpene synthase lineages.

Taken together, gene family evolution, selection analysis, and protein substitutions all suggest two origins of terpene synthases in butterflies: an FPPS-derived lineage in Papilionidae and a GGPPS-derived lineage in the other sampled families (Fig. 2b).

### Independent lineages produce overlapping terpenes

To determine whether the expanded FPPS and GGPPS lineages had independently acquired terpene synthase activity, and whether these distinct origins gave rise to similar biochemical functions, we characterized representative enzymes from both candidate terpene synthase clades (Fig. 3a). We expressed representative enzymes from 10 species spanning the five butterfly families with reported terpene emission and assayed their products *in vitro* (Figs. S6-S7). These assays identified 40 previously uncharacterized terpene synthases, including 16 from the FPPS lineage and 24 from the GGPPS lineage, in addition to the previously characterized *H. melpomene* ocimene synthase (see Figs. S8-S50, Tables S5-S47). Most enzymes lacked detectable IDS activity, consistent with specialization for terpene synthesis. However, enzymes from the sister clade to the specialized FPPS-derived TPS clade in papilionids (Fig. 2a) exhibited IDS activity while also producing simple terpene products, revealing extant proteins with both IDS and TPS activities. These results establish TPS activity in representatives of both candidate lineages and are consistent with their independent recruitment from FPPS and GGPPS ancestors.

**Figure 3:**
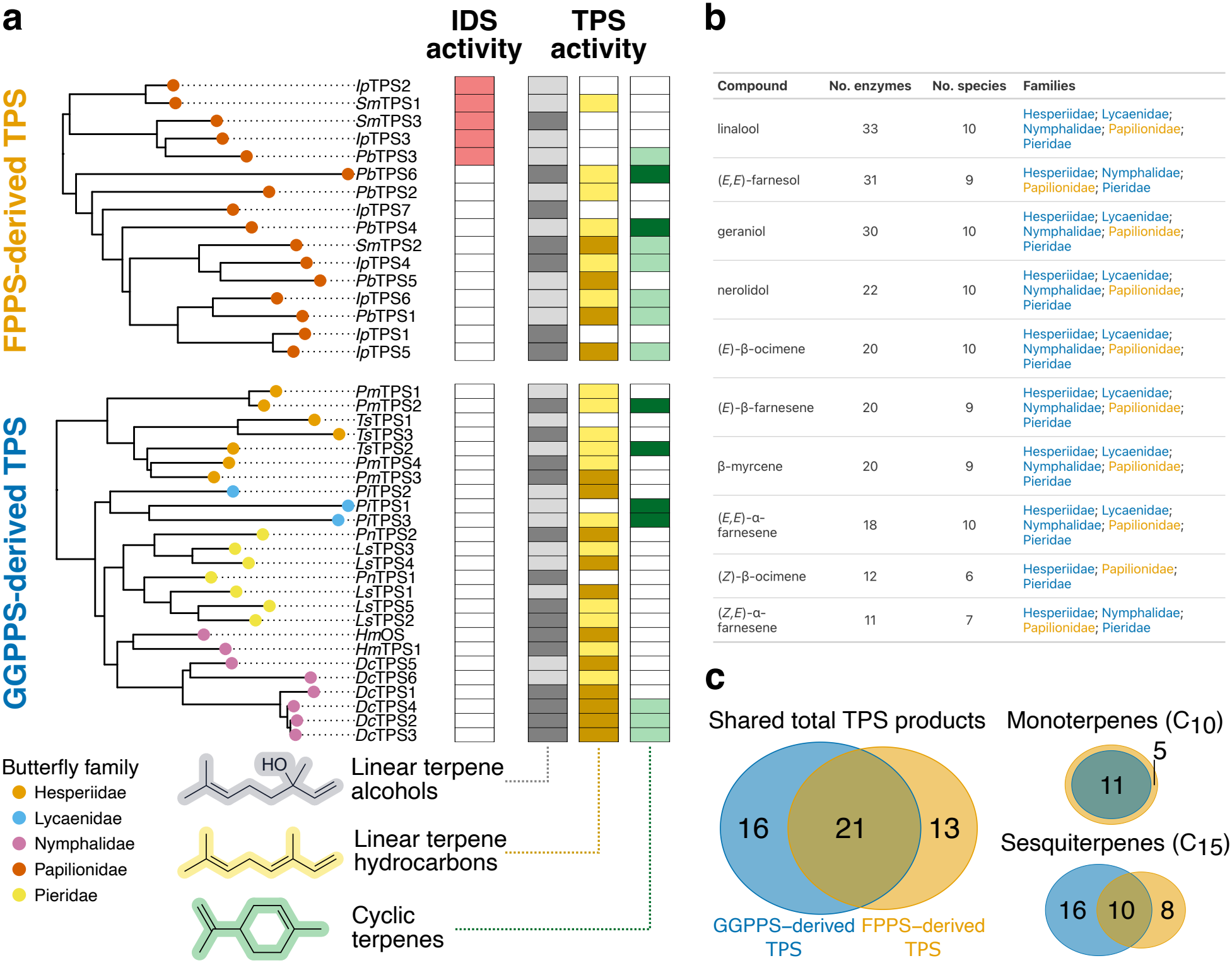
Terpene synthase activity and convergent chemistry of butterfly FPPS- and GGPPS-derived enzymes. **a**, Isoprenyl diphosphate synthase (IDS) and terpene synthase (TPS) activity of characterized proteins (see Table S49 for details of each protein). Phylogenies show relationships among the assayed proteins, and tip symbols are colored to indicate butterfly family. The IDS activity column shows the presence or absence of any type of detectable IDS activity for each enzyme. TPS activity columns show the production of linear alcohols, linear hydrocarbons, and cyclic compounds. The structures of linalool, ocimene, and limonene are shown as examples of each respective product category. Product abundance is summarized as the summed mean abundance of different product types in monoterpene and sesquiterpene synthase assays. Dark shading in the TPS columns indicates a high summed abundance of compounds in that product category (*≥* 500 ng). White boxes denote product/activity absence. A full heatmap is found in Supplementary Figure S52, and results from individual assays can be found in Supplementary Figures S8-S50 and Tables S5-47. **b,** The ten most common terpene synthase products, ranked by the number of enzymes producing each compound. **c,** Products detected in FPPS-derived enzymes, GGPPS-derived enzymes, or both.

Despite these distinct evolutionary origins, the two terpene synthase lineages converged in product chemistry (Fig. 3a, Fig. S51). All enzymes produced linear terpene alcohols, with most also producing linear terpene hydrocarbons. Both lineages also contained enzymes that produced cyclic mono- and sesquiterpenes, including limonene and (*E*)-β-caryophyllene (Fig. S52). Across the characterized enzymes, the two lineages shared 21 terpene products, including eight of the ten most frequently reported compounds in our phenotypic dataset (Figs. 1c, 3b, c). Convergence extended to product stereochemistry, with all eighteen nerolidol-producing enzymes specifically producing (*S*)-nerolidol, regardless of protein lineage, whereas linalool stereochemistry was more varied (Fig. S53). However, some products were detected only among enzymes sampled from one lineage. For example, δ-cadinol was detected only from a GGPPS-derived TPS (*Polyommatus icarus* TPS3), whereas germacrene B was detected only from an FPPS-derived TPS (*Papilio bianor* TPS6). Despite these differences, the independent recruitment of distinct ancestral IDS families has given rise to terpene synthases with extensively overlapping biosynthetic capacities.

The combination of shared and lineage-restricted enzyme products resembles the patterns observed in the phenotypic dataset. At the species level, products of many characterized enzymes corresponded to terpenes reported from the same species (Table S48). For example, the GGPPS-derived *Leptidea sinapis* TPS1 was a highly specific ocimene synthase *in vitro* (Fig. S23, Table S20), consistent with reports of this volatile from females^39^. Likewise, FPPS-derived enzymes from *Papilio bianor* and *Sericinus montela* produced compounds found in their larval osmeterial defense secretions^40,41^. However, this correspondence between enzyme products and organismal chemistry was not universal. For example, *Pieris napi* uses citral as a male sex pheromone^42^, yet its two GGPPS-derived TPSs primarily produced linalool and ocimene, with only traces of the citral precursor geraniol (Figs. S34-S35, Tables S31-S32). These discrepancies may reflect either context-dependent enzyme activity or alternative biosynthetic routes. Nevertheless, our results reveal that many of the same terpene compounds found across butterflies can be synthesized by enzymes recruited from different primary metabolic gene families.

### Ancestral sequence reconstructions demonstrate convergent functional trajectories

To determine whether convergence in product chemistry was accompanied by similar functional evolutionary trajectories, we reconstructed and experimentally characterized ancestral enzymes from both lineages (Fig. 4). The proteins corresponding to the inferred most recent common ancestors of the FPPS- and GGPPS-derived expansions (nodes F1 and G1, respectively; Fig. 4a, b) demonstrated both IDS and terpene synthase activity. Both F1 and G1 retained IDS activity associated with their respective ancestral IDS families and produced linear terpene alcohols (Fig. 4c, d, Figs. S54-55, Tables S50-51). Their TPS product profiles overlapped and resembled those of extant papilionid enzymes in the FPPS-derived bifunctional clade (Fig. 3a, Fig. 4c, d). In terpene synthase assays, the reconstructed proteins both produced linalool and geraniol from GPP and farnesol from FPP. However, nerolidol was only detected from assays with the G1 ancestor protein. These results are consistent with a model in which terpene synthase activity coexisted with ancestral IDS activity before specialization in terpene synthase function in later ancestors.

**Figure 4.**
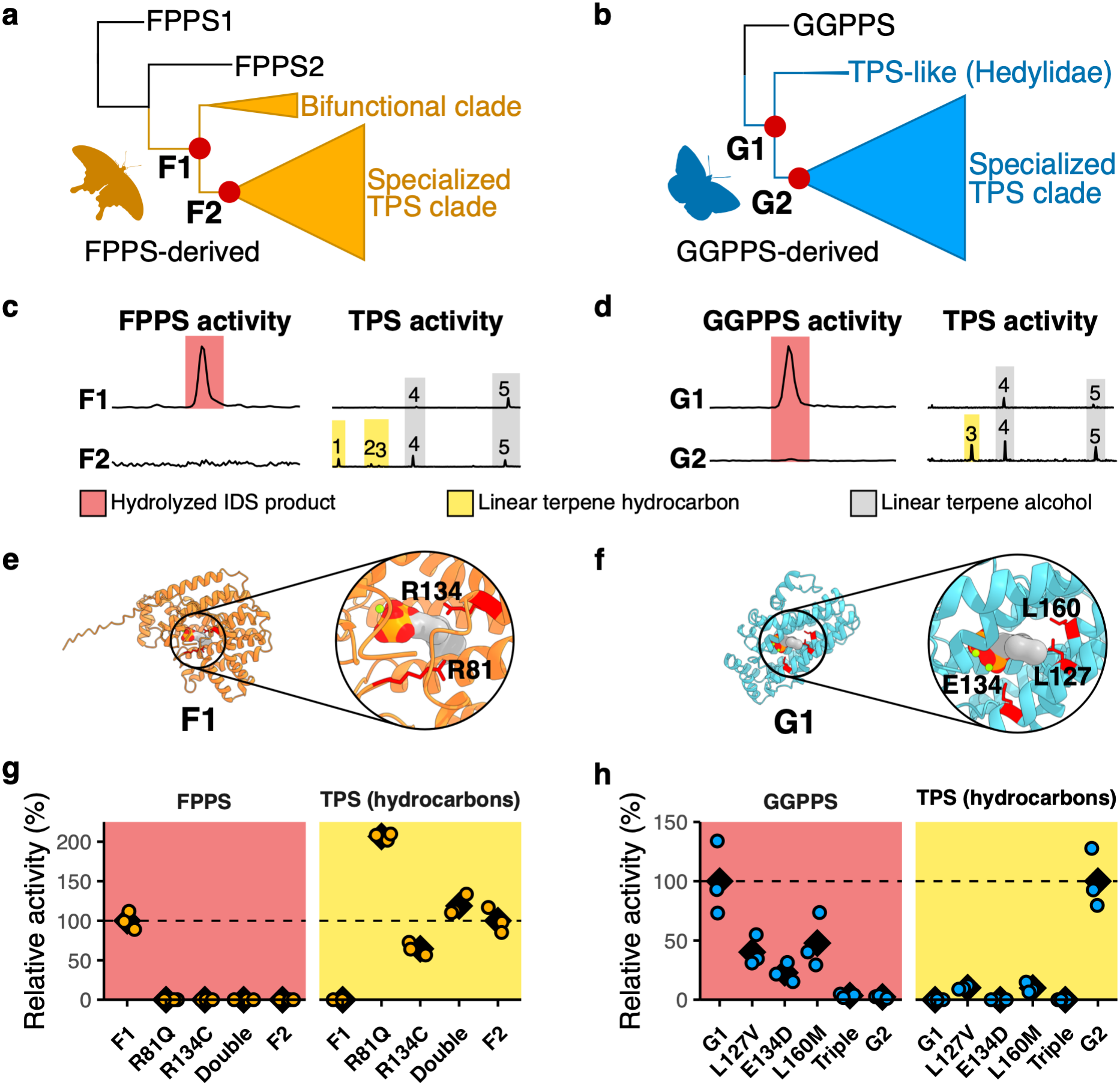
Characterization and mutagenesis of ancestral sequence reconstructions in each terpene synthase lineage. **a,b**, Simplified phylogenies based on the trees in Fig. 2 of farnesyl diphosphate synthase (FPPS)-derived and geranylgeranyl diphosphate synthase (GGPPS)-derived terpene synthase (TPS) lineages showing the nodes selected for ancestral sequence reconstruction. **c,d,** Representative gas chromatography-mass spectrometry (GC-MS) chromatograms of assays for FPPS or GGPPS and monoterpene synthase activities for ancestral proteins. Chromatograms represent the relative abundance of the 93 m/z ion in GC-MS analysis. Shading denotes peaks corresponding to hydrolyzed isoprenyl diphosphate products in FPPS or GGPPS assays (pink) and terpene alcohols (yellow) or hydrocarbons (gray) in TPS assays. FPPS and GGPPS assays contained isopentenyl diphosphate (IPP) and geranyl diphosphate (GPP) or farnesyl diphosphate (FPP), respectively. Displayed TPS assays included GPP and IPP. Quantified assay products are found in Tables S50-60. Numbers identify products: 1, β-myrcene; 2, (*Z*)-β-ocimene; 3, (*E*)-β-ocimene; 4, linalool; 5, geraniol. **e,f,** Residues targeted by mutagenesis (red, labeled) mapped onto predicted structural models for F1 and G1. Models are shown in complex with GPP and two magnesium ions (green spheres). **g,h,** Relative production of FPP or GGPP and monoterpene hydrocarbons from assays with ancestral proteins and mutants. Abundance is shown relative to mean ancestral product from non-mutant F1 or G1, respectively, in isoprenyl diphosphate synthase (IDS) assays and to mean derived monoterpene hydrocarbon production from F2 or G2 in TPS assays. Points show replicate measurements; black diamonds mark means. Dashed lines indicate 100% of the reference ancestor activity for each assay.

We next assayed reconstructed proteins for later nodes representing ancestors of sampled enzymes with specialized TPS activity (nodes F2 and G2; Fig. 4a, b). Under assay conditions, the predicted F2 ancestor had no detectable FPPS activity, whereas only trace GGPPS activity was detected in G2 (Fig. 4c, d, Figs. S54-55, Tables S52-53). F2 and G2 ancestors had broader TPS product repertoires relative to F1 and G1, including hydrocarbons as well as the alcohols observed in assays with the earlier ancestors. Alcohol formation is consistent with termination of the TPS carbocation intermediate by water capture, whereas hydrocarbon formation suggests termination by deprotonation^43^. Thus, despite their distinct ancestral functions, both lineages underwent similar transitions from enzymes retaining IDS and terpene-forming activities to specialized terpene synthases with expanded product repertoires.

### Different molecular changes underlie parallel functional transitions

We next asked whether these parallel functional transitions were associated with changes at equivalent amino acid positions in the two independently recruited enzymes. Both FPPS and GGPPS gene families belong to the IDS enzyme superfamily. Therefore, despite carrying out distinct ancestral biochemical functions, they share structural homology, allowing us to compare amino acid substitutions across the two origins. We compared the sequences of the reconstructed proteins to elucidate the molecular changes underlying the observed functional shifts. The reconstructed sequences of F1 and F2 differed at only 13 aligned positions, whereas G1 and G2 differed at 35 positions. When mapped onto predicted structural models of the reconstructed proteins, only two and three of these substitutions were in the F1 and 2 and G1 and 2 active sites, respectively (Fig. 4e, f). These substitutions differed in their positions relative to the predicted substrate (GPP) binding site (Fig. 4e, f). Furthermore, the positions targeted for mutagenesis in each lineage were invariant in the other.

In the FPPS-derived lineage, we identified R81Q in IPP-binding motif 1 and R134C in IPP-binding motif 3. Both substitutions replaced positively charged arginine residues at positions implicated in IPP phosphate-moiety binding and recognition in conserved IDS enzymes^5^. Uncharged residues at the corresponding positions occurred in all characterized FPPS-derived proteins with specialized terpene synthase function, but not in canonical sequences or terpene synthases that retain IDS activity. Introducing 81Q and 134C into the bifunctional F1 ancestor, both alone and in combination, abolished detectable FPPS activity and enabled the formation of terpene hydrocarbons (Fig. 4g, Fig. S54, Table S54-S56). These experiments indicate that either substitution is sufficient to both abolish detectable FPPS activity and enable hydrocarbon formation, recapitulating the activity of the F2 ancestor. Similar substitutions at one or both positions occur in independently evolved FPPS-derived TPS enzymes from Coleoptera, Diptera, and Hemiptera^5,10^, suggesting that these positions may be important for the recruitment of FPPS-derived enzymes for terpene synthase function.

In the GGPPS-derived lineage, we identified L127V, E134D and L160M at positions predicted to lie in or near the active site (Fig. 4f). L160 lies at a position in IPP-binding motif 4 previously predicted to interact with the prenyl moiety of IPP in functionally conserved IDS enzymes^5^. Substitutions at L127 and L160 were present in most of the characterized GGPPS enzymes (24 and 23 of 25, respectively), but not in enzymes with inferred or known canonical function. Unlike in the FPPS lineage, none of the tested individual substitutions reproduced the activity of G2. All three substitutions together reduced ancestral IDS activity to trace amounts but failed to reproduce the hydrocarbon production of the G2 ancestor (Fig. 4h, Fig. S55, Table S57). Individual mutations varied in their effect on enzymatic activity, with L127V and L160M resulting in trace hydrocarbon production (Fig. S55, Table S58-S60). None of the tested substitutions reproduced both the reduction in ancestral IDS activity and the expanded hydrocarbon production observed in G2, highlighting the complexity of the molecular basis of functional shifts in the GGPPS lineage. These results suggest that reduction of ancestral function in the GGPPS-derived lineage resulted from a combination of multiple substitutions. Thus, although both lineages evolved reduced ancestral IDS activity and expanded terpene chemistry, the tested substitutions revealed different relationships between these functional changes.

## Conclusion

A central question in evolutionary biology is whether similar but evolutionarily independent traits arise through predictable mechanisms^1,2,16,17^. Chemical convergence provides striking examples of evolutionary flexibility, whereby different genetic mechanisms can result in the evolution of similar phenotypes^28,29^. For example, plants and insects biosynthesize terpenes using distinct gene families^3^. Within insects, however, terpene synthesis has repeatedly evolved via the co-option of different IDS genes^5–14^. Our results extend this pattern by showing that, even within a single insect radiation, different ancestral IDS families can independently give rise to terpene synthases with overlapping product repertoires. The repeated recruitment of IDS enzymes suggests that their shared catalytic properties may facilitate the evolution of terpene biosynthesis, even when the specific genes recruited differ. Although the contributions of individual enzymes to chemical signals and defenses *in vivo* remain to be tested, these findings reveal considerable flexibility in the genetic underpinnings of convergent biochemical functions.

Despite this genetic flexibility, the independently evolved terpene synthase lineages followed similar functional trajectories. Using ancestral reconstructions, we found that both lineages passed through a bifunctional stage in which enzymes retained ancestral IDS activity while producing terpenes, followed by a marked reduction in ancestral activity and an expansion of terpene product diversity. In contrast to the independent evolution of disulfide-forming enzymes in flowers involving shared amino acid substitutions across parallel gene recruitments^30^, the substitutions associated with these transitions differed between butterfly terpene synthase lineages. In the FPPS-derived lineage, we identified two individual substitutions that alone were sufficient to abolish detectable ancestral activity and enable terpene hydrocarbon production. In contrast, in the GGPPS lineage, a combination of three substitutions reduced ancestral activity to trace levels without recapitulating the expanded terpene hydrocarbon production of the derived ancestor. Thus, the reduction of ancestral activity and the diversification of terpene chemistry can be uncoupled, even when these changes distinguish successive reconstructed ancestors. Overall, we found that the origin of terpene synthesis converged in the enzyme superfamily recruited (IDS) and in the functional trajectory followed, but not the specific gene family or substitutions. Therefore, our findings highlight that the repeatability of evolution can vary depending on the level at which it is measured.

## Methods

### Phenotypic data

To identify butterfly species that produce terpenes, we searched Pherobase, a database of chemical compounds produced by insects^1^. In addition, we conducted a literature search on October 23, 2025 on the Web of Science Core Collection using the search terms (“butterfl*”) and (“terpen*” or “scent” or “olfactory” or “pheromone”), resulting in 514 articles in English. We excluded the following terms to remove results focusing on plant terpene synthesis: “Citation Topics Micro: 3.32.54 Insect-Plant Interactions or 3.62.612 Pollination or 2.1.40 Total Synthesis” and “Citation Topics Macro: 3.40 Forestry.” We screened the titles and abstracts of the remaining 296 articles and removed 256 studies that did not contain information on butterfly terpene production. We also used the terpene section of a review on butterfly scent chemistry to identify additional studies^2^. We searched the full texts for species, life stage, and function of terpene production (Table S1).

To determine patterns in the properties of shared and lineage-specific compounds composing chemical phenotypes reported in the two best-represented families in our literature search, Papilionidae and Nymphalidae, we used the R package CHEMODIV (v0.3.1)^3^. The presence and absence of compounds for each species were converted to a binary table. A chemical similarity network of reported compounds was generated from an NPClassifier similarity matrix with a node-connecting edge similarity score cutoff of 0.6. To show numbers of shared and family-restricted compounds, Venn diagrams were created using the R package VennDiagram (v1.8.2)^4^.

### Gene family annotations

Reference genomes were obtained from the NCBI genome repository (Table S2)^5^. Existing annotations from NCBI and Darwin Tree of Life Project were searched for FPPS and GGPPS sequences using tblastn^6^ with either the *Drosophila melanogaster* FPPS (NP_477380.1) or GGPPS (AAC05595.1). We also generated new annotations using Helixer (v0.3.5) with invertebrate models^7^. Again, resulting sequences were searched using tblastn^6^. We combined all identified FPPS and GGPPS sequences across annotations and verified their identity using tblastn with the NCBI database^5,6^. To remove putative pseudogenes from the dataset, we further filtered the data by size: 200-450 amino acids for GGPPS-type sequences, and 250-550 amino acids for FPPS-type sequences. We also filtered for sequences containing complete protein domains with both characteristic aspartate-rich regions using the NCBI conserved domain search^8^. For genes that appeared in more than one annotation version, we chose the most complete gene. For species that were missing a “conserved” GGPPS or FPPS copy, we curated their annotations using Exonerate (v2.4.0)^9^.

For all species targeted for enzyme functional characterization, we manually curated their gene family annotations using Exonerate^9^. For *Papilio bianor*, we noticed that many of the FPPS coding sequences were uncharacteristically long, potentially indicating that they were misannotated. To investigate this, we used already published RNA-seq data for larvae to improve the annotation (Bioproject PRJNA728516: SRR14478729, SRR14478730, SRR14478731, SRR14478732, SRR14478733, SRR14478734)^10,11^. We used Trimmomatic (v0.39) for quality control and trimming^12^, mapped the reads to the *P. bianor* genome using STAR (v2.7.11a) with 2pass^13^, and used StringTie (v2.2.3)^14^ to assemble transcripts. We confirmed that the long coding sequences were misannotated fusions of multiple genes and corrected this in our final dataset.

### Phylogenetic analyses

GGPPS and FPPS-like proteins were aligned with outgroup FPPS and GGPPS sequences from the moth *Choristoneura fumiferana* (FPPS1, AAY33486.1; FPPS2, AAY33485.1; GGPPS, AGW99945.1) using MAFFT (v7.49) set to the L-INS-i algorithm and the BLOSUM62 scoring matrix^15–17^. Alignments were trimmed using trimAl (v1.5.0)^18^ with a gap threshold parameter of 0.6. Maximum likelihood phylogenies were inferred using IQ-TREE (v3.0.1) with substitution models selected automatically by ModelFinder and UFBoot2 used to estimate branch support values (n=10,000)^19–21^. The substitution models JTT+F+I+R8 and JTT+F+R9 were used to infer the FPPS and GGPPS trees, respectively. For downstream analyses, the FPPS tree was rooted to a *C. fumiferana* FPPS1 outgroup, and the GGPPS tree was rooted to a *C. fumiferana* GGPPS outgroup using the R package ape^22^. To map substitutions to the predicted IPP-binding positions of conserved IDS enzyme motifs onto the phylogenies, the IPP-binding motifs 1-5 and second aspartate motif sequences were extracted from protein alignments and position identities were compared to their previously defined regular expression in canonical IDS enzymes^23^. For plotting, motifs were considered to contain substitutions if a majority of IPP-associated residue identities in each motif differed from the regular expression. Motifs with substitutions were mapped onto the phylogenies using ggtreeExtra (v1.10.0).

We inferred a species-level phylogeny using the BUSCO_phylogenomics workflow (available at https://github.com/jamiemcg/BUSCO_phylogenomics) and ASTRAL4^24^. BUSCO orthologs were identified in each genome using BUSCO (v5.7.1)^25^ with the Lepidoptera-specific OrthoDB v10 dataset (lepidoptera_odb10)^26^. BUSCO loci were processed using the BUSCO_phylogenomics pipeline, and gene trees for single-copy loci were inferred with IQ-TREE^27^. The resulting gene trees were used to infer a coalescent-based species tree with ASTRAL4 (v1.23.4.6). The species tree was rooted using the moth species, *Choristoneura fumiferana*. Divergence times were estimated on the ASTRAL4 phylogeny using minimum and maximum age constraints based on Kawahara *et al.*^28^ with an additional deep-node constraint approximating divergence from the moth outgroup based on the estimated most recent common ancestor of Apoditrysia^29^. Divergence-time estimation was performed using penalized-likelihood in the chronos function of ape (v5.8.1) in R^22^. The calibration set included the following 13 node constraints spanning Lepidoptera and butterfly clades: Apoditrysia, Papilionoidea, Papilionidae, Papilionoidea excluding Papilionidae, Hedylidae + Hesperiidae, Hesperiidae, Pieridae + Riodinidae + Lycaenidae + Nymphalidae, Pieridae, Riodinidae + Lycaenidae + Nymphalidae, Riodinidae + Lycaenidae, Nymphalidae, Heliconiinae, Papilioninae.

FPPS and GGPPS phylogenies with characterized terpene synthases (TPSs) from other insect orders were inferred using the same methods as butterfly sequence phylogenies for alignment, trimming, and phylogenetic analysis (see above for methods) (Table S61). Butterfly sequences used were those functionally characterized in this study, with the inferred canonical IDS sequences from the same species also included. Moth IDS sequences from *C. fumiferana*, *Bombyx mori*, and *Manduca sexta* were included in both phylogenies. In the FPPS phylogeny, characterized and uncharacterized sequences from a selection of Hemiptera, Coleoptera, and Diptera species (including known TPSs) were included in addition to lepidopteran sequences^30–35^. For the GGPPS phylogeny, we included GGPPS and GGPPS-derived sequences, including known TPSs from selected blattodean species^36^. The substitution models Q.PFAM+F+R6 and JTT+F+R5 were used to infer the FPPS and GGPPS trees, respectively.

### Gene family and evolutionary analyses

To investigate the evolutionary dynamics of the two gene families, we used two different methods to detect duplication and loss events. First, we used reconcILS (v0.4.0)^37^ to reconcile gene trees with the species tree and infer gene duplication and loss events while accounting for incomplete lineage sorting (ILS) through nearest-neighbor interchange (NNI) events. The inferred events were mapped onto the species phylogeny and presented in the Supplementary Figures (Figs. S3-4). For the main-text figure, we summed the inferred duplication and loss events across all branches within each butterfly family, including the stem branch. We then divided these counts by the summed branch lengths of the corresponding species-tree branches to calculate branch-length-normalized duplication and loss rates for each gene family.

Second, we used CAFE5^38^ to estimate rates of gene-family evolution from gene copy numbers across the butterfly phylogeny. For each gene family, we compared a single-rate model, in which gene-family evolution occurs at a constant rate (λ) across all butterfly lineages, with a two-rate model allowing separate rates for Papilionidae and all other butterfly families. We compared model fit using likelihood-ratio tests with chi-square distributions. We additionally simulated 100 datasets under the single-rate model for each gene family and refitted both one-rate and two-rate models to the simulated data to calculate Monte Carlo *p* values.

To characterize changes in selection pressures associated with TPS evolution, we performed selection analyses using the HyPhy package v2.5.96^39^. For each gene family (GGPPS and FPPS), codon alignments were generated from nucleotide coding sequences using the -backtrans function in trimAl, based on protein alignments trimmed with a gap-threshold criterion of 0.6^18^. These alignments were analyzed with the corresponding protein phylogenies for each gene family. The monophyletic FPPS-derived and GGPPS-derived TPS clades were assigned as test branches and all other branches, excluding those leading to IDS sequences from the moth outgroup species *C. fumiferana*, were assigned as reference branches. We used RELAX to test whether selection intensity differed between TPS and IDS lineages^39,40^. RELAX estimates a selection-intensity parameter, *k*, where *k* > 1 indicates intensified selection and *k* < 1 indicates relaxed selection on test branches relative to the reference branches. We then used contrast-FEL to compare selection pressures between the TPS and IDS lineages at individual codon positions. This analysis tests whether site-specific ω differs significantly between pre-defined branch sets. We further applied the non-contrast FEL method to each of the TPS clades to test whether each codon has experienced pervasive diversifying or purifying selection. Finally, we used BUSTED and MEME to test for signals of episodic positive selection in each of the TPS clades. BUSTED is a gene-wide test for episodic positive selection, testing if genes in the designated foreground have experienced positive selection in at least one site on at least one branch. MEME tests for episodic positive selection at individual codon sites by allowing ω to vary across both sites and branches and can detect sites that have experienced positive selection on a subset of lineages within the clade.

### Protein expression and purification

Genes of interest were synthesized and cloned into plasmids by GenScript Biotech (Piscataway, NJ, USA). FPPS-derived and GGPPS-derived enzymes were cloned in pDEST-HisMBP and pET19b plasmids, respectively (Table S49). FPPS-derived proteins were expressed as N-terminal maltose-binding protein (MBP) fusions with a Tobacco-Etch Virus protease recognition sequence linker to improve solubility^34^. Plasmids were verified with whole plasmid sequencing (Plasmidsaurus, Louisville, KY, USA).

Plasmids were transformed into chemically competent *Escherichia coli* BL21 cells. Transformants were used to inoculate starter cultures consisting of 10 mL of Lysogeny Broth (LB) containing 100 µg/mL ampicillin. Starter cultures were grown for 16 h at 37℃, shaking at 250 rpm. Expression cultures (400 mL) of Overnight Express Instant LB Medium (MilliporeSigma/Novagen) or Auto-Induction LB Broth Medium (BocaScientific) and 50 µg/mL ampicillin were inoculated with 8 mL of starter culture. GGPPS-derived proteins were expressed for 24 h at 25℃, and FPPS-derived proteins were expressed for 48 h at 18℃, with shaking at 220 rpm.

Proteins were partially purified by immobilized metal affinity chromatography using nickel-nitrilotriacetic acid (Ni-NTA) resin. Cells were harvested by centrifugation at 8000 rpm and 4℃, washed in 20 mL of pellet wash buffer (20 mM Tris base, 50 mM KCl, pH 8), and resuspended in 8 mL of lysis buffer (2.7 mM KCl, 8 mM Na_2_HPO_4_, 2 mM K_2_HPO_4_, 10% glycerol (v/v), 300 mM NaCl, 5 mM imidazole, 1 mM DTT, cOmplete Mini EDTA-free protease inhibitor cocktail [Sigma]). Cells were incubated with lysozyme (0.25 mg/mL) for 20 min at 4℃, sonicated on ice, and centrifuged at 16,000 x *g* for 15 mi*n at* 4℃. Soluble lysate (7.5 mL) was incubated with 2 mL of 50% Ni-NTA resin slurry (Qiagen) for 1 h at 4 °C. The resin was washed twice with 4 mL of wash buffer (2.7 mM KCl, 8 mM Na_2_HPO_4_, 2 mM K_2_HPO_4_, 10% glycerol (v/v), 300 mM NaCl, 30 mM imidazole, 0.5 mM DTT, pH 8). His-tagged proteins were eluted in four 1 mL fractions of elution buffer (2.7 mM KCl, 8 mM Na_2_HPO_4_, 2 mM K_2_HPO_4_, 10% glycerol (v/v), 300 mM NaCl, 250 mM imidazole, 1 mM DTT, pH 8). Eluates were analyzed with SDS-PAGE. Empty pDEST-HisMBP and pET19b vectors were expressed and processed under the same conditions to generate negative-control extracts.

### Biochemical characterization of enzyme activity

Isopentenyl pyrophosphate (IPP), dimethylallyl pyrophosphate (DMAPP), geranyl pyrophosphate (GPP), and farnesyl pyrophosphate (FPP; each 95% purity) were obtained from Isoprenoids, LC. Enzymatic activity was assayed by combining 50 µL of protein eluate with each of three substrate combinations: DMAPP + IPP, GPP + IPP, and FPP + IPP. All substrates were added to a final concentration of 96 µM. Assay buffer (25 mM HEPES, 10% (v/v) glycerol, 10 mM MgCl2, 1 mM DTT, pH 7) was added to a final assay volume of 250 µL. Technical replicates consisted of three separate enzyme assays per condition per gene from the same protein expression culture. Assays were incubated for 90 min at 30℃, shaking at 200 rpm. For IDS assays, 20 units of alkaline bovine phosphatase were added to hydrolyze the pyrophosphate products to their corresponding volatile alcohols: NPP (neryl pyrophosphate) to nerol, GPP to geraniol, FPP to farnesol and GGPP to geranylgeraniol. The reaction was incubated for a further 3 h at 30℃ with shaking at 200 rpm. For TPS and IDS assays, hexane (250 µL) containing 2-undecanone (1 ng/µL) as internal standard was added, and samples were incubated overnight at 25℃. After 16 h, 100 µL of the hexane layer was transferred to a new vial and centrifuged for 5 min at 2,000 rpm. 50 µL of the top-phase hexane was transferred to a new vial and used in analysis. Assays using empty vector negative control extracts were conducted under identical conditions.

### GC-MS analysis

Hexane extracts from *in vitro* enzyme assays were analyzed by GC-MS (Agilent model 7890B/5977B). The instrument was equipped with a HP-5ms Ultra Inert column (Agilent, 30 m x 250 μm x 0.25 μm). One microliter of each sample was injected using Agilent ALS 7693A autosampler in split mode (5:1) using helium as the carrier gas (250°C injector temperature). The temperature program started at 50°C for 2 min and then rose at 20°C/min to 320°C where it was held for 5 minutes. Compounds were identified by comparison of both retention time and mass spectra to standards or putatively identified using retention indices and the NIST Mass Spectral Library search program (v2.4)^41^. Compounds were quantified using the internal standard and compared to empty vector negative control assays. We included compounds present in amounts greater than a mean of 5 ng in a given assay condition.

Unless otherwise specified, standards were obtained from Millipore Sigma. The following chemicals were used as standards at the given purities: *β-*bisabolene [97%] ; (-)-*trans-*caryophyllene [98%]; *β-*elemene [95%] (Cayman Chemicals); *α-*farnesene [95%] (AmBeed); *(E)-β*-farnesene [95%]; *(2Z,6E)*-farnesol [98%] (MedChemExpress); *(2E,6E)-*farnesol [96%]; geraniol [98%]; geranylgeraniol [85%]; germacrene B [90%] (Cayman Chemicals); (-)-germacrene D [90%] (Cayman Chemicals); *D-*limonene [97%] (Neta Scientific); linalool [97%]; *β-*myrcene [95%] (Cayman Chemicals); nerolidol, mixed isomers [98%]; *α-*terpineol [98%] (Neta Scientific); and ocimene, mixed isomers [90%] (See Fig. S56).

### Analysis of chirality

Hexane extracts from *in vitro* enzyme assays were analyzed by GC-MS (Agilent model 5973 inert MSD) equipped with a Hydrodex β-TBDAc column (Macherey-Nagel, 25 m x 250 μm x 0.25 μm). One μL of sample was injected by a Gerstel Multipurpose Sampler in splitless mode using helium as the carrier gas (220°C injector temperature). The temperature program for linalool samples started at 95°C for 1 min and then rose by 3°C/min to 110°C. After holding for 3 min, the temperature rose by 3°C/min to a final temperature of 145°C. For nerolidol samples, the temperature program started at 95°C for 1 min and then rose by 3°C/min to 175°C where it was held for 1 min. Chirality was determined by comparison to standards.

### Comparison of enzymatic products from FPPS- and GGPPS-derived enzymes

Non-metric multidimensional scaling was used to compare terpene product profiles from enzymes derived from different enzyme families based on mean compound abundances in ng. Monoterpene products from GPP + IPP substrate TPS assays and sesquiterpene products from FPP + IPP substrate TPS assays were combined by enzyme. Bray-Curtis dissimilarities were calculated from the combined abundance matrix, and NMDS was performed in vegan (v2.7.1) using metaMDS with three dimensions (k = 3) with 999 maximum iterations^42^. Overlap in unique compounds produced by FPPS- and GGPPS-derived enzymes was assessed using the R package VennDiagram^4^.

To compare trends in terpene production against phylogenetic relationships between enzymes, heatmaps showing the mean abundance of enzyme products were plotted against a phylogeny of functionally characterized enzymes (trimmed from the global phylogenies with keep.tip in ape) using ggtreeExtra (v1.10.0)^43^. Monoterpene synthase products were derived from GPP + IPP TPS assays and sesquiterpene synthase products came from FPP + IPP TPS assays. Heatmap color scales were transformed with a log_2_(x + 1) function for ease of visualization. The presence or absence of *trans*- or *cis*-IDS activity was indicated based on a binary matrix of IDS assay products for each enzyme. A summary heatmap of TPS activity leading to different types of terpene products (linear alcohols, linear hydrocarbons, cyclic compounds) was produced by summing the mean abundance of monoterpene and sesquiterpene products from TPS assays with GPP + IPP and FPP + IPP substrates, respectively.

### Structural modeling

Structural models for reconstructed ancestral sequences corresponding to nodes F1, F2, G1, and G2 (Fig. 4) were generated using AlphaFold 3 (v3.0.0; locally installed) with default settings^44^. Structures were predicted as monomers with two Mg²⁺ ions (ccdCode: MG) and one GPP molecule [SMILES:CC(=CCC/C(=C/COP(=O)(O)OP(=O)(O)O)/C)C] as ligands. The best-ranked predictions by summary score of five generated models were used in analysis. Models were visualized using UCSF ChimeraX (v1.9)^45^.

### Ancestral sequence reconstruction and characterization

Ancestral sequence reconstructions (ASRs) corresponding to nodes in the global FPPS and GGPPS phylogenies (Fig. 4) were inferred using GRASP^46^. The asr.GRASP command-line version (March 21, 2024 release) was utilized with default settings. As GRASP cannot handle ambiguities in alignments, ambiguous nucleotides in the global butterfly dataset (7 and 12 bases total in FPPS and GGPPS data, respectively) were replaced with random bases, translated to proteins, and aligned as before. Jointly reconstructed sequences were synthesized and cloned into the plasmids pDEST-HisMBP (FPPS) or pET19b (GGPPS) by GenScript Biotech. Proteins were expressed, purified, and assayed for TPS and IDS activity following the same methods as detailed above. We analyzed the resulting enzyme products by GC-MS as described above for all treatments except the FPP + IPP IDS assay. In analyzed assays with this substrate combination, the geranylgeraniol peak had a low signal-to-noise ratio that limited reliable quantification. We therefore reanalyzed these samples using an extended hold time of 15 min to improve peak resolution. Furthermore, we did not remove compounds under the 5 ng threshold to ensure trace activity could be identified.

To identify amino acid residue substitutions contributing to the loss of IDS function and specialization for TPS function, the characterized ASR protein sequences were compared to each other and extant functionally characterized butterfly sequences in alignments prepared as before. Differences between functionally characterized ASR proteins were mapped onto AlphaFold3 models of the proteins to identify substitutions to the active site. Residues either within defined IDS IPP-interacting motifs^23^ or within 5 Å of the predicted position of GPP ligands in structural models were considered to be in the active sites. An additional T220S substitution in the FPPS ancestors met these conditions but was excluded from mutagenesis due to the similarity between these amino acids. F1 and G1 ASR sequence mutants carrying these substitutions in isolation and combination were synthesized and cloned as described above. Mutant ASR sequences were assayed for IDS and TPS activity. Substitution position numbers are described relative to their position in F1 and G1 ASRs.

### Data manipulation and visualization

We used R version 4.3.1 for data manipulation, statistical analyses, and visualization^47^. This included the use of dplyr (v1.2.1)^48^, stringr (v1.6.0)^49^, readr (v2.2.0)^50^, tibble (v3.3.1)^51^, and tidyr (v1.3.2)^52^. For plotting we used: ape (v5.8.1)^22^, cowplot (v1.2.0)^53^, ggraph (v2.2.2)^54^, ggnewscale (v0.5.2)^55^, ggpattern (v1.3.1)^56^, ggplot2 (v3.5.2)^57^, ggrepel (v0.9.8)^58^, ggstar (v1.0.4)^59^, ggtree (v3.8.2)^60^, ggtreeExtra (v1.10.0)^43^, patchwork (v1.3.2)^61^, phytools (v2.5.2)^62^, and tidygraph (v1.3.1)^63^. ChatGPT (OpenAI) was used to assist with the development and debugging of R code. All AI-assisted code and outputs were independently reviewed by the authors.

## Acknowledgements

We would like to thank Matthew Hahn and Sarthak Mishra for helpful discussions about CAFE and reconcILS gene family analyses. We are grateful to Richard Merrill, Gabriela Montejo-Kovacevich, Pavitra Muralidhar, and Carl Veller for their feedback and thoughtful discussion.

## Notes

### Competing Interest Statement

The authors have declared no competing interest.

### Summary of Updates

Updated main text and supplemental files.

### Funding

- Indiana University Bloomington: Olsen Chair in Evolutionary Biology

