## Supplementary file for "Independent origins of convergent scent chemistry in butterflies"

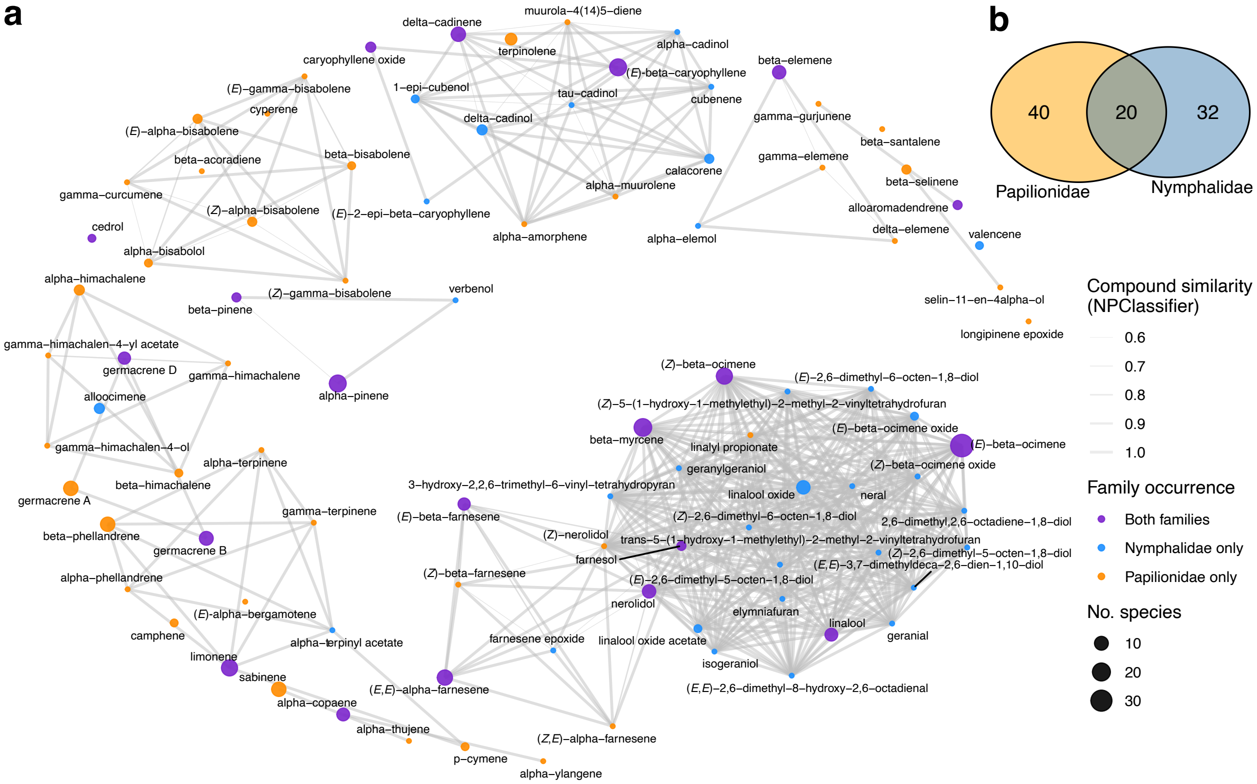


**Figure S1. Molecular network of terpenes reported in the butterfly families Papilionidae and Nymphalidae**. a, Molecular network showing NPClassifier-based chemical similarity among terpene compounds reported in Papilionidae and/or Nymphalidae. Nodes represent individual terpene compounds, and edges connect compounds with chemical similarity above a cutoff of 0.6 in a similarity distance matrix computed with the CHEMODIV R package. Edge width corresponds to chemical similiarity with thicker lines indicating greater similarity. Node color corresponds with family occurrence, where compounds reported in both families are shown in purple, and those reported only in Papilionidae or Nymphalidae are depicted in orange and blue, respectively. Node size scales with the number of species each compound have been reported in. Papilionidae and Nymphalidae are the best studied butterfly families in the chemical ecology literature by species breadth and are distantly related within the butterfly superfamily Papilionoidea. The network highlights both shared terpene chemical space and family-specific regions of terpene diversity among butterflies. b, Venn diagram showing reported compounds unique to the Papilionidae, unique to Nymphalidae, or shared between the two families.

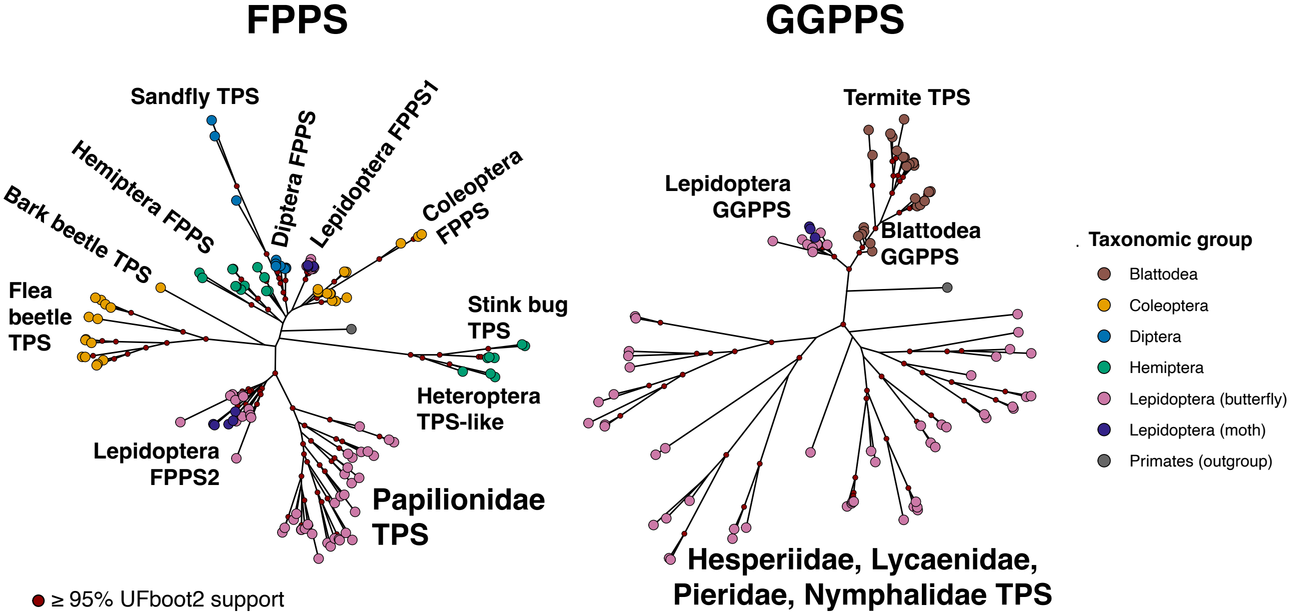


**Figure S2. Phylogenies of FPPS- and GGPPS-derived TPS and IDS enzymes across different orders of insects.** Maximum likelihood phylogenies were inferred from protein sequence alignments containing TPS and IDS proteins from insect orders known to possess FPPS- or GGPPS-derived TPS enzymes. Butterfly TPS sequences that were functionally characterized in this study were included to represent the butterfly FPPS- and GGPPS-derived TPS lineages. *Homo sapiens* FPPS (NP_001129293.1) or GGPPS (NP_001358406.1) sequences were included as references. Phylogenies are unrooted. The FPPS and GGPPS phylogenies were inferred using the Q.PFAM+F+R6 and JTT+F+R5 substitution models, respectively. Tip symbols are colored by order, with Lepidoptera split by butterfly and non-butterfly (moth) families. Red circles at phylogeny nodes indicate relationships with at least 95% UFBoot2 support. FPPS-derived TPS sequences in butterflies were more closely related to the conserved lepidopteran FPPS2 clade than to FPPS-derived TPSs from other insect orders. GGPPS-derived TPS sequences in termites were more closely related to GGPPS sequences within their own order than to those from butterflies. Sequence accessions in Table S61.

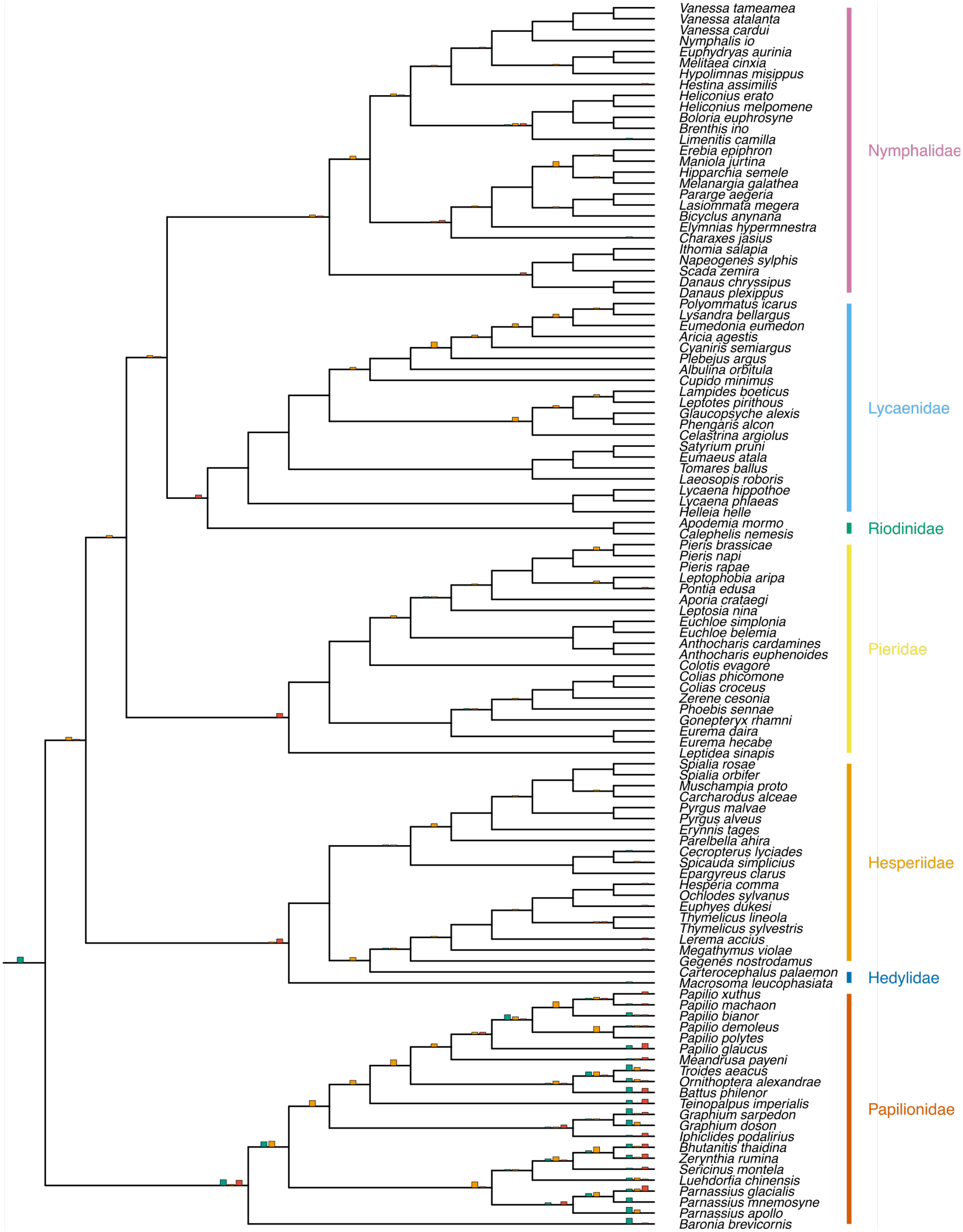


**Figure S3. Output from *reconcils* for FPPSs showing duplication (green), NNI (nearest neighbor interchange used to detect ILS)(orange), and loss (red) mapped to each branch of the species tree.**

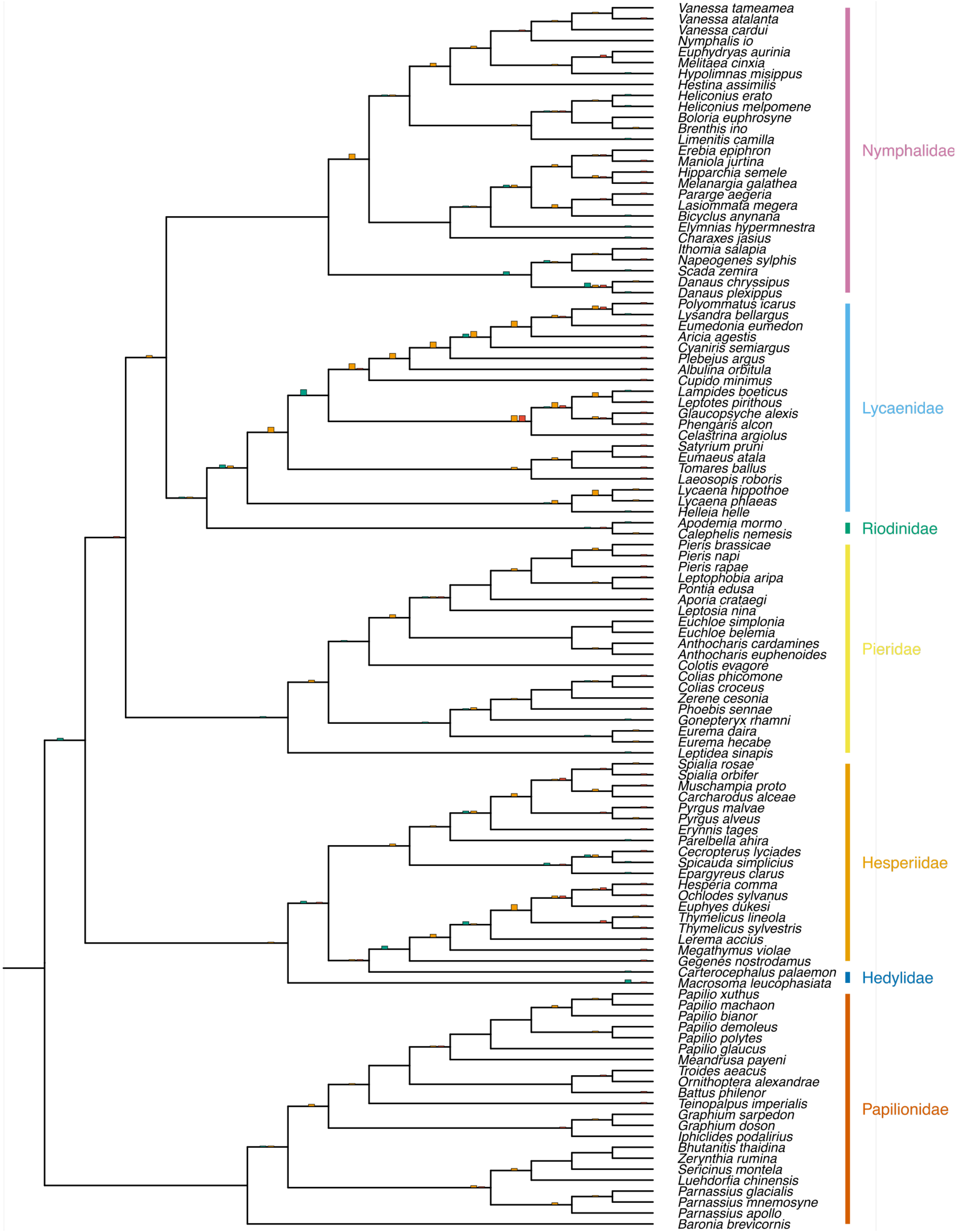


**Figure S4. Output from *reconcils* for GGPPSs showing duplication (green), NNI (nearest neighbor interchange used to detect ILS)(orange), and loss (red) mapped to each branch of the species tree.**

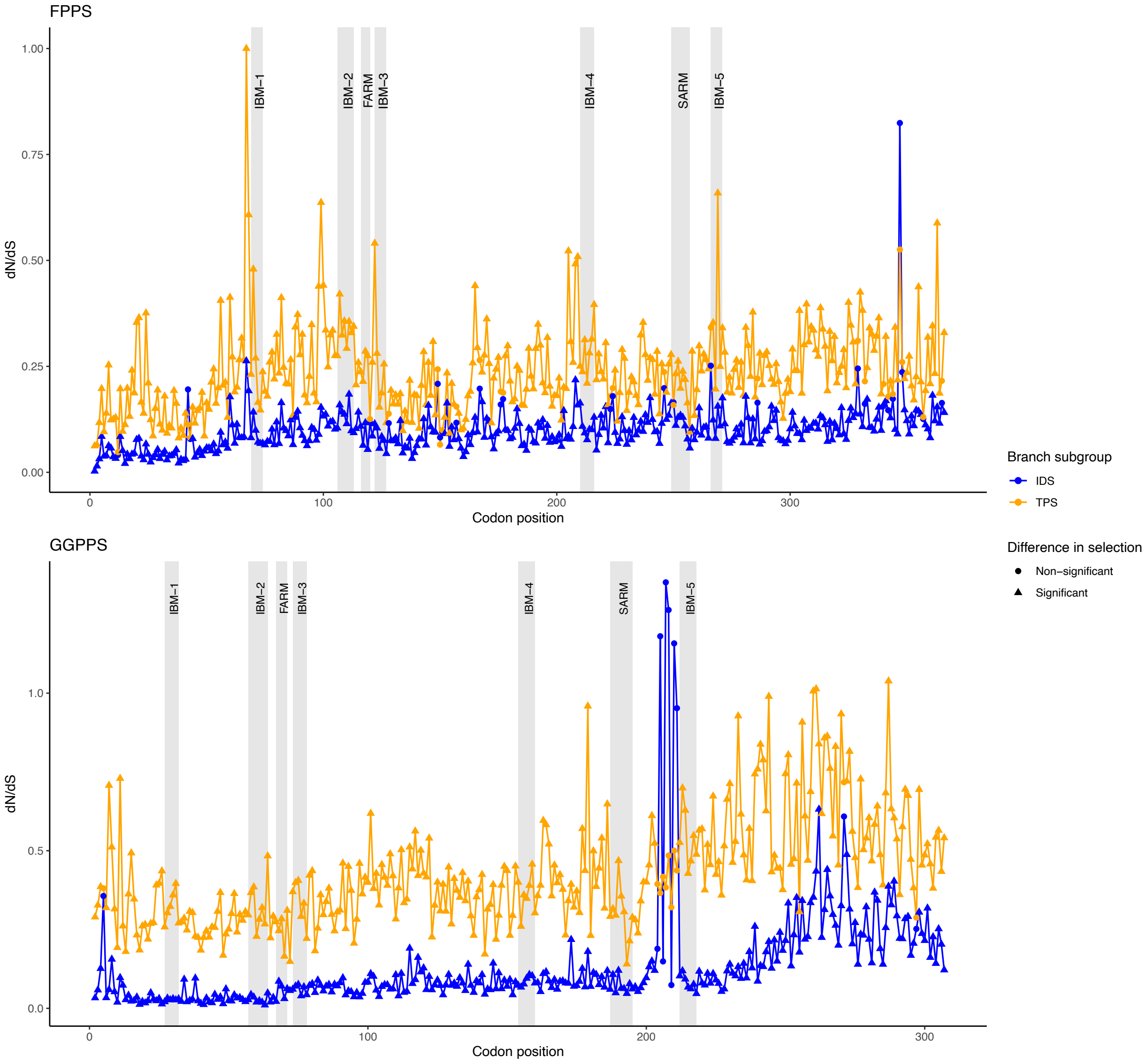



**Figure S5. Codon positions with differences in selection across TPS and IDS branch partitions in phylogenies.** dN/dS values were calculated by Contrast-FEL analysis in HyPhy using trimmed codon alignments. Codon positions with significant differences in dN/dS are marked with triangles ($q \leq 0.2$). Conserved IDS motifs are denoted with grey boxes. IBM, IPP-binding motif; FARM, first aspartate-rich motif; SARM, second aspartate-rich motif.

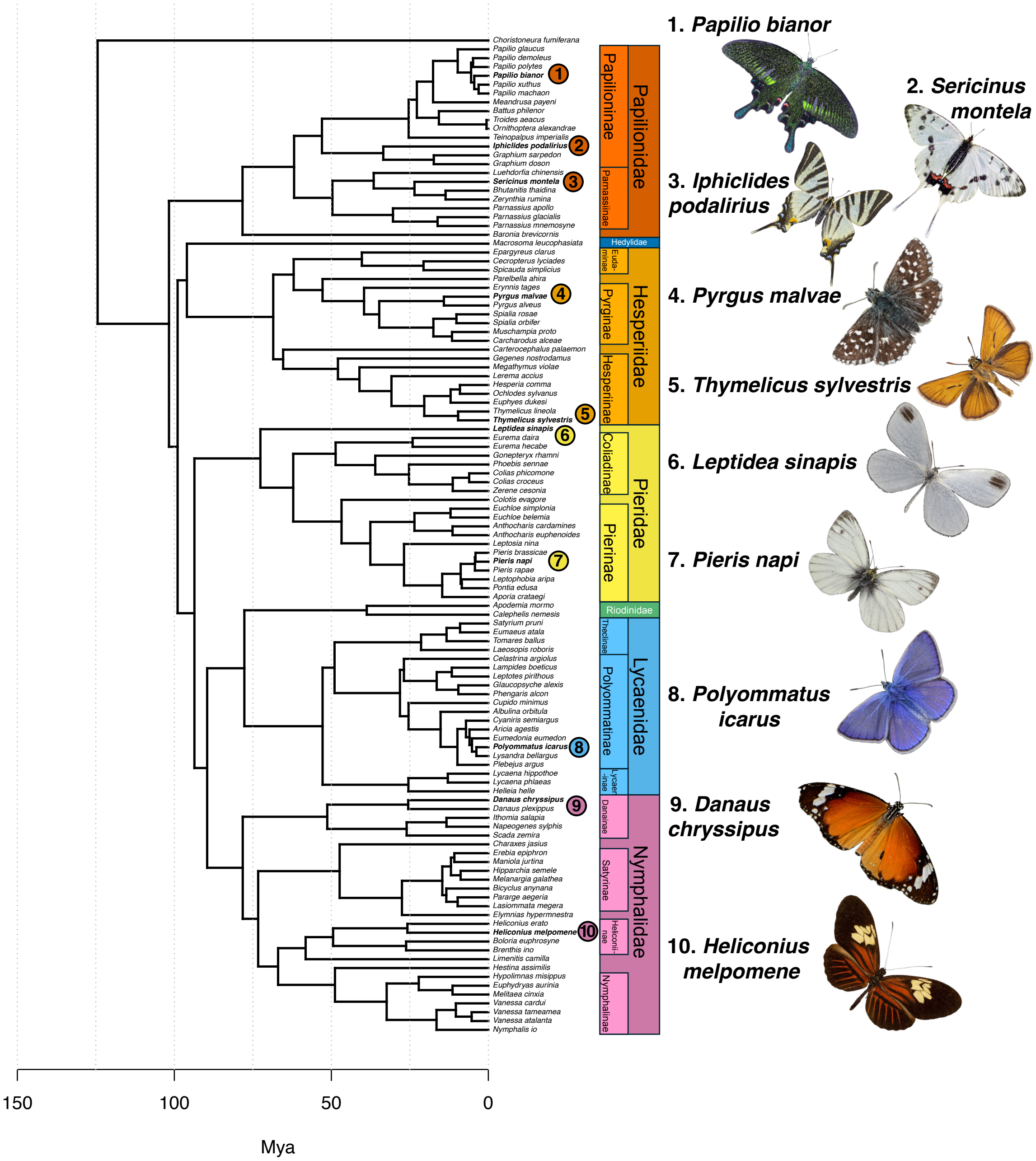


**Figure S6. Butterfly species targeted for enzyme functional characterization.** Species are displayed by their position in a coalescent-based phylogenomic tree generated using the BUSCO_phylogenomics pipeline in conjunction with ASTRAL IV. Images were obtained from Wikimedia.org and with background removal modifications. Image credits: 1, Subhendu Khan (CC BY-SA 4.0); 2, Alexey Yakovlev (CC BY-SA 4.0); 3, Didier Descouens (CC BY-SA 4.0); 4, Aleksandrs Balodis (CC BY-SA 4.0); 5-7, Didier Descouens (CC BY-SA 4.0); 8, Spacebirdy (CC BY-SA 3.0); 9, Arkajit Das (CC BY-SA 4.0); 10, Didier Descouens (CC BY-SA 4.0).

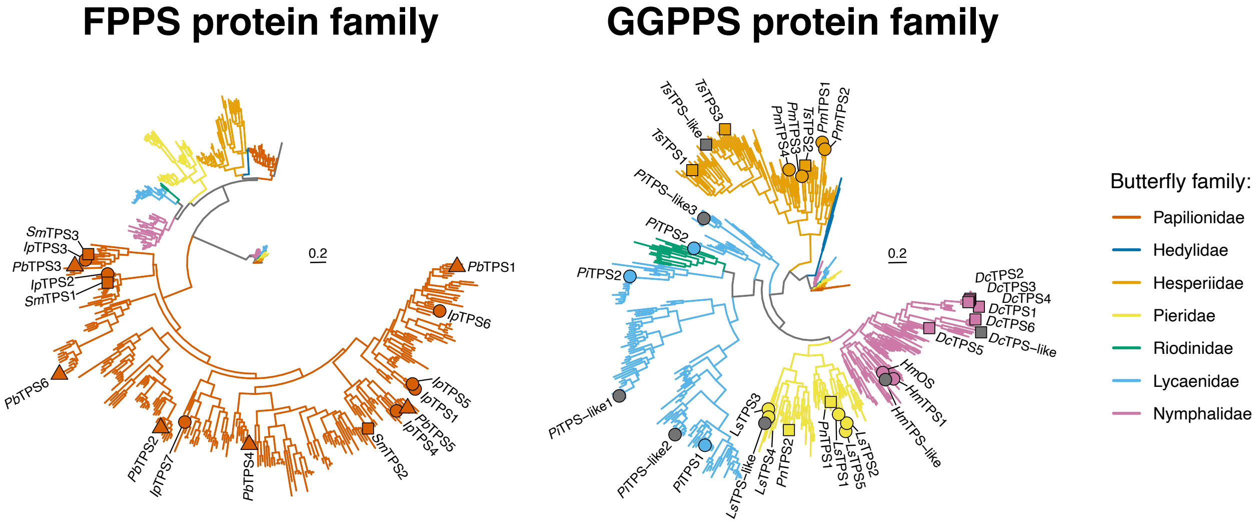


**Figure S7. Butterfly proteins targeted for enzyme functional characterization.** FPPS- (left) and GGPPS-derived (right) proteins that were targeted for *in vitro* functional characterization experiments are labeled with text and tip symbols in maximum-likelihood protein family-level phylogenies. Branches and tip symbols in phylogenies are colored by butterfly families of origin. Characterized proteins from different species within the same butterfly family are represented with different symbol shapes. Grey tip symbols indicate targeted proteins that lacked detectable TPS or IDS activity under our assay conditions. Grey branches lead to sequences from the moth outgroup species *C. fumiferana*. Branch lengths are scaled relative to the number of amino acid substitutions per site. *Dc*, *Danaus chryssipus*; *Hm*, *Heliconius melpomene*; *Ip*, *Iphiclides podalirious*; *Ls*, *Leptidea sinapis*; *Pb*, *Papilio bianor*; *Pi*, *Polyomattus icarus*; *Pm*, *Pyrgus malvae*; *Pn*, *Pieris napi*; *Sm*, *Sericinus montela*.

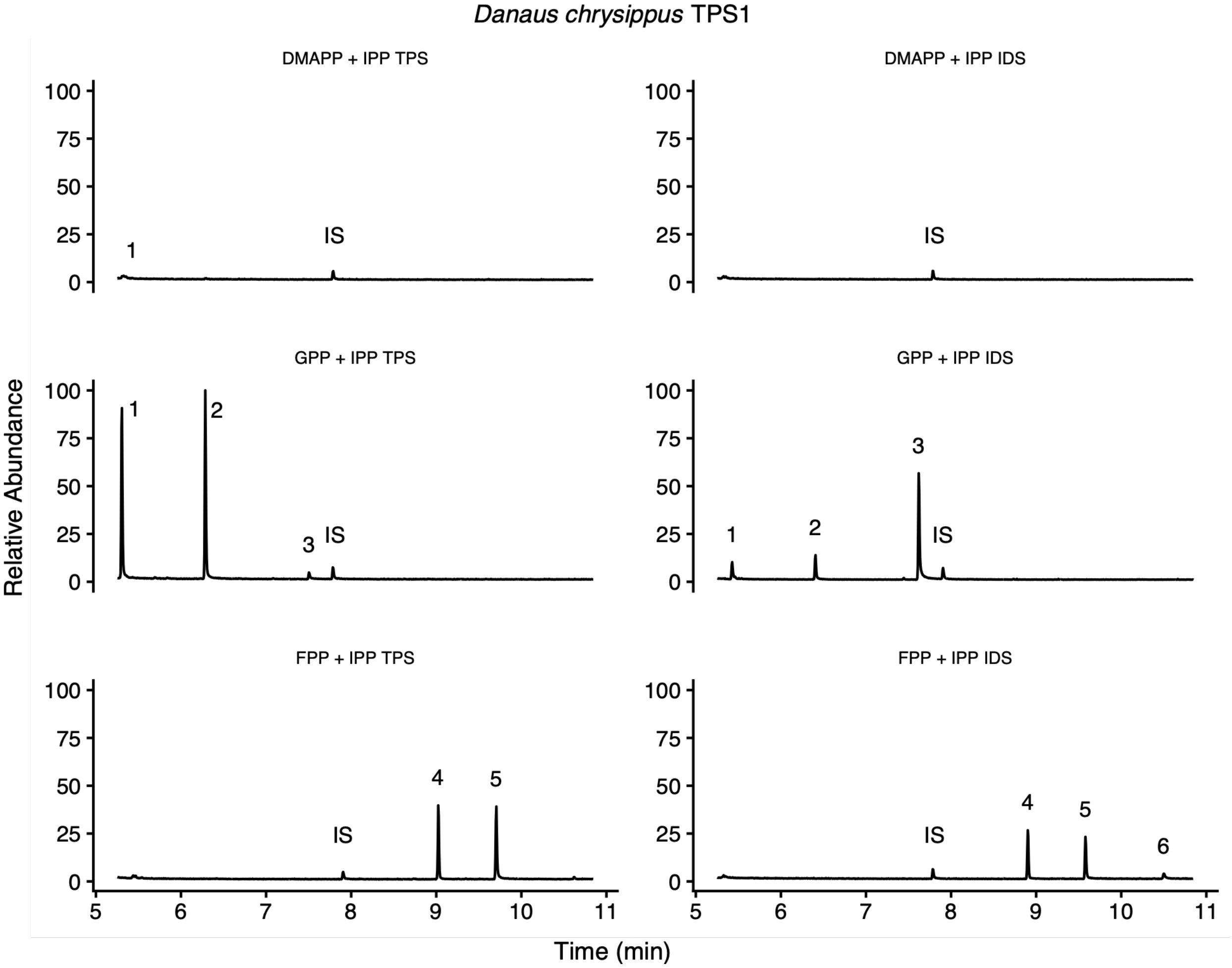


**Figure S8. TPS and IDS activity of recombinant *Danaus chrysippus* TPS1**. Total ion chromatograms are shown for TPS (left) or IDS (right) assays with different substrate combinations. Terpene compounds were identified via comparison to authentic standards unless noted otherwise. Compounds are labeled as follows: 1, β-myrcene; 2, linalool[*]; 3, geraniol; 4, (*E*)-β-farnesene; 5, nerolidol[*]; 6, (*E,E*)-farnesol. IS, internal standard. Abundance is scaled to the highest peak of all panels in the figure. Compound abundance can be found in Table S5. [*], assessed for chirality (see Figure S53).

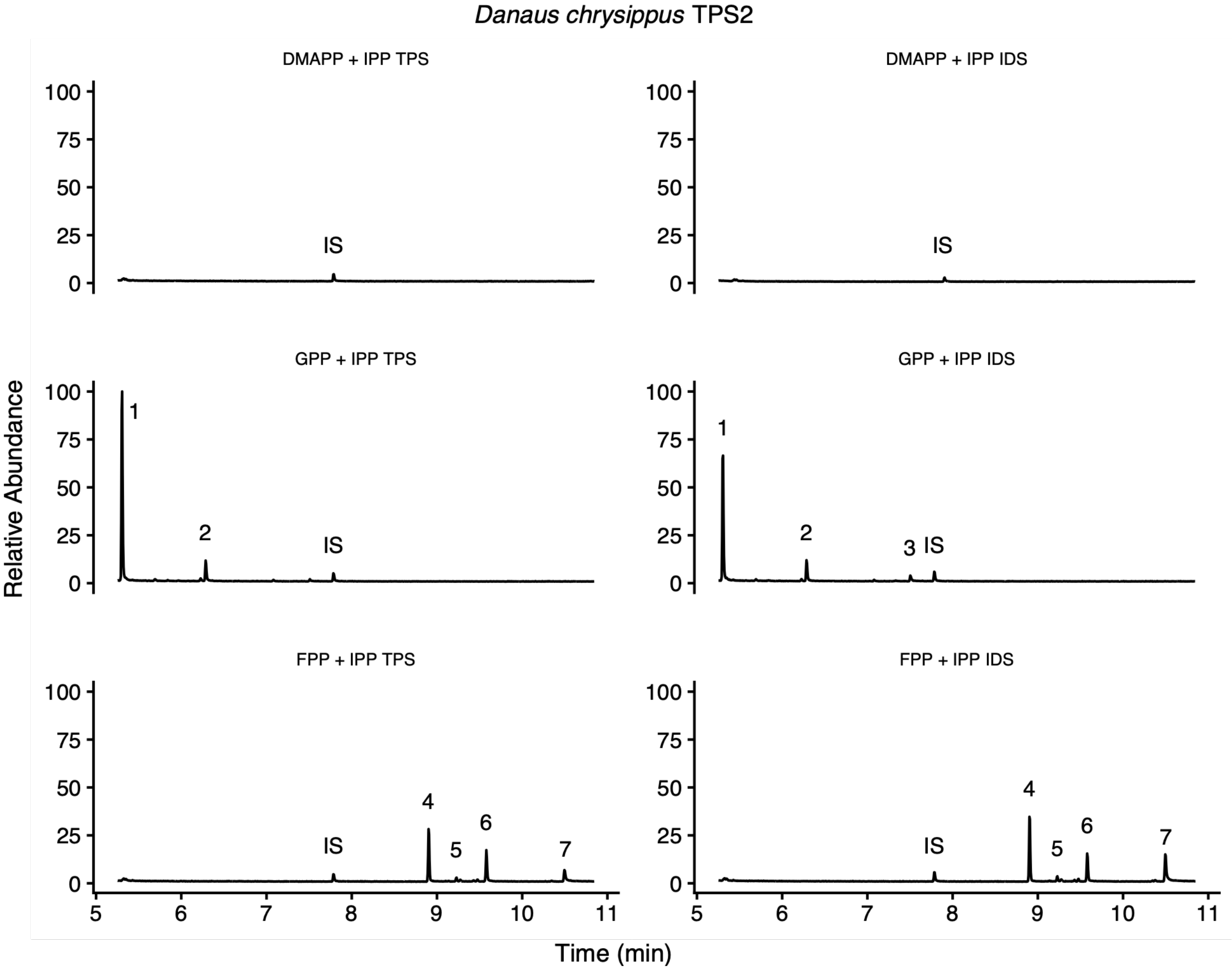


**Figure S9. TPS and IDS activity of recombinant *Danaus chrysippus* TPS2**. Total ion chromatograms are shown for TPS (left) or IDS (right) assays with different substrate combinations. Terpene compounds were identified via comparison to authentic standards unless noted otherwise. Compounds are labeled as follows: 1, β-myrcene; 2, linalool[*]; 3, geraniol; 4, (*E*)-β-farnesene; 5, (*Z*,*E*)-α-farnesene (RI=1499.4)[†]; 6, nerolidol[*]; 7, (*E*,*E*)-farnesol. IS, internal standard. Abundance is scaled to the highest peak of all panels in the figure. Compound abundance can be found in Table S6. [*], assessed for chirality (see Figure S53). [†], putatively identified via comparisons to Wiley Registry/NIST EI mass spectral library entries.

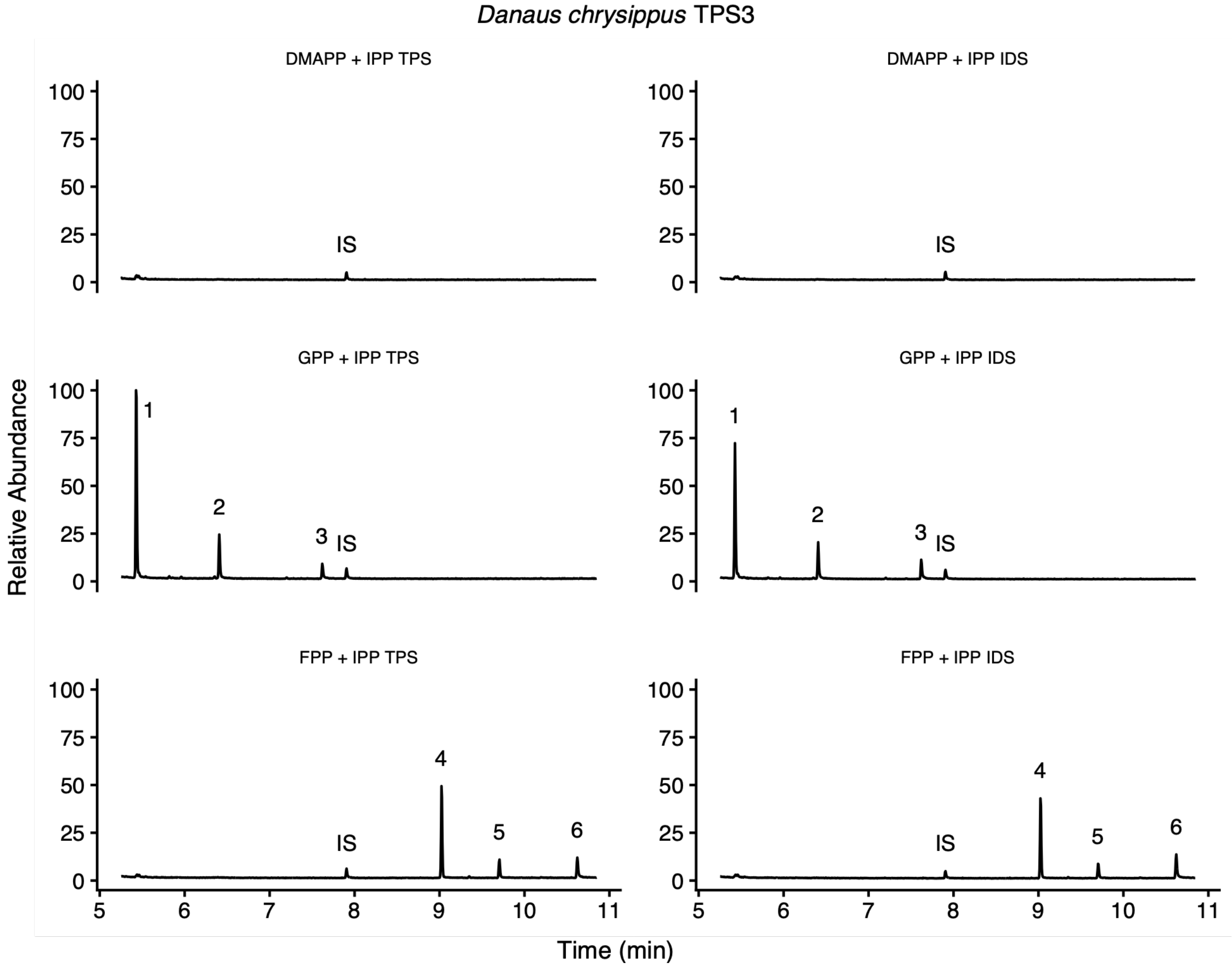


**Figure S10. TPS and IDS activity of recombinant *Danaus chrysippus* TPS3**. Total ion chromatograms are shown for TPS (left) or IDS (right) assays with different substrate combinations. Terpene compounds were identified via comparison to authentic standards unless noted otherwise. Compounds are labeled as follows: 1, β-myrcene; 2, linalool*; 3, geraniol; 4, (*E*)-β-farnesene; 5, nerolidol*; 6, (*E,E*)-farnesol; IS, internal standard. Abundance is scaled to the highest peak of all panels in the figure. Compound abundance can be found in Table S7. *, assessed for chirality (see Figure S53).

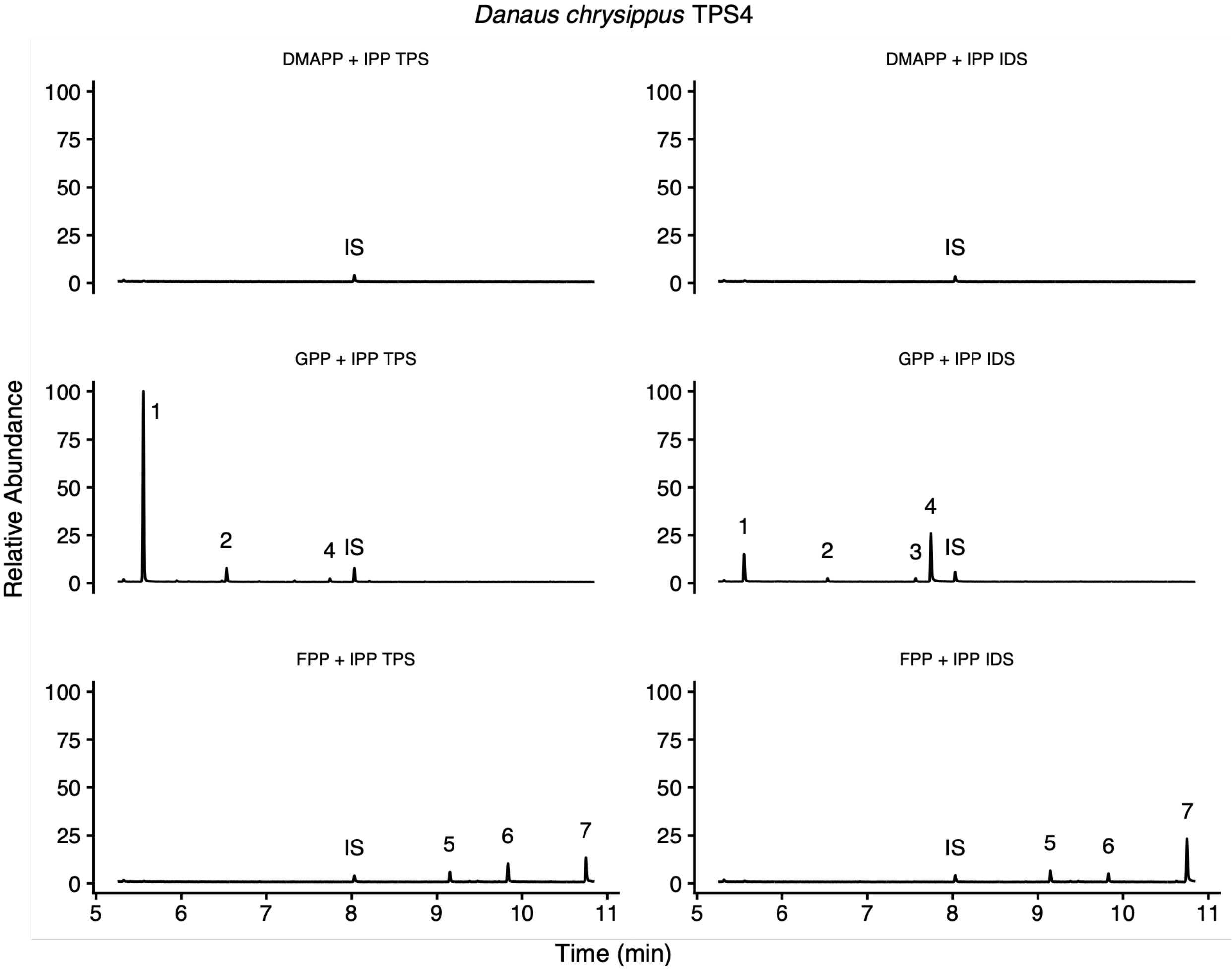


**Figure S11. TPS and IDS activity of recombinant *Danaus chrysippus* TPS4**. Total ion chromatograms are shown for TPS (left) or IDS (right) assays with different substrate combinations. Terpene compounds were identified via comparison to authentic standards unless noted otherwise. Compounds are labeled as follows: 1, (*E*)- β-ocimene; 2, linalool; 3, nerol; 4, geraniol; 5, (*E*)- β-farnesene; 6, nerolidol*; 7, (*E,E*)-farnesol; IS, internal standard. Abundance is scaled to the highest peak of all panels in the figure. Compound abundance can be found in Table S8. *, assessed for chirality (see Figure S53).

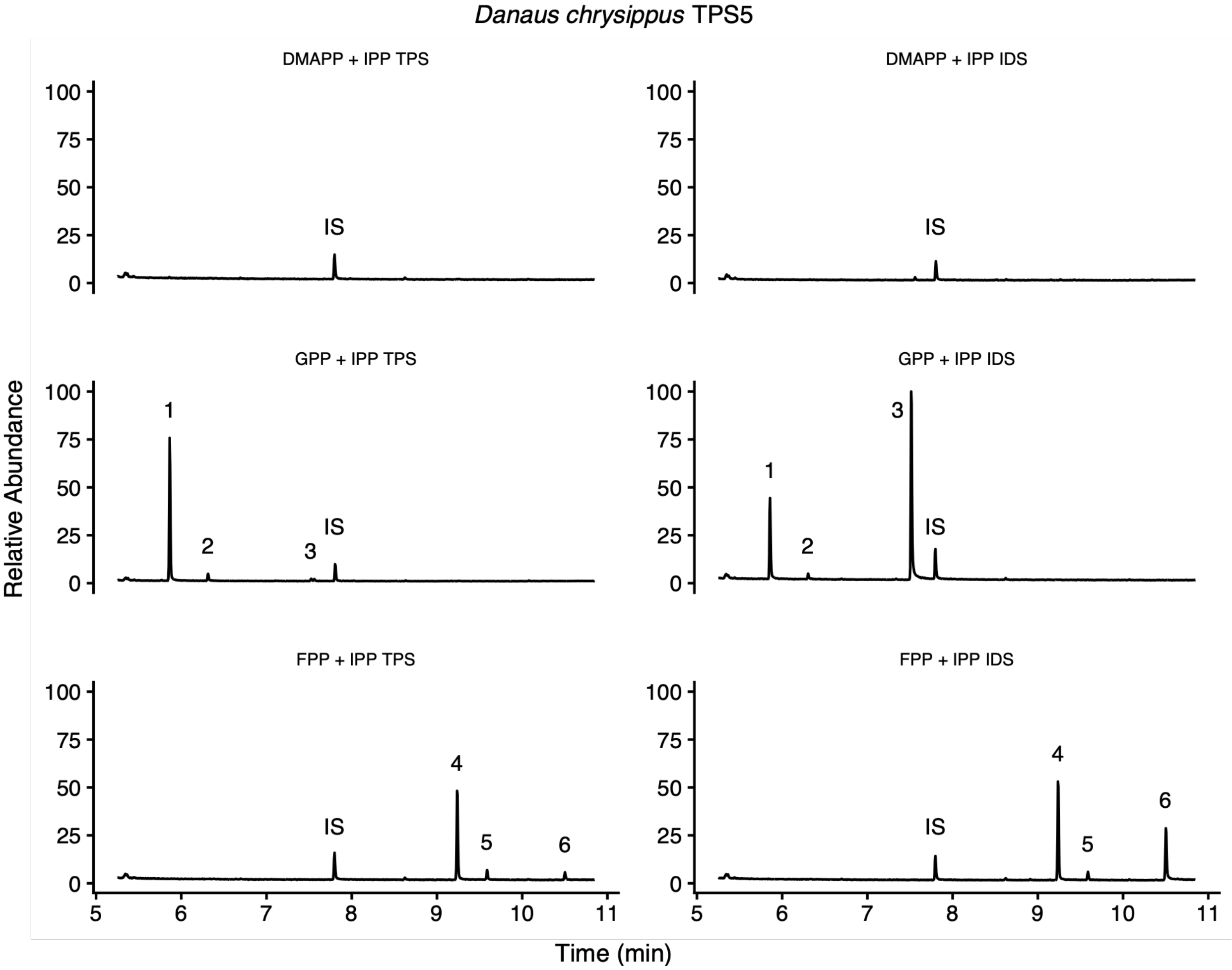


**Figure S12. TPS and IDS activity of recombinant *Danaus chrysippus* TPS5.** Total ion chromatograms are shown for TPS (left) or IDS (right) assays with different substrate combinations. Terpene compounds were identified via comparison to authentic standards unless noted otherwise. Compounds are labeled as follows: 1, (*E*)-β-ocimene; 2, linalool; 3, geraniol; 4, (*E,E*)-α-farnesene (RI=1514.3)[†]; 5, nerolidol; 6, *(E,E)*-farnesol; IS, internal standard. Abundance is scaled to the highest peak of all panels in the figure. Compound abundance can be found in Table S9. [†], putatively identified via comparisons to Wiley Registry/NIST EI mass spectral library entries.

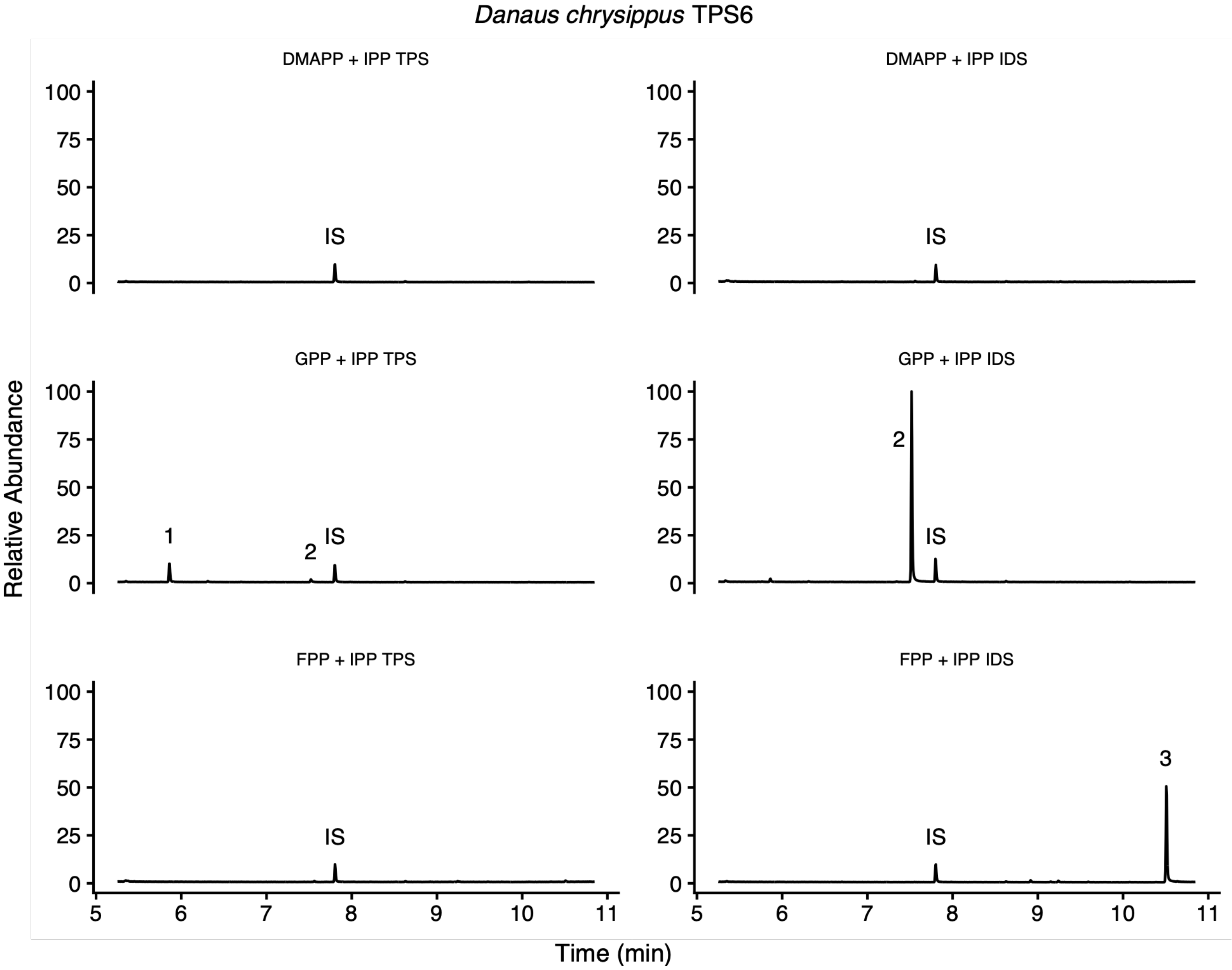


**Figure S13. TPS and IDS activity of recombinant *Danaus chrysippus* TPS6.** Total ion chromatograms are shown for TPS (left) or IDS (right) assays with different substrate combinations. Terpene compounds were identified via comparison to authentic standards unless noted otherwise. Compounds are labeled as follows: 1, β-myrcene; 2, geraniol; 3, (*E*,*E*)-farnesol; IS, internal standard. Abundance is scaled to the highest peak of all panels in the figure. Compound abundance can be found in Table S10.

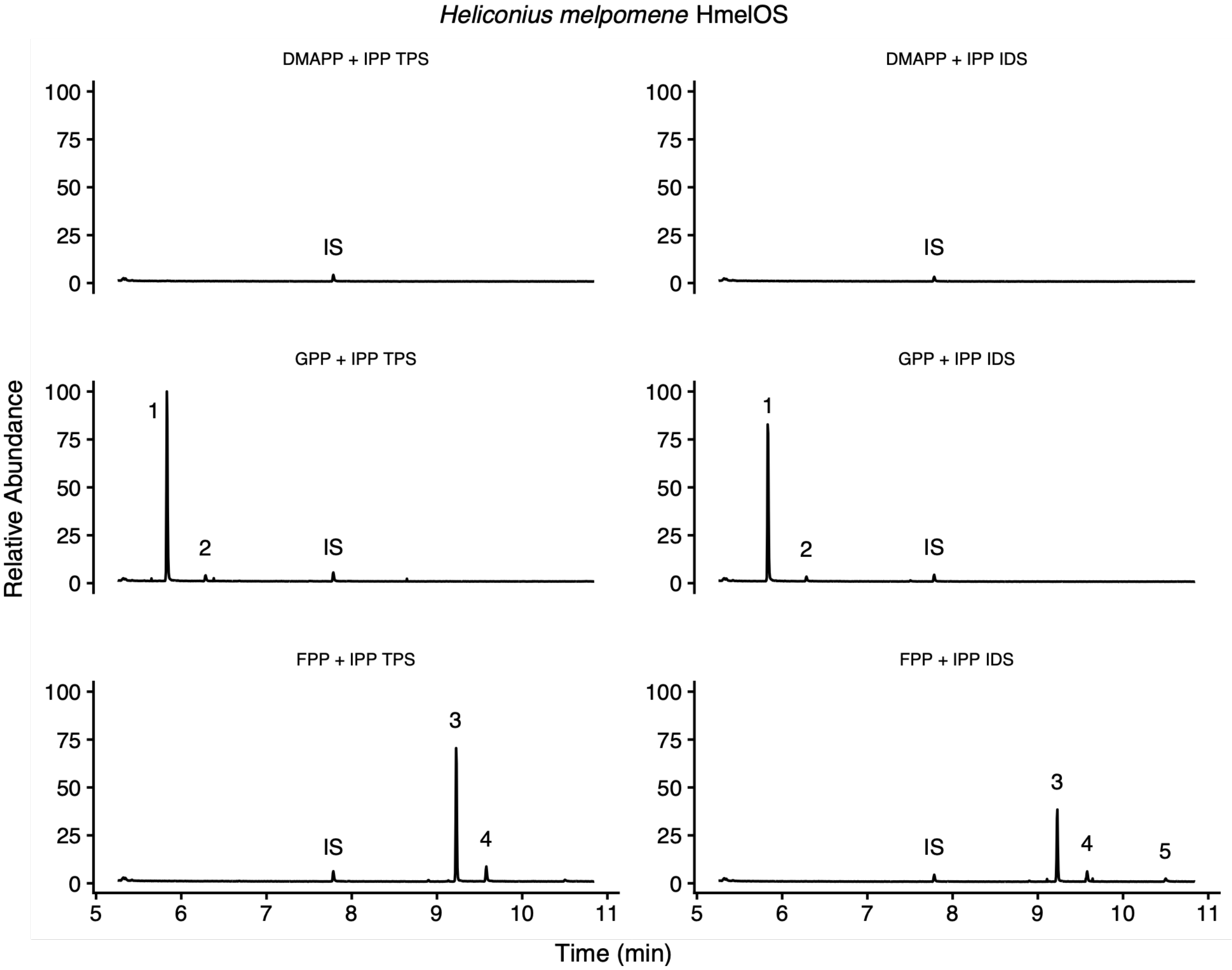


**Figure S14. TPS and IDS activity of recombinant *Heliconius melpomene* HmelOS**. Total ion chromatograms are shown for TPS (left) or IDS (right) assays with different substrate combinations. Terpene compounds were identified via comparison to authentic standards unless noted otherwise. Compounds are labeled as follows: 1, (*E*)-β-ocimene; 2, linalool[*]; 3, (*E,E*)-α-farnesene (RI=1514.3)[†]; 4, nerolidol[*]; 5, (*E,E*)-farnesol; IS, internal standard. Abundance is scaled to the highest peak of all panels in the figure. Compound abundance can be found in Table S11. [*], assessed for chirality (see Figure S53). [†], putatively identified via comparisons to Wiley Registry/NIST EI mass spectral library entries.

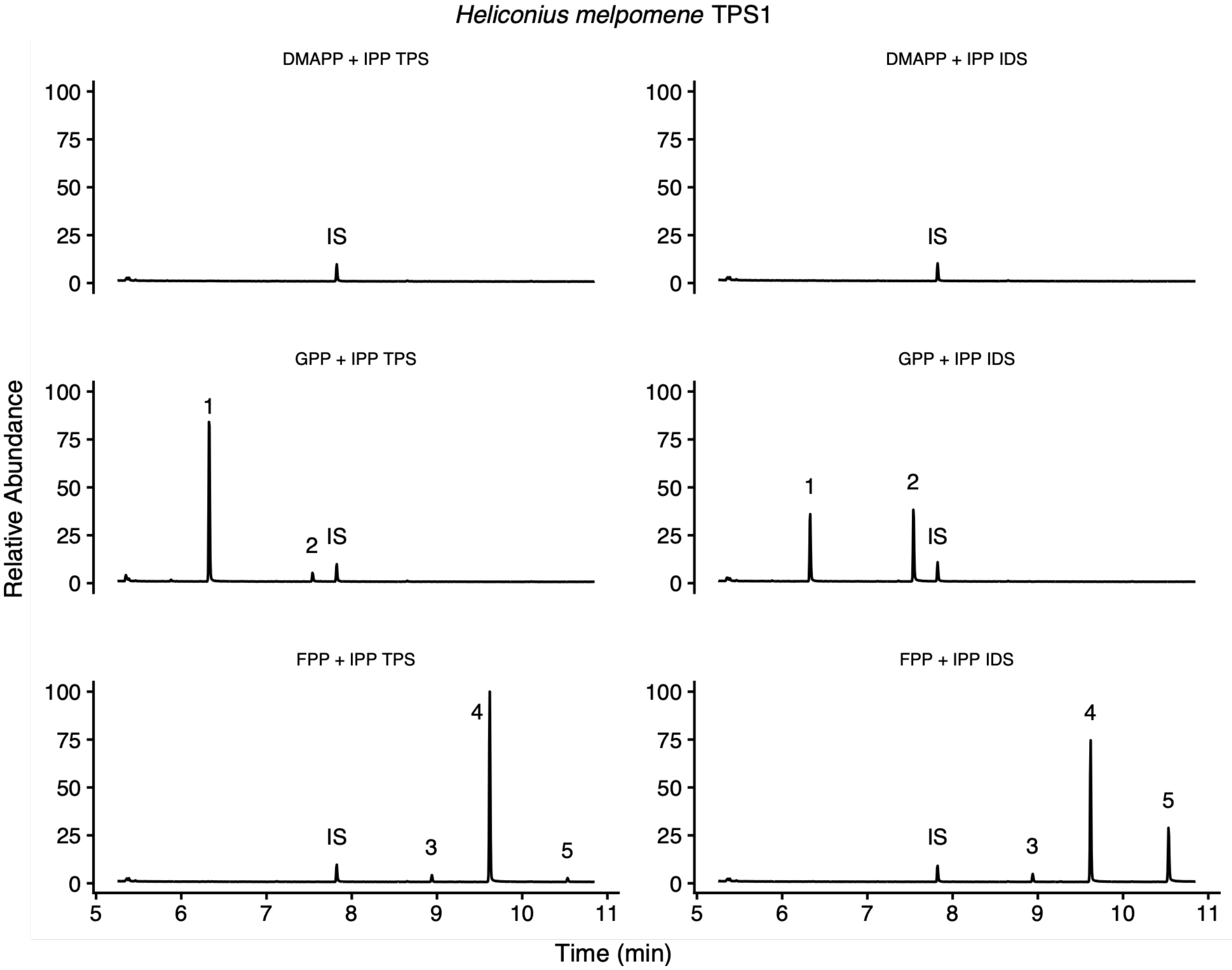


**Figure S15. TPS and IDS activity of recombinant *Heliconius melpomene* TPS1.** Total ion chromatograms are shown for TPS (left) or IDS (right) assays with different substrate combinations. Terpene compounds were identified via comparison to authentic standards unless noted otherwise. Compounds are labeled as follows: 1, linalool[*]; 2, geraniol; 3, (*E*)-β-farnesene; 4, nerolidol[*]; 5, (*E,E*)-farnesol; IS, internal standard. Abundance is scaled to the highest peak of all panels in the figure. Compound abundance can be found in Table S12. [*], assessed for chirality (see Figure S53).

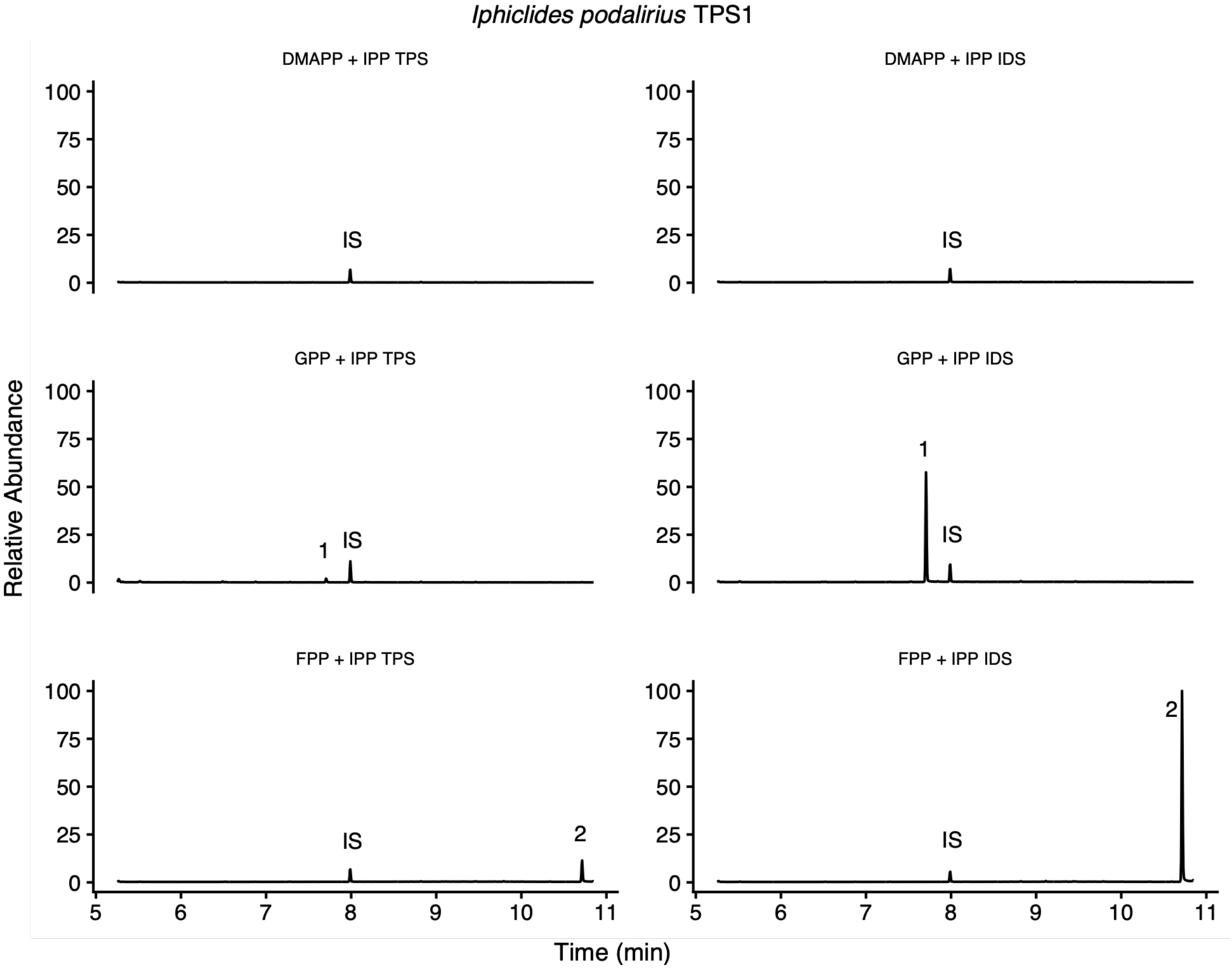


**Figure S16. TPS and IDS activity of recombinant *Iphiclides podalirius* TPS1.** Total ion chromatograms are shown for TPS (left) or IDS (right) assays with different substrate combinations. Terpene compounds were identified via comparison to authentic standards unless noted otherwise. Compounds are labeled as follows: 1, geraniol; 2, (*E*,*E*)-farnesol; IS, internal standard. Abundance is scaled to the highest peak of all panels in the figure. Compound abundance can be found in Table S13.

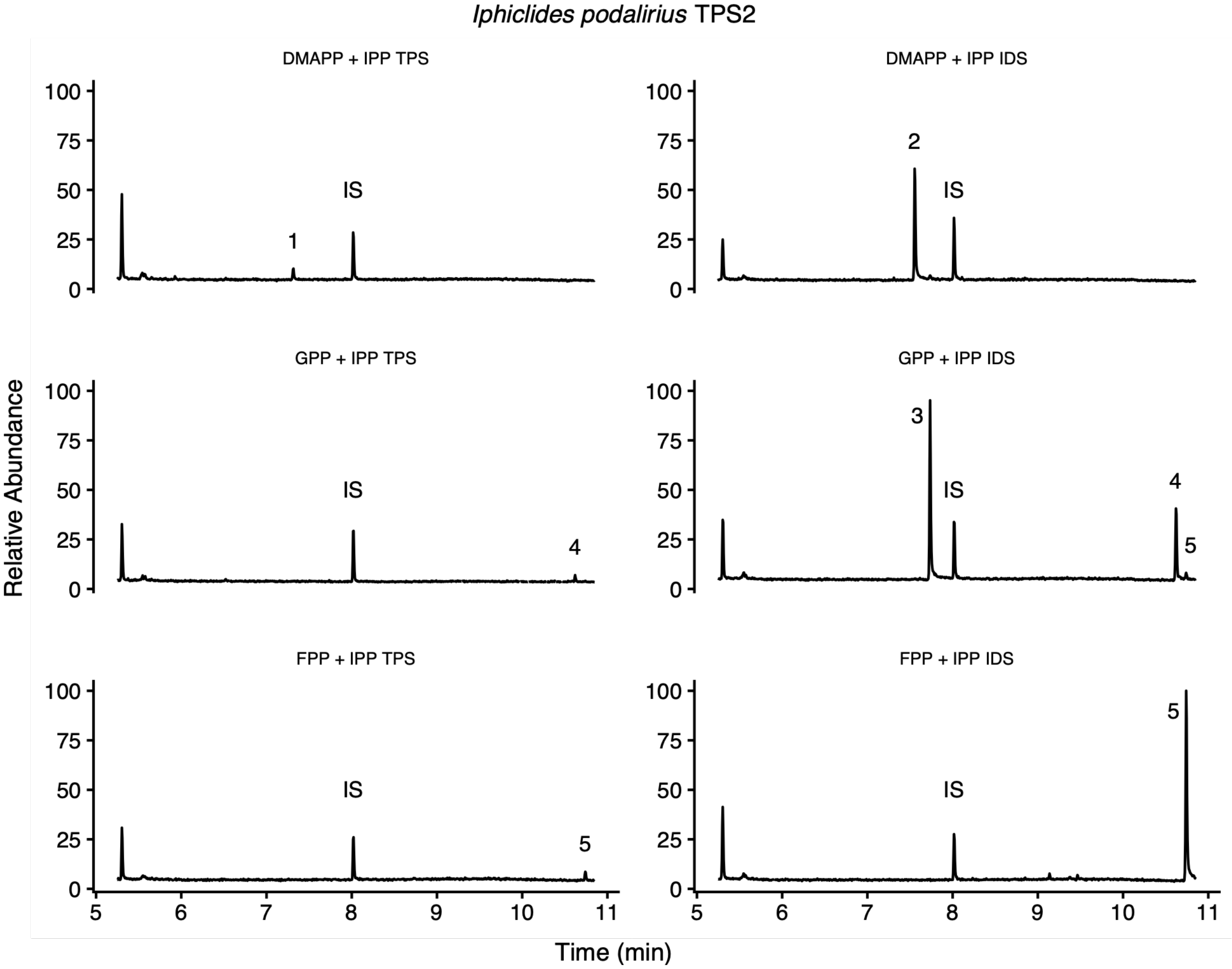


**Figure S17. TPS and IDS activity of recombinant *Iphiclides podalirius* TPS2.** Total ion chromatograms are shown for TPS (left) or IDS (right) assays with different substrate combinations. Terpene compounds were identified via comparison to authentic standards unless noted otherwise. Compounds are labeled as follows: 1, α-terpineol; 2, nerol; 3, geraniol; 4, (*Z,E*)-farnesol; 5, (*E,E*)-farnesol; IS, internal standard. Abundance is scaled to the highest peak of all panels in the figure. Compound abundance can be found in Table S14.

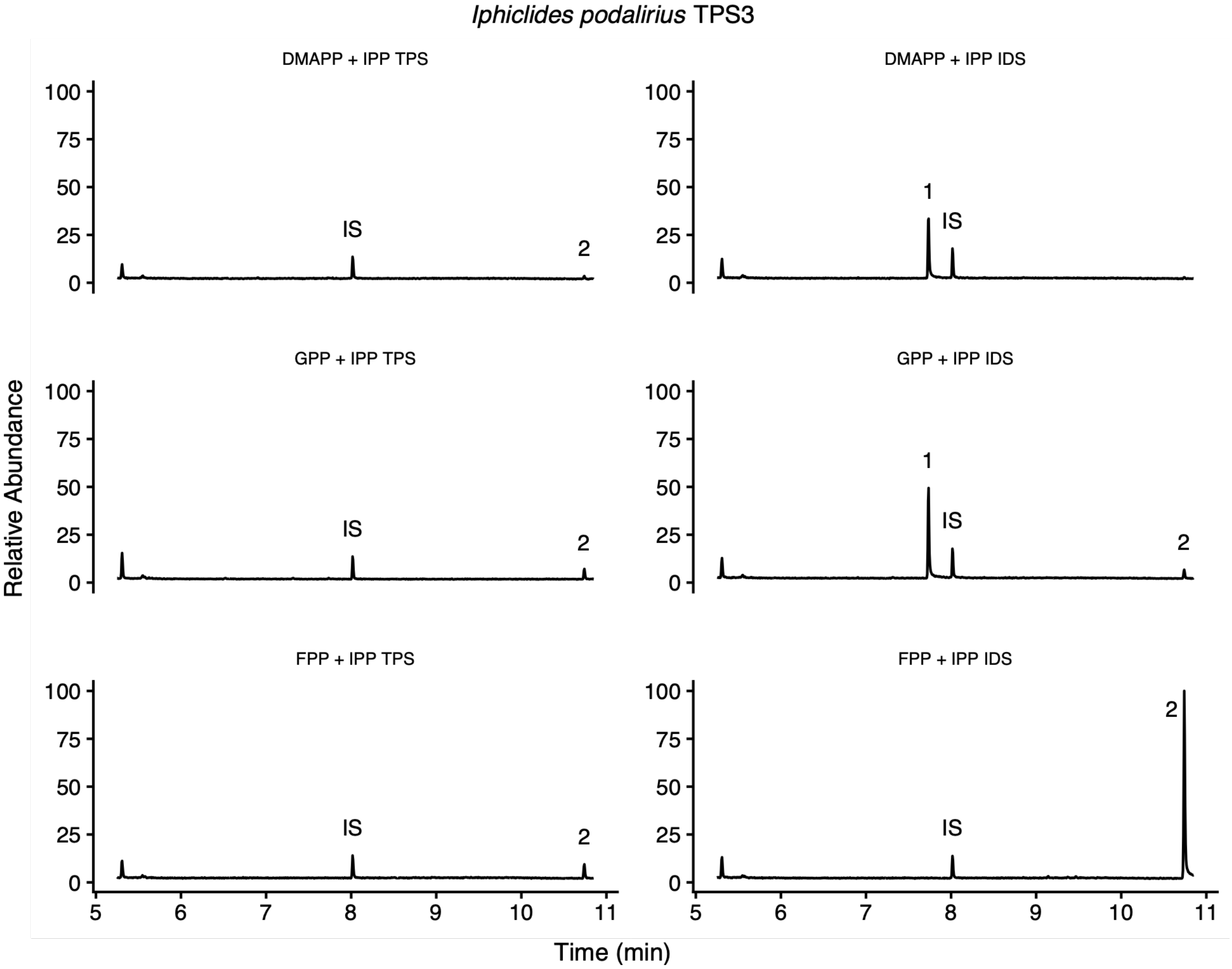


**Figure S18. TPS and IDS activity of recombinant from *Iphiclides podalirius* TPS3.** Total ion chromatograms are shown for TPS (left) or IDS (right) assays with different substrate combinations. Terpene compounds were identified via comparison to authentic standards unless noted otherwise. Compounds are labeled as follows: 1, geraniol; 2, (*E*,*E*)-farnesol; IS, internal standard. Abundance is scaled to the highest peak of all panels in the figure. Compound abundance can be found in Table S15.

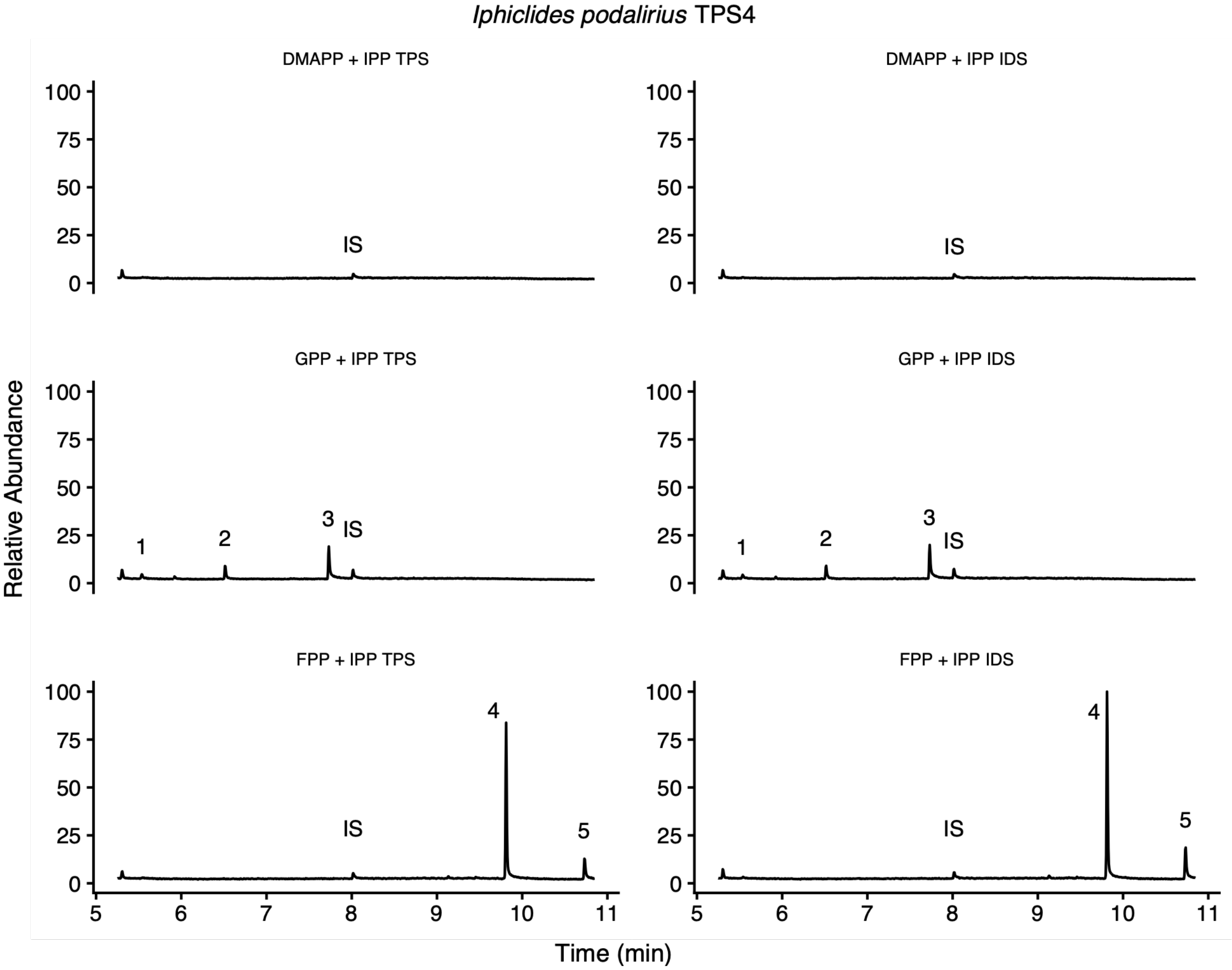


**Figure S19. TPS and IDS activity of recombinant *Iphiclides podalirius* TPS4.** Total ion chromatograms are shown for TPS (left) or IDS (right) assays with different substrate combinations. Terpene compounds were identified via comparison to authentic standards unless noted otherwise. Compounds are labeled as follows: 1, β-myrcene; 2, linalool*; 3, geraniol; 4, nerolidol*; 5, (*E,E*)-farnesol; IS, internal standard. Abundance is scaled to the highest peak of all panels in the figure. Compound abundance can be found in Table S16. *, assessed for chirality (see Figure S53).

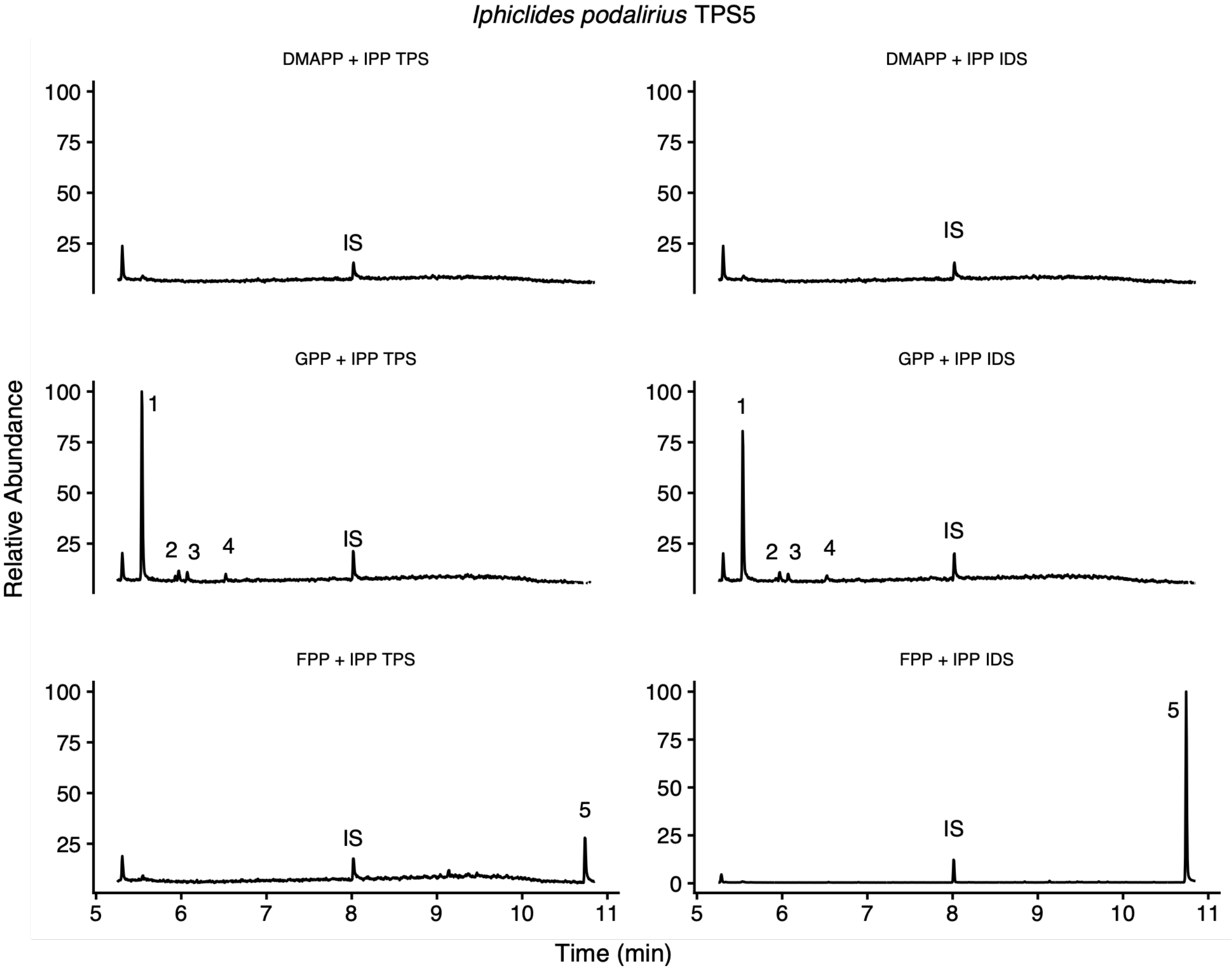


**Figure S20. TPS and IDS activity of recombinant *Iphiclides podalirius* TPS5.** Total ion chromatograms are shown for TPS (left) or IDS (right) assays with different substrate combinations. Terpene compounds were identified via comparison to authentic standards unless noted otherwise. Compounds are labeled as follows: 1, β-myrcene; 2, (*Z*)-β-ocimene; 3, (*E*)-β-ocimene; 4, linalool; 5, (*E,E*)-farnesol; IS, internal standard. Abundance is scaled to the highest peak of all panels in the figure. Compound abundance can be found in Table S17.

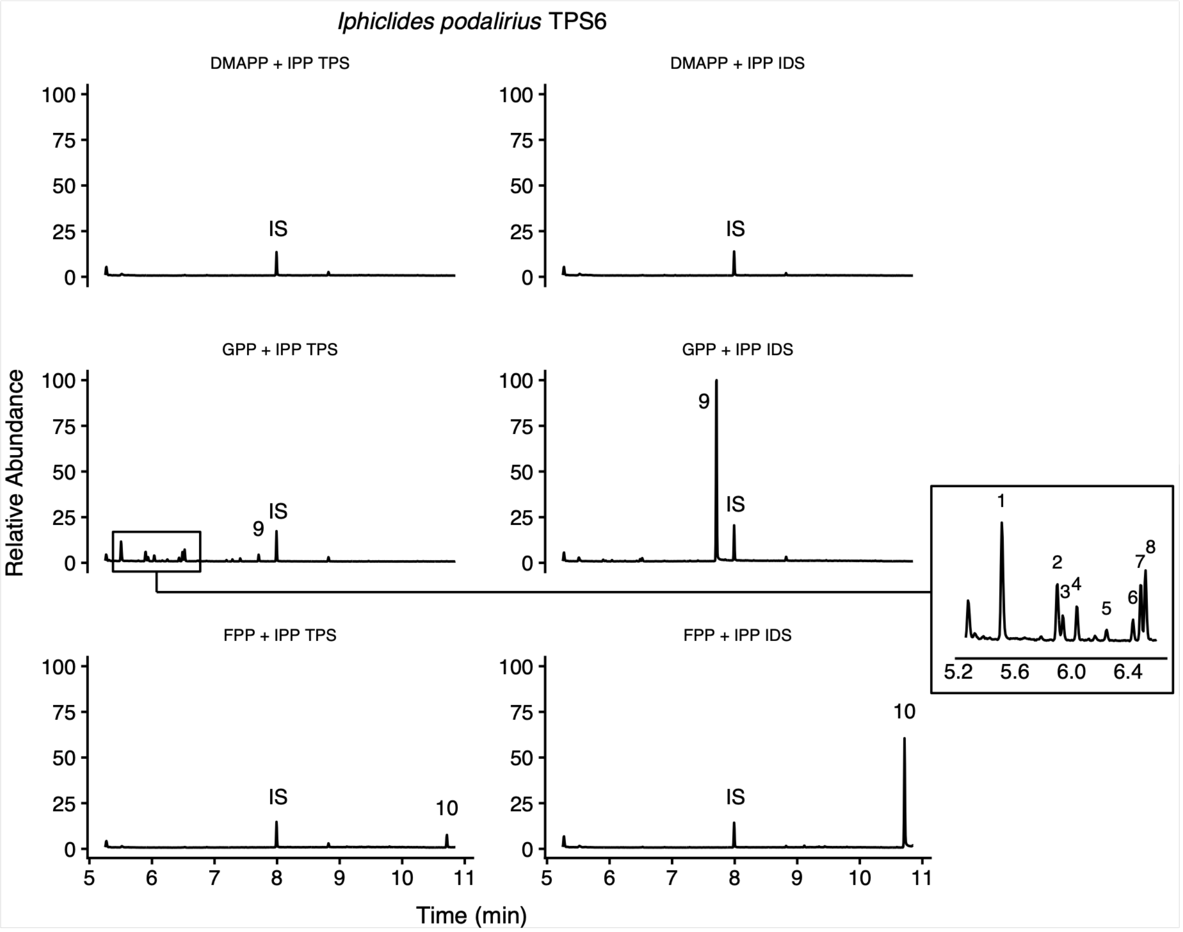


**Figure S21. TPS and IDS activity of recombinant *Iphiclides podalirius* TPS6.** Total ion chromatograms are shown for TPS (left) or IDS (right) assays with different substrate combinations. Terpene compounds were identified via comparison to authentic standards unless noted otherwise. Compounds are labeled as follows: 1, β-myrcene; 2, limonene; 3, (*Z*)-β-ocimene; 4, (*E*)-β-ocimene; 5, cyclic monoterpene 4 (RI=1074.6); 6, cyclic monoterpene 5 (RI=1095.5); 7, linalool; 8, cyclic monoterpene 6 (RI=1106.0); 9, geraniol; 10, (*E,E*)-farnesol; IS, internal standard. Abundance is scaled to the highest peak of all panels in the figure. Compound abundance can be found in Table S18.

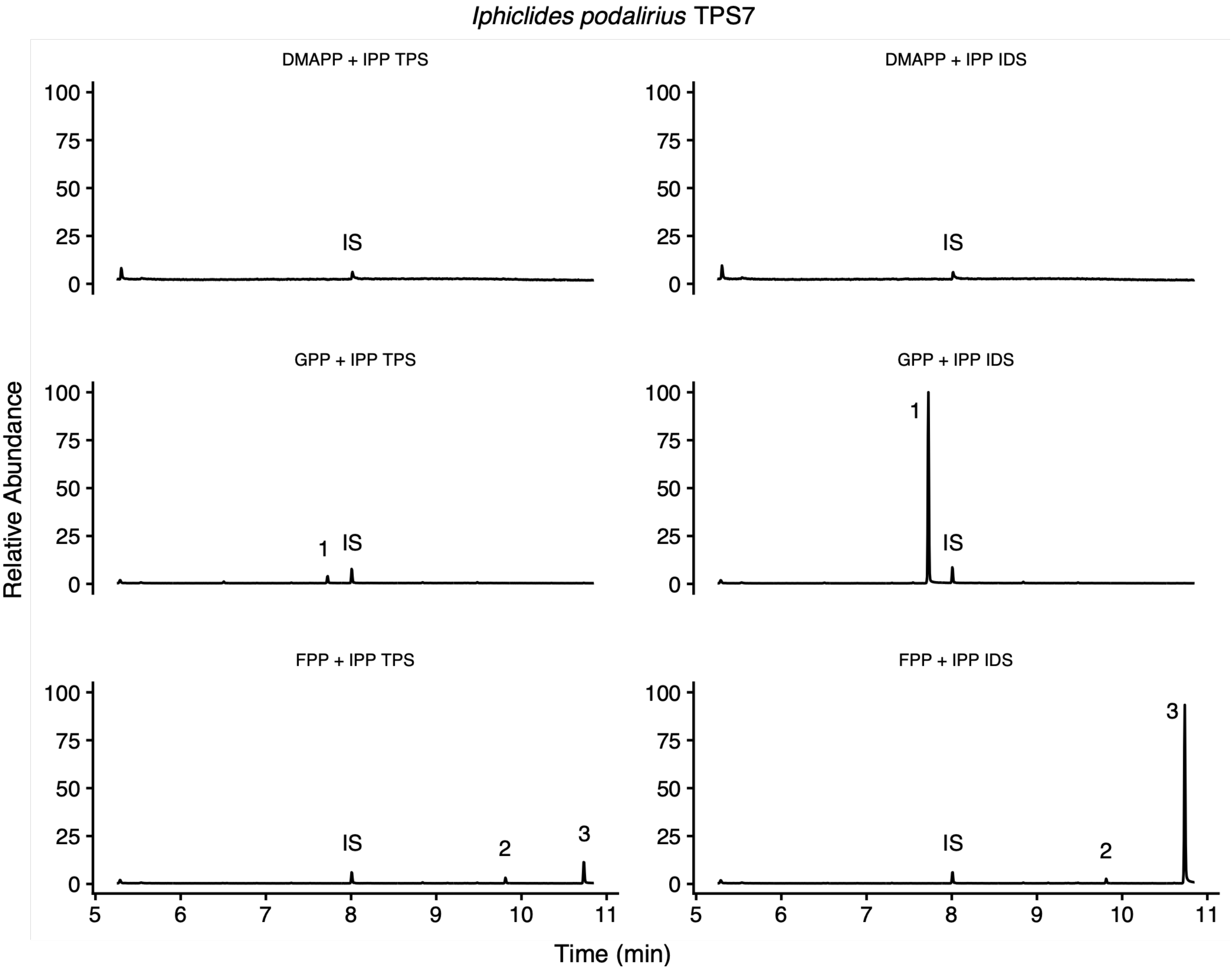


**Figure S22. TPS and IDS activity of recombinant *Iphiclides podalirius* TPS7**. Total ion chromatograms are shown for TPS (left) or IDS (right) assays with different substrate combinations. Terpene compounds were identified via comparison to authentic standards unless noted otherwise. Compounds are labeled as follows: 1, geraniol; 2, nerolidol[*]; 3, (*E*,*E*)-farnesol; IS, internal standard. Abundance is scaled to the highest peak of all panels in the figure. Compound abundance can be found in Table S19. [*], assessed for chirality (see Figure S53).

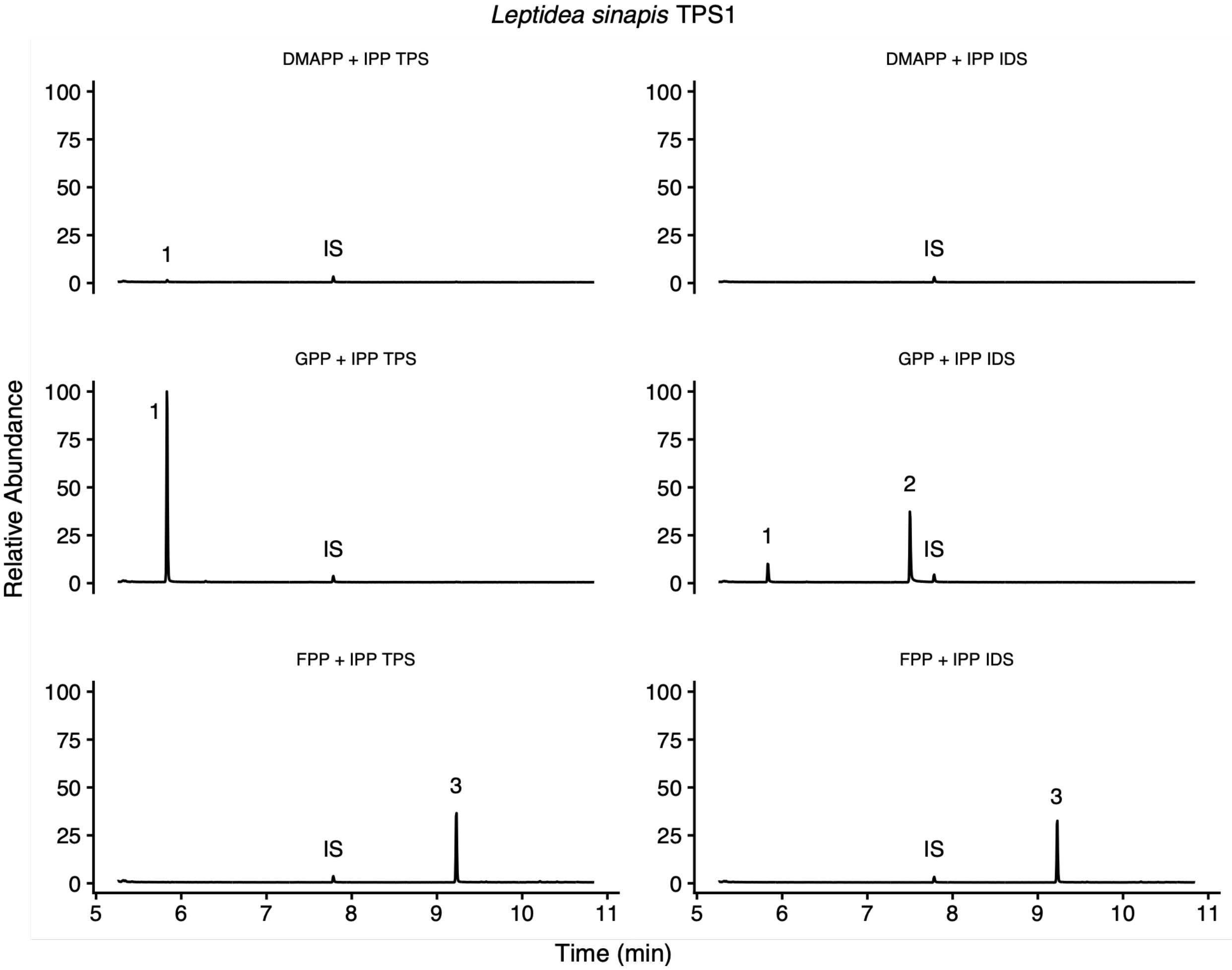


**Figure S23. TPS and IDS activity of recombinant *Leptidea sinapis* TPS1.** Total ion chromatograms are shown for TPS (left) or IDS (right) assays with different substrate combinations. Terpene compounds were identified via comparison to authentic standards unless noted otherwise. Compounds are labeled as follows: 1, (*E*)-β-ocimene; 2, geraniol; 3, (*E,E*)-α-farnesene (RI=1514.3)[†]; IS, internal standard. Abundance is scaled to the highest peak of all panels in the figure. Compound abundance can be found in Table S20. [†], putatively identified via comparisons to Wiley Registry/NIST EI mass spectral library entries.

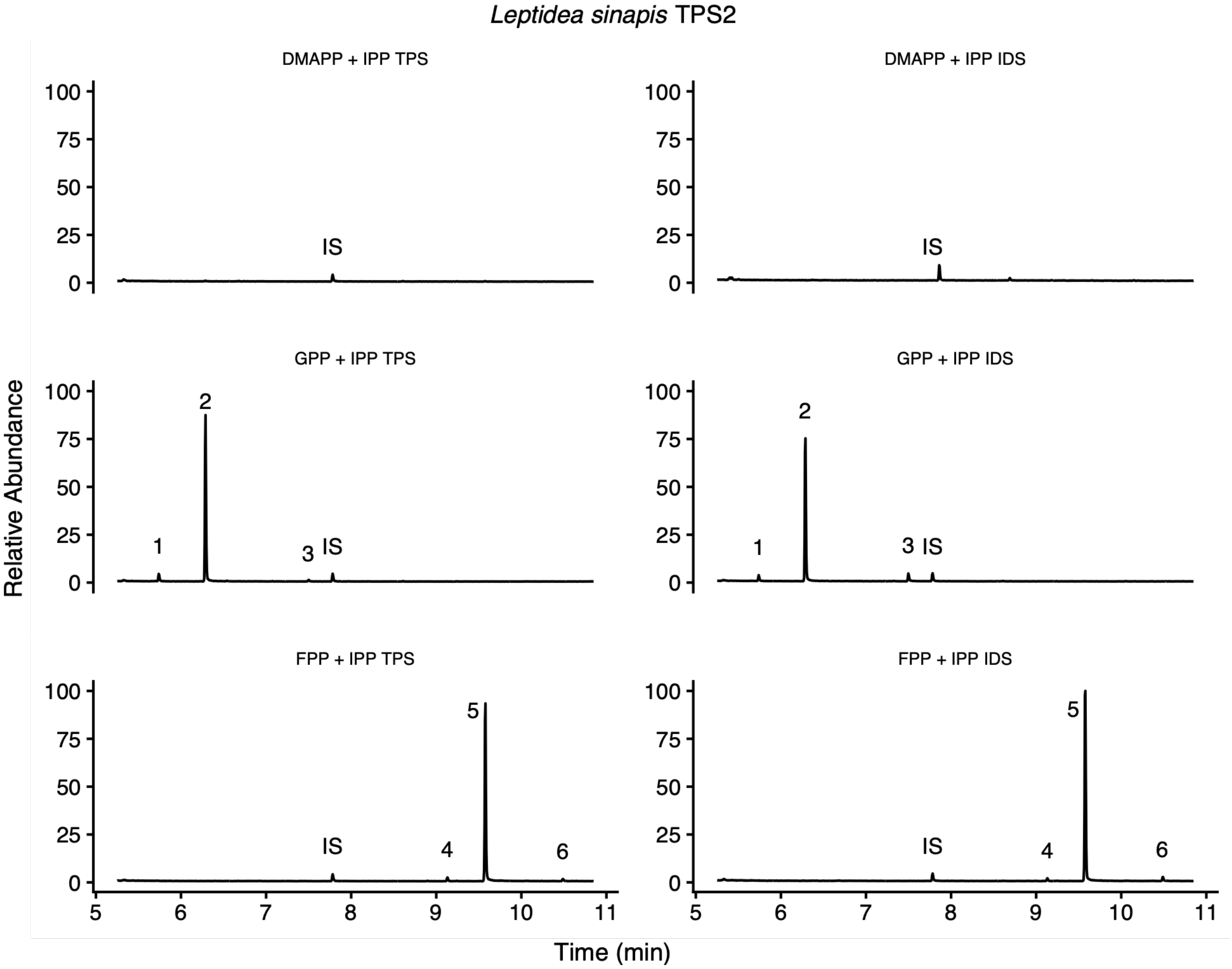


**Figure S24. TPS and IDS activity of recombinant *Leptidea sinapis* TPS2.** Total ion chromatograms are shown for TPS (left) or IDS (right) assays with different substrate combinations. Terpene compounds were identified via comparison to authentic standards unless noted otherwise. Compounds are labeled as follows: 1, (*Z*)-β-ocimene; 2, linalool[*]; 3, geraniol; 4, (*Z*,*E*)-α-farnesene (RI=1499.4)[†]; 5, nerolidol[*]; 6, (*E*,*E*)-farnesol; IS, internal standard. Abundance is scaled to the highest peak of all panels in the figure. Compound abundance can be found in Table S21. [*], assessed for chirality (see Figure S53). [†], putatively identified via comparisons to Wiley Registry/NIST EI mass spectral library entries.

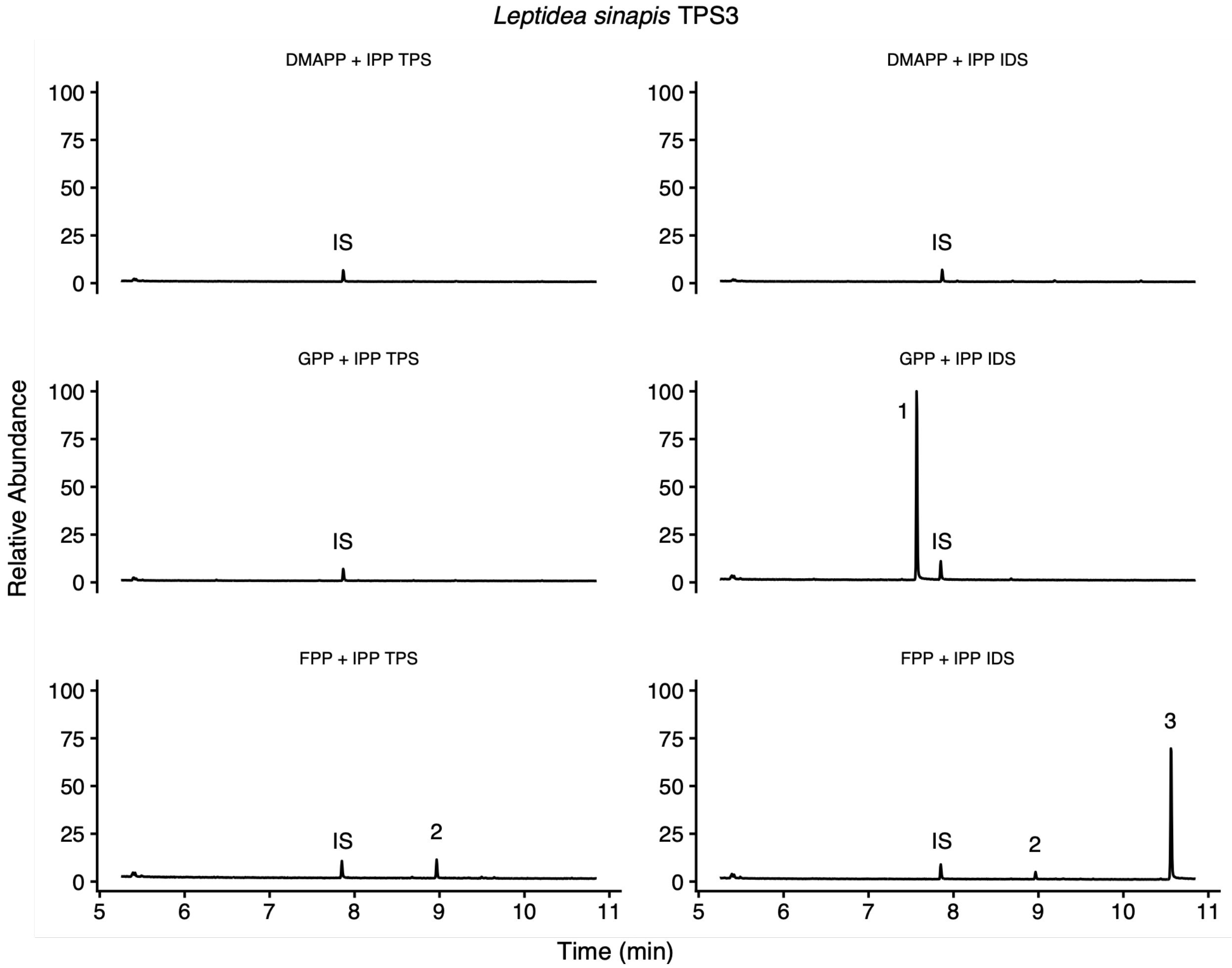


**Figure S25. TPS and IDS activity of recombinant *Leptidea sinapis* TPS3.** Total ion chromatograms are shown for TPS (left) or IDS (right) assays with different substrate combinations. Terpene compounds were identified via comparison to authentic standards unless noted otherwise. Compounds are labeled as follows: 1, geraniol; 2, (*E*)-β-farnesene; 3, (*E,E*)-farnesol; IS, internal standard. Abundance is scaled to the highest peak of all panels in the figure. Compound abundance can be found in Table S22.

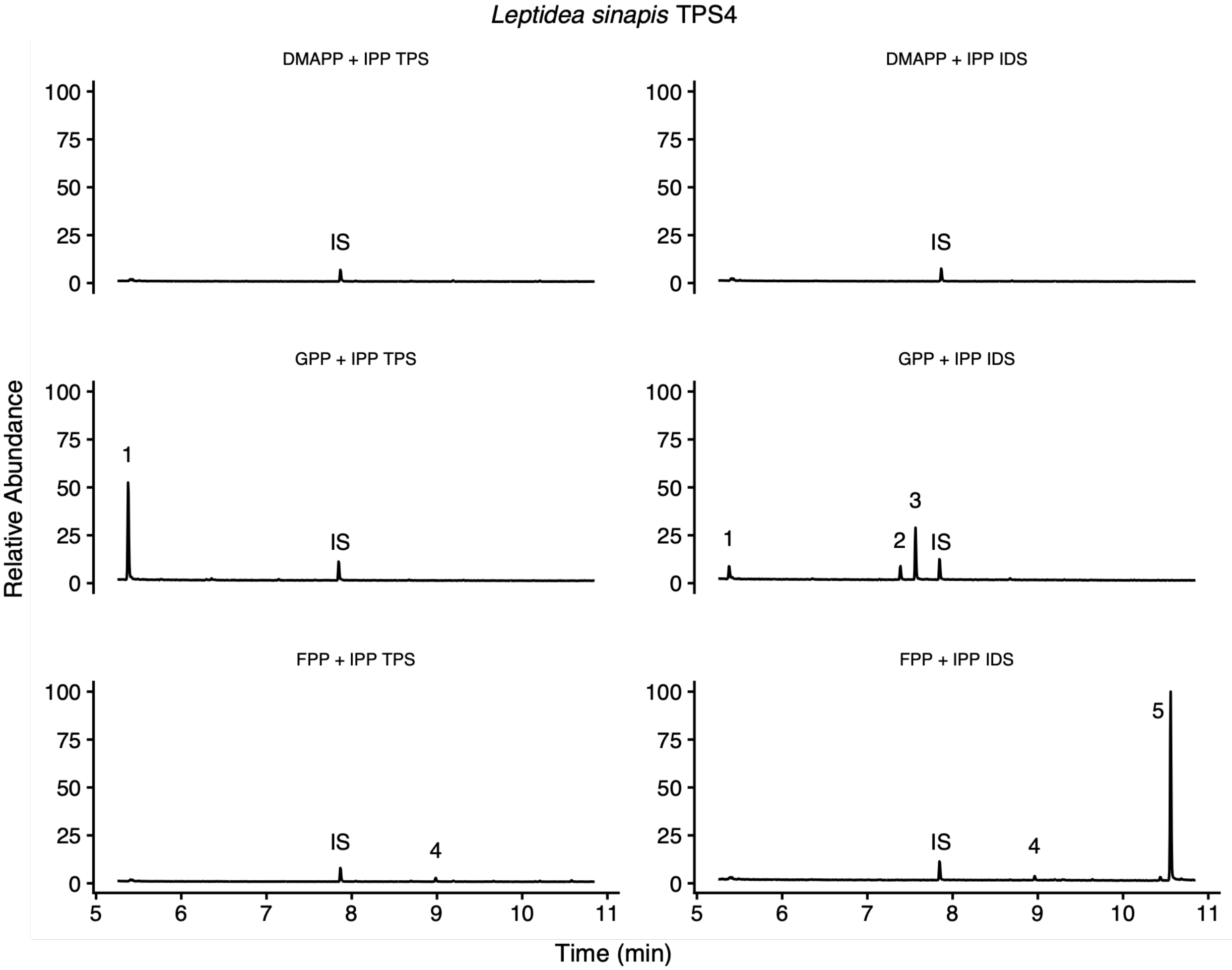


**Figure S26. TPS and IDS activity of recombinant *Leptidea sinapis* TPS4.** Total ion chromatograms are shown for TPS (left) or IDS (right) assays with different substrate combinations. Terpene compounds were identified via comparison to authentic standards unless noted otherwise. Compounds are labeled as follows: 1, β-myrcene; 2, nerol; 3, geraniol; 4, (*E*)-β-farnesene; 5, (*E*,*E*)-farnesol; IS, internal standard. Abundance is scaled to the highest peak of all panels in the figure. Compound abundance can be found in Table S23.

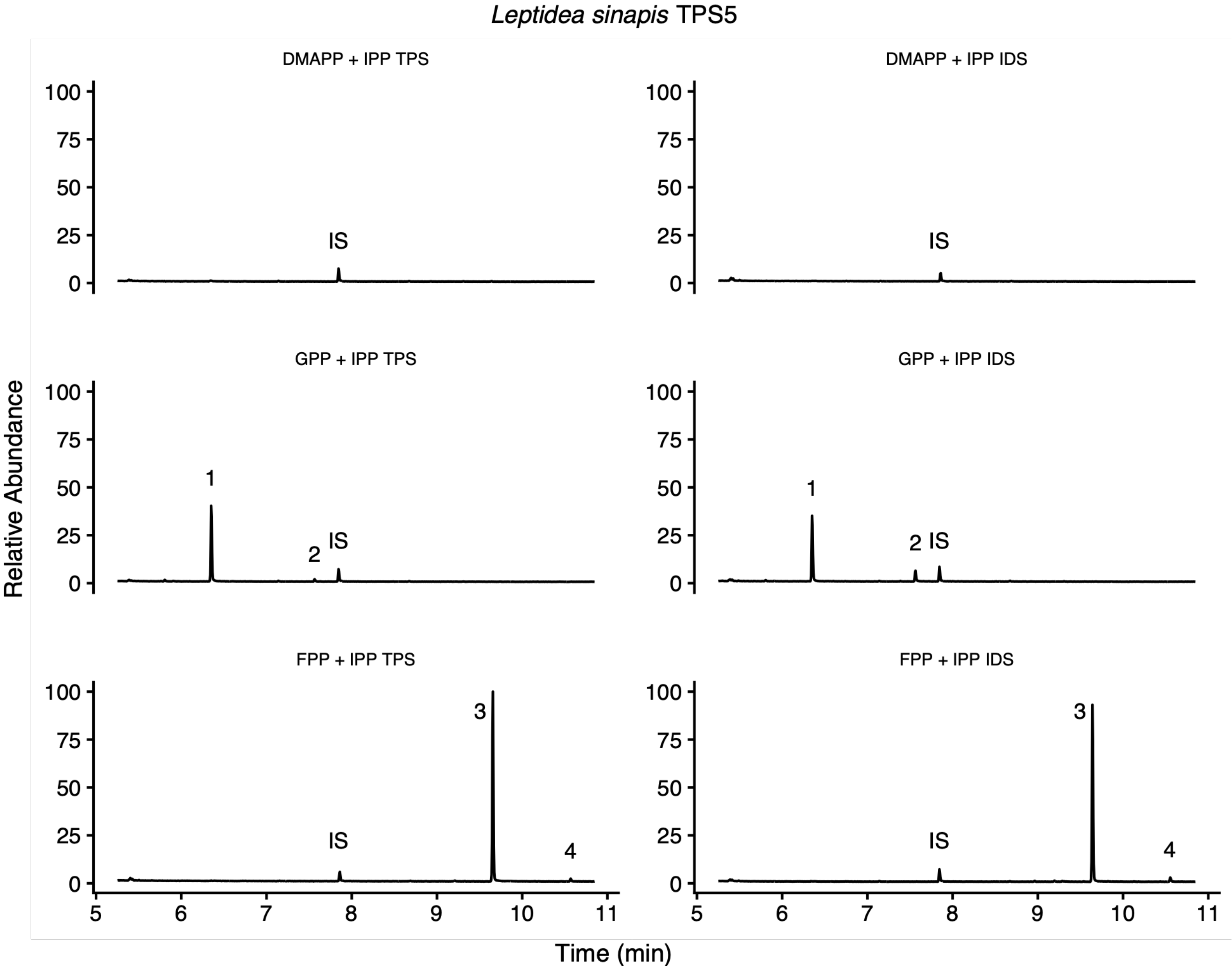


**Figure S27. TPS and IDS activity of recombinant *Leptidea sinapis* TPS5.** Total ion chromatograms are shown for TPS (left) or IDS (right) assays with different substrate combinations. Terpene compounds were identified via comparison to authentic standards unless noted otherwise. Compounds are labeled as follows: 1, linalool[*]; 2, geraniol; 3, nerolidol[*]; 4, (*E*,*E*)-farnesol; IS, internal standard. Abundance is scaled to the highest peak of all panels in the figure. Compound abundance can be found in Table S24. [*], assessed for chirality (see Figure S53).

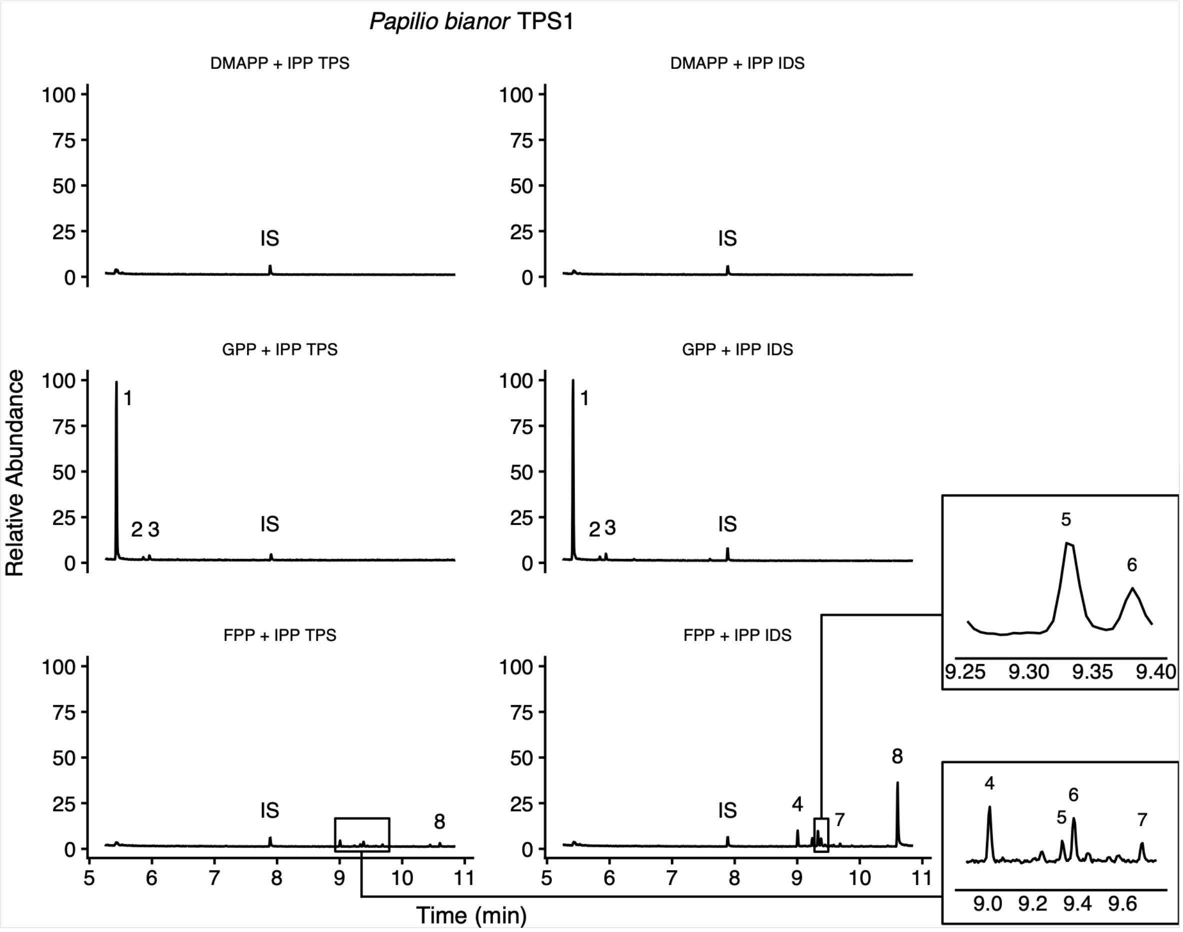


**Figure S28. TPS and IDS activity of recombinant *Papilio bianor* TPS1**. Total ion chromatograms are shown for TPS (left) or IDS (right) assays with different substrate combinations. Terpene compounds were identified via comparison to authentic standards unless noted otherwise. Compounds are labeled as follows: 1, β-myrcene; 2, (*Z*)-β-ocimene; 3, (*E*)-β-ocimene; 4, (*E*)-β-farnesene; 5, (*E*,*E*)-α-farnesene (RI=1514.3) [†]; 6, β-bisabolene; 7, nerolidol; 8, (*E*,*E*)-farnesol; IS, internal standard. Abundance is scaled to the highest peak of all panels in the figure. Compound abundance can be found in Table S25. [†], putatively identified via comparisons to Wiley Registry/NIST EI mass spectral library entries.

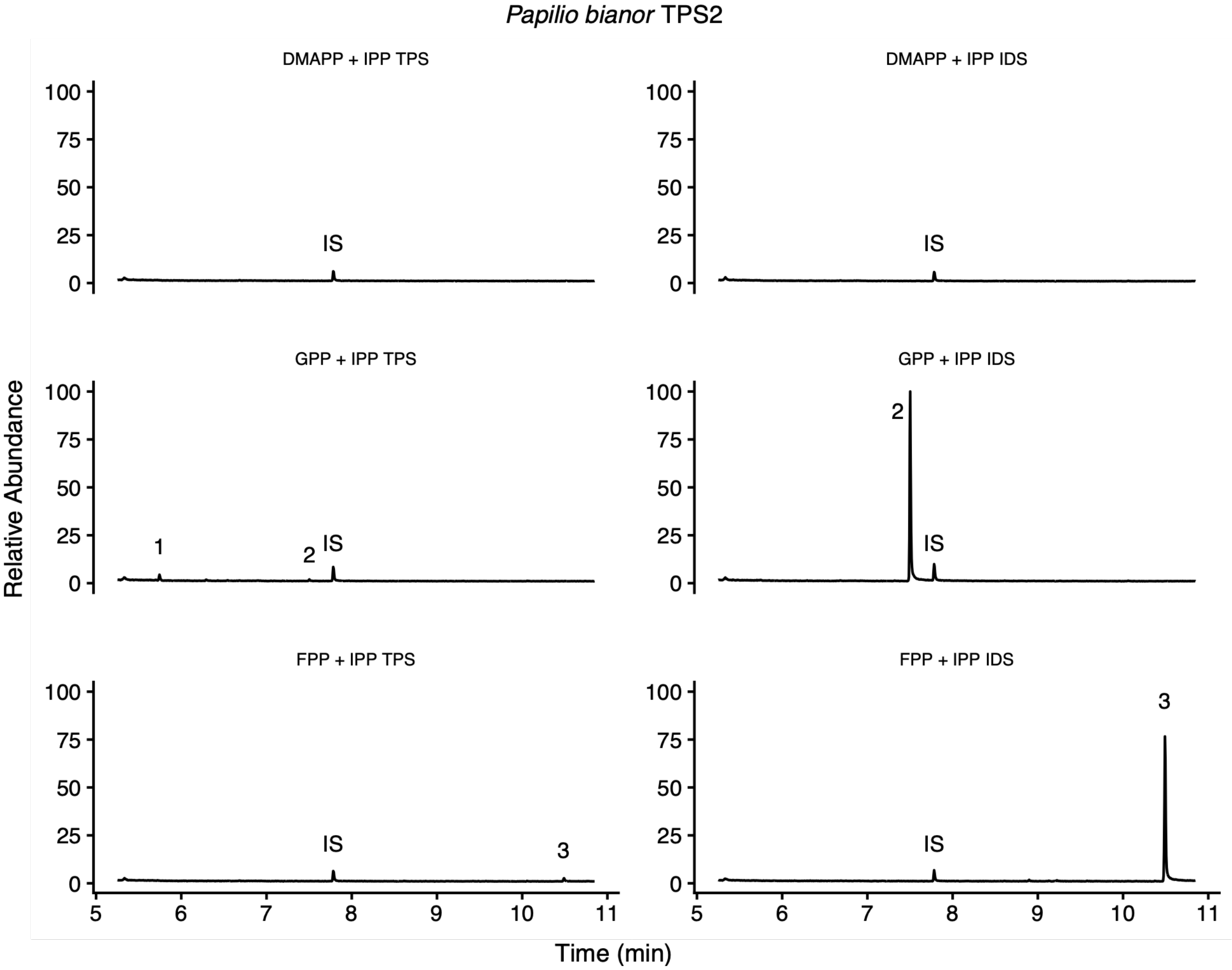


**Figure S29. TPS and IDS activity of recombinant *Papilio bianor* TPS2.** Total ion chromatograms are shown for TPS (left) or IDS (right) assays with different substrate combinations. Terpene compounds were identified via comparison to authentic standards unless noted otherwise. Compounds are labeled as follows: 1, (*Z*)-β-ocimene; 2, geraniol; 3, (*E,E*)-farnesol; IS, internal standard. Abundance is scaled to the highest peak of all panels in the figure. Compound abundance can be found in Table S26.

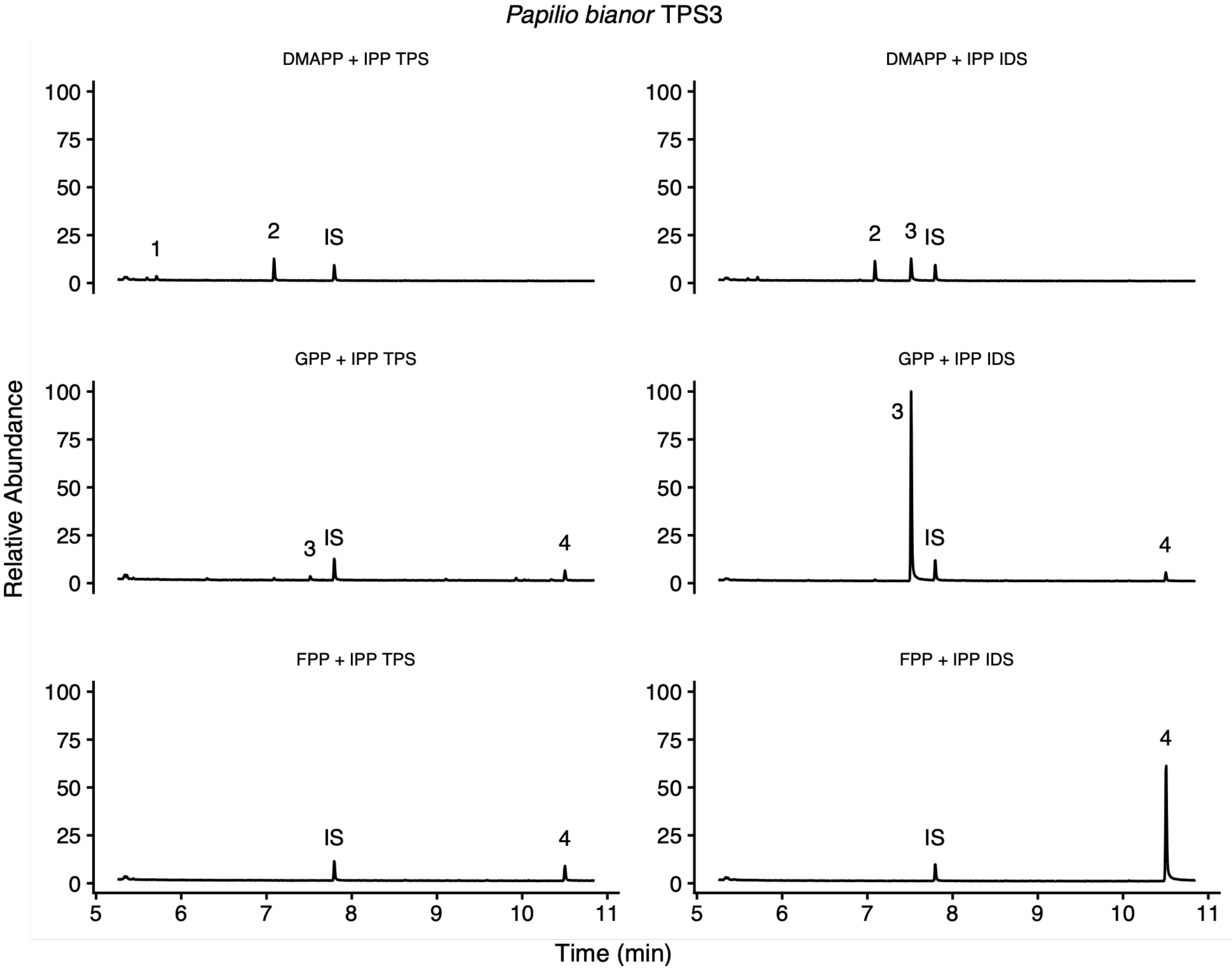


**Figure S30. TPS and IDS activity of recombinant *Papilio bianor* TPS3.** Total ion chromatograms are shown for TPS (left) or IDS (right) assays with different substrate combinations. Terpene compounds were identified via comparison to authentic standards unless noted otherwise. Compounds are labeled as follows: 1, limonene; 2, α-terpineol; 3, geraniol; 4, (*E*,*E*)-farnesol; IS, internal standard. Abundance is scaled to the highest peak of all panels in the figure. Compound abundance can be found in Table S27.

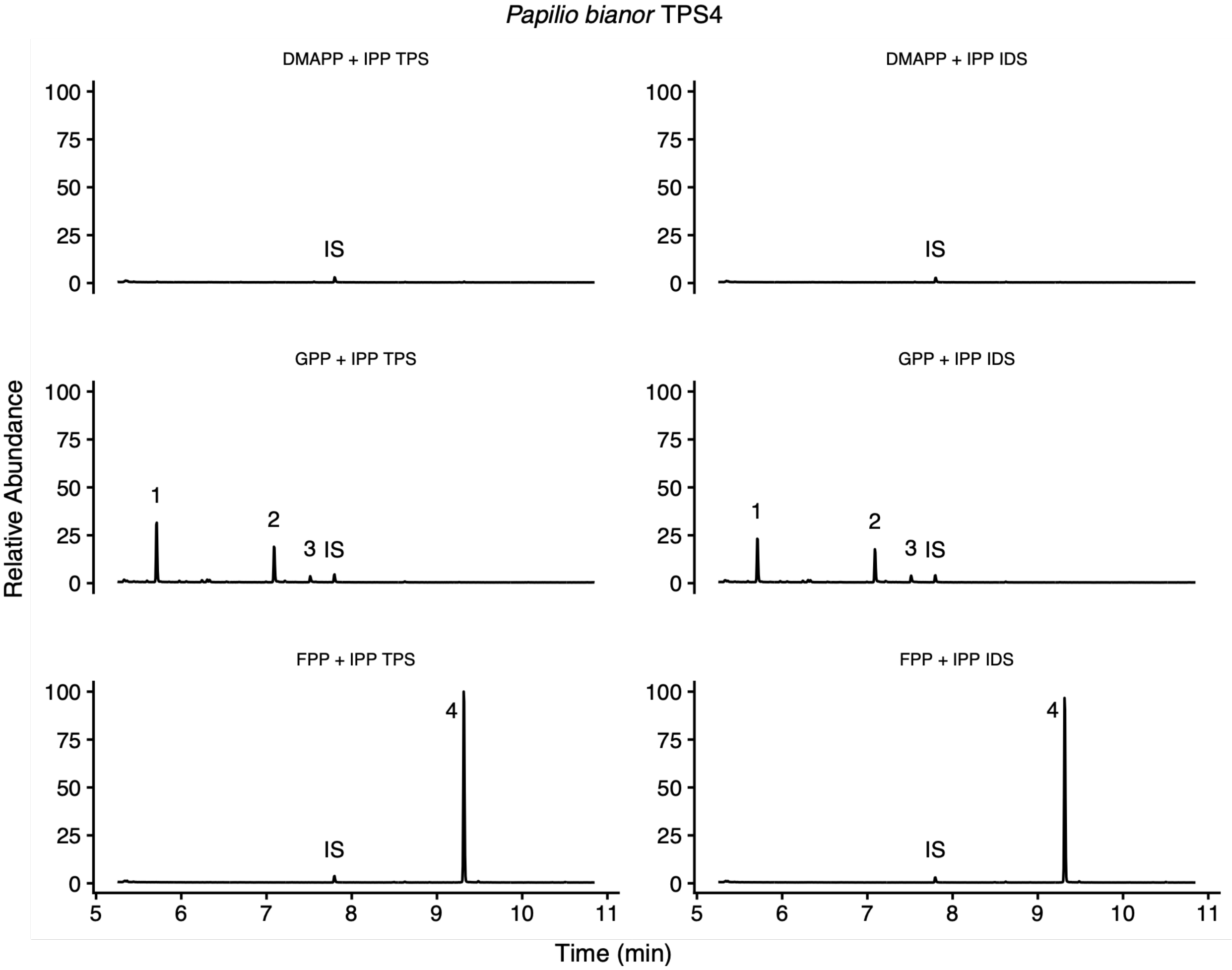


**Figure S31. TPS and IDS activity of recombinant *Papilio bianor* TPS4.** Total ion chromatograms are shown for TPS (left) or IDS (right) assays with different substrate combinations. Terpene compounds were identified via comparison to authentic standards unless noted otherwise. Compounds are labeled as follows: 1, limonene; 2, α-terpineol; 3, geraniol; 4, isodaucene (RI=1529.7)[†]; IS, internal standard. Abundance is scaled to the highest peak of all panels in the figure. Compound abundance can be found in Table S28. [†], putatively identified via comparisons to Wiley Registry/NIST EI mass spectral library entries.

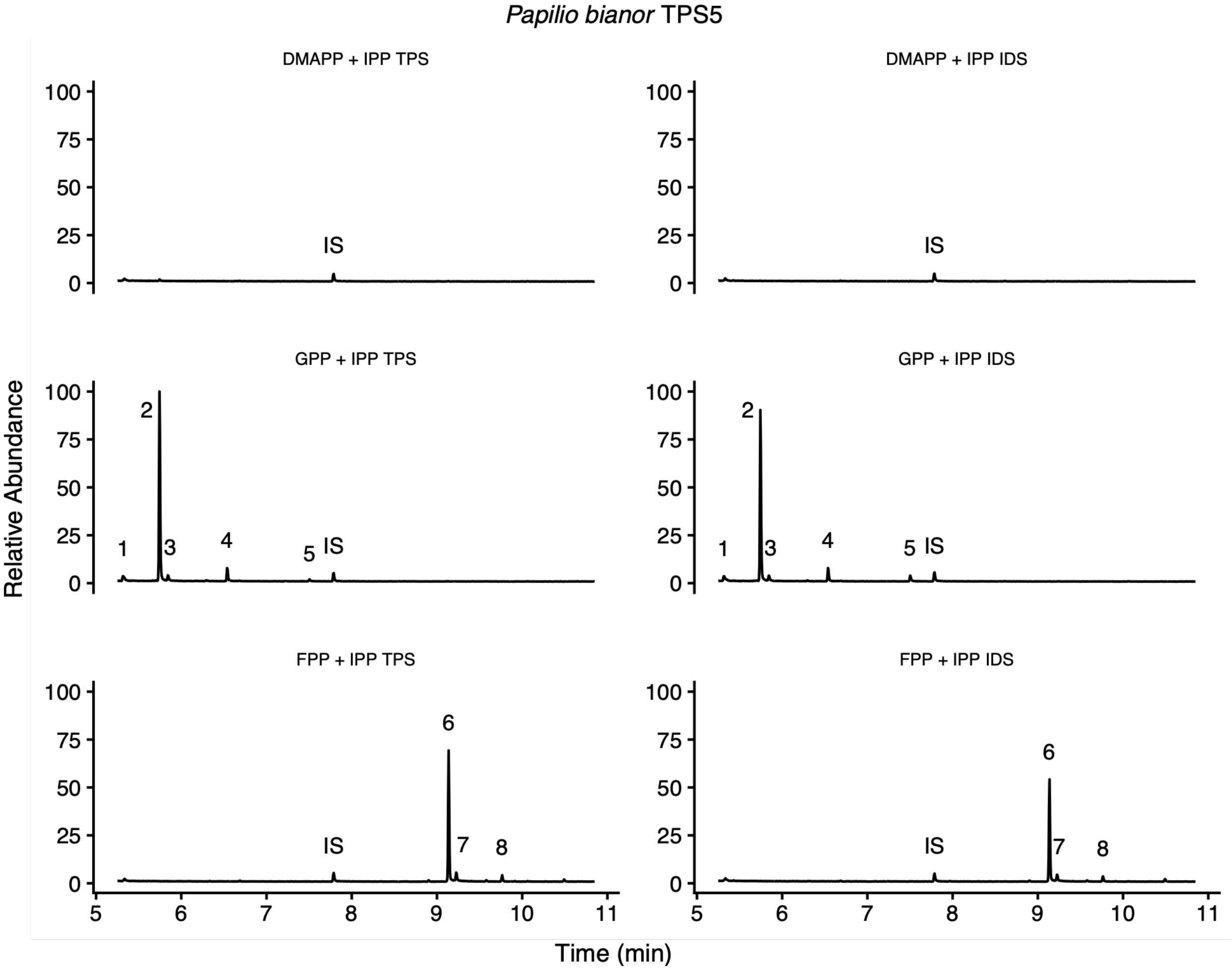


**Figure S32. TPS and IDS activity of recombinant *Papilio bianor* TPS5.** Total ion chromatograms are shown for TPS (left) or IDS (right) assays with different substrate combinations. Terpene compounds were identified via comparison to authentic standards unless noted otherwise. Compounds are labeled as follows: 1, β-myrcene; 2, (*Z*)-β-ocimene; 3*, (E)*- β-ocimene; 4, allocimene (RI=1132.6) †; 5, geraniol; 6, (*Z*,*E*)-α-farnesene (RI=1499.4) †; 7, (*E*,*E*)-α-farnesene (RI=1514.3) †; 8, nerolidol; IS, internal standard. Abundance is scaled to the highest peak of all panels in the figure. Compound abundance can be found in Table S29. †, putatively identified via comparisons to Wiley Registry/NIST EI mass spectral library entries.

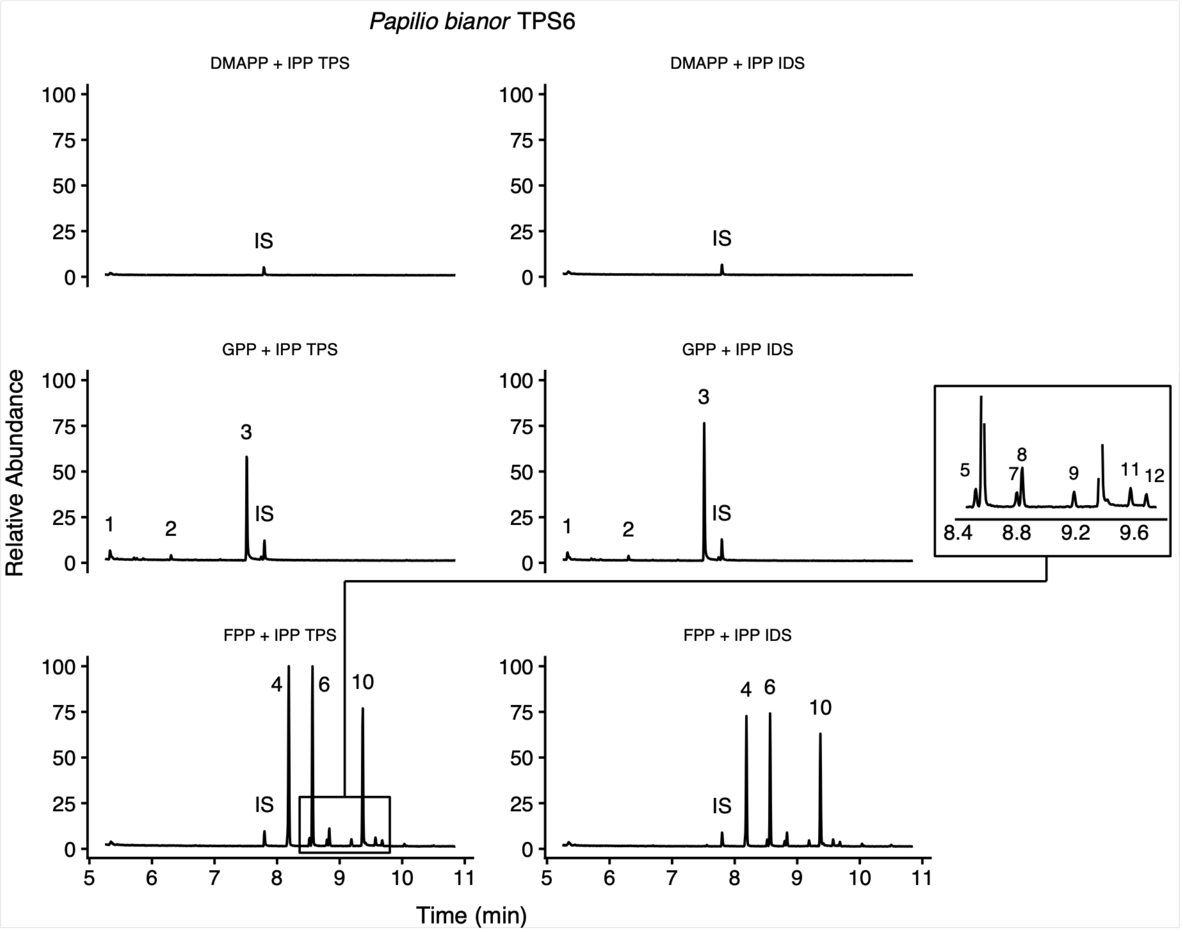


**Figure S33. TPS and IDS activity of recombinant *Papilio bianor* TPS6.** Total ion chromatograms are shown for TPS (left) or IDS (right) assays with different substrate combinations. Terpene compounds were identified via comparison to authentic standards unless noted otherwise. Compounds are labeled as follows: 1, β-myrcene; 2, linalool; 3, geraniol; 4, δ-elemene (RI=1353.8) [†]; 5, elemene isomer 1 (RI=1402.7) [†]; 6, β-elemene; 7, *(E)*-β-caryophyllene; 8, γ-elemene (RI=1451.8) [†]; 9, germacrene D; 10, shyobunol (RI=1537.6) [†]; 11, cyclic sesquiterpene 13 (RI=1571.0); 12, germacrene B; IS, internal standard. Abundance is scaled to the highest peak of all panels in the figure. Compound abundance can be found in Table S30. [†], putatively identified via comparisons to Wiley Registry/NIST EI mass spectral library entries.

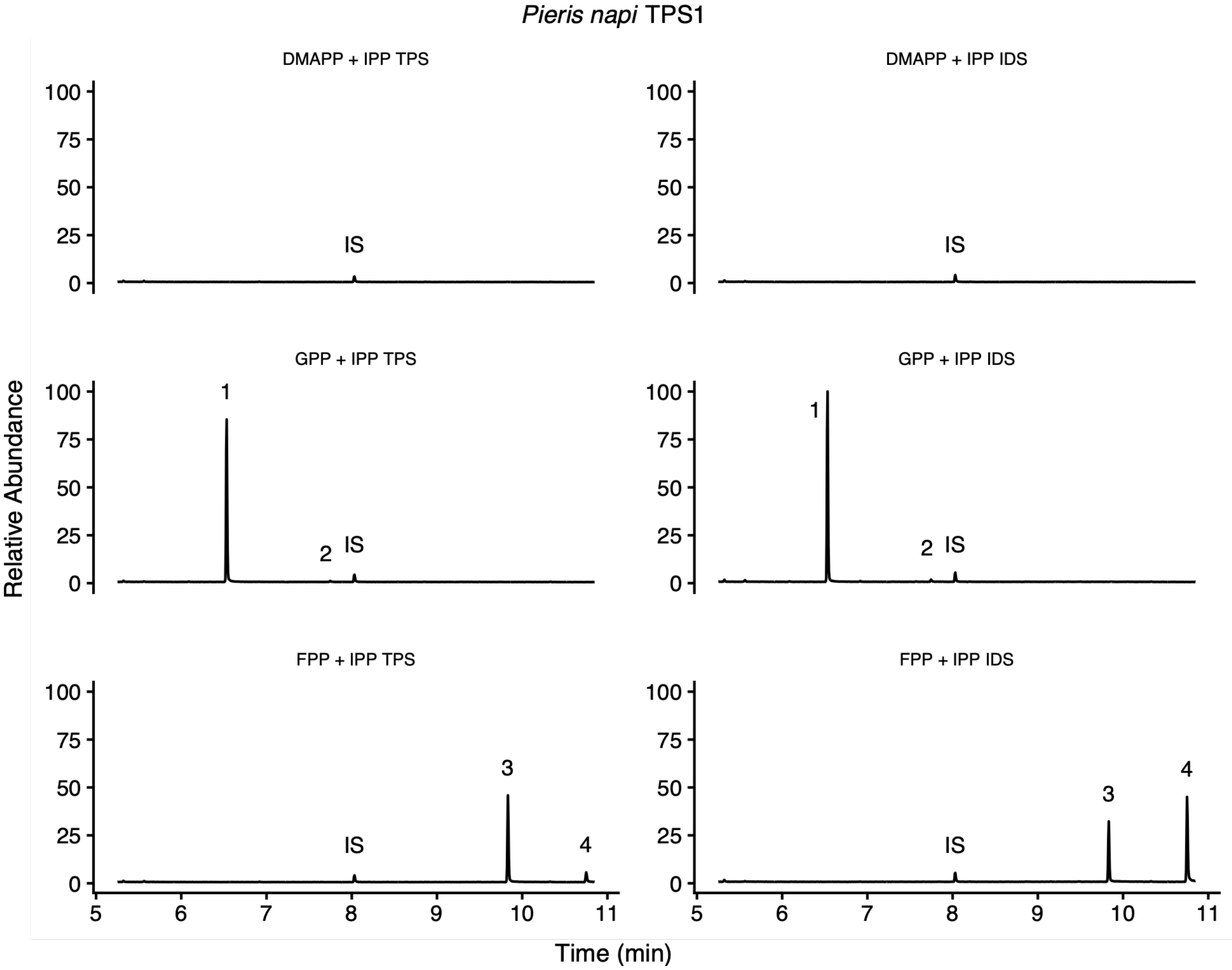


**Figure S34. TPS and IDS activity of recombinant *Pieris napi* TPS1.** Total ion chromatograms are shown for TPS (left) or IDS (right) assays with different substrate combinations. Terpene compounds were identified via comparison to authentic standards unless noted otherwise. Compounds are labeled as follows: 1, linalool[*]; 2, geraniol; 3, nerolidol[*]; 4, *(E,E*)-farnesol; IS, internal standard. Abundance is scaled to the highest peak of all panels in the figure. Compound abundance can be found in Table S31. [*], assessed for chirality (see Figure S53).

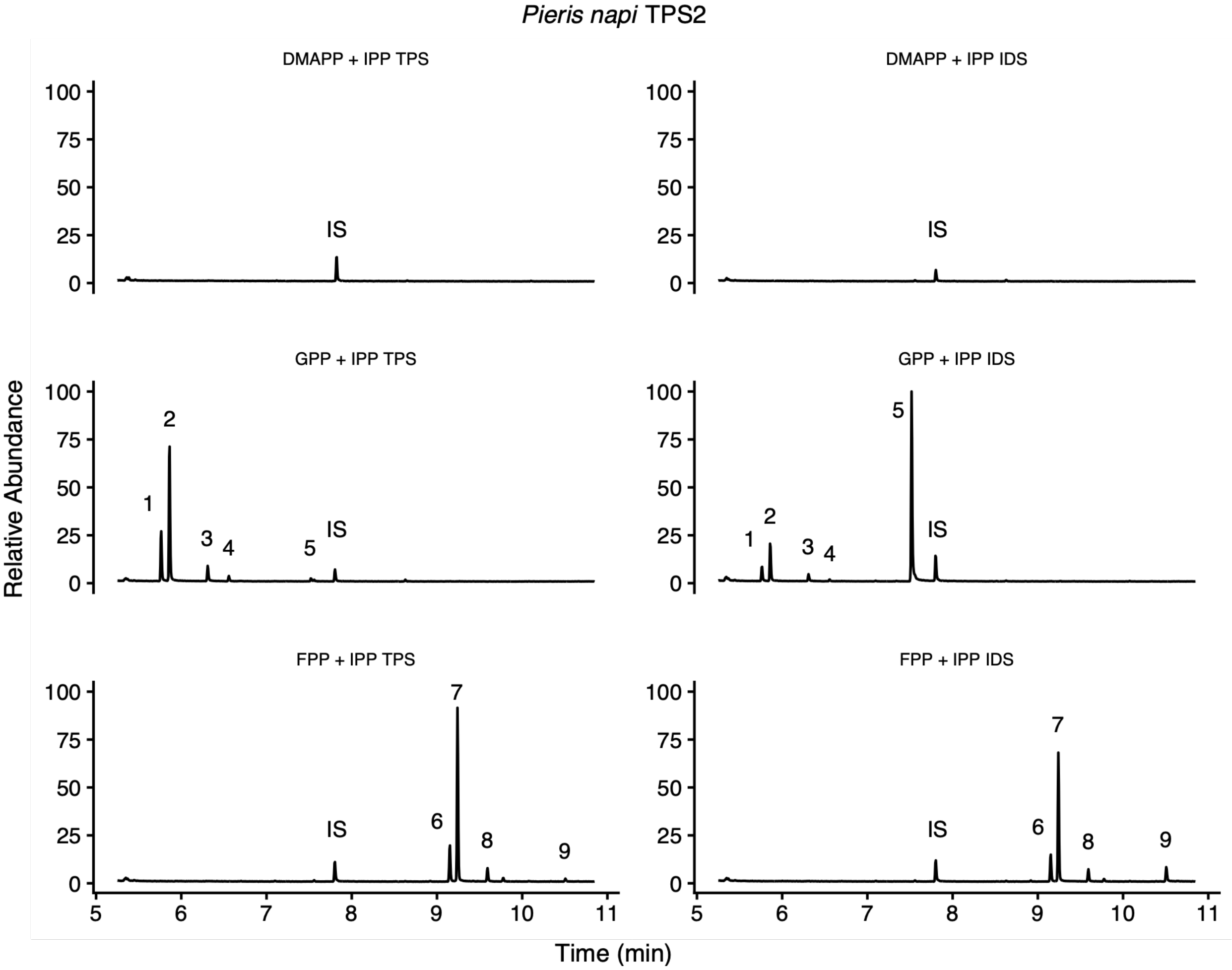


**Figure S35. TPS and IDS activity of recombinant *Pieris napi* TPS2.** Total ion chromatograms are shown for TPS (left) or IDS (right) assays with different substrate combinations. Terpene compounds were identified via comparison to authentic standards unless noted otherwise. Compounds are labeled as follows: 1, (*Z*)-β-ocimene; 2, (*E*)-β-ocimene; 3, linalool; 4, alloocimene (RI=1132.6) [†]; 5, geraniol; 6, (*Z,E*)-α-farnesene (RI=1499.4) [†]; 7, (*E,E*)-α-farnesene (RI=1514.3) [†]; 8, nerolidol[*]; 9, (*E,E*)-farnesol; IS, internal standard. Abundance is scaled to the highest peak of all panels in the figure. Compound abundance can be found in Table S32. [*], assessed for chirality (see Figure S53). [†], putatively identified via comparisons to Wiley Registry/NIST EI mass spectral library entries.

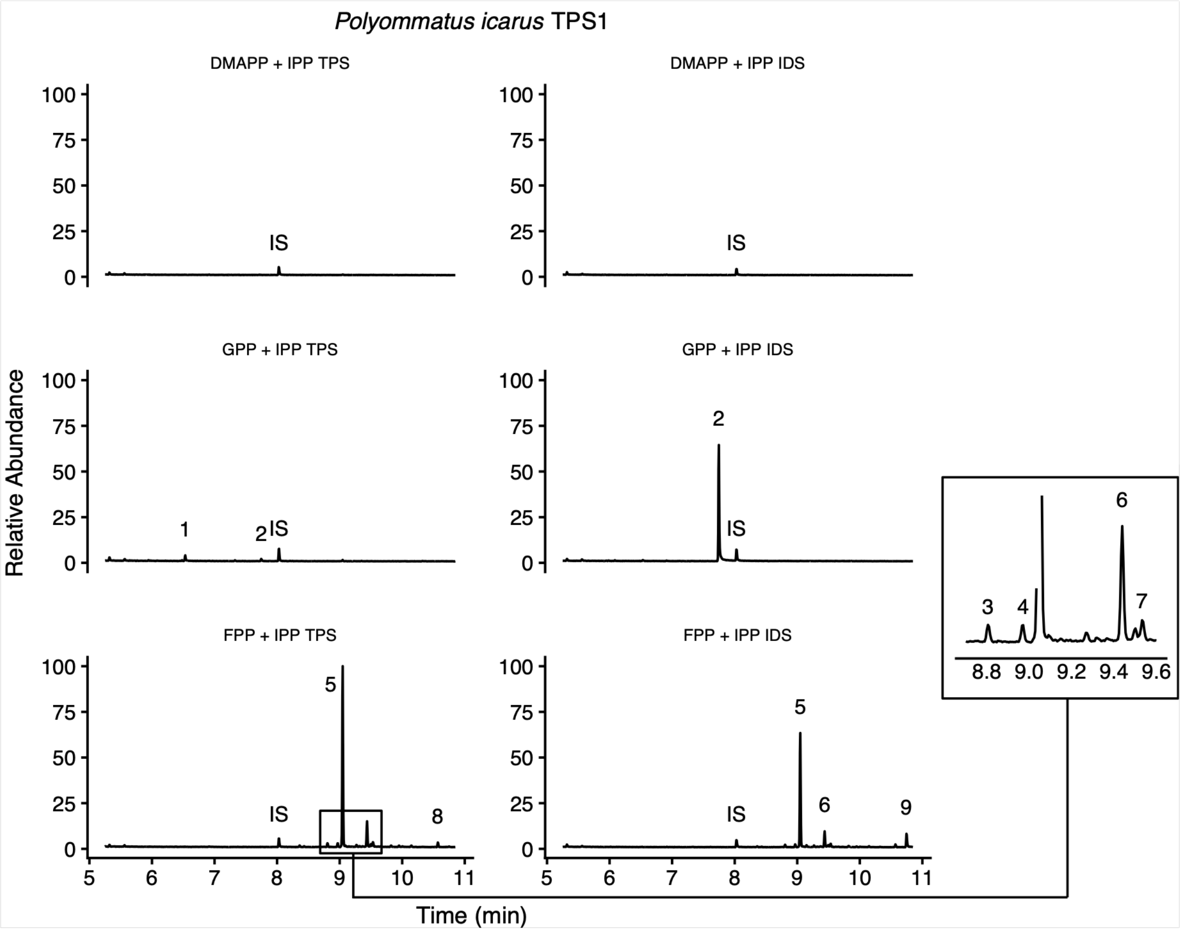


**Figure S36. TPS and IDS activity of recombinant *Polyommatus icarus* TPS1.** Total ion chromatograms are shown for TPS (left) or IDS (right) assays with different substrate combinations. Terpene compounds were identified via comparison to authentic standards unless noted otherwise. Compounds are labeled as follows: 1, linalool; 2, geraniol; 3, cyclic sesquiterpene 3 (RI=1409.9); 4, cyclic sesquiterpene 4 (RI=1435.0); 5, *(E)*-β-caryophyllene; 6, germacrene D; 7, cyclic sesquiterpene 11 (RI=1524.2); 8, cyclic sesquiterpene 18 (RI=1700.1); 9, *(E,E)*-farnesol; IS, internal standard. Abundance is scaled to the highest peak of all panels in the figure. Compound abundance can be found in Table S33.

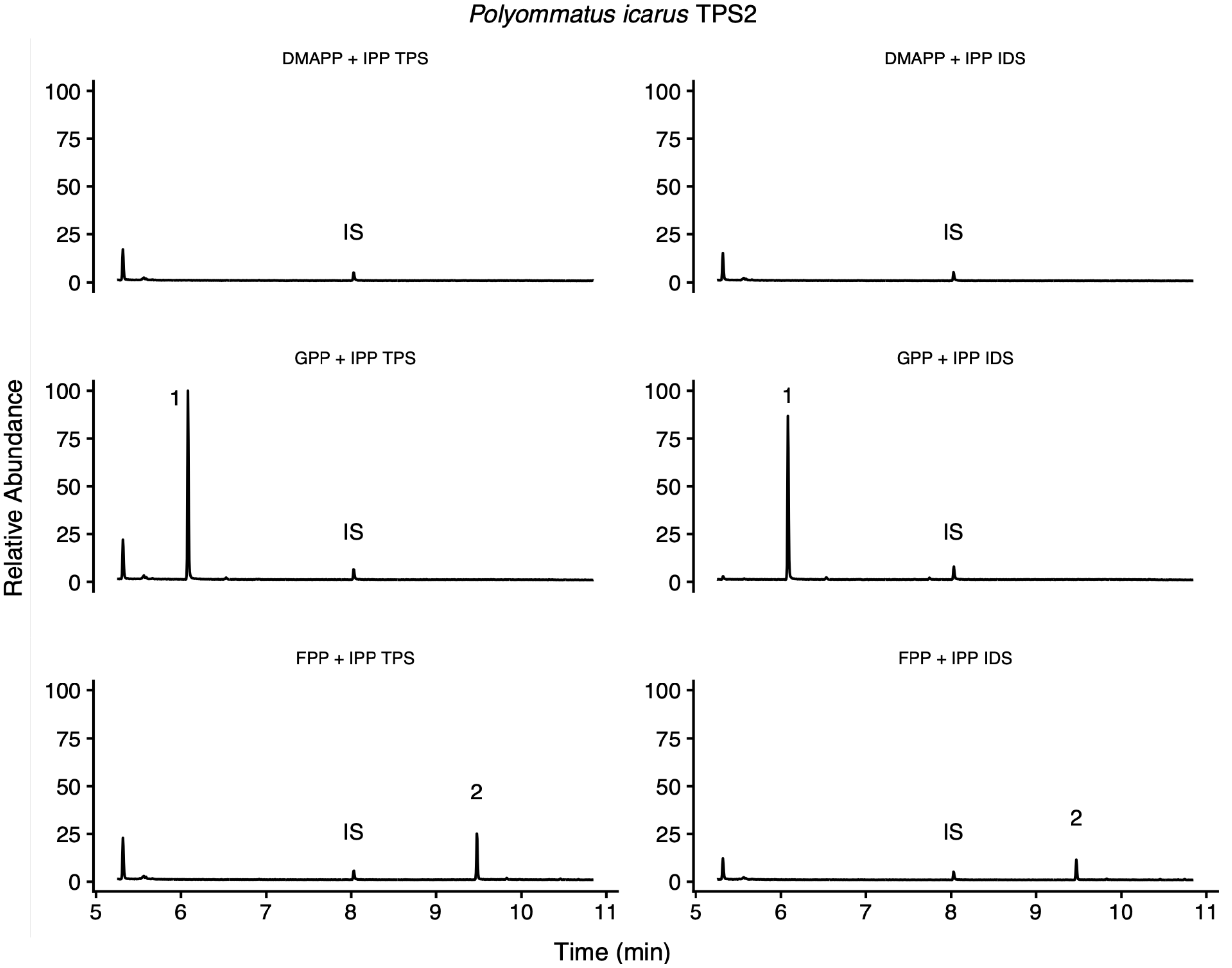


**Figure S37. TPS and IDS activity of recombinant *Polyommatus icarus* TPS2.** Total ion chromatograms are shown for TPS (left) or IDS (right) assays with different substrate combinations. Terpene compounds were identified via comparison to authentic standards unless noted otherwise. Compounds are labeled as follows: 1, (*E*)-β-ocimene; 2, (*E,E*)-α-farnesene (RI=1514.3) [†]; IS, internal standard. Abundance is scaled to the highest peak of all panels in the figure. Compound abundance can be found in Table S34. [†], putatively identified via comparisons to Wiley Registry/NIST EI mass spectral library entries.

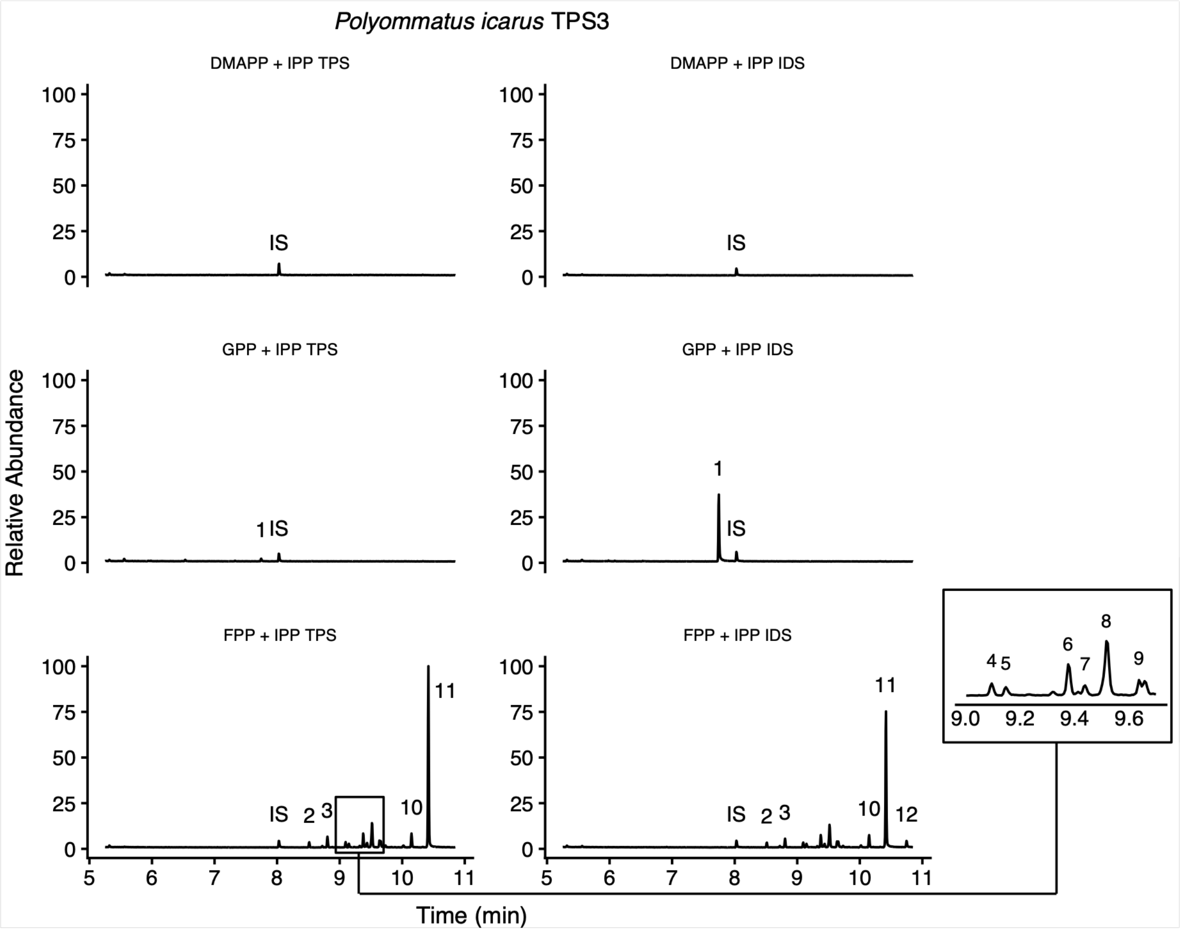


**Figure S38. TPS and IDS activity of recombinant *Polyommatus icarus* TPS3.** Total ion chromatograms are shown for TPS (left) or IDS (right) assays with different substrate combinations. Terpene compounds were identified via comparison to authentic standards unless noted otherwise. Compounds are labeled as follows: 1, geraniol; 2, cyclic sesquiterpene 1 (RI=1366.6); 3, cyclic sesquiterpene 3 (RI=1409.9); 4, cyclic sesquiterpene 5 (RI=1454.9); 5, (*E*)-β-farnesene; 6, cyclic sesquiterpene 9 (RI=1498.5); 7, germacrene D; 8, cyclic sesquiterpene 10 (RI=1521.6); 9, cyclic sesquiterpene 12 (RI=1541.2); 11, δ-cadinol (RI=1673.5)[†]; 12, *(E,E)*-farnesol; IS, internal standard. Abundance is scaled to the highest peak of all panels in the figure. Compound abundance can be found in Table S35. [†], putatively identified via comparisons to Wiley Registry/NIST EI mass spectral library entries.

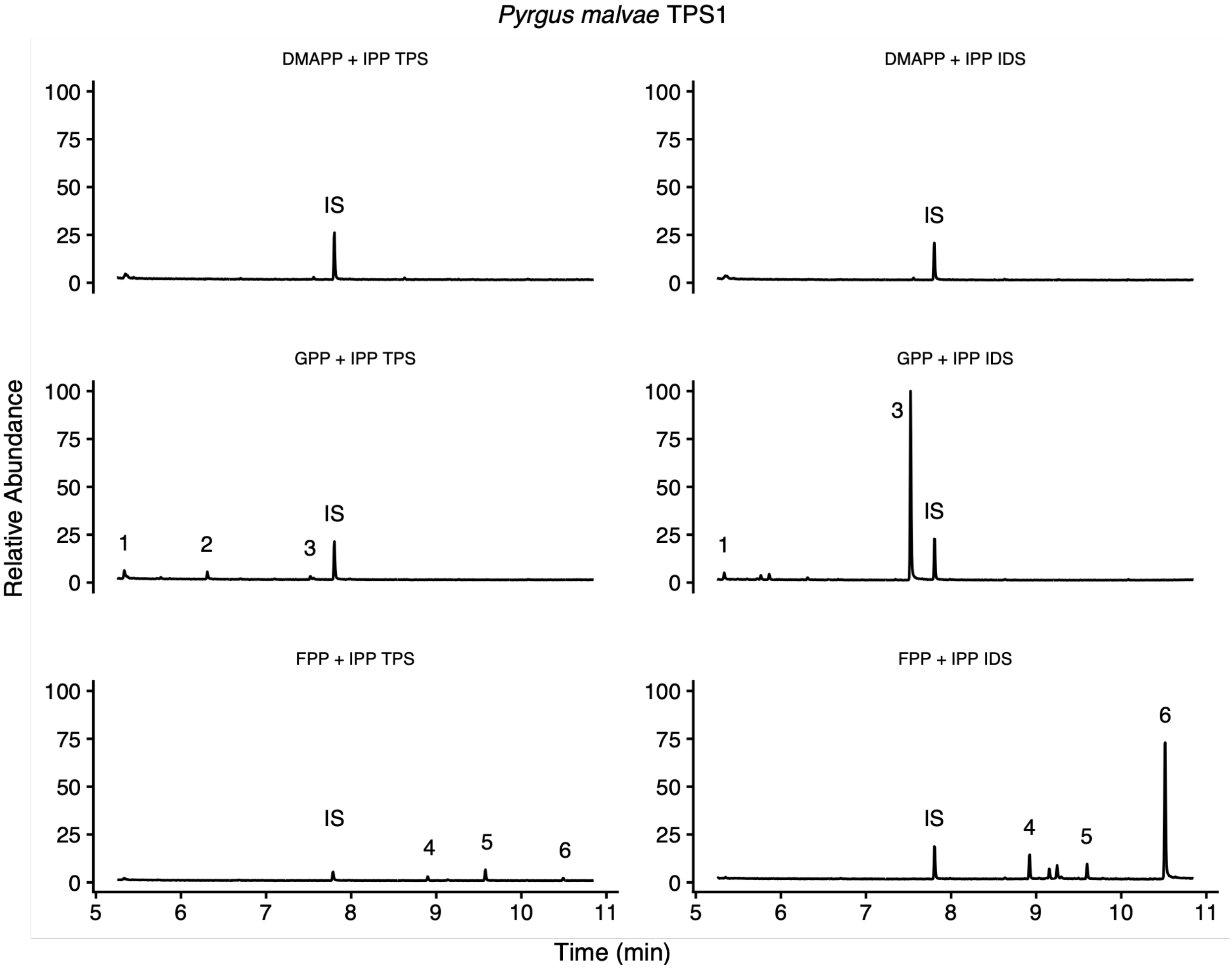


**Figure S39. TPS and IDS activity of recombinant *Pyrgus malvae* TPS1**. Total ion chromatograms are shown for TPS (left) or IDS (right) assays with different substrate combinations. Terpene compounds were identified via comparison to authentic standards unless noted otherwise. Compounds are labeled as follows: 1, β-myrcene; 2, linalool; 3, geraniol; 4, (*E*)-β-farnesene; 5, nerolidol*; 6, (*E,E*)-farnesol; IS, internal standard. Abundance is scaled to the highest peak of all panels in the figure. Compound abundance can be found in Table S36. *, assessed for chirality (see Figure S53).

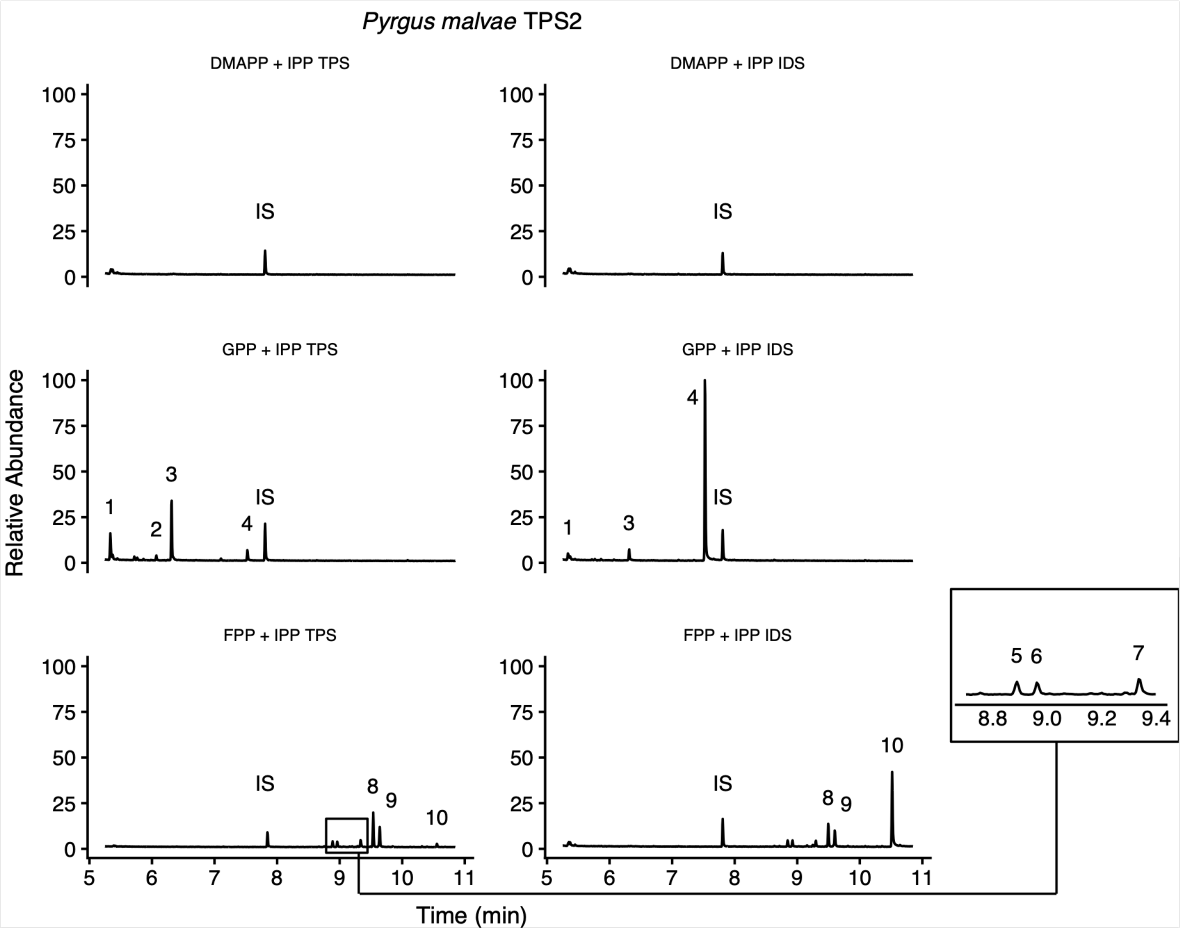


**Figure S40. TPS and IDS activity of recombinant *Pyrgus malvae* TPS2.** Total ion chromatograms are shown for TPS (left) or IDS (right) assays with different substrate combinations. Terpene compounds were identified via comparison to authentic standards unless noted otherwise. Compounds are labeled as follows: 1, β-myrcene; 2, cyclic monoterpene 4 (RI=1074.6); 3, linalool[*]; 4, geraniol; 5, farnesene isomer 1 (RI=1386.8)[†]; 6, (*E*)-β-farnesene; 7, β-bisabolene; 8, bisabolene isomer 1 (RI=1555.7)[†]; 9, nerolidol[*]; 10, (*E,E*)-farnesol; IS, internal standard. Abundance is scaled to the highest peak of all panels in the figure. Compound abundance can be found in Table S37. [*], assessed for chirality (see Figure S53). [†], putatively identified via comparisons to Wiley Registry/NIST EI mass spectral library entries.

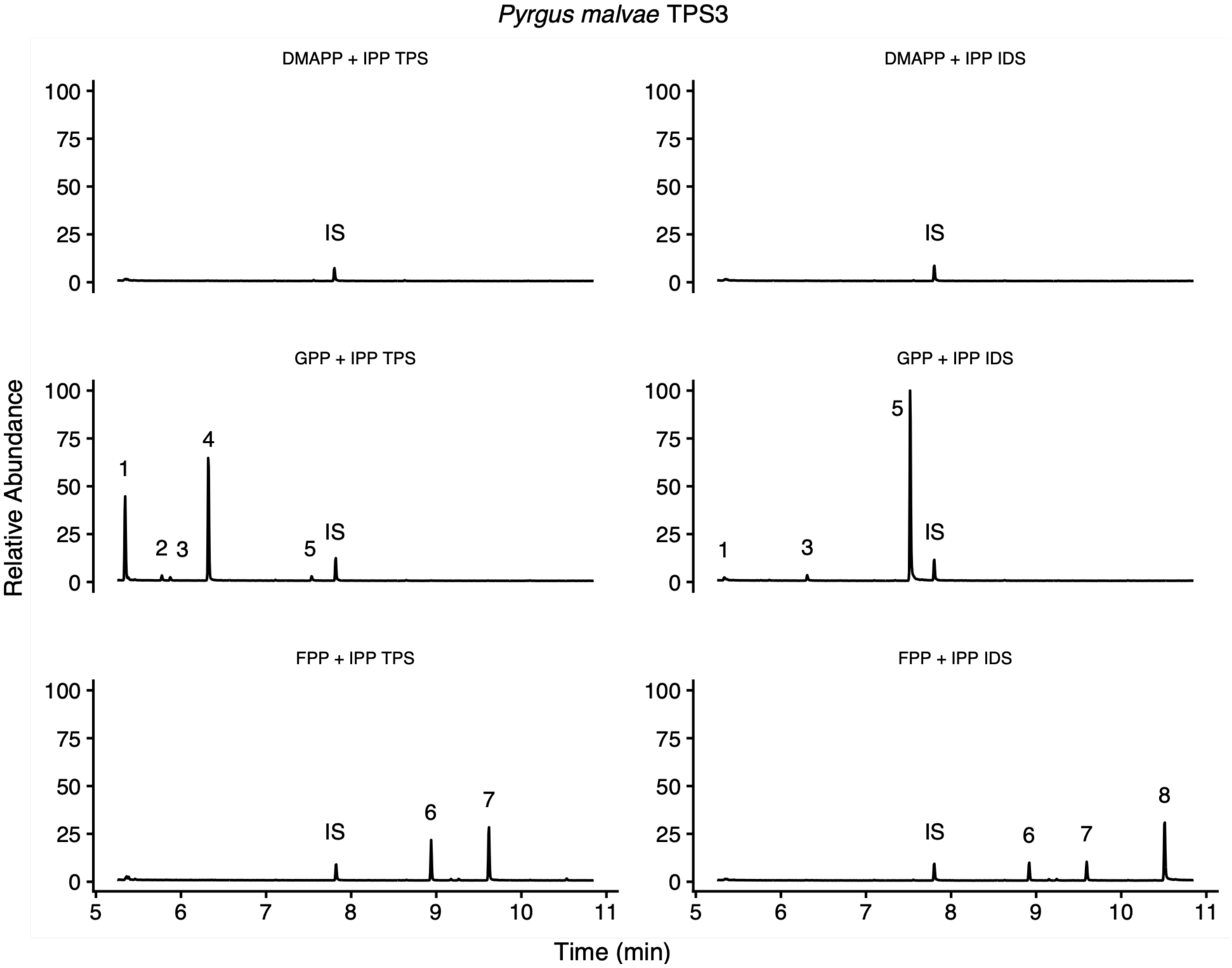


**Figure S41. TPS and IDS activity of recombinant *Pyrgus malvae* TPS3.** Total ion chromatograms are shown for TPS (left) or IDS (right) assays with different substrate combinations. Terpene compounds were identified via comparison to authentic standards unless noted otherwise. Compounds are labeled as follows: 1, β-myrcene; 2, (*Z*)-β-ocimene; 3, (*E*)-β-ocimene; 4, linalool*; 5, geraniol; 6, (*E*)-β-farnesene; 7, nerolidol*; 8, (*E,E*)-farnesol; IS, internal standard. Abundance is scaled to the highest peak of all panels in the figure. Compound abundance can be found in Table S38. *, assessed for chirality (see Figure S53).

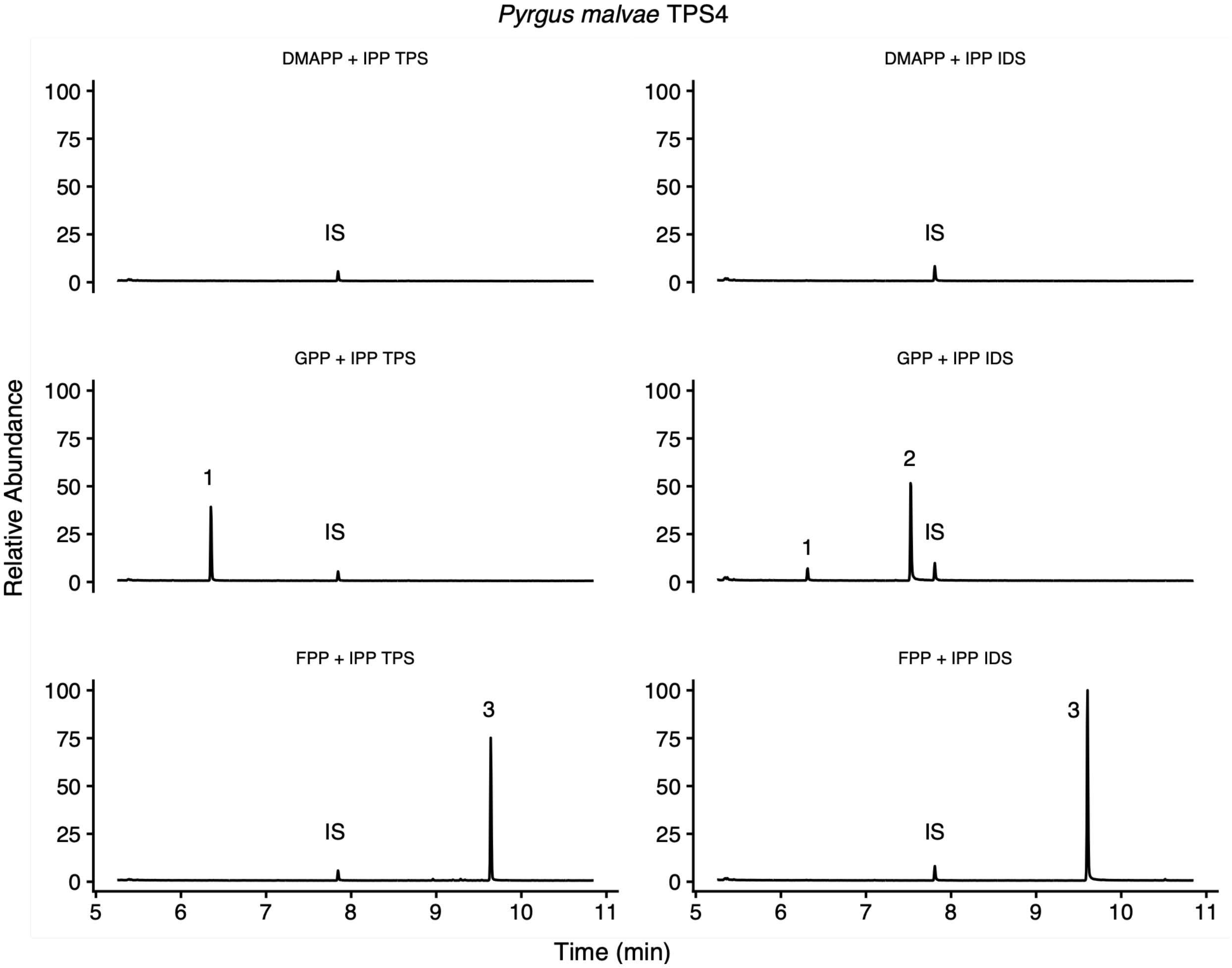


**Figure S42. TPS and IDS activity of recombinant *Pyrgus malvae* TPS4**. Total ion chromatograms are shown for TPS (left) or IDS (right) assays with different substrate combinations. Terpene compounds were identified via comparison to authentic standards unless noted otherwise. Compounds are labeled as follows: 1, linalool[*]; 2, geraniol; 3, nerolidol[*]; IS, internal standard. Abundance is scaled to the highest peak of all panels in the figure. Compound abundance can be found in Table S39. [*], assessed for chirality (see Figure S53).

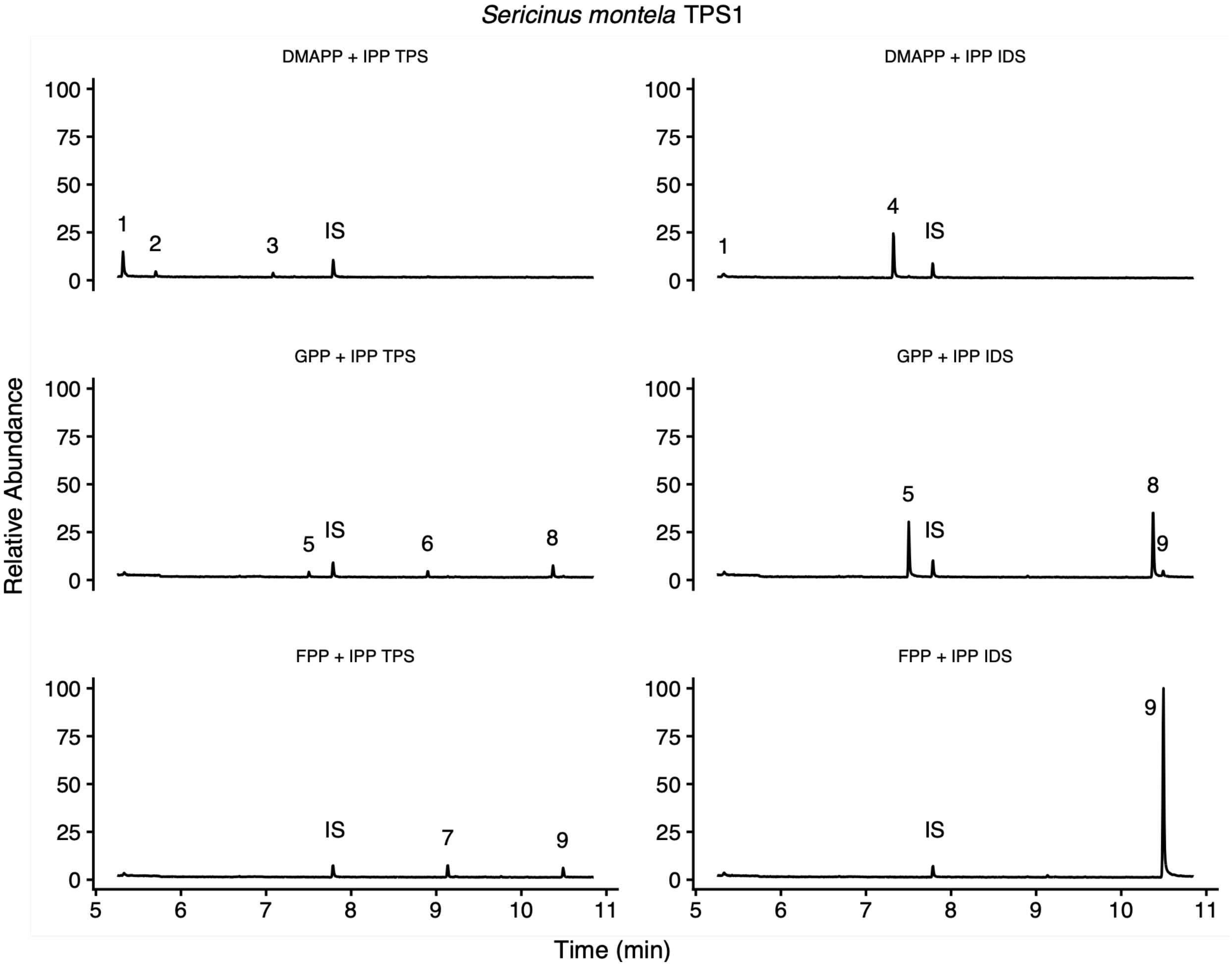


**Figure S43. TPS and IDS activity of recombinant *Sericinus montela* TPS1.** Total ion chromatograms are shown for TPS (left) or IDS (right) assays with different substrate combinations. Terpene compounds were identified via comparison to authentic standards unless noted otherwise. Compounds are labeled as follows: 1, β-myrcene; 2, limonene; 3, α-terpineol; 4, nerol; 5, geraniol; 6, (*E*)-β-farnesene; 7, (*Z,E*)-α-farnesene (RI=1499.4) †; 8, (*Z,E*)-farnesol; 9, (*E,E*)-farnesol; IS, internal standard. Abundance is scaled to the highest peak of all panels in the figure. Compound abundance can be found in Table S40. †, putatively identified via comparisons to Wiley Registry/NIST EI mass spectral library entries.

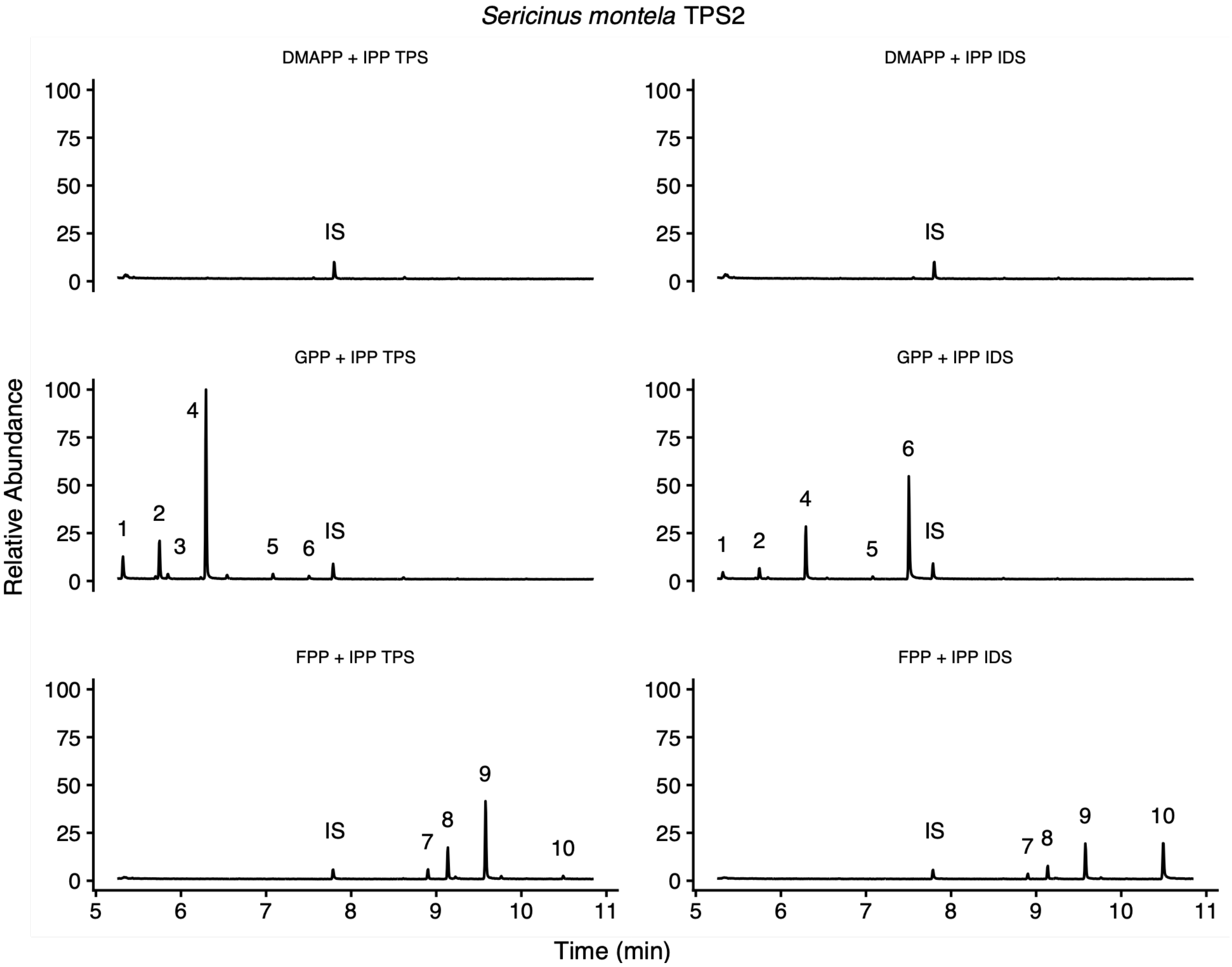



**Figure S44. TPS and IDS activity of recombinant *Sericinus montela* TPS2.** Total ion chromatograms are shown for TPS (left) or IDS (right) assays with different substrate combinations. Terpene compounds were identified via comparison to authentic standards unless noted otherwise. Compounds are labeled as follows: 1, β-myrcene; 2, (*Z*)-β-ocimene; 3, (*E*)-β-ocimene; 4, linalool[*]; 5, α-terpineol; 6, geraniol; 7, (*E*)-β-farnesene; 8, (*Z,E*)-α-farnesene (RI=1499.4) [†]; 9, nerolidol[*]; 10, (*E,E*)-farnesol; IS, internal standard. Abundance is scaled to the highest peak of all panels in the figure. Compound abundance can be found in Table S41. [*], assessed for chirality (see Figure S53). [†], putatively identified via comparisons to Wiley Registry/NIST EI mass spectral library entries.

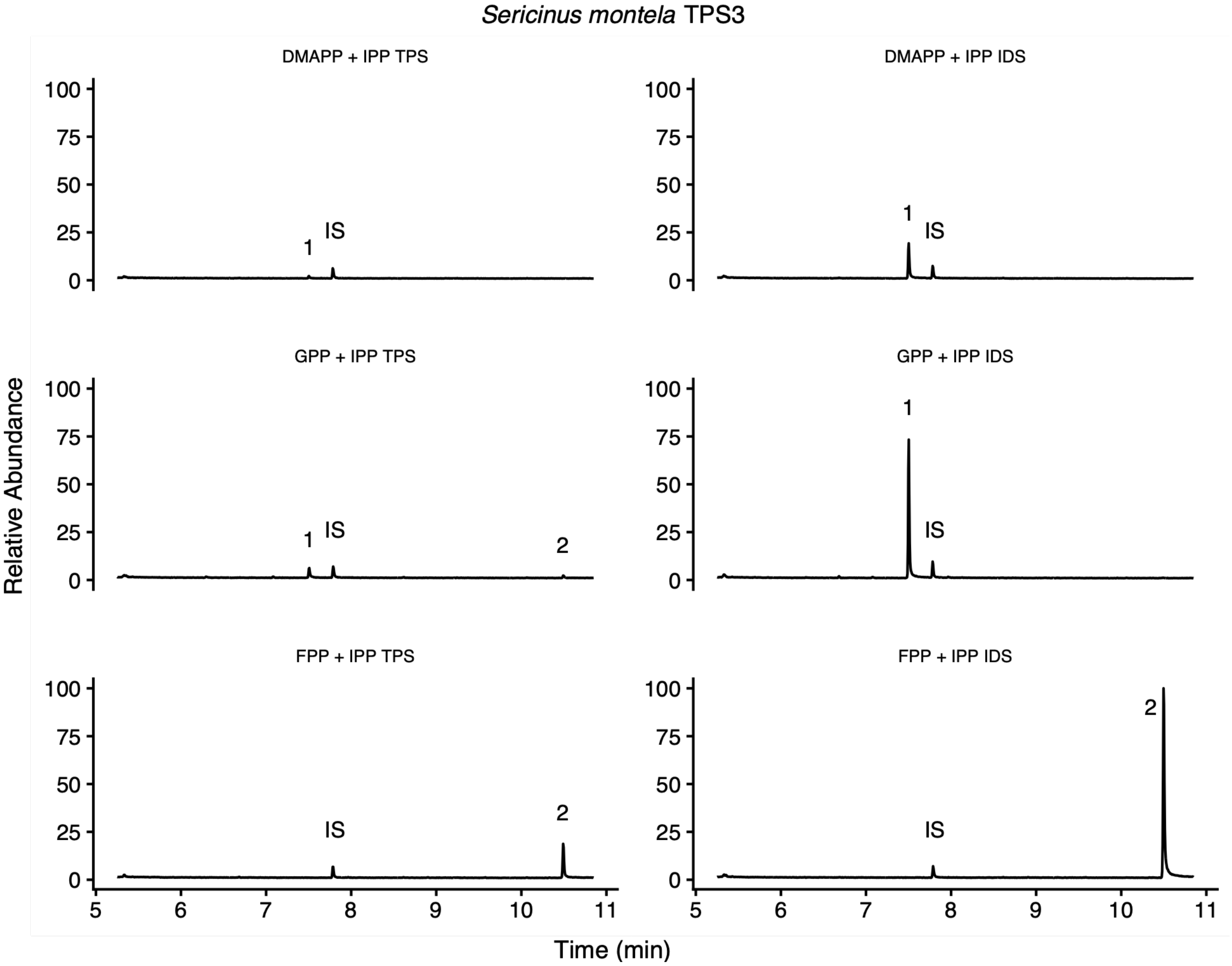


**Figure S45. TPS and IDS activity of recombinant from *Sericinus montela* TPS3.** Total ion chromatograms are shown for TPS (left) or IDS (right) assays with different substrate combinations. Terpene compounds were identified via comparison to authentic standards unless noted otherwise. Compounds are labeled as follows: 1, geraniol; 2, (*E*,*E*)-farnesol; IS, internal standard. Abundance is scaled to the highest peak of all panels in the figure. Compound abundance can be found in Table S42.

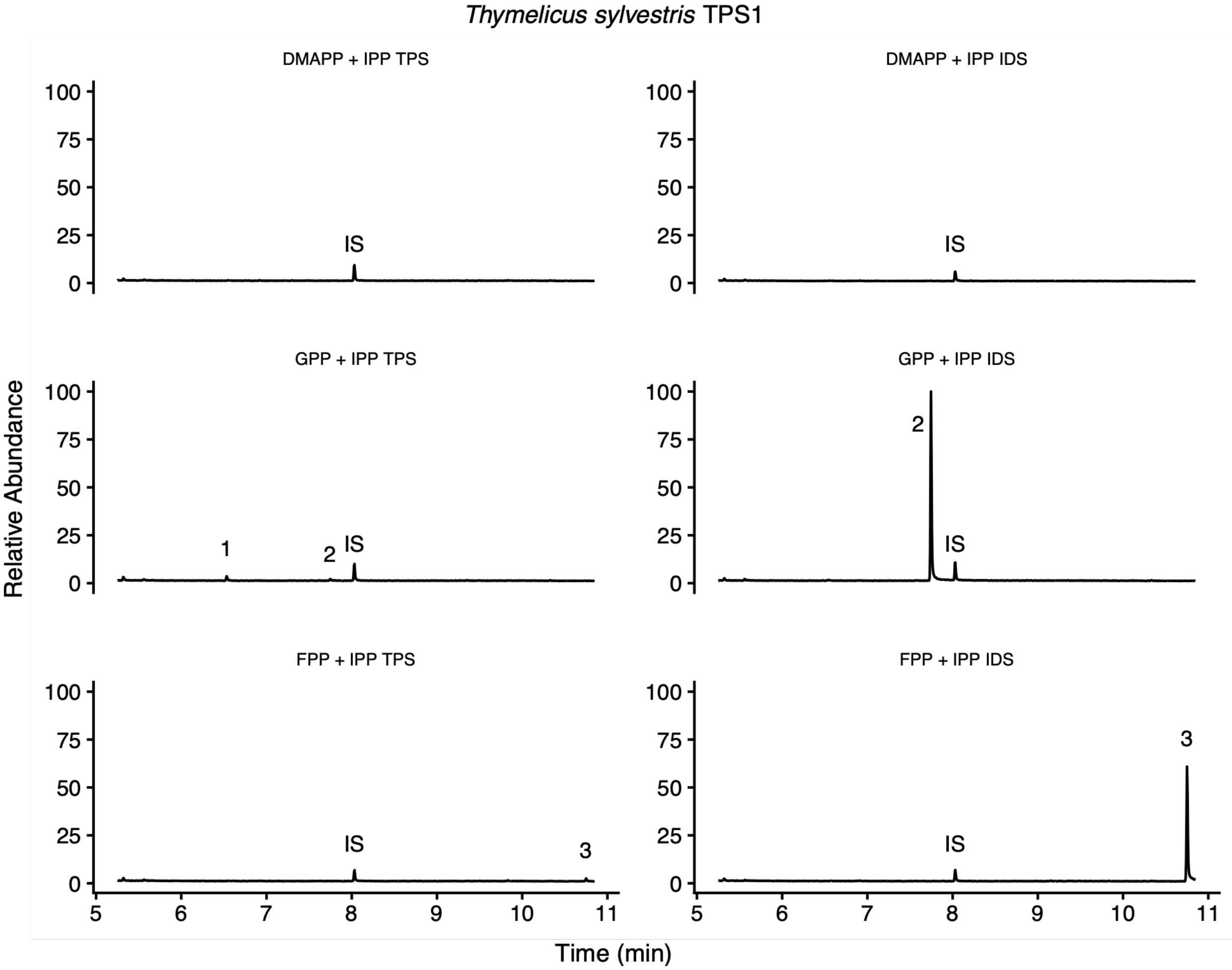


**Figure S46. TPS and IDS activity of recombinant *Thymelicus sylvestris* TPS1.** Total ion chromatograms are shown for TPS (left) or IDS (right) assays with different substrate combinations. Terpene compounds were identified via comparison to authentic standards unless noted otherwise. Compounds are labeled as follows: 1, linalool; 2, geraniol; 3, (*E*,*E*)-farnesol; IS, internal standard. Abundance is scaled to the highest peak of all panels in the figure. Compound abundance can be found in Table S43.

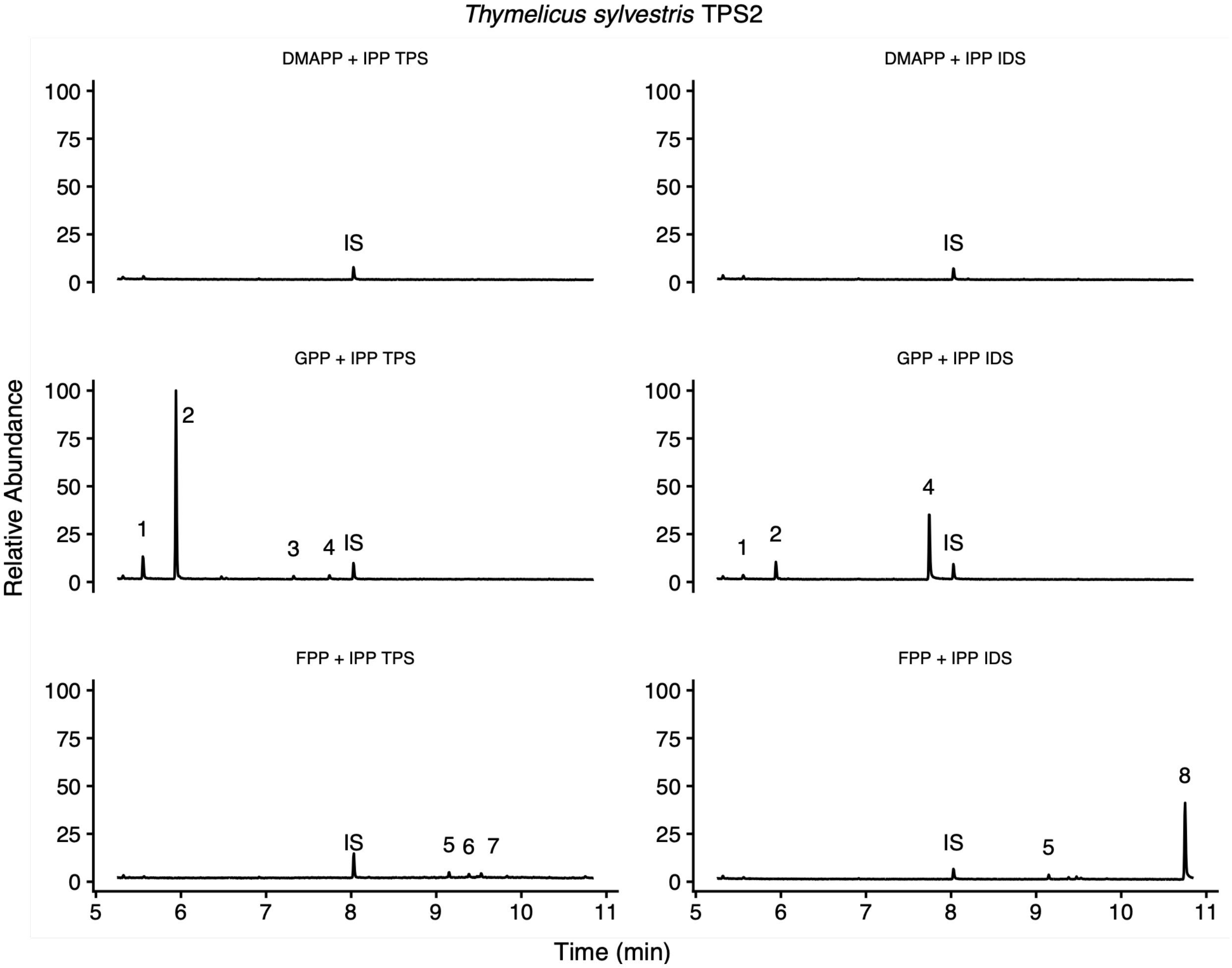



**Figure S47. TPS and IDS activity of recombinant *Thymelicus sylvestris* TPS2.** Total ion chromatograms are shown for TPS (left) or IDS (right) assays with different substrate combinations. Terpene compounds were identified via comparison to authentic standards unless noted otherwise. Compounds are labeled as follows: 1, β-myrcene; 2, limonene; 3, α-terpineol; 4, geraniol; 5, (*E*)-β-farnesene; 6, (*Z,E*)-α-farnesene (RI=1499.4)[†]; 7, (*E,E*)-α-farnesene (RI=1514.3)[†]; 8, (*E,E*)-farnesol; IS, internal standard. Abundance is scaled to the highest peak of all panels in the figure. Compound abundance can be found in Table S44. [†], putatively identified via comparisons to Wiley Registry/NIST EI mass spectral library entries.

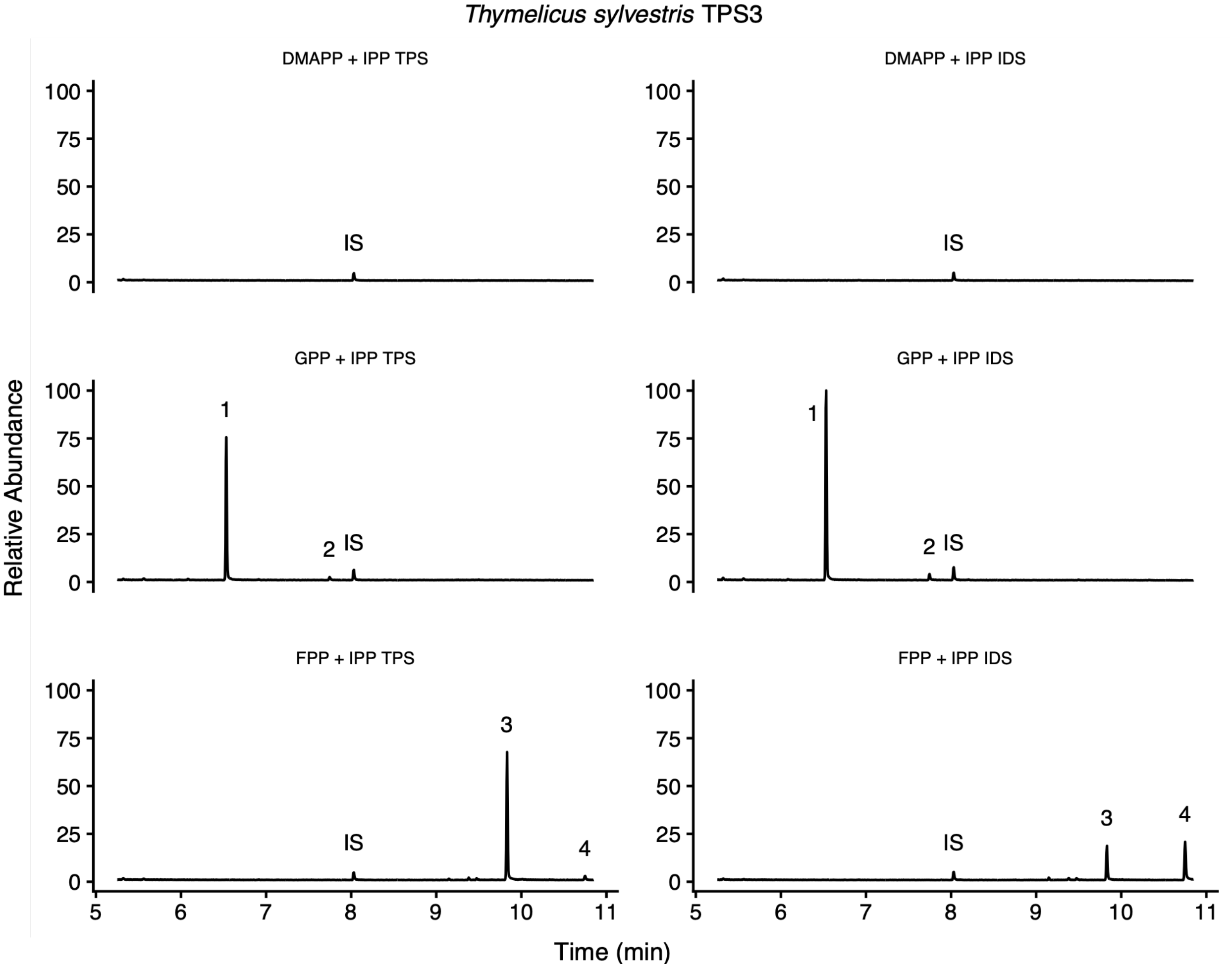


**Figure S48. TPS and IDS activity of recombinant *Thymelicus sylvestris* TPS3.** Total ion chromatograms are shown for TPS (left) or IDS (right) assays with different substrate combinations. Terpene compounds were identified via comparison to authentic standards unless noted otherwise. Compounds are labeled as follows: 1, linalool[*]; 2, geraniol; 3, nerolidol[*]; 4, (*E*,*E*)-farnesol; IS, internal standard. Abundance is scaled to the highest peak of all panels in the figure. Compound abundance can be found in Table S45. [*], assessed for chirality (see Figure S53).

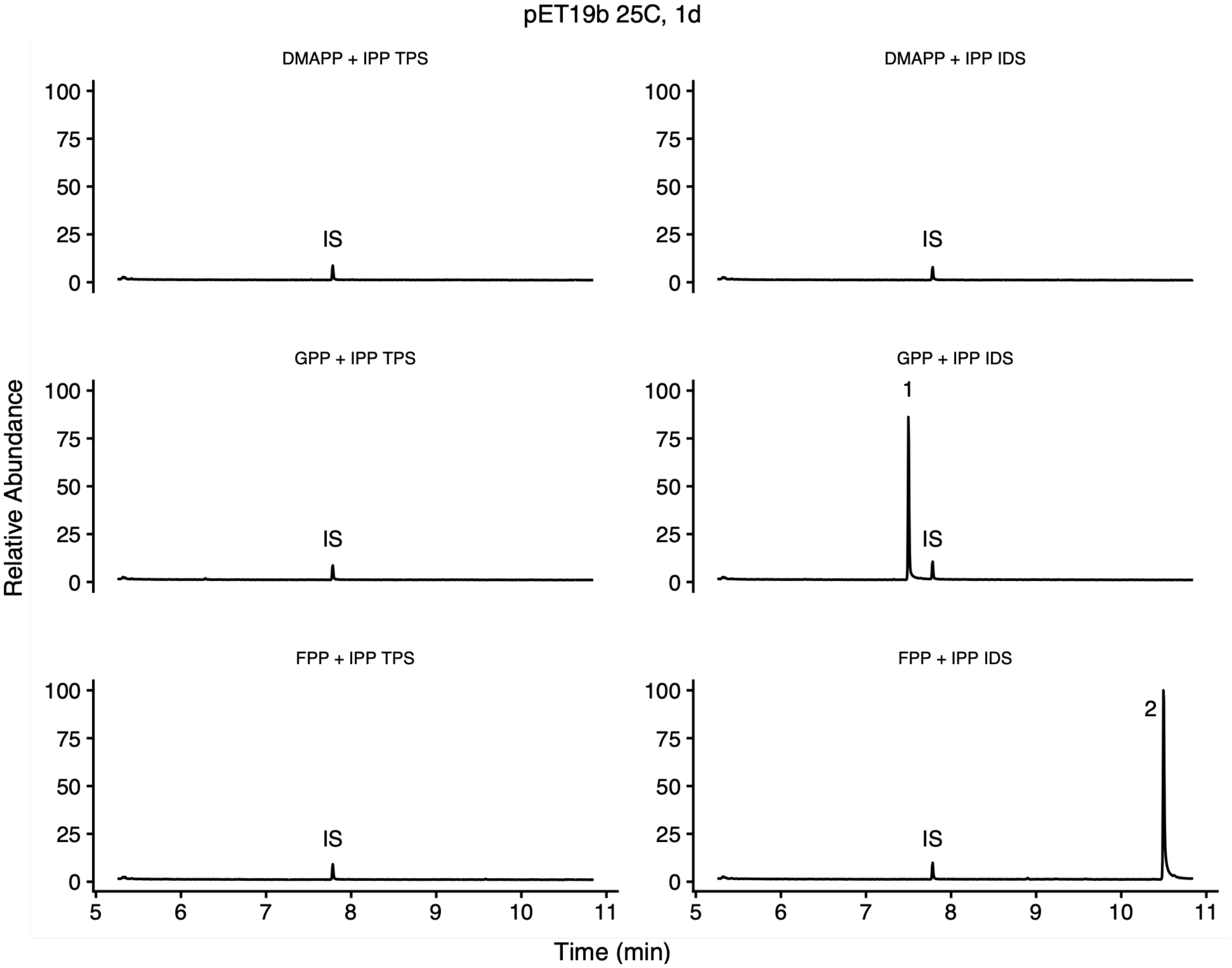


**Figure S49. Control enzyme assays with empty vector pET19b.** Total ion chromatograms are shown for TPS (left) or IDS (right) assays with different substrate combinations. Terpene compounds were identified via comparison to authentic standards unless noted otherwise. Compounds are labeled as follows: 1, geraniol; 2, (*E*,*E*)-farnesol; IS, internal standard. Abundance is scaled to the highest peak of all panels in the figure. Compound abundance can be found in Table S46.

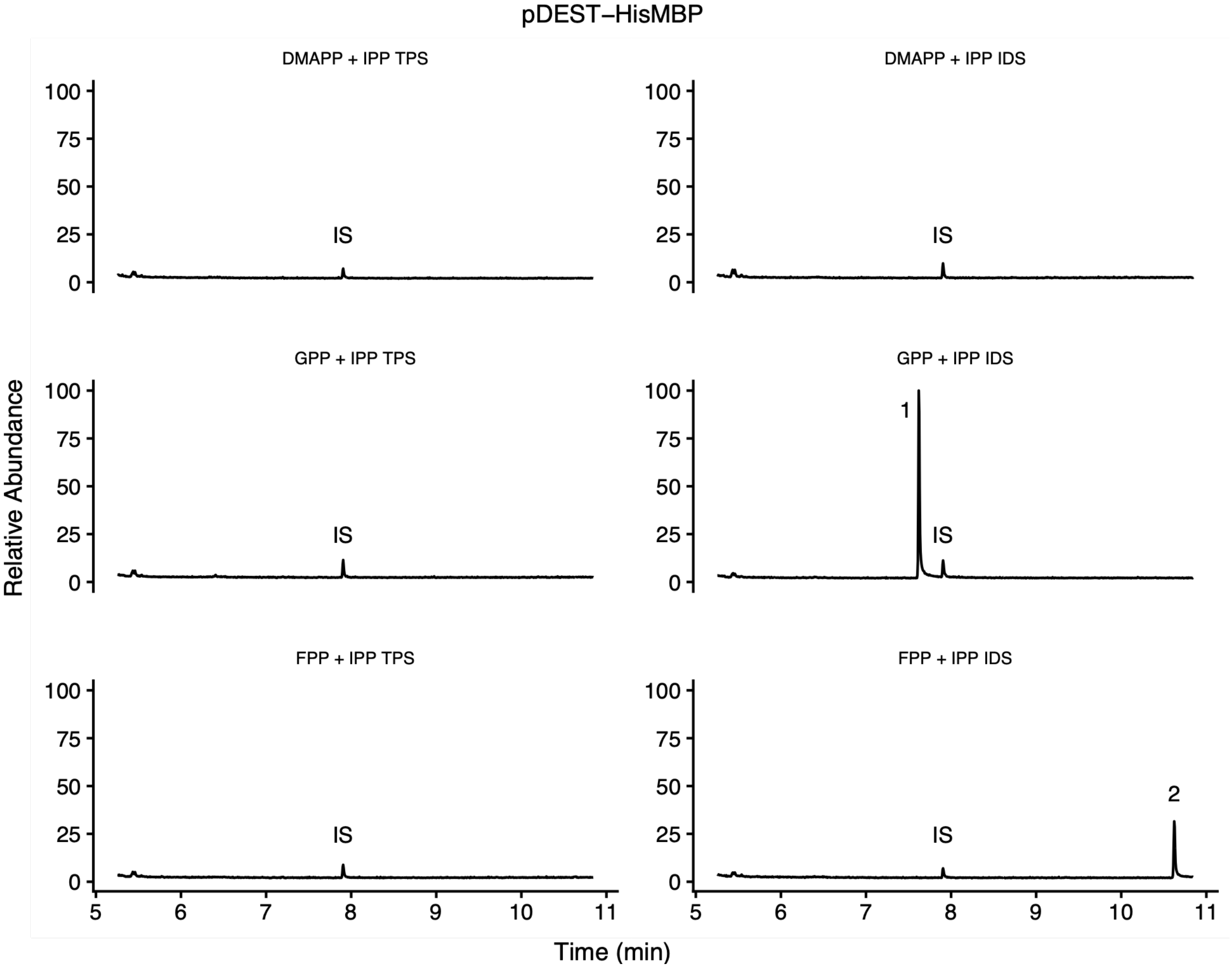


**Figure S50. Control enzyme assays with empty vector pDEST-HisMBP protein.** Total ion chromatograms are shown for TPS (left) or IDS (right) assays with different substrate combinations. Terpene compounds were identified via comparison to authentic standards unless noted otherwise. Compounds are labeled as follows: 1, geraniol; 2, (*E*,*E*)-farnesol; IS, internal standard. Abundance is scaled to the highest peak of all panels in the figure. Compound abundance can be found in Table S47.

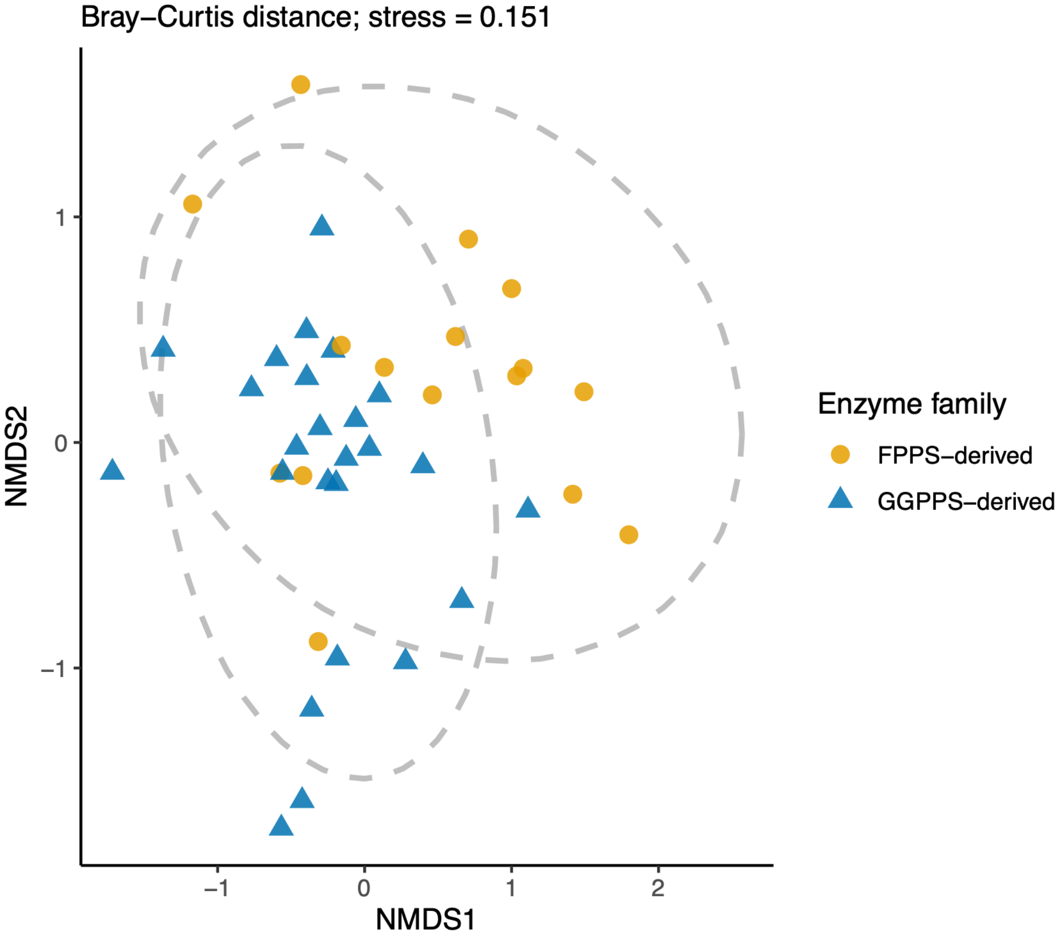


**Figure S51. Overlapping terpene product repertoire of FPPS- and GGPPS-derived enzymes.** Non-metric multidimensional scaling (NMDS) of combined monoterpene and sesquiterpene product profiles using Bray-Curtis dissimilarity (stress = 0.15). Points represent the product profiles of individual enzymes (n = 41, including HmOS). Shape and color indicate enzyme lineage. Ellipses show 95% confidence regions for enzyme family centroids.

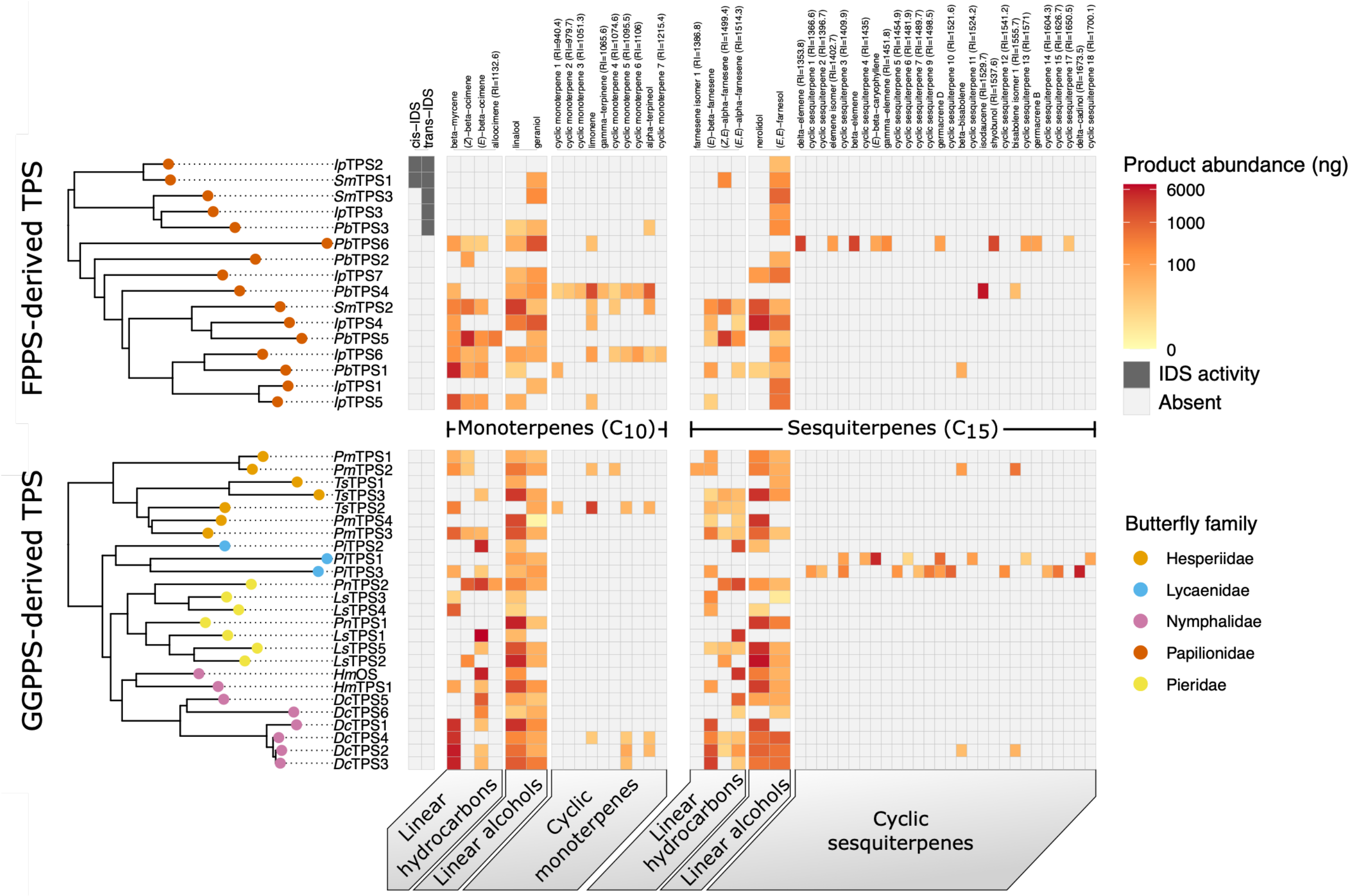


**Figure S52. Heatmap of enzyme activity.** Isoprenyl diphosphate synthase (IDS) and terpene synthase (TPS) activity of characterized proteins (see Table S49 for details of each protein). Phylogenies show relationships among the assayed proteins, and tip symbols colored to indicate butterfly family. IDS columns indicate the presence or absence of detectable trans- and cis-IDS activity for each enzyme. Terpene columns show the mean monoterpene or sesquiterpene product abundance from terpene synthase assays with geranyl pyrophosphate (GPP) or farnesyl pyrophosphate (FPP) substrates, respectively.

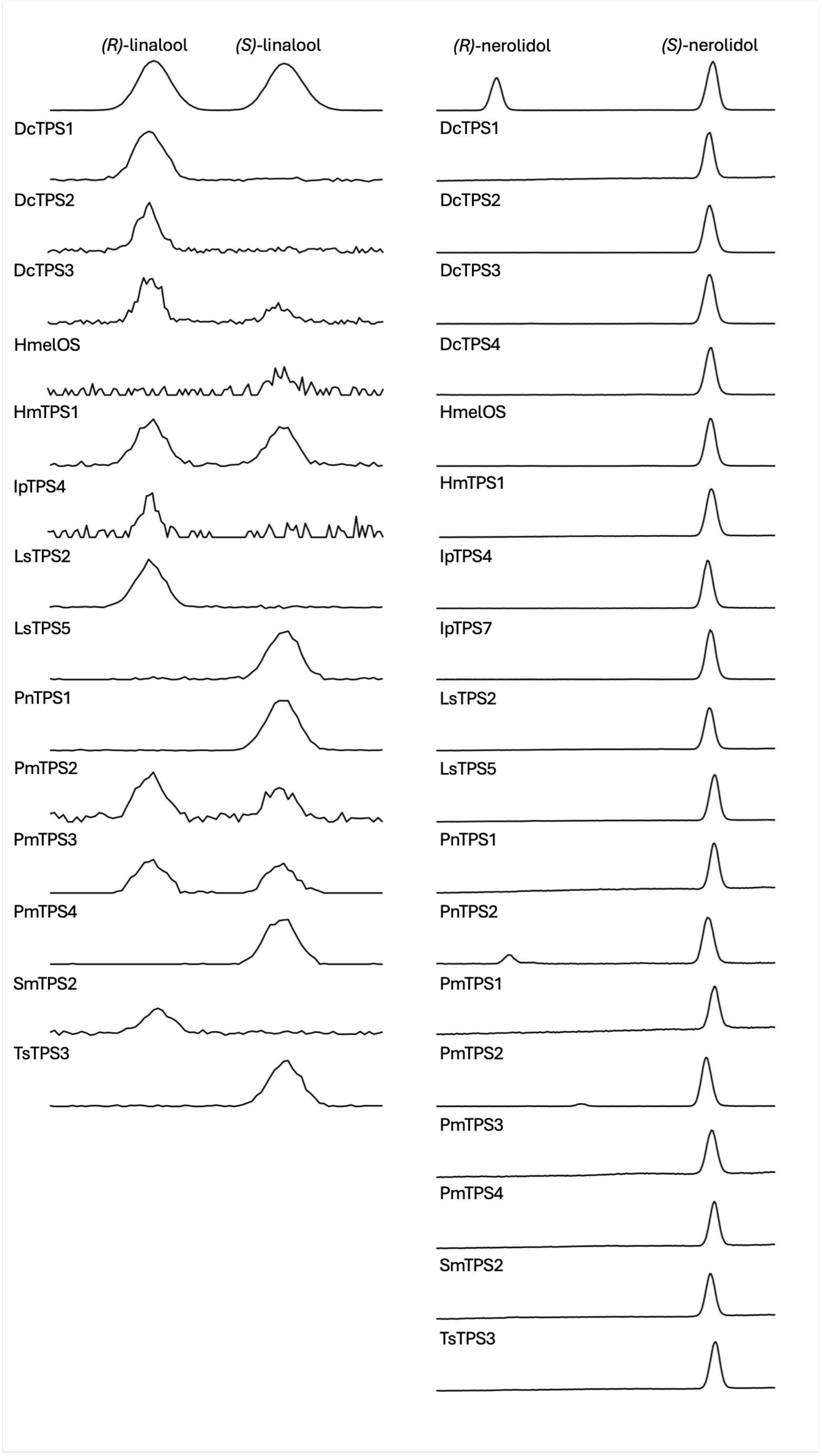


**Figure S53. Chiral gas chromatograms of linalool and nerolidol enzymatic products.** Enzymatic product extracts yielding sufficient amounts of chiral linear alcohols were analyzed using GC-MS with a chiral column. Products were compared against racemic authentic standards.

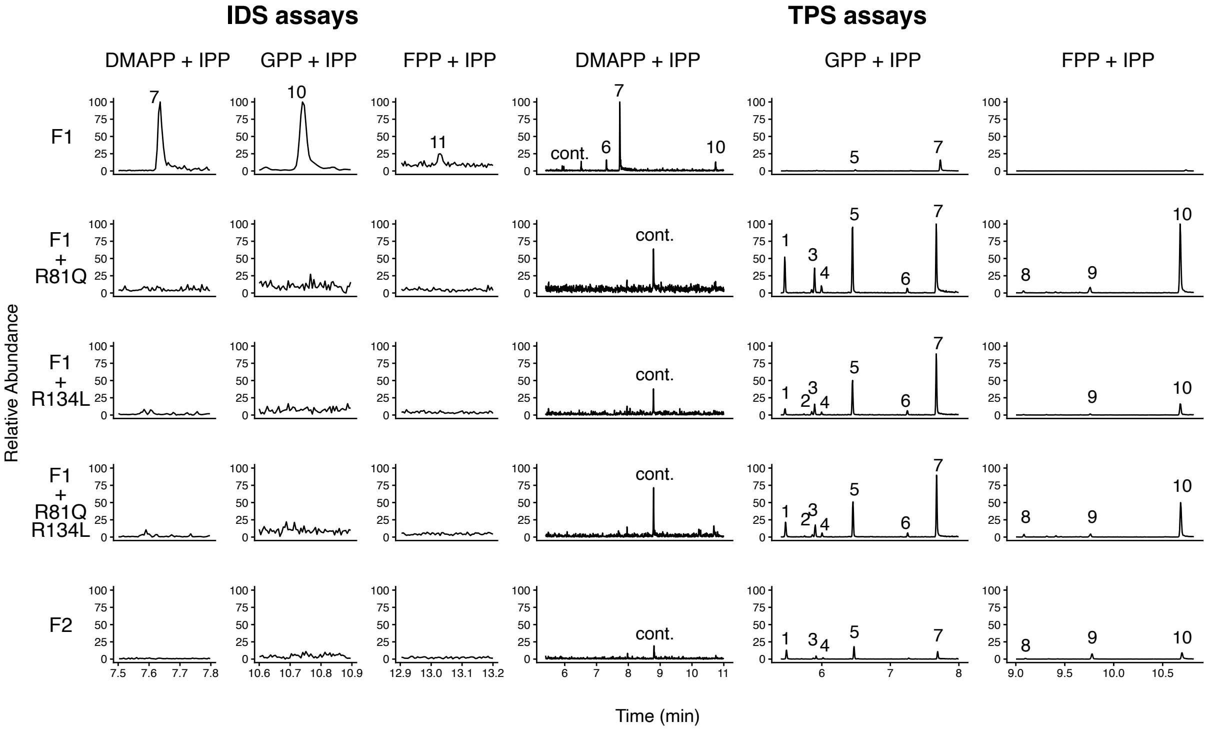


**Figure S54. TPS and IDS activity of reconstructed FPPS-derived lineage ancestral sequences and mutants.** 93 m/z ion chromatograms are shown for IDS (left) or TPS (right) assays with different substrate combinations. Abundance is scaled to the highest peak in each column. Terpene compounds were identified via comparison to authentic standards. Compounds are labeled as follows: 1, β-myrcene; 2, limonene; 3, (*Z*)-β-ocimene; 4, (*E*)-β-ocimene l; 5, linalool; 6, α-terpineol; 7, geraniol; 8, (*E*)-β-farnesene; 9, nerolidol; 10, (*E,E*)-farnesol; 11, geranylgeraniol; cont., unidentified contaminant. Compound abundance can be found in Tables S50, 52, 54-56.

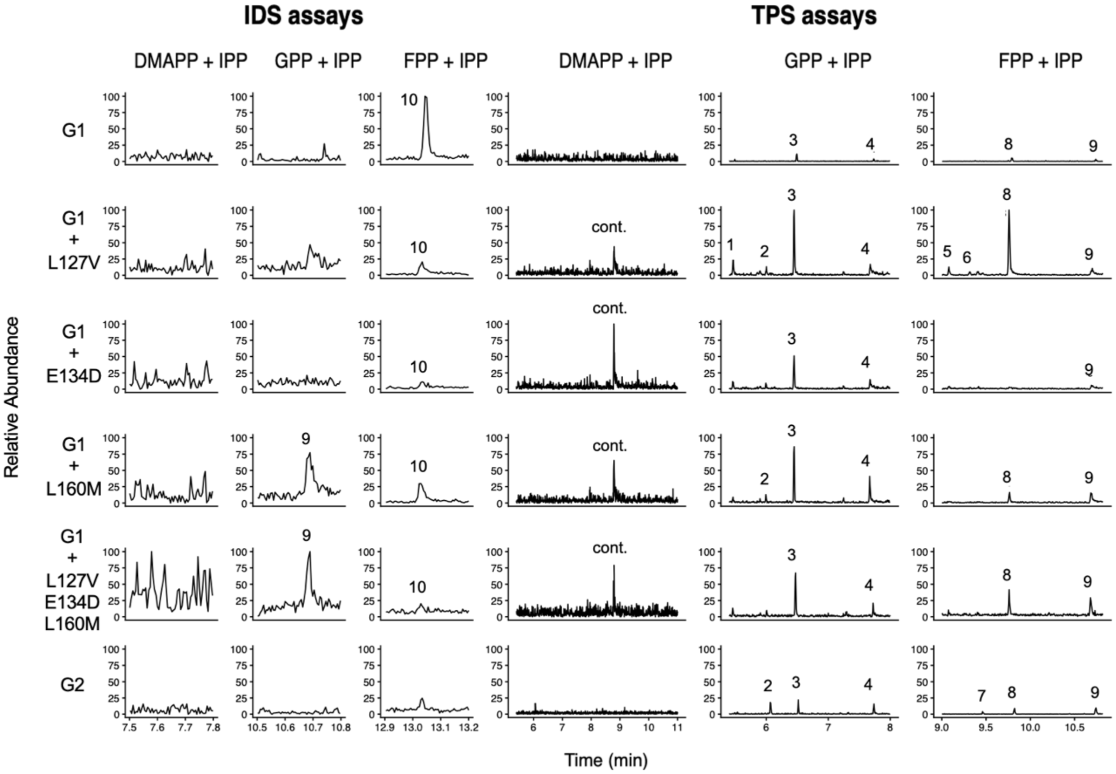


**Figure S55. TPS and IDS activity of reconstructed GGPPS-derived lineage ancestral sequences and mutants.** 93 m/z ion chromatograms are shown for IDS (left) or TPS (right) assays with different substrate combinations. Abundance is scaled to the highest peak in each column. Terpene compounds were identified via comparison to authentic standards. Compounds are labeled as follows: 1, β-myrcene; 2, (*E*)-β-ocimene; 3, linalool; 4, geraniol; 5, (*E*)-β-farnesene; 6, (*Z,E*)- α-farnesene; 7, (*E,E*)- α-farnesene; 8, nerolidol; 9, (*E,E*)-farnesol; 10, geranylgeraniol; cont, unidentified contaminant. Compound abundance can be found in Tables S51, 53, 57-60.

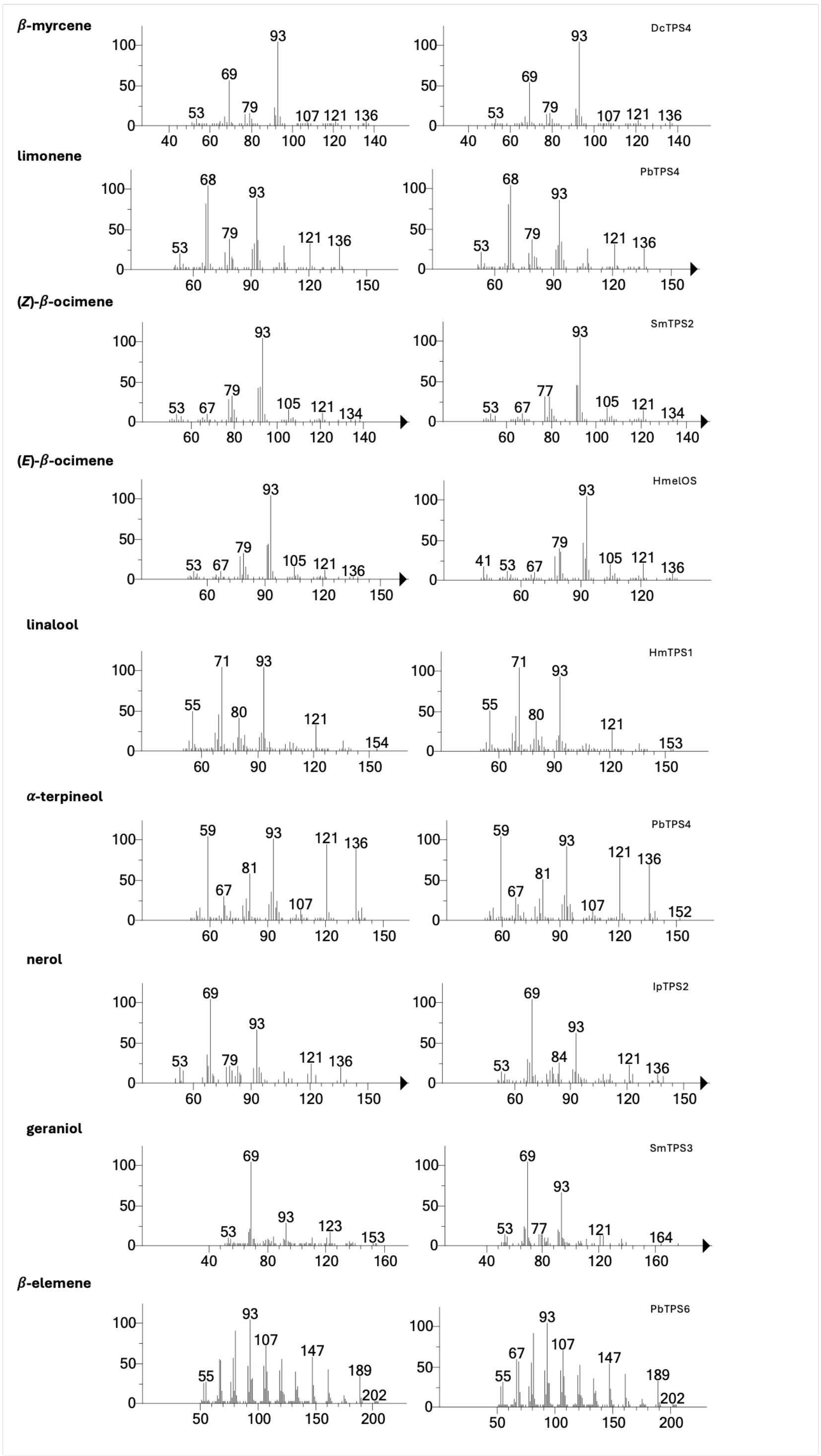

β-myrcene
100 50 0
53 69 79 93 107 121 136
40 60 80 100 120 140
DcTPS4
100 50 0
53 69 79 93 107 121 136
40 60 80 100 120 140
limonene
100 50 0
53 68 79 93 121 136
60 90 120 150
PbTPS4
100 50 0
53 68 79 93 121 136
60 90 120 150
(Z)-β-ocimene
100 50 0
53 67 79 93 105 121 134
60 80 100 120 140
SmTPS2
100 50 0
53 67 77 93 105 121 134
60 80 100 120 140
(E)-β-ocimene
100 50 0
53 67 79 93 105 121 136
60 90 120 150
HmelOS
100 50 0
41 53 67 79 93 105 121 136
60 90 120
linalool
100 50 0
55 71 80 93 121 154
60 90 120 150
HmTPS1
100 50 0
55 71 80 93 121 153
60 90 120 150
α-terpineol
100 50 0
59 67 81 93 107 121 136
60 90 120 150
PbTPS4
100 50 0
59 67 81 93 107 121 136 152
60 90 120 150
nerol
100 50 0
53 69 79 93 121 136
60 90 120 150
IpTPS2
100 50 0
53 69 84 93 121 136
60 90 120 150
geraniol
100 50 0
53 69 93 123 153
40 80 120 160
SmTPS3
100 50 0
53 69 77 93 121 164
40 80 120 160
β-elemene
100 50 0
55 93 107 147 189 202
50 100 150 200
PbTPS6
100 50 0
55 67 93 107 147 189 202
50 100 150 200

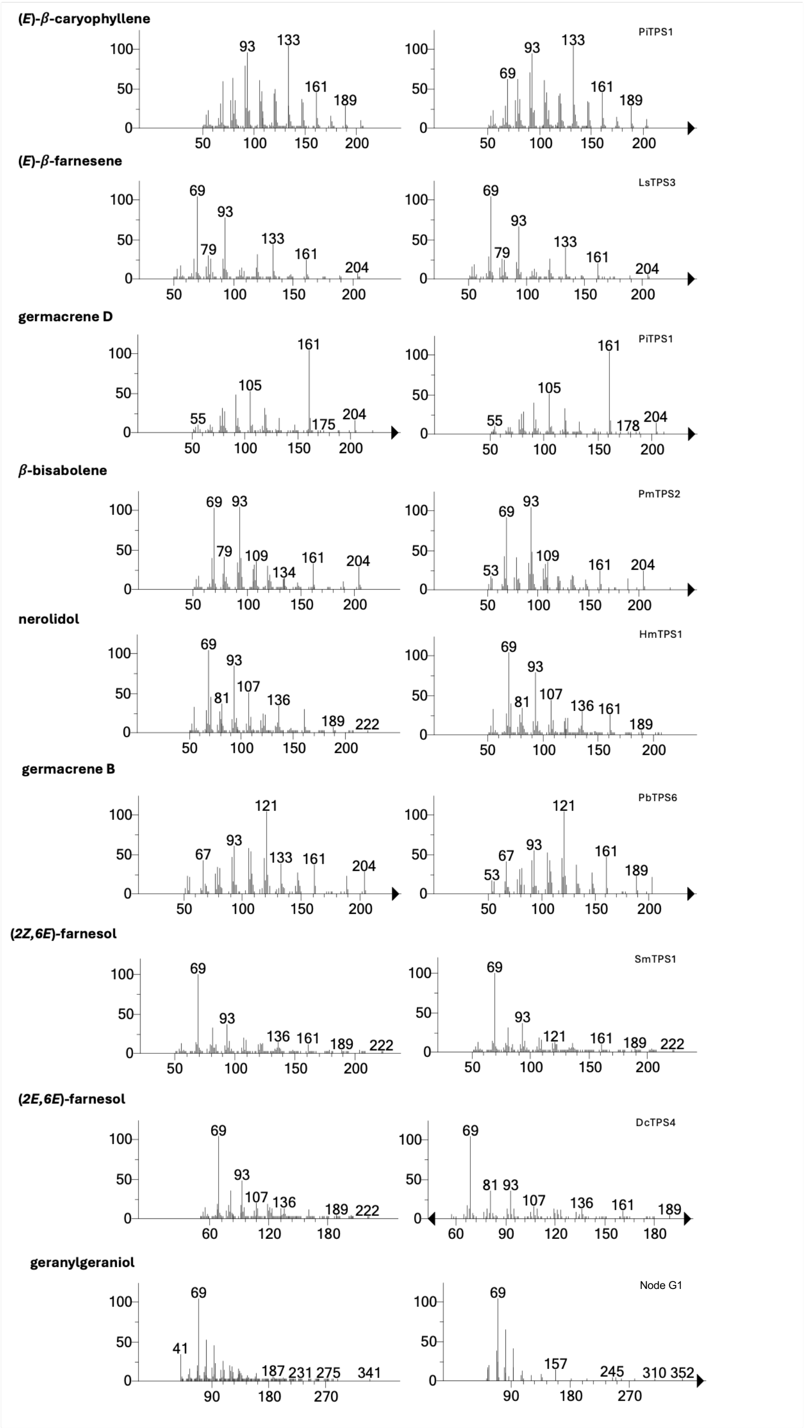


**Figure S56. Chemical standards.** Mass spectra of standards used for compound identification shown beside a representative peak from enzyme assay samples.

**Table S1. Survey of terpene specialized metabolites reported across butterfly taxa.** Terpenes were previously reported in at least 86 butterfly species across at least 5 families spanning the butterfly phylogeny.

| Family | Subfamily | Species | Life stage | Function | Citation |
|---|---|---|---|---|---|
| **Hesperiidae** | Pyrginae | *Pyrgus alveus* | Adult | | [1] |
| | | *Pyrgus bellieri* | Adult | | [1] |
| | | *Pyrgus cirsii* | Adult | | [1] |
| | | *Pyrgus malvae* | Adult | Courtship | [1] |
| | | *Pyrgus malvoides* | Adult | | [1] |
| | | *Pyrgus serratulae* | Adult | | [1] |
| | | *Pyrgus sidae* | Adult | | [1] |
| | Tagiadinae | *Daimio tethys* | Adult | Courtship | [2] |
| **Lycaenidae** | Polyommatinae | *Phengaris rebeli (Maculinea rebeli)* | Larvae | Mimicry | [3] |
| | | *Plebejus idas (Lycaeides argyrognomon)* | Adult | Courtship | [4] |
| **Nymphalidae** | Danainae | *Amauris albimaculata* | Adult | Courtship | [5] |
| | | *Amauris damocles* | Adult | Courtship | [5] |
| | | *Amauris echeria* | Adult | Courtship | [5] |
| | | *Amauris niavius* | Adult | Courtship | [5, 6] |
| | | *Amauris ochlea* | Adult | Courtship | [5] |
| | | *Danaus chrysippus* | Adult | Courtship | [5] |
| | | *Danaus gilippus* | Adult | Courtship | [7] |
| | | *Euploea klugii* | Adult | Courtship | [8] |
| | | *Euploea leucostictos* | Adult | Courtship | [8] |
| | | *Euploea sylvester* | Adult | Courtship | [8] |
| | | *Euploea tulliolus* | Adult | Courtship | [8] |
| | | *Hypothyris euclea* | Adult | Unknown | [9] |
| | | *Idea iasonia* | Adult | Unknown | [10] |
| | | *Idea leuconoe* | Adult | Courtship | [11] |
| | | *Ithomia salapia* | Adult | Courtship | [12] |
| | | *Tirumala limniace* | Adult | Courtship | [13] |
| | Heliconiinae | *Abananote hylonome* | Larvae | Defense | [14] |
| | | *Argynnis spp.* | Larvae | Defense | [15] |
| | | *Cethosia cyane* | Adult | Courtship | [16] |
| | | *Dione juno* | Larvae | Defense | [14] |
| | | *Eueides aliphera* | Adult | | [24] |
| | | *Euides tales* | Adult | | [24] |
| | | *Heliconius atthis* | Adult | Anti-aphrodisiac | [17] |
| | | *Heliconius aoede* | Adult | | [20] |
| | | *Heliconius burneyi* | Adult | | [20] |
| | | *Heliconius charithonia* | Pupae | Unknown | [18] |
| | | *Heliconius cydno* | Adult | Anti-aphrodisiac | [19] |
| | | *Heliconius demeter* | Adult | | [20] |
| | | *Heliconius doris* | Adult | Anti-aphrodisiac | [20] |
| | | *Heliconius eleuchia* | Adult | Anti-aphrodisiac | [19] |
| | | *Heliconius elevatus* | Adult | Anti-aphrodisiac | [19] |

| | | | | | |
|---|---|---|---|---|---|
| | | *Heliconius erato* | Adult | Anti-aphrodisiac | **[21]** |
| | | *Heliconius hecale* | Adult | Anti-aphrodisiac | **[22]** |
| | | *Heliconius himera* | Adult | Anti-aphrodisiac | **[24]** |
| | | *Heliconius hewitsoni* | Adult | | **[22]** |
| | | *Heliconius ismenius* | Adult | Anti-aphrodisiac | **[22]** |
| | | *Heliconius melpomene* | Adult | Anti-aphrodisiac | **[23, 24]** |
| | | *Heliconius pardalinus* | Adult | Anti-aphrodisiac | **[24]** |
| | | *Heliconius pachinus* | Adult | | **[22]** |
| | | *Heliconius sapho* | Adult | Anti-aphrodisiac | **[22]** |
| | | *Heliconius sara* | Adult | Anti-aphrodisiac | **[20]** |
| | | *Heliconius timareta* | Adult | Anti-aphrodisiac | **[19]** |
| | | *Heliconius wallacei* | Adult | | **[20]** |
| | | *Heliconius xanthocles* | Adult | | **[20]** |
| | Satyrinae | *Elymnias thryallis* | Adult | Unknown | **[25]** |
| | | *Opsiphanes cassina* | Adult | Courtship | **[26]** |
| **Papilionidae** | Papilioninae | *Atrophaneura alcinous* | Larvae | Defense | **[30]** |
| | | *Battus polydamas* | Larvae | Defense | **[27]** |
| | | *Byasa alcinous* | Adult | Unknown | **[29]** |
| | | *Byasa alcinous* | Larvae | Defense | **[30]** |
| | | *Graphium doson* | Larvae | Defense | **[30]** |
| | | *Graphium sarpedon* | Larvae | Defense | **[30]** |
| | | *Pachliopta aristolochiae* | Larvae | Defense | **[28]** |
| | | *Papilio agestor (Chilasa agestor)* | Larvae | Defense | **[31]** |
| | | *Papilio bianor* | Larvae | Defense | **[32]** |
| | | *Papilio demodocus* | Larvae | Defense | **[33]** |
| | | *Papilio demoleus* | Larvae | Defense | **[31]** |
| | | *Papilio epycides (Chilasa epycides)* | Larvae | Defense | **[31]** |
| | | *Papilio glaucus* | Larvae | Defense | **[34]** |
| | | *Papilio helenus* | Larvae | Defense | **[32]** |
| | | *Papilio maackii* | Larvae | Defense | **[32]** |
| | | *Papilio machaon* | Adult | Unknown | **[35]** |
| | | *Papilio machaon* | Larvae | Defense | **[32]** |
| | | *Papilio macilentus* | Larvae | Defense | **[31]** |
| | | *Papilio memnon* | Larvae | Defense | **[32]** |
| | | *Papilio paris* | Larvae | Defense | **[31]** |
| | | *Papilio polytes* | Adult | Unknown | **[36]** |
| | | *Papilio polytes* | Larvae | Defense | **[31]** |
| | | *Papilio protenor* | Adult | Unknown | **[37]** |
| | | *Papilio protenor* | Larvae | Defense | **[38]** |
| | | *Papilio thoas* | Larvae | Defense | **[39]** |
| | | *Papilio troilus* | Larvae | Defense | **[31]** |
| | | *Papilio xuthus* | Larvae | Defense | **[32]** |
| | Parnassiinae | *Luehdorfia japonica* | Larvae | Defense | **[30]** |
| | | *Luehdorfia puziloi* | Larvae | Defense | **[30]** |
| | | *Sericinus montela* | Larvae | Defense | **[28]** |

| | | | | | |
|---|---|---|---|---|---|
| **Pieridae** | Dismorphiinae | *Ascia monuste* | Adult | Unknown | **[40]** |
| | | *Leptidea sinapis* | Adult | Courtship | **[41]** |
| | Pierinae | *Anthocharis scolymus* | Adult | Courtship | **[42]** |
| | | *Hebomoia glaucippe* | Adult | Courtship | **[43]** |
| | | *Pieris brassicae* | Adult | Unknown | **[44]** |
| | | *Pieris melete* | Adult | Unknown | **[45]** |
| | | *Pieris napi* | Adult | Courtship | **[45]** |

**Table S2. Genome accessions used for FPPS and GGPPS gene family annotation.**

| Family | Subfamily | Species | Genome Accession |
| --- | --- | --- | --- |
| Hedylidae | | *Macrosoma leucophasiata* | GCA_036365455.1 |
| Hesperiidae | Eudaminae | *Cecropterus lyciades* | GCA_002930495.1 |
| Hesperiidae | Eudaminae | *Spicauda simplicius* | GCA_949699795.1 |
| Hesperiidae | Eudaminae | *Epargyreus clarus* | GCA_041222505.2 |
| Hesperiidae | Hesperiinae | *Gegenes nostrodamus* | GCA_964291895.1 |
| Hesperiidae | Hesperiinae | *Euphyes dukesi* | GCA_049997335.1 |
| Hesperiidae | Hesperiinae | *Hesperia comma* | GCA_905404135.1 |
| Hesperiidae | Hesperiinae | *Lerema accius* | GCA_001278395.1 |
| Hesperiidae | Hesperiinae | *Ochlodes sylvanus* | GCA_905404295.2 |
| Hesperiidae | Hesperiinae | *Thymelicus lineola* | GCA_963932265.1 |
| Hesperiidae | Hesperiinae | *Thymelicus sylvestris* | GCA_911387775.1 |
| Hesperiidae | Hesperiinae | *Megathymus violae* | GCA_003671415.1 |
| Hesperiidae | Heteropterinae | *Carterocephalus palaemon* | GCA_944567765.1 |
| Hesperiidae | Pyrginae | *Carcharodus alceae* | GCA_964261735.1 |
| Hesperiidae | Pyrginae | *Erynnis tages* | GCA_905147235.1 |
| Hesperiidae | Pyrginae | *Muschampia proto* | GCA_964304755.1 |
| Hesperiidae | Pyrginae | *Pyrgus alveus* | GCA_964263985.1 |
| Hesperiidae | Pyrginae | *Pyrgus malvae* | GCA_911387765.1 |
| Hesperiidae | Pyrginae | *Spialia orbifer* | GCA_965433205.1 |
| Hesperiidae | Pyrginae | *Spialia rosae* | GCA_964288835.1 |
| Hesperiidae | Pyrrhopyginae | *Parelbella ahira* | GCA_018244795.1 |
| Lycaenidae | Lycaeninae | *Helleia helle* | GCA_963853865.1 |
| Lycaenidae | Lycaeninae | *Lycaena hippothoe* | GCA_964264015.1 |
| Lycaenidae | Lycaeninae | *Lycaena phlaeas* | GCA_905333005.2 |
| Lycaenidae | Polyommatinae | *Albulina orbitula* | GCA_964258695.1 |
| Lycaenidae | Polyommatinae | *Aricia agestis* | GCA_905147365.1 |
| Lycaenidae | Polyommatinae | *Celastrina argiolus* | GCA_905187575.2 |
| Lycaenidae | Polyommatinae | *Cupido minimus* | GCA_965195375.1 |
| Lycaenidae | Polyommatinae | *Cyaniris semiargus* | GCA_905187585.1 |
| Lycaenidae | Polyommatinae | *Eumedonia eumedon* | GCA_964396525.1 |
| Lycaenidae | Polyommatinae | *Glaucopsyche alexis* | GCA_905404095.1 |
| Lycaenidae | Polyommatinae | *Lampides boeticus* | GCA_964656195.1 |
| Lycaenidae | Polyommatinae | *Leptotes pirithous* | GCA_965112865.1 |
| Lycaenidae | Polyommatinae | *Lysandra bellargus* | GCA_905333045.1 |
| Lycaenidae | Polyommatinae | *Phengaris alcon* | GCA_037179445.1 |
| Lycaenidae | Polyommatinae | *Plebejus argus* | GCA_905404155.3 |
| Lycaenidae | Polyommatinae | *Polyommatus icarus* | GCA_937595015.1 |

| | | | |
|---|---|---|---|
| Lycaenidae | Theclinae | *Eumaeus atala* | GCA_017140195.1 |
| Lycaenidae | Theclinae | *Satyrium pruni* | GCA_964274205.1 |
| Lycaenidae | Theclinae | *Laeosopis roboris* | GCA_964417165.1 |
| Lycaenidae | Theclinae | *Tomares ballus* | GCA_965153325.1 |
| Nymphalidae | Apaturinae | *Hestina assimilis* | GCA_023373885.1 |
| Nymphalidae | Charaxinae | *Charaxes jasius* | GCA_965212305.1 |
| Nymphalidae | Danainae | *Danaus chryssipus* | GCA_916720795.1 |
| Nymphalidae | Danainae | *Danaus plexippus* | GCA_018135715.1 |
| Nymphalidae | Danainae | *Ithomia salapia* | GCA_028829205.1 |
| Nymphalidae | Danainae | *Napeogenes sylphis* | GCA_959347405.2 |
| Nymphalidae | Danainae | *Scada zemira* | GCA_964345855.1 |
| Nymphalidae | Heliconiinae | *Brenthis ino* | GCA_921882275.1 |
| Nymphalidae | Heliconiinae | *Heliconius erato* | Hera v1 |
| Nymphalidae | Heliconiinae | *Heliconius melpomene* | Hmel v2.5 |
| Nymphalidae | Heliconiinae | *Boloria euphrosyne* | GCA_951802675.2 |
| Nymphalidae | Limenitidinae | *Limenitis camilla* | GCA_905147385.1 |
| Nymphalidae | Nymphalinae | *Hypolimnas misippus* | GCA_037950945.1 |
| Nymphalidae | Nymphalinae | *Euphydryas aurinia* | GCA_965226145.1 |
| Nymphalidae | Nymphalinae | *Melitaea cinxia* | GCA_905220565.1 |
| Nymphalidae | Nymphalinae | *Nymphalis io* | GCA_905147045.1 |
| Nymphalidae | Nymphalinae | *Vanessa atalanta* | GCA_905147765.2 |
| Nymphalidae | Nymphalinae | *Vanessa cardui* | GCA_905220365.2 |
| Nymphalidae | Nymphalinae | *Vanessa tameamea* | GCA_037043105.1 |
| Nymphalidae | Satyrinae | *Elymnias hypermnestra* | GCA_015832385.1 |
| Nymphalidae | Satyrinae | *Bicyclus anynana* | GCA_947172395.1 |
| Nymphalidae | Satyrinae | *Maniola jurtina* | GCA_905333055.1 |
| Nymphalidae | Satyrinae | *Pararge aegeria* | GCA_905163445.1 |
| Nymphalidae | Satyrinae | *Erebia epiphron* | GCA_963932025.1 |
| Nymphalidae | Satyrinae | *Hipparchia semele* | GCA_933228805.2 |
| Nymphalidae | Satyrinae | *Lasiommata megera* | GCA_928268935.1 |
| Nymphalidae | Satyrinae | *Melanargia galathea* | GCA_920104075.1 |
| Outgroup | | *Choristoneura fumiferana* | GCF_025370935.1 |
| Papilionidae | Baroniinae | *Baronia brevicornis* | GCA_031353405.1 |
| Papilionidae | Papilioninae | *Graphium doson* | GCA_051624095.1 |
| Papilionidae | Papilioninae | *Graphium sarpedon* | GCA_040363715.1 |
| Papilionidae | Papilioninae | *Iphiclides podalirius* | GCA_933534255.1 |
| Papilionidae | Papilioninae | *Meandrusa payeni* | GCA_029286785.1 |
| Papilionidae | Papilioninae | *Teinopalpus imperialis* | GCA_029286865.1 |
| Papilionidae | Papilioninae | *Papilio bianor* | GCA_040363705.1 |

| | | | |
|---|---|---|---|
| Papilionidae | Papilioninae | *Papilio demoleus* | GCA_029286655.1 |
| Papilionidae | Papilioninae | *Papilio glaucus* | GCA_000931545.1 |
| Papilionidae | Papilioninae | *Papilio machaon* | GCA_912999745.1 |
| Papilionidae | Papilioninae | *Papilio polytes* | GCF_000836215.1 |
| Papilionidae | Papilioninae | *Papilio xuthus* | GCA_000836235.2 |
| Papilionidae | Papilioninae | *Battus philenor* | GCA_028537555.1 |
| Papilionidae | Papilioninae | *Ornithoptera alexandrae* | GCA_029030555.1 |
| Papilionidae | Papilioninae | *Troides aeacus* | GCA_033220335.2 |
| Papilionidae | Parnassiinae | *Parnassius apollo* | GCA_907164705.1 |
| Papilionidae | Parnassiinae | *Parnassius glacialis* | GCA_033319125.1 |
| Papilionidae | Parnassiinae | *Parnassius mnemosyne* | GCA_963668995.1 |
| Papilionidae | Parnassiinae | *Sericinus montela* | GCA_029286605.1 |
| Papilionidae | Parnassiinae | *Bhutanitis thaidina* | GCA_029286595.1 |
| Papilionidae | Parnassiinae | *Luehdorfia chinensis* | GCA_019845155.1 |
| Papilionidae | Parnassiinae | *Zerynthia rumina* | GCA_965178335.1 |
| Pieridae | Coliadinae | *Colias croceus* | GCA_905220415.1 |
| Pieridae | Coliadinae | *Colias phicomone* | GCA_964270545.1 |
| Pieridae | Coliadinae | *Eurema daira* | GCA_965240345.1 |
| Pieridae | Coliadinae | *Eurema hecabe* | GCA_026213755.1 |
| Pieridae | Coliadinae | *Gonepteryx rhamni* | GCA_965217435.1 |
| Pieridae | Coliadinae | *Phoebis sennae* | GCA_001586405.1 |
| Pieridae | Coliadinae | *Zerene cesonia* | GCA_012273895.2 |
| Pieridae | Dismorphiinae | *Leptidea sinapis* | GCA_905404315.1 |
| Pieridae | Pierinae | *Anthocharis cardamines* | GCA_905404175.1 |
| Pieridae | Pierinae | *Anthocharis euphenoides* | GCA_965113005.1 |
| Pieridae | Pierinae | *Aporia crataegi* | GCA_912999735.1 |
| Pieridae | Pierinae | *Euchloe belemia* | GCA_964340475.1 |
| Pieridae | Pierinae | *Euchloe simplonia* | GCA_964265075.1 |
| Pieridae | Pierinae | *Leptophobia aripa* | GCA_951799465.1 |
| Pieridae | Pierinae | *Leptosia nina* | GCA_963661955.1 |
| Pieridae | Pierinae | *Pieris brassicae* | GCA_905147105.1 |
| Pieridae | Pierinae | *Pieris napi* | GCA_905475465.2 |
| Pieridae | Pierinae | *Pieris rapae* | GCA_905147795.1 |
| Pieridae | Pierinae | *Pontia edusa* | GCA_965196675.1 |
| Pieridae | Pierinae | *Colotis evagore* | GCA_964332265.1 |
| Riodinidae | Riodininae | *Apodemia mormo* | GCA_036924255.1 |
| Riodinidae | Riodininae | *Calephelis nemesis* | GCA_002245505.1 |

**Table S3. Results from CAFE gene family analysis.**

| Gene family | Model | -lnL | lambda 1 | lambda 2 |
| --- | --- | --- | --- | --- |
| FPPS | One-lambda | 175.61 | 0.0049324 | |
| FPPS | Two-lambda | 156.06 | 0.0024002 | 0.012774 |
| GGPPS | One-lambda | 236.044 | 0.010417 | |
| GGPPS | Two-lambda | 231.288 | 0.010417 | 0.00089104 |

**Table S4. Summary of HyPhy selection analyses for FPPS- and GGPPS-derived TPS clades.** Foreground and reference designations include all branches within the specified clades, including stem branches. Significance thresholds are method-specific and are reported as p or FDR-corrected q values as appropriate based on recommendations in the HyPhy documentation. For RELAX, $k < 1$ indicates relaxed selection in the foreground relative to the reference branch set. For site-wise analyses, results are reported as the number of significant sites relative to the total number of sites tested.

| Analysis | Gene family | Foreground clade specified | Reference clade(s) specified | Significance threshold | Inference |
| --- | --- | --- | --- | --- | --- |
| **RELAX** (relaxed or intensified selection relative to reference, gene-wide) | FPPS | FPPS-derived TPS | FPPS1, FPPS2 | $p \leq 0.05$ | Relaxed selection ($k = 0.68$), $p < 0.0001$ |
| | GGPPS | GGPPS-derived TPS | GGPPS | | Relaxed selection ($k = 0.58$), $p < 0.0001$ |
| **Contrast-FEL** (differences in selective pressure between foreground and reference branch sets, site-wise) | FPPS | FPPS-derived TPS | FPPS1, FPPS2 | $q \leq 0.2$ | Different dN/dS at 338/366 sites |
| | GGPPS | GGPPS-derived TPS | GGPPS | | Different dN/dS at 295/307 sites |
| **FEL** (pervasive positive or purifying selection, site-wise) | FPPS | FPPS-derived TPS | N/A | $p \leq 0.1$ | Evidence for positive selection: 0/366 sites; Evidence for purifying selection: 363/366 sites |
| | GGPPS | GGPPS-derived TPS | N/A | | Evidence for positive selection at 0/307 sites; Evidence for purifying selection at 276/307 sites |
| **BUSTED** (episodic positive selection, gene-wide) | FPPS | FPPS-derived TPS | N/A | $p \leq 0.05$ | Evidence for episodic positive selection on branches in the TPS clade, $p < 0.0001$ |
| | GGPPS | GGPPS-derived TPS | N/A | | Evidence for episodic positive selection on branches in the TPS clade, $p < 0.0001$ |
| **MEME** (episodic positive selection, site-wise) | FPPS | FPPS-derived TPS | N/A | $p \leq 0.1$ | Evidence for episodic positive selection at 37/366 sites |
| | GGPPS | GGPPS-derived TPS | N/A | | Evidence for episodic positive selection at 50/307 sites |

**Table S5. Enzymatic products detected from TPS and IDS assays with recombinant *Danaus chrysippus* TPS1.** Compound abundance is shown in ng. Phosphatase-treatment conversion products are reported from IDS assays if they were of a larger chain-length than the provided substrates, indicating enzymatic polymerization. *, assessed for chirality (see Figure S53).

| **TPS assays** | **Substrates** | | |
|---|---|---|---|
| **Compound** | **DMAPP + IPP** | **GPP + IPP** | **FPP + IPP** |
| β-myrcene | 11.3 ± 15.9 | 3701.1 ± 521.1 | 0.0 ± 0.0 |
| (*E*)-β-ocimene | 0.0 ± 0.0 | 19.0 ± 13.9 | 0.0 ± 0.0 |
| Linalool* | 0.0 ± 0.0 | 3815.0 ± 425.1 | 0.0 ± 0.0 |
| Geraniol | 0.0 ± 0.0 | 197.1 ± 56.0 | 0.0 ± 0.0 |
| (*E*)-β-farnesene | 0.0 ± 0.0 | 0.0 ± 0.0 | 1538.9 ± 583.9 |
| Nerolidol* | 0.0 ± 0.0 | 0.0 ± 0.0 | 2027.7 ± 1067.7 |

| **IDS assays** | **Substrates** | | |
|---|---|---|---|
| **Compound** | **DMAPP + IPP** | **GPP + IPP** | **FPP + IPP** |
| Nerol | 0.0 ± 0.0 | *N/A* | *N/A* |
| Geraniol | 0.0 ± 0.0 | *N/A* | *N/A* |
| (*Z*,*E*)-farnesol | 0.0 ± 0.0 | 0.0 ± 0.0 | *N/A* |
| (*E*,*E*)-farnesol | 0.0 ± 0.0 | 0.0 ± 0.0 | *N/A* |
| Geranylgeraniol | 0.0 ± 0.0 | 0.0 ± 0.0 | 0.0 ± 0.0 |

**Table S6. Enzymatic products detected from TPS and IDS assays with recombinant *Danaus chrysippus* TPS2**. Product abundance is shown in ng and standard deviation (±) is shown for three technical replicates. [*], assessed for chirality (see Figure S53). [†], putatively identified via comparisons to Wiley Registry/NIST EI mass spectral library entries.

| **TPS assays** | **Substrates** | | |
| --- | --- | --- | --- |
| **Compound** | **DMAPP + IPP** | **GPP + IPP** | **FPP + IPP** |
| β-myrcene | 0.0 ± 0.0 | 5837.2 ± 425.6 | 0.0 ± 0.0 |
| (*E*)-β-ocimene | 0.0 ± 0.0 | 18.5 ± 8.7 | 0.0 ± 0.0 |
| Cyclic monoterpene 5 (RI=1095.5) | 0.0 ± 0.0 | 59.5 ± 3.1 | 0.0 ± 0.0 |
| Linalool[*] | 0.0 ± 0.0 | 626.3 ± 34.8 | 0.0 ± 0.0 |
| α-terpineol | 0.0 ± 0.0 | 28.4 ± 0.8 | 0.0 ± 0.0 |
| Geraniol | 0.0 ± 0.0 | 50.0 ± 1.0 | 0.0 ± 0.0 |
| (*E*)-β-farnesene | 0.0 ± 0.0 | 0.0 ± 0.0 | 1637.4 ± 97.2 |
| (*Z*,*E*)-α-farnesene (RI=1499.4)[†] | 0.0 ± 0.0 | 0.0 ± 0.0 | 6.0 ± 4.4 |
| (*E,E*)-α-farnesene (RI=1514.3)[†] | 0.0 ± 0.0 | 0.0 ± 0.0 | 121.0 ± 30.1 |
| β-bisabolene | 0.0 ± 0.0 | 0.0 ± 0.0 | 22.5 ± 7.8 |
| Bisabolene isomer 1 (RI=1555.7)[†] | 0.0 ± 0.0 | 0.0 ± 0.0 | 35.1 ± 5.4 |
| Nerolidol[*] | 0.0 ± 0.0 | 0.0 ± 0.0 | 903.5 ± 92.2 |
| (*E,E*)-farnesol | 0.0 ± 0.0 | 0.0 ± 0.0 | 543.7 ± 74.8 |

| **IDS assays** | **Substrates** | | |
| --- | --- | --- | --- |
| **Compound** | **DMAPP + IPP** | **GPP + IPP** | **FPP + IPP** |
| Nerol | 0.0 ± 0.0 | *N/A* | *N/A* |
| Geraniol | 0.0 ± 0.0 | *N/A* | *N/A* |
| (*Z*,*E*)-farnesol | 0.0 ± 0.0 | 0.0 ± 0.0 | *N/A* |
| (*E,E*)-farnesol | 0.0 ± 0.0 | 0.0 ± 0.0 | *N/A* |
| Geranylgeraniol | 0.0 ± 0.0 | 0.0 ± 0.0 | 0.0 ± 0.0 |

**Table S7. Enzymatic products detected from TPS and IDS assays with recombinant *Danaus chrysippus* TPS3**. Product abundance is shown in ng and standard deviation (±) is shown for three technical replicates. [*], assessed for chirality (see Figure S53). [†], putatively identified via comparisons to Wiley Registry/NIST EI mass spectral library entries.

| **TPS assays** | **Substrates** | | |
| --- | --- | --- | --- |
| **Compound** | **DMAPP + IPP** | **GPP + IPP** | **FPP + IPP** |
| β-myrcene | 0.0 ± 0.0 | 5258.9 ± 830.2 | 0.0 ± 0.0 |
| (*E*)-β-ocimene | 0.0 ± 0.0 | 28.1 ± 1.7 | 0.0 ± 0.0 |
| Cyclic monoterpene 5 (RI=1095.5) | 0.0 ± 0.0 | 22.9 ± 17.0 | 0.0 ± 0.0 |
| Linalool[*] | 0.0 ± 0.0 | 1155.5 ± 83.3 | 0.0 ± 0.0 |
| Geraniol | 0.0 ± 0.0 | 384.3 ± 7.6 | 0.0 ± 0.0 |
| (*E*)-β-farnesene | 0.0 ± 0.0 | 0.0 ± 0.0 | 2572.2 ± 261.8 |
| (*E,E*)-α-farnesene (RI=1514.3) [†] | 0.0 ± 0.0 | 0.0 ± 0.0 | 12.0 ± 8.5 |
| Nerolidol[*] | 0.0 ± 0.0 | 0.0 ± 0.0 | 486.1 ± 17.3 |
| (*E,E*)-farnesol | 0.0 ± 0.0 | 0.0 ± 0.0 | 577.2 ± 34.6 |

| **IDS assays** | **Substrates** | | |
| --- | --- | --- | --- |
| **Compound** | **DMAPP + IPP** | **GPP + IPP** | **FPP + IPP** |
| Nerol | 0.0 ± 0.0 | *N/A* | *N/A* |
| Geraniol | 0.0 ± 0.0 | *N/A* | *N/A* |
| (*Z*,*E*)-farnesol | 0.0 ± 0.0 | 0.0 ± 0.0 | *N/A* |
| (*E*,*E*)-farnesol | 0.0 ± 0.0 | 0.0 ± 0.0 | *N/A* |
| Geranylgeraniol | 0.0 ± 0.0 | 0.0 ± 0.0 | 0.0 ± 0.0 |

**Table S8. Enzymatic products detected from TPS and IDS assays with recombinant *Danaus chrysippus* TPS4**. Product abundance is shown in ng and standard deviation (±) is shown for three technical replicates. [*], assessed for chirality (see Figure S53). [†], putatively identified via comparisons to Wiley Registry/NIST EI mass spectral library entries.

| **TPS assays** | **Substrates** | | |
| --- | --- | --- | --- |
| **Compound** | **DMAPP + IPP** | **GPP + IPP** | **FPP + IPP** |
| β-myrcene | 0.0 ± 0.0 | 3645.0 ± 380.1 | 0.0 ± 0.0 |
| Limonene | 0.0 ± 0.0 | 11.5 ± 1.1 | 0.0 ± 0.0 |
| Cyclic monoterpene (RI=1095.5) | 0.0 ± 0.0 | 12.5 ± 8.9 | 0.0 ± 0.0 |
| Linalool | 0.0 ± 0.0 | 257.7 ± 23.8 | 0.0 ± 0.0 |
| α-terpineol | 0.0 ± 0.0 | 18.8 ± 4.9 | 0.0 ± 0.0 |
| Geraniol | 0.0 ± 0.0 | 59.9 ± 0.6 | 0.0 ± 0.0 |
| (*E*)-β-farnesene | 0.0 ± 0.0 | 0.0 ± 0.0 | 312.8 ± 12.9 |
| (*Z,E*)-α-farnesene (RI=1499.4) [†] | 0.0 ± 0.0 | 0.0 ± 0.0 | 9.3 ± 0.7 |
| (*E,E*)-α-farnesene (RI=1514.3) [†] | 0.0 ± 0.0 | 0.0 ± 0.0 | 18.8 ± 8.8 |
| Nerolidol[*] | 0.0 ± 0.0 | 0.0 ± 0.0 | 676.4 ± 80.0 |
| (*E,E*)-farnesol | 0.0 ± 0.0 | 0.0 ± 0.0 | 1052.6 ± 124.5 |

| **IDS assays** | **Substrates** | | |
| --- | --- | --- | --- |
| **Compound** | **DMAPP + IPP** | **GPP + IPP** | **FPP + IPP** |
| Nerol | 0.0 ± 0.0 | *N/A* | *N/A* |
| Geraniol | 0.0 ± 0.0 | *N/A* | *N/A* |
| (*Z*,*E*)-farnesol | 0.0 ± 0.0 | 0.0 ± 0.0 | *N/A* |
| (*E*,*E*)-farnesol | 0.0 ± 0.0 | 0.0 ± 0.0 | *N/A* |
| Geranylgeraniol | 0.0 ± 0.0 | 0.0 ± 0.0 | 0.0 ± 0.0 |

**Table S9. Enzymatic products detected from TPS and IDS assays with recombinant *Danaus chrysippus* TPS5.** Product abundance is shown in ng and standard deviation (±) is shown for three technical replicates. †, putatively identified via comparisons to Wiley Registry/NIST EI mass spectral library entries.

| **TPS assays** | **Substrates** | | |
| --- | --- | --- | --- |
| **Compound** | **DMAPP + IPP** | **GPP + IPP** | **FPP + IPP** |
| (*E*)-β-ocimene | 0.0 ± 0.0 | 1088.7 ± 651.7 | 0.0 ± 0.0 |
| Linalool | 0.0 ± 0.0 | 56.5 ± 30.9 | 0.0 ± 0.0 |
| Geraniol | 0.0 ± 0.0 | 14.8 ± 4.6 | 0.0 ± 0.0 |
| (*E,E*)-α-farnesene (RI=1514.3) † | 0.0 ± 0.0 | 0.0 ± 0.0 | 837.8 ± 46.0 |
| Nerolidol | 0.0 ± 0.0 | 0.0 ± 0.0 | 73.8 ± 8.2 |
| (*E,E*)-farnesol | 0.0 ± 0.0 | 0.0 ± 0.0 | 53.9 ± 10.5 |

| **IDS assays** | **Substrates** | | |
| --- | --- | --- | --- |
| **Compound** | **DMAPP + IPP** | **GPP + IPP** | **FPP + IPP** |
| Nerol | 0.0 ± 0.0 | *N/A* | *N/A* |
| Geraniol | 0.0 ± 0.0 | *N/A* | *N/A* |
| (*Z*,*E*)-farnesol | 0.0 ± 0.0 | 0.0 ± 0.0 | *N/A* |
| (*E*,*E*)-farnesol | 0.0 ± 0.0 | 0.0 ± 0.0 | *N/A* |
| Geranylgeraniol | 0.0 ± 0.0 | 0.0 ± 0.0 | 0.0 ± 0.0 |

**Table S10. Enzymatic products detected from TPS and IDS assays with recombinant *Danaus chrysippus* TPS6.** Product abundance is shown in ng and standard deviation (±) is shown for three technical replicates. †, putatively identified via comparisons to Wiley Registry/NIST EI mass spectral library entries.

| **TPS assays** | **Substrates** | | |
| --- | --- | --- | --- |
| **Compound** | **DMAPP + IPP** | **GPP + IPP** | **FPP + IPP** |
| (*E*)-β-ocimene | 0.0 ± 0.0 | 266.4 ± 5.6 | 0.0 ± 0.0 |
| Linalool | 0.0 ± 0.0 | 9.9 ± 1.0 | 0.0 ± 0.0 |
| Geraniol | 0.0 ± 0.0 | 42.0 ± 2.6 | 0.0 ± 0.0 |
| (*E,E*)-α-farnesene (RI=1514.3) † | 0.0 ± 0.0 | 0.0 ± 0.0 | 7.7 ± 0.9 |
| (*E,E*)-farnesol | 0.0 ± 0.0 | 0.0 ± 0.0 | 12.7 ± 0.6 |

| **IDS assays** | **Substrates** | | |
| --- | --- | --- | --- |
| **Compound** | **DMAPP + IPP** | **GPP + IPP** | **FPP + IPP** |
| Nerol | 0.0 ± 0.0 | *N/A* | *N/A* |
| Geraniol | 0.0 ± 0.0 | *N/A* | *N/A* |
| (*Z*,*E*)-farnesol | 0.0 ± 0.0 | 0.0 ± 0.0 | *N/A* |
| (*E*,*E*)-farnesol | 0.0 ± 0.0 | 0.0 ± 0.0 | *N/A* |
| Geranylgeraniol | 0.0 ± 0.0 | 0.0 ± 0.0 | 0.0 ± 0.0 |

**Table S11. Enzymatic products detected from TPS and IDS assays with recombinant *Heliconius melpomene* HmelOS.** Product abundance is shown in ng and standard deviation (±) is shown for three technical replicates. [*], assessed for chirality (see Figure S53). †, putatively identified via comparisons to Wiley Registry/NIST EI mass spectral library entries.

| **TPS assays** | **Substrates** | | |
| --- | --- | --- | --- |
| **Compound** | **DMAPP + IPP** | **GPP + IPP** | **FPP + IPP** |
| (*E*)-β-ocimene | 0.0 ± 0.0 | 5332.5 ± 977.4 | 0.0 ± 0.0 |
| Linalool[*] | 0.0 ± 0.0 | 155.1 ± 16.1 | 0.0 ± 0.0 |
| (*E,E*)-α-farnesene (RI=1514.3) [†] | 0.0 ± 0.0 | 0.0 ± 0.0 | 3359.6 ± 679.2 |
| Nerolidol[*] | 0.0 ± 0.0 | 0.0 ± 0.0 | 389.6 ± 61.1 |
| (*E,E*)-farnesol | 0.0 ± 0.0 | 0.0 ± 0.0 | 36.7 ± 14.1 |

| **IDS assays** | **Substrates** | | |
| --- | --- | --- | --- |
| **Compound** | **DMAPP + IPP** | **GPP + IPP** | **FPP + IPP** |
| Nerol | 0.0 ± 0.0 | *N/A* | *N/A* |
| Geraniol | 0.0 ± 0.0 | *N/A* | *N/A* |
| (*Z*,*E*)-farnesol | 0.0 ± 0.0 | 0.0 ± 0.0 | *N/A* |
| (*E*,*E*)-farnesol | 0.0 ± 0.0 | 0.0 ± 0.0 | *N/A* |
| Geranylgeraniol | 0.0 ± 0.0 | 0.0 ± 0.0 | 0.0 ± 0.0 |

**Table S12. Enzymatic products detected from TPS and IDS assays with recombinant *Heliconius melpomene* TPS1.** Product abundance is shown in ng and standard deviation (±) is shown for three technical replicates. *, assessed for chirality (see Figure S53).

| **TPS assays** | **Substrates** | | |
| --- | --- | --- | --- |
| **Compound** | **DMAPP + IPP** | **GPP + IPP** | **FPP + IPP** |
| β-myrcene | 0.0 ± 0.0 | 72.6 ± 3.3 | 0.0 ± 0.0 |
| (*E*)-β-ocimene | 0.0 ± 0.0 | 23.4 ± 1.4 | 0.0 ± 0.0 |
| Linalool* | 0.0 ± 0.0 | 2251.1 ± 80.7 | 0.0 ± 0.0 |
| Geraniol | 0.0 ± 0.0 | 126.4 ± 2.4 | 0.0 ± 0.0 |
| (*E*)-β-farnesene | 0.0 ± 0.0 | 0.0 ± 0.0 | 99.7 ± 7.6 |
| Nerolidol* | 0.0 ± 0.0 | 0.0 ± 0.0 | 2774.5 ± 148.2 |
| (*E,E*)-farnesol | 0.0 ± 0.0 | 0.0 ± 0.0 | 59.9 ± 4.0 |

| **IDS assays** | **Substrates** | | |
| --- | --- | --- | --- |
| **Compound** | **DMAPP + IPP** | **GPP + IPP** | **FPP + IPP** |
| Nerol | 0.0 ± 0.0 | *N/A* | *N/A* |
| Geraniol | 0.0 ± 0.0 | *N/A* | *N/A* |
| (*Z*,*E*)-farnesol | 0.0 ± 0.0 | 0.0 ± 0.0 | *N/A* |
| (*E*,*E*)-farnesol | 0.0 ± 0.0 | 0.0 ± 0.0 | *N/A* |
| Geranylgeraniol | 0.0 ± 0.0 | 0.0 ± 0.0 | 0.0 ± 0.0 |

**Table S13. Enzymatic products detected from TPS and IDS assays with recombinant *Iphiclides podalirius* TPS1.** Product abundance is shown in ng and standard deviation (±) is shown for three technical replicates.

| **TPS assays** | **Substrates** | | |
| --- | --- | --- | --- |
| **Compound** | **DMAPP + IPP** | **GPP + IPP** | **FPP + IPP** |
| Geraniol | 0.0 ± 0.0 | 32.3 ± 18.4 | 0.0 ± 0.0 |
| (*E,E*)-farnesol | 0.0 ± 0.0 | 0.0 ± 0.0 | 587.4 ± 24.7 |

| **IDS assays** | **Substrates** | | |
| --- | --- | --- | --- |
| **Compound** | **DMAPP + IPP** | **GPP + IPP** | **FPP + IPP** |
| Nerol | 0.0 ± 0.0 | *N/A* | *N/A* |
| Geraniol | 0.0 ± 0.0 | *N/A* | *N/A* |
| (*Z*,*E*)-farnesol | 0.0 ± 0.0 | 0.0 ± 0.0 | *N/A* |
| (*E*,*E*)-farnesol | 0.0 ± 0.0 | 0.0 ± 0.0 | *N/A* |
| Geranylgeraniol | 0.0 ± 0.0 | 0.0 ± 0.0 | 0.0 ± 0.0 |

**Table S14. Enzymatic products detected from TPS and IDS assays with recombinant *Iphiclides podalirius* TPS2.** Product abundance is shown in ng and standard deviation (±) is shown for three technical replicates.

| **TPS assays** | **Substrates** | | |
| --- | --- | --- | --- |
| **Compound** | **DMAPP + IPP** | **GPP + IPP** | **FPP + IPP** |
| Limonene | 5.3 ± 0.6 | 0.0 ± 0.0 | 0.0 ± 0.0 |
| α-terpineol | 37.9 ± 1.6 | 0.0 ± 0.0 | 0.0 ± 0.0 |
| (*Z,E*)-farnesol | 0.0 ± 0.0 | 13.0 ± 6.8 | 0.0 ± 0.0 |
| (*E,E*)-farnesol | 0.0 ± 0.0 | 0.0 ± 0.0 | 24.1 ± 5.5 |

| **IDS assays** | **Substrates** | | |
| --- | --- | --- | --- |
| **Compound** | **DMAPP + IPP** | **GPP + IPP** | **FPP + IPP** |
| Nerol | 564.8 ± 9.5 | *N/A* | *N/A* |
| Geraniol | 0.0 ± 0.0 | *N/A* | *N/A* |
| (*Z,E*)-farnesol | 0.0 ± 0.0 | 317.7 ± 31.4 | *N/A* |
| (*E,E*)-farnesol | 0.0 ± 0.0 | 13.0 ± 5.0 | *N/A* |
| Geranylgeraniol | 0.0 ± 0.0 | 0.0 ± 0.0 | 0.0 ± 0.0 |

**Table S15. Enzymatic products detected from TPS and IDS assays with recombinant *Iphiclides podalirius* TPS3.** Product abundance is shown in ng and standard deviation (±) is shown for three technical replicates.

| **TPS assays** | **Substrates** | | |
| --- | --- | --- | --- |
| **Compound** | **DMAPP + IPP** | **GPP + IPP** | **FPP + IPP** |
| (*E,E*)-farnesol | 15.6 ± 5.4 | 94.8 ± 15.3 | 119.5 ± 11.6 |

| **IDS assays** | **Substrates** | | |
| --- | --- | --- | --- |
| **Compound** | **DMAPP + IPP** | **GPP + IPP** | **FPP + IPP** |
| Nerol | 0.0 ± 0.0 | *N/A* | *N/A* |
| Geraniol | 688.4 ± 45.7 | *N/A* | *N/A* |
| (*Z,E*)-farnesol | 0.0 ± 0.0 | 0.0 ± 0.0 | *N/A* |
| (*E,E*)-farnesol | 0.0 ± 0.0 | 57.8 ± 9.3 | *N/A* |
| Geranylgeraniol | 0.0 ± 0.0 | 0.0 ± 0.0 | 0.0 ± 0.0 |

**Table S16. Enzymatic products detected from TPS and IDS assays with recombinant *Iphiclides podalirius* TPS4.** Product abundance is shown in ng and standard deviation (±) is shown for three technical replicates. *, assessed for chirality (see Figure S53). †, putatively identified via comparisons to Wiley Registry/NIST EI mass spectral library entries.

| **TPS assays** | **Substrates** | | |
| --- | --- | --- | --- |
| **Compound** | **DMAPP + IPP** | **GPP + IPP** | **FPP + IPP** |
| β-myrcene | 0.0 ± 0.0 | 100.9 ± 40.7 | 0.0 ± 0.0 |
| Limonene | 0.0 ± 0.0 | 36.8 ± 40.7 | 0.0 ± 0.0 |
| Linalool* | 0.0 ± 0.0 | 427.2 ± 137.0 | 0.0 ± 0.0 |
| Geraniol | 0.0 ± 0.0 | 1268.8 ± 378.1 | 0.0 ± 0.0 |
| (*E*)-β-farnesene | 0.0 ± 0.0 | 0.0 ± 0.0 | 37.2 ± 5.6 |
| (*E,E*)-α-farnesene (RI=1514.3) † | 0.0 ± 0.0 | 0.0 ± 0.0 | 6.5 ± 9.2 |
| Nerolidol* | 0.0 ± 0.0 | 0.0 ± 0.0 | 4746.8 ± 1076.3 |
| (*E,E*)-farnesol | 0.0 ± 0.0 | 0.0 ± 0.0 | 796.8 ± 198.5 |

| **IDS assays** | **Substrates** | | |
| --- | --- | --- | --- |
| **Compound** | **DMAPP + IPP** | **GPP + IPP** | **FPP + IPP** |
| Nerol | 0.0 ± 0.0 | *N/A* | *N/A* |
| Geraniol | 0.0 ± 0.0 | *N/A* | *N/A* |
| (*Z*,*E*)-farnesol | 0.0 ± 0.0 | 0.0 ± 0.0 | *N/A* |
| (*E*,*E*)-farnesol | 0.0 ± 0.0 | 0.0 ± 0.0 | *N/A* |
| Geranylgeraniol | 0.0 ± 0.0 | 0.0 ± 0.0 | 0.0 ± 0.0 |

**Table S17. Enzymatic products detected from TPS and IDS assays with recombinant *Iphiclides podalirius* TPS5**. Product abundance is shown in ng and standard deviation (±) is shown for three technical replicates.

| **TPS assays** | **Substrates** | | |
| --- | --- | --- | --- |
| **Compound** | **DMAPP + IPP** | **GPP + IPP** | **FPP + IPP** |
| β-myrcene | 0.0 ± 0.0 | 1936.5 ± 458.9 | 0.0 ± 0.0 |
| Limonene | 0.0 ± 0.0 | 23.2 ± 7.8 | 0.0 ± 0.0 |
| (*Z*)-β-ocimene | 0.0 ± 0.0 | 90.5 ± 16.0 | 0.0 ± 0.0 |
| (*E*)-β-ocimene | 0.0 ± 0.0 | 101.1 ± 25.2 | 0.0 ± 0.0 |
| Linalool | 0.0 ± 0.0 | 42.9 ± 2.5 | 0.0 ± 0.0 |
| (*E*)-β-farnesene | 0.0 ± 0.0 | 0.0 ± 0.0 | 8.4 ± 3.6 |
| (*E,E*)-farnesol | 0.0 ± 0.0 | 0.0 ± 0.0 | 521.2 ± 70.8 |

| **IDS assays** | **Substrates** | | |
| --- | --- | --- | --- |
| **Compound** | **DMAPP + IPP** | **GPP + IPP** | **FPP + IPP** |
| Nerol | 0.0 ± 0.0 | *N/A* | *N/A* |
| Geraniol | 0.0 ± 0.0 | *N/A* | *N/A* |
| (*Z*,*E*)-farnesol | 0.0 ± 0.0 | 0.0 ± 0.0 | *N/A* |
| (*E*,*E*)-farnesol | 0.0 ± 0.0 | 0.0 ± 0.0 | *N/A* |
| Geranylgeraniol | 0.0 ± 0.0 | 0.0 ± 0.0 | 0.0 ± 0.0 |

**Table S18. Enzymatic products detected from TPS and IDS assays with recombinant *Iphiclides podalirius* TPS6.** Product abundance is shown in ng and standard deviation (±) is shown for three technical replicates.

| **TPS assays** | **Substrates** | | |
|---|---|---|---|
| **Compound** | **DMAPP + IPP** | **GPP + IPP** | **FPP + IPP** |
| β-myrcene | 0.0 ± 0.0 | 181.0 ± 7.7 | 0.0 ± 0.0 |
| Limonene | 0.0 ± 0.0 | 97.1 ± 3.0 | 0.0 ± 0.0 |
| (*Z*)-β-ocimene | 0.0 ± 0.0 | 34.8 ± 1.9 | 0.0 ± 0.0 |
| (*E*)-β-ocimene | 0.0 ± 0.0 | 46.1 ± 2.9 | 0.0 ± 0.0 |
| Cyclic monoterpene 4 (RI=1074.6) | 0.0 ± 0.0 | 12.8 ± 1.3 | 0.0 ± 0.0 |
| Cyclic monoterpene 5 (RI=1095.5) | 0.0 ± 0.0 | 27.8 ± 1.1 | 0.0 ± 0.0 |
| Linalool | 0.0 ± 0.0 | 85.5 ± 2.0 | 0.0 ± 0.0 |
| Cyclic monoterpene 6 (RI=1106.0) | 0.0 ± 0.0 | 103.8 ± 5.6 | 0.0 ± 0.0 |
| α-terpineol | 0.0 ± 0.0 | 11.4 ± 1.0 | 0.0 ± 0.0 |
| Cyclic monoterpene 7 (RI=1215.3) | 0.0 ± 0.0 | 23.7 ± 1.5 | 0.0 ± 0.0 |
| Geraniol | 0.0 ± 0.0 | 54.7 ± 1.3 | 0.0 ± 0.0 |
| (*E*,*E*)-farnesol | 0.0 ± 0.0 | 0.0 ± 0.0 | 128.9 ± 3.1 |

| **TPS assays** | **Substrates** | | |
|---|---|---|---|
| **Compound** | **DMAPP + IPP** | **GPP + IPP** | **FPP + IPP** |
| Nerol | 0.0 ± 0.0 | *N/A* | *N/A* |
| Geraniol | 0.0 ± 0.0 | *N/A* | *N/A* |
| (*Z*,*E*)-farnesol | 0.0 ± 0.0 | 0.0 ± 0.0 | *N/A* |
| (*E*,*E*)-farnesol | 0.0 ± 0.0 | 0.0 ± 0.0 | *N/A* |
| Geranylgeraniol | 0.0 ± 0.0 | 0.0 ± 0.0 | 0.0 ± 0.0 |

**Table S19. Enzymatic products detected from TPS and IDS assays with recombinant *Iphiclides podalirius* TPS7.** Product abundance is shown in ng and standard deviation (±) is shown for three technical replicates. *, assessed for chirality (see Figure S53).

| **TPS assays** | **Substrates** | | |
| --- | --- | --- | --- |
| **Compound** | **DMAPP + IPP** | **GPP + IPP** | **FPP + IPP** |
| Linalool | 0.0 ± 0.0 | 28.4 ± 1.4 | 0.0 ± 0.0 |
| Geraniol | 0.0 ± 0.0 | 117.2 ± 10.4 | 0.0 ± 0.0 |
| Nerolidol* | 0.0 ± 0.0 | 0.0 ± 0.0 | 111.7 ± 4.5 |
| (*E*,*E*)-farnesol | 0.0 ± 0.0 | 1.3 ± 0.3 | 547.3 ± 18.5 |

| **IDS assays** | **Substrates** | | |
| --- | --- | --- | --- |
| **Compound** | **DMAPP + IPP** | **GPP + IPP** | **FPP + IPP** |
| Nerol | 0.0 ± 0.0 | *N/A* | *N/A* |
| Geraniol | 0.0 ± 0.0 | *N/A* | *N/A* |
| (*Z*,*E*)-farnesol | 0.0 ± 0.0 | 0.0 ± 0.0 | *N/A* |
| (*E*,*E*)-farnesol | 0.0 ± 0.0 | 0.0 ± 0.0 | *N/A* |
| Geranylgeraniol | 0.0 ± 0.0 | 0.0 ± 0.0 | 0.0 ± 0.0 |

**Table S20. Enzymatic products detected from TPS and IDS assays with recombinant *Leptidea sinapis* TPS1.** Product abundance is shown in ng and standard deviation (±) is shown for three technical replicates. †, putatively identified via comparisons to Wiley Registry/NIST EI mass spectral library entries.

| **TPS assays** | **Substrates** | | |
| --- | --- | --- | --- |
| **Compound** | **DMAPP + IPP** | **GPP + IPP** | **FPP + IPP** |
| (*E*)-β-ocimene | 86.3 ± 12.3 | 7878.0 ± 928.3 | 0.0 ± 0.0 |
| Linalool | 0.0 ± 0.0 | 27.7 ± 7.6 | 0.0 ± 0.0 |
| (*E*,*E*)-α-farnesene (RI=1514.3) † | 1.9 ± 2.6 | 4.6 ± 1.0 | 3285.4 ± 431.7 |

| **IDS assays** | **Substrates** | | |
| --- | --- | --- | --- |
| **Compound** | **DMAPP + IPP** | **GPP + IPP** | **FPP + IPP** |
| Nerol | 0.0 ± 0.0 | *N/A* | *N/A* |
| Geraniol | 0.0 ± 0.0 | *N/A* | *N/A* |
| (*Z*,*E*)-farnesol | 0.0 ± 0.0 | 0.0 ± 0.0 | *N/A* |
| (*E*,*E*)-farnesol | 0.0 ± 0.0 | 0.0 ± 0.0 | *N/A* |
| Geranylgeraniol | 0.0 ± 0.0 | 0.0 ± 0.0 | 0.0 ± 0.0 |

**Table S21. Enzymatic products detected from TPS and IDS assays with recombinant *Leptidea sinapis* TPS2.** Product abundance is shown in ng and standard deviation (±) is shown for three technical replicates. *, assessed for chirality (see Figure S53). †, putatively identified via comparisons to Wiley Registry/NIST EI mass spectral library entries.

| **TPS assays** | **Substrates** | | |
| --- | --- | --- | --- |
| **Compound** | **DMAPP + IPP** | **GPP + IPP** | **FPP + IPP** |
| (*Z*)-β-ocimene | 0.0 ± 0.0 | 228.9 ± 9.9 | 0.0 ± 0.0 |
| Linalool* | 6.5 ± 4.6 | 4560.9 ± 376.5 | 0.0 ± 0.0 |
| Geraniol | 0.0 ± 0.0 | 42.4 ± 3.8 | 0.0 ± 0.0 |
| (*Z*,*E*)-α-*f*arnesene (RI=1499.4) † | 0.0 ± 0.0 | 0.0 ± 0.0 | 113.0 ± 2.4 |
| Nerolidol* | 0.0 ± 0.0 | 0.0 ± 0.0 | 6662.3 ± 164.3 |
| (*E*,*E*)-farnesol | 0.0 ± 0.0 | 0.0 ± 0.0 | 62.3 ± 9.9 |

| **IDS assays** | **Substrates** | | |
| --- | --- | --- | --- |
| **Compound** | **DMAPP + IPP** | **GPP + IPP** | **FPP + IPP** |
| Nerol | 0.0 ± 0.0 | *N/A* | *N/A* |
| Geraniol | 0.0 ± 0.0 | *N/A* | *N/A* |
| (*Z*,*E*)-farnesol | 0.0 ± 0.0 | 0.0 ± 0.0 | *N/A* |
| (*E*,*E*)-farnesol | 0.0 ± 0.0 | 0.0 ± 0.0 | *N/A* |
| Geranylgeraniol | 0.0 ± 0.0 | 0.0 ± 0.0 | 0.0 ± 0.0 |

**Table S22. Enzymatic products detected from TPS and IDS assays with recombinant *Leptidea sinapis* TPS3.** Product abundance is shown in ng and standard deviation (±) is shown for three technical replicates.

| **TPS assays** | **Substrates** | | |
| --- | --- | --- | --- |
| **Compound** | **DMAPP + IPP** | **GPP + IPP** | **FPP + IPP** |
| β-myrcene | 0.0 ± 0.0 | 8.2 ± 11.6 | 0.0 ± 0.0 |
| Linalool | 0.0 ± 0.0 | 14.2 ± 6.0 | 0.0 ± 0.0 |
| (*E*)-β-farnesene | 0.0 ± 0.0 | 0.0 ± 0.0 | 233.1 ± 40.1 |
| (*E*,*E*)-farnesol | 0.0 ± 0.0 | 0.0 ± 0.0 | 1.9 ± 2.7 |

| **IDS assays** | **Substrates** | | |
| --- | --- | --- | --- |
| **Compound** | **DMAPP + IPP** | **GPP + IPP** | **FPP + IPP** |
| Nerol | 0.0 ± 0.0 | *N/A* | *N/A* |
| Geraniol | 0.0 ± 0.0 | *N/A* | *N/A* |
| (*Z*,*E*)-farnesol | 0.0 ± 0.0 | 0.0 ± 0.0 | *N/A* |
| (*E*,*E*)-farnesol | 0.0 ± 0.0 | 0.0 ± 0.0 | *N/A* |
| Geranylgeraniol | 0.0 ± 0.0 | 0.0 ± 0.0 | 0.0 ± 0.0 |

**Table S23. Enzymatic products detected from TPS and IDS assays with recombinant *Leptidea sinapis* TPS4.** Product abundance is shown in ng and standard deviation (±) is shown for three technical replicates.

| **TPS assays** | **Substrates** | | |
|---|---|---|---|
| **Compound** | **DMAPP + IPP** | **GPP + IPP** | **FPP + IPP** |
| β-myrcene | 0.0 ± 0.0 | 1000.0 ± 382.5 | 0.0 ± 0.0 |
| Linalool | 0.0 ± 0.0 | 7.7 ± 5.5 | 0.0 ± 0.0 |
| (*E*)-β-farnesene | 0.0 ± 0.0 | 0.0 ± 0.0 | 66.6 ± 8.5 |
| Nerolidol | 0.0 ± 0.0 | 0.0 ± 0.0 | 6.3 ± 5.8 |

| **IDS assays** | **Substrates** | | |
|---|---|---|---|
| **Compound** | **DMAPP + IPP** | **GPP + IPP** | **FPP + IPP** |
| Nerol | 0.0 ± 0.0 | *N/A* | *N/A* |
| Geraniol | 0.0 ± 0.0 | *N/A* | *N/A* |
| (*Z*,*E*)-farnesol | 0.0 ± 0.0 | 0.0 ± 0.0 | *N/A* |
| (*E*,*E*)-farnesol | 0.0 ± 0.0 | 0.0 ± 0.0 | *N/A* |
| Geranylgeraniol | 0.0 ± 0.0 | 0.0 ± 0.0 | 0.0 ± 0.0 |

**Table S24. Enzymatic products detected from TPS and IDS assays with recombinant *Leptidea sinapis* TPS5.** Product abundance is shown in ng and standard deviation (±) is shown for three technical replicates. *, assessed for chirality (see Figure S53). †, putatively identified via comparisons to Wiley Registry/NIST EI mass spectral library entries.

| **TPS assays** | **Substrates** | | |
| --- | --- | --- | --- |
| **Compound** | **DMAPP + IPP** | **FPP + IPP** | **FPP + IPP** |
| (*E*)-β-ocimene | 0.0 ± 0.0 | 23.6 ± 2.9 | 0.0 ± 0.0 |
| Linalool* | 0.0 ± 0.0 | 1482.0 ± 30.2 | 0.0 ± 0.0 |
| Geraniol | 0.0 ± 0.0 | 39.6 ± 7.2 | 0.0 ± 0.0 |
| (*E*)-β-farnesene | 0.0 ± 0.0 | 0.0 ± 0.0 | 10.6 ± 7.5 |
| (*Z*,*E*)-α-*f*arnesene (RI=1499.4) † | 0.0 ± 0.0 | 0.0 ± 0.0 | 20.5 ± 9.4 |
| (*E*,*E*)-α-farnesene (RI=1514.3) † | 0.0 ± 0.0 | 0.0 ± 0.0 | 14.5 ± 10.5 |
| Nerolidol* | 0.0 ± 0.0 | 0.0 ± 0.0 | 3914.0 ± 346.3 |
| (*E*,*E*)-farnesol | 0.0 ± 0.0 | 0.0 ± 0.0 | 42.0 ± 12.8 |

| **IDS assays** | **Substrates** | | |
| --- | --- | --- | --- |
| **Compound** | **DMAPP + IPP** | **GPP + IPP** | **FPP + IPP** |
| Nerol | 0.0 ± 0.0 | *N/A* | *N/A* |
| Geraniol | 0.0 ± 0.0 | *N/A* | *N/A* |
| (*Z*,*E*)-farnesol | 0.0 ± 0.0 | 0.0 ± 0.0 | *N/A* |
| (*E*,*E*)-farnesol | 0.0 ± 0.0 | 0.0 ± 0.0 | *N/A* |
| Geranylgeraniol | 0.0 ± 0.0 | 0.0 ± 0.0 | 0.0 ± 0.0 |

**Table S25. Enzymatic products detected from TPS and IDS assays with recombinant *Papilio bianor* TPS1.** Product abundance is shown in ng and standard deviation (±) is shown for three technical replicates. †, putatively identified via comparisons to Wiley Registry/NIST EI mass spectral library entries.

| **TPS assays** | **Substrates** | | |
| --- | --- | --- | --- |
| **Compound** | **DMAPP + IPP** | **GPP + IPP** | **FPP + IPP** |
| Cyclic monoterpene 1 (RI=940.4) | 0.0 ± 0.0 | 39.5 ± 11.3 | 0.0 ± 0.0 |
| β-myrcene | 0.0 ± 0.0 | 5182.0 ± 691.4 | 0.0 ± 0.0 |
| (*Z*)-β-ocimene | 0.0 ± 0.0 | 65.8 ± 14.5 | 0.0 ± 0.0 |
| (*E*)-β-ocimene | 0.0 ± 0.0 | 145.9 ± 3.7 | 0.0 ± 0.0 |
| Linalool | 0.0 ± 0.0 | 8.7 ± 6.9 | 0.0 ± 0.0 |
| (*E*)-β-farnesene | 0.0 ± 0.0 | 0.0 ± 0.0 | 92.5 ± 23.0 |
| (*E*,*E*)-α-farnesene (RI=1514.3) † | 0.0 ± 0.0 | 0.0 ± 0.0 | 11.8 ± 8.4 |
| β-bisabolene | 0.0 ± 0.0 | 0.0 ± 0.0 | 47.8 ± 25.6 |
| Nerolidol | 0.0 ± 0.0 | 0.0 ± 0.0 | 8.1 ± 11.5 |
| (*E*,*E*)-farnesol | 0.0 ± 0.0 | 0.0 ± 0.0 | 25.4 ± 23.7 |

| **IDS assays** | **Substrates** | | |
| --- | --- | --- | --- |
| **Compound** | **DMAPP + IPP** | **GPP + IPP** | **FPP + IPP** |
| Nerol | 0.0 ± 0.0 | *N/A* | *N/A* |
| Geraniol | 0.0 ± 0.0 | *N/A* | *N/A* |
| (*Z*,*E*)-farnesol | 0.0 ± 0.0 | 0.0 ± 0.0 | *N/A* |
| (*E*,*E*)-farnesol | 0.0 ± 0.0 | 0.0 ± 0.0 | *N/A* |
| Geranylgeraniol | 0.0 ± 0.0 | 0.0 ± 0.0 | 0.0 ± 0.0 |

**Table S26. Enzymatic products detected from TPS and IDS assays with recombinant *Papilio bianor* TPS2.** Product abundance is shown in ng and standard deviation (±) is shown for three technical replicates.

| **TPS assays** | **Substrates** | | |
| --- | --- | --- | --- |
| **Compound** | **DMAPP + IPP** | **GPP + IPP** | **FPP + IPP** |
| (*Z*)-β-ocimene | 0.0 ± 0.0 | 87.1 ± 10.6 | 0.0 ± 0.0 |
| (*E,E*)-farnesol | 0.0 ± 0.0 | 0.0 ± 0.0 | 47.3 ± 5.3 |

| **IDS assays** | **Substrates** | | |
| --- | --- | --- | --- |
| **Compound** | **DMAPP + IPP** | **GPP + IPP** | **FPP + IPP** |
| Nerol | 0.0 ± 0.0 | *N/A* | *N/A* |
| Geraniol | 0.0 ± 0.0 | *N/A* | *N/A* |
| (*Z,E*)-farnesol | 0.0 ± 0.0 | 0.0 ± 0.0 | *N/A* |
| (*E,E*)-farnesol | 0.0 ± 0.0 | 0.0 ± 0.0 | *N/A* |
| Geranylgeraniol | 0.0 ± 0.0 | 0.0 ± 0.0 | 0.0 ± 0.0 |

**Table S27. Enzymatic products detected from TPS and IDS assays with recombinant *Papilio bianor* TPS3.** Product abundance is shown in ng and standard deviation (±) is shown for three technical replicates.

| **TPS assays** | **Substrates** | | |
| --- | --- | --- | --- |
| **Compound** | **DMAPP + IPP** | **GPP + IPP** | **FPP + IPP** |
| Cyclic monoterpene 3 (RI=1051.3) | 26.8 ± 1.5 | 0.0 ± 0.0 | 0.0 ± 0.0 |
| Limonene | 51.4 ± 3.0 | 0.0 ± 0.0 | 0.0 ± 0.0 |
| Linalool | 0.0 ± 0.0 | 9.5 ± 2.6 | 0.0 ± 0.0 |
| α-terpineol | 345.6 ± 12.1 | 15.3 ± 1.1 | 0.0 ± 0.0 |
| Geraniol | 0.0 ± 0.0 | 33.9 ± 3.6 | 0.0 ± 0.0 |
| Cyclic sesquiterpene 8 (RT=1493.9) | 0.0 ± 0.0 | 8.3 ± 2.6 | 0.0 ± 0.0 |
| Cyclic sesquiterpene 16 (RT=1631.3) | 0.0 ± 0.0 | 6.2 ± 8.8 | 0.0 ± 0.0 |
| (*E*,*E*)-farnesol | 0.0 ± 0.0 | 115.8 ± 20.6 | 205.6 ± 34.0 |

| **IDS assays** | **Substrates** | | |
| --- | --- | --- | --- |
| **Compound** | **DMAPP + IPP** | **GPP + IPP** | **FPP + IPP** |
| Nerol | 0.0 ± 0.0 | *N/A* | *N/A* |
| Geraniol | 365.0 ± 33.1 | *N/A* | *N/A* |
| (*Z*,*E*)-farnesol | 0.0 ± 0.0 | 0.0 ± 0.0 | *N/A* |
| (*E*,*E*)-farnesol | 0.0 ± 0.0 | 118.6 ± 31.5 | *N/A* |
| Geranylgeraniol | 0.0 ± 0.0 | 0.0 ± 0.0 | 0.0 ± 0.0 |

**Table S28. Enzymatic products detected from TPS and IDS assays with recombinant *Papilio bianor* TPS4.** Product abundance is shown in ng and standard deviation (±) is shown for three technical replicates. †, putatively identified via comparisons to Wiley Registry/NIST EI mass spectral library entries.

| **TPS assays** | **Substrates** | | |
| --- | --- | --- | --- |
| **Compound** | **DMAPP + IPP** | **GPP + IPP** | **FPP + IPP** |
| Cyclic monoterpene 1 (RI=940.4) | 0.0 ± 0.0 | 9.0 ± 1.5 | 0.0 ± 0.0 |
| Cyclic monoterpene 2 (RI=979.7) | 0.0 ± 0.0 | 14.5 ± 2.3 | 0.0 ± 0.0 |
| β-myrcene | 0.0 ± 0.0 | 34.7 ± 24.6 | 0.0 ± 0.0 |
| Cyclic monoterpene 3 (RI=1051.3) | 0.0 ± 0.0 | 30.1 ± 1.9 | 0.0 ± 0.0 |
| Limonene | 19.7 ± 2.6 | 1856.8 ± 60.6 | 0.0 ± 0.0 |
| γ-terpinene (RI=1065.6) † | 0.0 ± 0.0 | 30.3 ± 2.1 | 0.0 ± 0.0 |
| Cyclic monoterpene 4 (RI=1074.6) | 0.0 ± 0.0 | 7.2 ± 6.0 | 0.0 ± 0.0 |
| Cyclic monoterpene 5 (RI=1095.5) | 0.0 ± 0.0 | 48.6 ± 1.4 | 0.0 ± 0.0 |
| Linalool | 0.0 ± 0.0 | 56.0 ± 4.1 | 0.0 ± 0.0 |
| Cyclic monoterpene 6 (RI=1106.0) | 0.0 ± 0.0 | 40.0 ± 28.4 | 0.0 ± 0.0 |
| α-terpineol | 0.0 ± 0.0 | 1094.4 ± 54.4 | 0.0 ± 0.0 |
| Geraniol | 0.0 ± 0.0 | 165.7 ± 20.0 | 0.0 ± 0.0 |
| Isodaucene (RI=1529.7) † | 10.3 ± 2.6 | 0.0 ± 0.0 | 6463.8 ± 360.5 |
| Bisabolene isomer 1 (RI=1555.7) † | 0.0 ± 0.0 | 0.0 ± 0.0 | 21.7 ± 8.5 |

| **IDS assays** | **Substrates** | | |
| --- | --- | --- | --- |
| **Compound** | **DMAPP + IPP** | **GPP + IPP** | **FPP + IPP** |
| Nerol | 0.0 ± 0.0 | *N/A* | *N/A* |
| Geraniol | 0.0 ± 0.0 | *N/A* | *N/A* |
| (*Z*,*E*)-farnesol | 0.0 ± 0.0 | 0.0 ± 0.0 | *N/A* |
| (*E*,*E*)-farnesol | 0.0 ± 0.0 | 0.0 ± 0.0 | *N/A* |
| Geranylgeraniol | 0.0 ± 0.0 | 0.0 ± 0.0 | 0.0 ± 0.0 |

**Table S29. Enzymatic products detected from TPS and IDS assays with recombinant *Papilio bianor* TPS5.** Product abundance is shown in ng and standard deviation (±) is shown for three technical replicates. †, putatively identified via comparisons to Wiley Registry/NIST EI mass spectral library entries.

| **TPS assays** | **Substrates** | | |
| --- | --- | --- | --- |
| **Compound** | **DMAPP + IPP** | **GPP + IPP** | **FPP + IPP** |
| β-myrcene | 0.0 ± 0.0 | 138.1 ± 12.1 | 0.0 ± 0.0 |
| (*Z*)-β-ocimene | 38.8 ± 8.5 | 4787.9 ± 622.2 | 0.0 ± 0.0 |
| (*E*)-β-ocimene | 0.0 ± 0.0 | 175.6 ± 25.1 | 0.0 ± 0.0 |
| Alloocimene (RI=1132.6) † | 0.0 ± 0.0 | 386.4 ± 19.4 | 0.0 ± 0.0 |
| Geraniol | 0.0 ± 0.0 | 40.0 ± 7.7 | 0.0 ± 0.0 |
| (*E*)-β-farnesene | 0.0 ±0.0 | 0.0 ± 0.0 | 14.0 ± 10.1 |
| (*Z*,*E*)-α-farnesene (RI=1499.4) † | 2.2 ± 1.0 | 0.0 ± 0.0 | 3046.4 ± 246.1 |
| (*E*,*E*)-α-farnesene (RI=1514.3) † | 0.0 ± 0.0 | 0.0 ± 0.0 | 183.8 ± 21.5 |
| (*E*,*E*)-farnesol | 0.0 ± 0.0 | 0.0 ± 0.0 | 14.5 ± 20.5 |

| **IDS assays** | **Substrates** | | |
| --- | --- | --- | --- |
| **Compound** | **DMAPP + IPP** | **GPP + IPP** | **FPP + IPP** |
| Nerol | 0.0 ± 0.0 | *N/A* | *N/A* |
| Geraniol | 0.0 ± 0.0 | *N/A* | *N/A* |
| (*Z*,*E*)-farnesol | 0.0 ± 0.0 | 0.0 ± 0.0 | *N/A* |
| (*E*,*E*)-farnesol | 0.0 ± 0.0 | 0.0 ± 0.0 | *N/A* |
| Geranylgeraniol | 0.0 ± 0.0 | 0.0 ± 0.0 | 0.0 ± 0.0 |

**Table S30. Enzymatic products detected from TPS and IDS assays with recombinant *Papilio bianor* TPS6.** Product abundance is shown in ng and standard deviation (±) is shown for three technical replicates. †, putatively identified via comparisons to Wiley Registry/NIST EI mass spectral library entries.

| **TPS assays** | **Substrates** | | |
| --- | --- | --- | --- |
| **Compound** | **DMAPP + IPP** | **GPP + IPP** | **FPP + IPP** |
| β-myrcene | 0.0 ± 0.0 | 100.0 ± 9.0 | 0.0 ± 0.0 |
| Limonene | 0.0 ± 0.0 | 19.4 ± 3.1 | 0.0 ± 0.0 |
| (*Z*)-β-ocimene | 0.0 ± 0.0 | 10.5 ± 0.9 | 0.0 ± 0.0 |
| (*E*)-β-ocimene | 0.0 ± 0.0 | 9.6 ± 5.3 | 0.0 ± 0.0 |
| Linalool | 0.0 ± 0.0 | 46.8 ± 3.8 | 0.0 ± 0.0 |
| Geraniol | 0.0 ± 0.0 | 1539.0 ± 33.2 | 0.0 ± 0.0 |
| δ-elemene (RI=1353.8) † | 0.0 ± 0.0 | 0.0 ± 0.0 | 2516.6 ± 231.0 |
| Elemene isomer 1(RI=1402.7) † | 0.0 ± 0.0 | 0.0 ± 0.0 | 103.1 ± 9.5 |
| β-elemene | 0.0 ± 0.0 | 0.0 ± 0.0 | 2340.2 ± 215.2 |
| (*E*)-β-caryophyllene | 0.0 ± 0.0 | 0.0 ± 0.0 | 67.7 ± 11.8 |
| γ-elemene (RI=1451.8) † | 0.0 ± 0.0 | 0.0 ± 0.0 | 231.4 ± 29.3 |
| Germacrene D | 0.0 ± 0.0 | 0.0 ± 0.0 | 84.9 ± 2.3 |
| Shyobunol (RI=1537.6) † | 0.0 ± 0.0 | 0.0 ± 0.0 | 2115.3 ± 101.5 |
| Cyclic sesquiterpene 13 (RI=1571.0) | 0.0 ± 0.0 | 0.0 ± 0.0 | 81.2 ± 16.8 |
| Germacrene B | 0.0 ± 0.0 | 0.0 ± 0.0 | 81.1 ± 14.3 |
| Cyclic sesquiterpene 17 (RI=1650.5) | 0.0 ± 0.0 | 0.0 ± 0.0 | 17.3 ± 2.5 |

| **IDS assays** | **Substrates** | | |
| --- | --- | --- | --- |
| **Compound** | **DMAPP + IPP** | **GPP + IPP** | **FPP + IPP** |
| Nerol | 0.0 ± 0.0 | *N/A* | *N/A* |
| Geraniol | 0.0 ± 0.0 | *N/A* | *N/A* |
| (*Z*,*E*)-farnesol | 0.0 ± 0.0 | 0.0 ± 0.0 | *N/A* |
| (*E*,*E*)-farnesol | 0.0 ± 0.0 | 0.0 ± 0.0 | *N/A* |
| Geranylgeraniol | 0.0 ± 0.0 | 0.0 ± 0.0 | 0.0 ± 0.0 |

**Table S31. Enzymatic products detected from TPS and IDS assays with recombinant *Pieris napi* TPS1.** Product abundance is shown in ng and standard deviation (±) is shown for three technical replicates. *, assessed for chirality (see Figure S53).

| **TPS assays** | **Substrates** | | |
| --- | --- | --- | --- |
| **Compound** | **DMAPP + IPP** | **GPP + IPP** | **FPP + IPP** |
| Linalool* | 0.0 ± 0.0 | 5266.8 ± 37.9 | 0.0 ± 0.0 |
| Geraniol | 0.0 ± 0.0 | 17.1 ± 12.2 | 0.0 ± 0.0 |
| Nerolidol* | 0.0 ± 0.0 | 0.0 ± 0.0 | 2970.3 ± 170.6 |
| (*E*,*E*)-farnesol | 0.0 ± 0.0 | 0.0 ± 0.0 | 343.4 ± 35.9 |

| **IDS assays** | **Substrates** | | |
| --- | --- | --- | --- |
| **Compound** | **DMAPP + IPP** | **GPP + IPP** | **FPP + IPP** |
| Nerol | 0.0 ± 0.0 | *N/A* | *N/A* |
| Geraniol | 0.0 ± 0.0 | *N/A* | *N/A* |
| (*Z*,*E*)-farnesol | 0.0 ± 0.0 | 0.0 ± 0.0 | *N/A* |
| (*E*,*E*)-farnesol | 0.0 ± 0.0 | 0.0 ± 0.0 | *N/A* |
| Geranylgeraniol | 0.0 ± 0.0 | 0.0 ± 0.0 | 0.0 ± 0.0 |

**Table S32. Enzymatic products detected from TPS and IDS assays with recombinant *Pieris napi* TPS2.** Product abundance is shown in ng and standard deviation (±) is shown for three technical replicates. [*], assessed for chirality (see Figure S53). [†], putatively identified via comparisons to Wiley Registry/NIST EI mass spectral library entries.

| **TPS assays** | **Substrates** | | |
| --- | --- | --- | --- |
| **Compound** | **DMAPP + IPP** | **GPP + IPP** | **FPP + IPP** |
| (*Z*)-β-ocimene | 0.0 ± 0.0 | 1019.7 ± 44.5 | 0.0 ± 0.0 |
| (*E*)-β-ocimene | 0.0 ± 0.0 | 2716.4 ± 124.7 | 0.0 ± 0.0 |
| Linalool | 0.0 ± 0.0 | 324.6 ± 16.7 | 0.0 ± 0.0 |
| Alloocimene (RI=1132.6) [†] | 0.0 ± 0.0 | 91.4 ± 3.1 | 0.0 ± 0.0 |
| Geraniol | 0.0 ± 0.0 | 54.1 ± 7.9 | 0.0 ± 0.0 |
| (*Z*,*E*)-α-farnesene (RI=1499.4) [†] | 0.0 ± 0.0 | 0.0 ± 0.0 | 490.8 ± 101.7 |
| (*E,E*)-α-farnesene (RI=1514.3) [†] | 0.0 ± 0.0 | 0.0 ± 0.0 | 1891.5 ± 34.1 |
| Nerolidol[*] | 0.0 ± 0.0 | 0.0 ± 0.0 | 144.3 ± 1.0 |
| (*E*,*E*)-farnesol | 0.0 ± 0.0 | 0.0 ± 0.0 | 27.4 ± 7.4 |

| **IDS assays** | **Substrates** | | |
| --- | --- | --- | --- |
| **Compound** | **DMAPP + IPP** | **GPP + IPP** | **FPP + IPP** |
| Nerol | 0.0 ± 0.0 | *N/A* | *N/A* |
| Geraniol | 0.0 ± 0.0 | *N/A* | *N/A* |
| (*Z*,*E*)-farnesol | 0.0 ± 0.0 | 0.0 ± 0.0 | *N/A* |
| (*E*,*E*)-farnesol | 0.0 ± 0.0 | 0.0 ± 0.0 | *N/A* |
| Geranylgeraniol | 0.0 ± 0.0 | 0.0 ± 0.0 | 0.0 ± 0.0 |

**Table S33. Enzymatic products detected from TPS and IDS assays with recombinant *Polyommatus icarus* TPS1.** Product abundance is shown in ng and standard deviation (±) is shown for three technical replicates.

| **TPS assays** | **Substrates** | | |
|---|---|---|---|
| **Compound** | **DMAPP + IPP** | **GPP + IPP** | **FPP + IPP** |
| Linalool | 0.0 ± 0.0 | 95.5 ± 9.5 | 0.0 ± 0.0 |
| Geraniol | 0.0 ± 0.0 | 33.0 ± 5.9 | 0.0 ± 0.0 |
| Cyclic sesquiterpene 3 (RI=1409.9) | 0.0 ± 0.0 | 0.0 ± 0.0 | 85.0 ± 16.7 |
| Cyclic sesquiterpene 4 (RI=1435.0) | 0.0 ± 0.0 | 0.0 ± 0.0 | 54.5 ± 2.2 |
| (*E*)-β-caryophyllene | 0.0 ± 0.0 | 6.7 ± 4.8 | 4673.2 ± 73.2 |
| Cyclic sesquiterpene 6 (RI=1481.9) | 0.0 ± 0.0 | 0.0 ± 0.0 | 5.9 ± 8.4 |
| Germacrene D | 0.0 ± 0.0 | 0.0 ± 0.0 | 662.7 ± 31.4 |
| Cyclic sesquiterpene 11 (RI=1524.2) | 0.0 ± 0.0 | 0.0 ± 0.0 | 93.5 ± 8.4 |
| Cyclic sesquiterpene 13 (RI=1571.0) | 0.0 ± 0.0 | 0.0 ± 0.0 | 10.2 ± 7.2 |
| Cyclic sesquiterpene 18 (RI=1700.1) | 0.0 ± 0.0 | 0.0 ± 0.0 | 67.6 ± 45.8 |
| (*E*,*E*)-farnesol | 0.0 ± 0.0 | 0.0 ± 0.0 | 0.0 ± 0.0 |

| **IDS assays** | **Substrates** | | |
|---|---|---|---|
| **Compound** | **DMAPP + IPP** | **GPP + IPP** | **FPP + IPP** |
| Nerol | 0.0 ± 0.0 | *N/A* | *N/A* |
| Geraniol | 0.0 ± 0.0 | *N/A* | *N/A* |
| (*Z*,*E*)-farnesol | 0.0 ± 0.0 | 0.0 ± 0.0 | *N/A* |
| (*E*,*E*)-farnesol | 0.0 ± 0.0 | 0.0 ± 0.0 | *N/A* |
| Geranylgeraniol | 0.0 ± 0.0 | 0.0 ± 0.0 | 0.0 ± 0.0 |

**Table S34. Enzymatic products detected from TPS and IDS assays with recombinant *Polyommatus icarus* TPS2.** Product abundance is shown in ng and standard deviation (±) is shown for three technical replicates. [†], putatively identified via comparisons to Wiley Registry/NIST EI mass spectral library entries.

| **TPS assays** | **Substrates** | | |
| --- | --- | --- | --- |
| **Compound** | **DMAPP + IPP** | **GPP + IPP** | **FPP + IPP** |
| (*E*)-β-ocimene | 0.0 ± 0.0 | 4606.0 ± 501.5 | 0.0 ± 0.0 |
| Linalool | 0.0 ± 0.0 | 26.1 ± 4.7 | 0.0 ± 0.0 |
| (*E*,*E*)-α-farnesene (RI=1514.3) [†] | 0.0 ± 0.0 | 0.0 ± 0.0 | 1655.7 ± 518.5 |
| Nerolidol | 0.0 ± 0.0 | 0.0 ± 0.0 | 22.6 ± 9.1 |

| **IDS assays** | **Substrates** | | |
| --- | --- | --- | --- |
| **Compound** | **DMAPP + IPP** | **GPP + IPP** | **FPP + IPP** |
| Nerol | 0.0 ± 0.0 | *N/A* | *N/A* |
| Geraniol | 0.0 ± 0.0 | *N/A* | *N/A* |
| (*Z*,*E*)-farnesol | 0.0 ± 0.0 | 0.0 ± 0.0 | *N/A* |
| (*E*,*E*)-farnesol | 0.0 ± 0.0 | 0.0 ± 0.0 | *N/A* |
| Geranylgeraniol | 0.0 ± 0.0 | 0.0 ± 0.0 | 0.0 ± 0.0 |

**Table S35. Enzymatic products detected from TPS and IDS assays with recombinant *Polyommatus icarus* TPS3.** Product abundance is shown in ng and standard deviation (±) is shown for three technical replicates. †, putatively identified via comparisons to Wiley Registry/NIST EI mass spectral library entries.

| **TPS assays** | **Substrates** | | |
| --- | --- | --- | --- |
| **Compound** | **DMAPP + IPP** | **GPP + IPP** | **FPP + IPP** |
| β-myrcene | 0.0 ± 0.0 | 53.5 ± 7.9 | 0.0 ± 0.0 |
| (*E*)-β-ocimene | 0.0 ± 0.0 | 11.3 ± 4.4 | 0.0 ± 0.0 |
| Linalool | 0.0 ± 0.0 | 29.0 ± 10.1 | 0.0 ± 0.0 |
| Geraniol | 0.0 ± 0.0 | 99.4 ± 19.0 | 0.0 ± 0.0 |
| Cyclic sesquiterpene 1 (RI=1366.6) | 0.0 ± 0.0 | 0.0 ± 0.0 | 132.5 ± 24.6 |
| Cyclic sesquiterpene 2 (RI=1396.7) | 0.0 ± 0.0 | 0.0 ± 0.0 | 25.1 ± 9.2 |
| Cyclic sesquiterpene 3 (RI=1409.9) | 0.0 ± 0.0 | 0.0 ± 0.0 | 310.5 ± 32.6 |
| Cyclic sesquiterpene 5 (RI=1454.9) | 0.0 ± 0.0 | 0.0 ± 0.0 | 153.3 ± 17.5 |
| (*E*)-β-farnesene | 0.0 ± 0.0 | 0.0 ± 0.0 | 94.3 ± 16.1 |
| Cyclic sesquiterpene 7 (RI=1489.7) | 0.0 ± 0.0 | 0.0 ± 0.0 | 21.9 ± 8.3 |
| Cyclic sesquiterpene 9 (RI=1498.5) | 0.0 ± 0.0 | 0.0 ± 0.0 | 404.1 ± 63.7 |
| Germacrene D | 0.0 ± 0.0 | 0.0 ± 0.0 | 115.1 ± 8.4 |
| Cyclic sesquiterpene 10 (RI=1521.6) | 0.0 ± 0.0 | 0.0 ± 0.0 | 840.2 ± 250.2 |
| Cyclic sesquiterpene 12 (RI=1541.2) | 0.0 ± 0.0 | 0.0 ± 0.0 | 208.1 ± 35.1 |
| Cyclic sesquiterpene 14 (RI=1604.3) | 0.0 ± 0.0 | 0.0 ± 0.0 | 37.9 ± 12.5 |
| Cyclic sesquiterpene 15 (RI=1631.3) | 0.0 ± 0.0 | 0.0 ± 0.0 | 469.7 ± 10.3 |
| δ-cadinol (RI=1673.5) † | 0.0 ± 0.0 | 0.0 ± 0.0 | 5400.5 ± 915.2 |

| **IDS assays** | **Substrates** | | |
| --- | --- | --- | --- |
| **Compound** | **DMAPP + IPP** | **GPP + IPP** | **FPP + IPP** |
| Nerol | 0.0 ± 0.0 | *N/A* | *N/A* |
| Geraniol | 0.0 ± 0.0 | *N/A* | *N/A* |
| (*Z*,*E*)-farnesol | 0.0 ± 0.0 | 0.0 ± 0.0 | *N/A* |
| (*E*,*E*)-farnesol | 0.0 ± 0.0 | 0.0 ± 0.0 | *N/A* |
| Geranylgeraniol | 0.0 ± 0.0 | 0.0 ± 0.0 | 0.0 ± 0.0 |

**Table S36. Enzymatic products detected from TPS and IDS assays with recombinant *Pyrgus malvae* TPS1.** Product abundance is shown in ng and standard deviation (±) is shown for three technical replicates. *, assessed for chirality (see Figure S53).

| **TPS assays** | **Substrates** | | |
| --- | --- | --- | --- |
| **Compound** | **DMAPP + IPP** | **GPP + IPP** | **FPP + IPP** |
| β-myrcene | 0.0 ± 0.0 | 46.9 ± 1.6 | 0.0 ± 0.0 |
| (*Z*)-β-ocimene | 0.0 ± 0.0 | 10.4 ± 1.7 | 0.0 ± 0.0 |
| Linalool | 0.0 ± 0.0 | 44.7 ± 6.8 | 0.0 ± 0.0 |
| Geraniol | 0.0 ± 0.0 | 18.3 ± 4.2 | 0.0 ± 0.0 |
| (*E*)-β-farnesene | 0.0 ± 0.0 | 0.0 ± 0.0 | 75.6 ± 5.6 |
| Nerolidol* | 0.0 ± 0.0 | 0.0 ± 0.0 | 251.0 ± 16.3 |
| (*E*,*E*)-farnesol | 0.0 ± 0.0 | 0.0 ± 0.0 | 35.4 ± 9.0 |

| **IDS assays** | **Substrates** | | |
| --- | --- | --- | --- |
| **Compound** | **DMAPP + IPP** | **GPP + IPP** | **FPP + IPP** |
| Nerol | 0.0 ± 0.0 | *N/A* | *N/A* |
| Geraniol | 0.0 ± 0.0 | *N/A* | *N/A* |
| (*Z*,*E*)-farnesol | 0.0 ± 0.0 | 0.0 ± 0.0 | *N/A* |
| (*E*,*E*)-farnesol | 0.0 ± 0.0 | 0.0 ± 0.0 | *N/A* |
| Geranylgeraniol | 0.0 ± 0.0 | 0.0 ± 0.0 | 0.0 ± 0.0 |

**Table S37. Enzymatic products detected from TPS and IDS assays with recombinant *Pyrgus malvae* TPS2.** Product abundance is shown in ng and standard deviation (±) is shown for three technical replicates. [*], assessed for chirality (see Figure S53). [†], putatively identified via comparisons to Wiley Registry/NIST EI mass spectral library entries.

| **TPS assays** | **Substrates** | | |
| --- | --- | --- | --- |
| **Compound** | **DMAPP + IPP** | **GPP + IPP** | **FPP + IPP** |
| β-myrcene | 0.0 ± 0.0 | 183.6 ± 18.6 | 0.0 ± 0.0 |
| Limonene | 0.0 ± 0.0 | 25.6 ± 4.9 | 0.0 ± 0.0 |
| (*Z*)-β-ocimene | 0.0 ± 0.0 | 14.3 ± 2.7 | 0.0 ± 0.0 |
| Cyclic monoterpene 4 (RI=1074.6) | 0.0 ± 0.0 | 27.6 ± 3.2 | 0.0 ± 0.0 |
| Linalool[*] | 0.0 ± 0.0 | 451.1 ± 50.8 | 0.0 ± 0.0 |
| Geraniol | 0.0 ± 0.0 | 73.7 ± 1.5 | 0.0 ± 0.0 |
| Farnesene isomer 1 (RI=1386.8)[†] | 0.0 ± 0.0 | 0.0 ± 0.0 | 70.3 ± 1.5 |
| (*E*)-β-farnesene | 0.0 ± 0.0 | 0.0 ± 0.0 | 70.6 ± 10.9 |
| β-bisabolene | 0.0 ± 0.0 | 0.0 ± 0.0 | 104.8 ± 17.4 |
| Bisabolene isomer 1 (RI=1555.7)[†] | 0.0 ± 0.0 | 0.0 ± 0.0 | 510.9 ± 27.3 |
| Nerolidol[*] | 0.0 ± 0.0 | 0.0 ± 0.0 | 343.1 ± 12.4 |
| (*E*,*E*)-farnesol | 0.0 ± 0.0 | 0.0 ± 0.0 | 46.2 ± 1.4 |

| **IDS assays** | **Substrates** | | |
| --- | --- | --- | --- |
| **Compound** | **DMAPP + IPP** | **GPP + IPP** | **FPP + IPP** |
| Nerol | 0.0 ± 0.0 | *N/A* | *N/A* |
| Geraniol | 0.0 ± 0.0 | *N/A* | *N/A* |
| (*Z*,*E*)-farnesol | 0.0 ± 0.0 | 0.0 ± 0.0 | *N/A* |
| (*E*,*E*)-farnesol | 0.0 ± 0.0 | 0.0 ± 0.0 | *N/A* |
| Geranylgeraniol | 0.0 ± 0.0 | 0.0 ± 0.0 | 0.0 ± 0.0 |

**Table S38. Enzymatic products detected from TPS and IDS assays with recombinant *Pyrgus malvae* TPS3.** Product abundance is shown in ng and standard deviation (±) is shown for three technical replicates. *, assessed for chirality (see Figure S53). †, putatively identified via comparisons to Wiley Registry/NIST EI mass spectral library entries.

| **TPS assays** | **Substrates** | | |
| --- | --- | --- | --- |
| **Compound** | **DMAPP + IPP** | **GPP + IPP** | **FPP + IPP** |
| β-myrcene | 0.0 ± 0.0 | 888.9 ± 4.5 | 0.0 ± 0.0 |
| (*Z*)-β-ocimene | 0.0 ± 0.0 | 42.6 ± 5.0 | 0.0 ± 0.0 |
| (*E*)-β-ocimene | 0.0 ± 0.0 | 30.2 ± 4.5 | 0.0 ± 0.0 |
| Linalool* | 0.0 ± 0.0 | 1434.1 ± 32.3 | 0.0 ± 0.0 |
| Geraniol | 0.0 ± 0.0 | 41.0 ± 6.7 | 0.0 ± 0.0 |
| (*E*)-β-farnesene | 0.0 ± 0.0 | 0.0 ± 0.0 | 435.5 ± 83.1 |
| (*Z,E*)-α-farnesene (RI=1499.4) † | 0.0 ± 0.0 | 0.0 ± 0.0 | 10.2 ± 2.0 |
| (*E,E*)-α-farnesene (RI=1514.3) † | 0.0 ± 0.0 | 0.0 ± 0.0 | 15.3 ± 3.1 |
| Nerolidol* | 0.0 ± 0.0 | 0.0 ± 0.0 | 809.0 ± 53.9 |
| (*E,E*)-farnesol | 0.0 ± 0.0 | 0.0 ± 0.0 | 15.9 ± 7.0 |

| **IDS assays** | **Substrates** | | |
| --- | --- | --- | --- |
| **Compound** | **DMAPP + IPP** | **GPP + IPP** | **FPP + IPP** |
| Nerol | 0.0 ± 0.0 | *N/A* | *N/A* |
| Geraniol | 0.0 ± 0.0 | *N/A* | *N/A* |
| (*Z,E*)-farnesol | 0.0 ± 0.0 | 0.0 ± 0.0 | *N/A* |
| (*E,E*)-farnesol | 0.0 ± 0.0 | 0.0 ± 0.0 | *N/A* |
| Geranylgeraniol | 0.0 ± 0.0 | 0.0 ± 0.0 | 0.0 ± 0.0 |

**Table S39. Enzymatic products detected from TPS and IDS assays with recombinant *Pyrgus malvae* TPS4.** Product abundance is shown in ng and standard deviation (±) is shown for three technical replicates. [*], assessed for chirality (see Figure S53). [†], putatively identified via comparisons to Wiley Registry/NIST EI mass spectral library entries.

| **TPS assays** | **Substrates** | | |
| --- | --- | --- | --- |
| **Compound** | **DMAPP + IPP** | **GPP + IPP** | **FPP + IPP** |
| Linalool[*] | 0.0 ± 0.0 | 1945.6 ± 20.1 | 0.0 ± 0.0 |
| Geraniol | 0.0 ± 0.0 | 0.7 ± 0.9 | 0.0 ± 0.0 |
| (*E*)-β-farnesene | 0.0 ± 0.0 | 0.0 ± 0.0 | 7.4 ± 10.5 |
| (*E*,*E*)-α-farnesene (RI=1514.3)[†] | 0.0 ± 0.0 | 0.0 ± 0.0 | 9.4 ± 13.3 |
| Nerolidol[*] | 0.0 ± 0.0 | 0.0 ± 0.0 | 3404.5 ± 76.8 |
| (*E*,*E*)-farnesol | 0.0 ± 0.0 | 0.0 ± 0.0 | 0.0 ± 0.0 |

| **IDS assays** | **Substrates** | | |
| --- | --- | --- | --- |
| **Compound** | **DMAPP + IPP** | **GPP + IPP** | **FPP + IPP** |
| Nerol | 0.0 ± 0.0 | *N/A* | *N/A* |
| Geraniol | 0.0 ± 0.0 | *N/A* | *N/A* |
| (*Z*,*E*)-farnesol | 0.0 ± 0.0 | 0.0 ± 0.0 | *N/A* |
| (*E*,*E*)-farnesol | 0.0 ± 0.0 | 0.0 ± 0.0 | *N/A* |
| Geranylgeraniol | 0.0 ± 0.0 | 0.0 ± 0.0 | 0.0 ± 0.0 |

**Table S40. Enzymatic products detected from TPS and IDS assays with recombinant *Sericinus montela* TPS1.** Product abundance is shown in ng and standard deviation (±) is shown for three technical replicates. †, putatively identified via comparisons to Wiley Registry/NIST EI mass spectral library entries.

| **TPS assays** | **Substrates** | | |
| --- | --- | --- | --- |
| **Compound** | **DMAPP + IPP** | **GPP + IPP** | **FPP + IPP** |
| β-myrcene | 307.3 ± 15.9 | 0.0 ± 0.0 | 0.0 ± 0.0 |
| Limonene | 77.3 ± 11.7 | 0.0 ± 0.0 | 0.0 ± 0.0 |
| α-terpineol | 37.9 ± 6.2 | 0.0 ± 0.0 | 0.0 ± 0.0 |
| Geraniol | 0.0 ± 0.0 | 71.7 ± 10.5 | 0.0 ± 0.0 |
| (*E*)-β-farnesene | 0.0 ± 0.0 | 97.4 ± 13.3 | 0.0 ± 0.0 |
| (*Z,E*)-α-farnesene (RI=1499.4) † | 0.0 ± 0.0 | 6.3 ± 1.5 | 273.4 ± 17.8 |
| (*Z,E*)-farnesol | 0.0 ± 0.0 | 161.0 ± 0.0 | 0.0 ± 0.0 |
| (*E,E*)-farnesol | 0.0 ± 0.0 | 0.0 ± 0.0 | 198.1 ± 29.6 |

| **IDS assays** | **Substrates** | | |
| --- | --- | --- | --- |
| **Compound** | **DMAPP + IPP** | **GPP + IPP** | **FPP + IPP** |
| Nerol | 858.1 ± 15.5 | *N/A* | *N/A* |
| Geraniol | 0.0 ± 0.0 | *N/A* | *N/A* |
| (*Z,E*)-farnesol | 0.0 ± 0.0 | 1130.3 ± 228.2 | *N/A* |
| (*E,E*)-farnesol | 0.0 ± 0.0 | 41.2 ± 13.5 | *N/A* |
| Geranylgeraniol | 0.0 ± 0.0 | 0.0 ± 0.0 | 0.0 ± 0.0 |

**Table S41. Enzymatic products detected from TPS and IDS assays with recombinant *Sericinus montela* TPS2.** Product abundance is shown in ng and standard deviation (±) is shown for three technical replicates. *, assessed for chirality (see Figure S53). †, putatively identified via comparisons to Wiley Registry/NIST EI mass spectral library entries.

| **TPS assays** | **Substrates** | | |
|---|---|---|---|
| **Compound** | **DMAPP + IPP** | **GPP + IPP** | **FPP + IPP** |
| β-myrcene | 0.0 ± 0.0 | 316.2 ± 24.3 | 0.0 ± 0.0 |
| Limonene | 0.0 ± 0.0 | 24.8 ± 6.6 | 0.0 ± 0.0 |
| (*Z*)-β-ocimene | 0.0 ± 0.0 | 577.0 ± 62.5 | 0.0 ± 0.0 |
| (*E*)-β-ocimene | 0.0 ± 0.0 | 63.5 ± 8.8 | 0.0 ± 0.0 |
| Cyclic monoterpene 4 (RI=1074.6) | 0.0 ± 0.0 | 14.3 ± 1.9 | 0.0 ± 0.0 |
| Linalool* | 0.0 ± 0.0 | 2729.6 ± 283.5 | 0.0 ± 0.0 |
| α-terpineol | 0.0 ± 0.0 | 67.8 ± 6.0 | 0.0 ± 0.0 |
| Geraniol | 0.0 ± 0.0 | 20.3 ± 14.5 | 0.0 ± 0.0 |
| (*E*)-β-farnesene | 0.0 ± 0.0 | 0.0 ± 0.0 | 176.1 ± 25.2 |
| (*Z*,*E*)-α-farnesene (RI=1499.4) † | 0.0 ± 0.0 | 0.0 ± 0.0 | 617.4 ± 111.6 |
| (*E*,*E*)-α-farnesene (RI=1514.3) † | 0.0 ± 0.0 | 0.0 ± 0.0 | 28.3 ± 7.2 |
| Nerolidol* | 0.0 ± 0.0 | 0.0 ± 0.0 | 1633.1 ± 257.8 |
| (*E*,*E*)-farnesol | 0.0 ± 0.0 | 0.0 ± 0.0 | 39.7 ± 4.5 |

| **IDS assays** | **Substrates** | | |
|---|---|---|---|
| **Compound** | **DMAPP + IPP** | **GPP + IPP** | **FPP + IPP** |
| Nerol | 0.0 ± 0.0 | *N/A* | *N/A* |
| Geraniol | 0.0 ± 0.0 | *N/A* | *N/A* |
| (*Z*,*E*)-farnesol | 0.0 ± 0.0 | 0.0 ± 0.0 | *N/A* |
| (*E*,*E*)-farnesol | 0.0 ± 0.0 | 0.0 ± 0.0 | *N/A* |
| Geranylgeraniol | 0.0 ± 0.0 | 0.0 ± 0.0 | 0.0 ± 0.0 |

**Table S42. Enzymatic products detected from TPS and IDS assays with recombinant *Sericinus montela* TPS3.** Product abundance is shown in ng and standard deviation (±) is shown for three technical replicates.

| **TPS assays** | **Substrates** | | |
| --- | --- | --- | --- |
| **Compound** | **DMAPP + IPP** | **GPP + IPP** | **FPP + IPP** |
| Geraniol | 48.1 ± 10.1 | 221.2 ± 23.9 | 0.0 ± 0.0 |
| (*E*,*E*)-farnesol | 0.0 ± 0.0 | 25.6 ± 7.1 | 848.6 ± 86.2 |

| **IDS assays** | **Substrates** | | |
| --- | --- | --- | --- |
| **Compound** | **DMAPP + IPP** | **GPP + IPP** | **FPP + IPP** |
| Nerol | 0.0 ± 0.0 | *N/A* | *N/A* |
| Geraniol | 755.9 ± 69.7 | *N/A* | *N/A* |
| (*Z*,*E*)-farnesol | 0.0 ± 0.0 | 0.0 ± 0.0 | *N/A* |
| (*E*,*E*)-farnesol | 0.0 ± 0.0 | 0.0 ± 0.0 | *N/A* |
| Geranylgeraniol | 0.0 ± 0.0 | 0.0 ± 0.0 | 0.0 ± 0.0 |

**Table S43. Enzymatic products detected from TPS and IDS assays with recombinant *Thymelicus sylvestris* TPS1.** Product abundance is shown in ng and standard deviation (±) is shown for three technical replicates.

| **TPS assays** | **Substrates** | | |
| --- | --- | --- | --- |
| **Compound** | **DMAPP + IPP** | **GPP + IPP** | **FPP + IPP** |
| Linalool | 0.0 ± 0.0 | 53.5 ± 7.0 | 0.0 ± 0.0 |
| (*E*,*E*)-farnesol | 0.0 ± 0.0 | 0.0 ± 0.0 | 52.0 ± 8.4 |

| **IDS assays** | **Substrates** | | |
| --- | --- | --- | --- |
| **Compound** | **DMAPP + IPP** | **GPP + IPP** | **FPP + IPP** |
| Nerol | 0.0 ± 0.0 | *N/A* | *N/A* |
| Geraniol | 0.0 ± 0.0 | *N/A* | *N/A* |
| (*Z*,*E*)-farnesol | 0.0 ± 0.0 | 0.0 ± 0.0 | *N/A* |
| (*E*,*E*)-farnesol | 0.0 ± 0.0 | 0.0 ± 0.0 | *N/A* |
| Geranylgeraniol | 0.0 ± 0.0 | 0.0 ± 0.0 | 0.0 ± 0.0 |

**Table S44. Enzymatic products detected from TPS and IDS assays with recombinant *Thymelicus sylvestris* TPS2.** Product abundance is shown in ng and standard deviation (±) is shown for three technical replicates. †, putatively identified via comparisons to Wiley Registry/NIST EI mass spectral library entries.

| **TPS assays** | **Substrates** | | |
| --- | --- | --- | --- |
| **Compound** | **DMAPP + IPP** | **GPP + IPP** | **FPP + IPP** |
| Cyclic monoterpene 1 (RI=940.4) | 0.0 ± 0.0 | 33.0 ± 11.5 | 0.0 ± 0.0 |
| β-myrcene | 0.0 ± 0.0 | 330.8 ± 29.2 | 0.0 ± 0.0 |
| Limonene | 0.0 ± 0.0 | 2537.7 ± 494.2 | 0.0 ± 0.0 |
| Cyclic monoterpene 5 (RI=1095.5) | 0.0 ± 0.0 | 31.9 ± 4.5 | 0.0 ± 0.0 |
| α-terpineol | 0.0 ± 0.0 | 40.7 ± 8.2 | 0.0 ± 0.0 |
| Geraniol | 0.0 ± 0.0 | 59.9 ± 22.5 | 0.0 ± 0.0 |
| (*E*)-β-farnesene | 0.0 ± 0.0 | 0.0 ± 0.0 | 32.0 ± 15.5 |
| (*Z*,*E*)-α-farnesene (RI=1499.4) † | 0.0 ± 0.0 | 0.0 ± 0.0 | 15.2 ± 5.6 |
| (*E*,*E*)-α-farnesene (RI=1514.3) † | 0.0 ± 0.0 | 0.0 ± 0.0 | 14.2 ± 5.5 |

| **IDS assays** | **Substrates** | | |
| --- | --- | --- | --- |
| **Compound** | **DMAPP + IPP** | **GPP + IPP** | **FPP + IPP** |
| Nerol | 0.0 ± 0.0 | *N/A* | *N/A* |
| Geraniol | 0.0 ± 0.0 | *N/A* | *N/A* |
| (*Z*,*E*)-farnesol | 0.0 ± 0.0 | 0.0 ± 0.0 | *N/A* |
| (*E*,*E*)-farnesol | 0.0 ± 0.0 | 0.0 ± 0.0 | *N/A* |
| Geranylgeraniol | 0.0 ± 0.0 | 0.0 ± 0.0 | 0.0 ± 0.0 |

**Table S45. Enzymatic products detected from TPS and IDS assays with recombinant *Thymelicus sylvestris* TPS3.** Product abundance is shown in ng and standard deviation (±) is shown for three technical replicates. [*], assessed for chirality (see Figure S53). [†], putatively identified via comparisons to Wiley Registry/NIST EI mass spectral library entries.

| **TPS assays** | **Substrates** | | |
| --- | --- | --- | --- |
| **Compound** | **DMAPP + IPP** | **GPP + IPP** | **FPP + IPP** |
| (*E*)-β-ocimene | 0.0 ± 0.0 | 19.3 ± 5.2 | 0.0 ± 0.0 |
| Linalool[*] | 0.0 ± 0.0 | 3197.6 ± 301.8 | 0.0 ± 0.0 |
| Geraniol | 0.0 ± 0.0 | 56.1 ± 21.5 | 0.0 ± 0.0 |
| (*E*)-β-farnesene | 0.0 ± 0.0 | 0.0 ± 0.0 | 6.3 ± 8.9 |
| (*Z*,*E*)-α-farnesene (RI=1499.4)[†] | 0.0 ± 0.0 | 0.0 ± 0.0 | 48.7 ± 4.7 |
| (*E*,*E*)-α-farnesene (RI=1514.3)[†] | 0.0 ± 0.0 | 0.0 ± 0.0 | 24.0 ± 2.7 |
| Nerolidol[*] | 0.0 ± 0.0 | 0.0 ± 0.0 | 3765.4 ± 291.8 |
| (*E*,*E*)-farnesol | 0.0 ± 0.0 | 0.0 ± 0.0 | 118.8 ± 23.1 |

| **IDS assays** | **Substrates** | | |
| --- | --- | --- | --- |
| **Compound** | **DMAPP + IPP** | **GPP + IPP** | **FPP + IPP** |
| Nerol | 0.0 ± 0.0 | *N/A* | *N/A* |
| Geraniol | 0.0 ± 0.0 | *N/A* | *N/A* |
| (*Z*,*E*)-farnesol | 0.0 ± 0.0 | 0.0 ± 0.0 | *N/A* |
| (*E*,*E*)-farnesol | 0.0 ± 0.0 | 0.0 ± 0.0 | *N/A* |
| Geranylgeraniol | 0.0 ± 0.0 | 0.0 ± 0.0 | 0.0 ± 0.0 |

**Table S46. Enzymatic products detected from control treatment assays with empty vector pET19b.** Product abundance is shown in ng and standard deviation (±) is shown for three technical replicates.

| **TPS assays** | **Substrates** | | |
| --- | --- | --- | --- |
| **Compound** | **DMAPP + IPP** | **GPP + IPP** | **FPP + IPP** |
| - | - | - | - |

| **IDS assays** | **Substrates** | | |
| --- | --- | --- | --- |
| **Compound** | **DMAPP + IPP** | **GPP + IPP** | **FPP + IPP** |
| Nerol | 0.0 ± 0.0 | *N/A* | *N/A* |
| Geraniol | 0.0 ± 0.0 | *N/A* | *N/A* |
| (*Z*,*E*)-farnesol | 0.0 ± 0.0 | 0.0 ± 0.0 | *N/A* |
| (*E*,*E*)-farnesol | 0.0 ± 0.0 | 0.0 ± 0.0 | *N/A* |
| Geranylgeraniol | 0.0 ± 0.0 | 0.0 ± 0.0 | 0.0 ± 0.0 |

**Table S47. Enzymatic products detected from control treatment assays with empty vector pDEST-HisMBP.** Product abundance is shown in ng and standard deviation (±) is shown for three technical replicates.

| **TPS assays** | **Substrates** | | |
| --- | --- | --- | --- |
| **Compound** | **DMAPP + IPP** | **GPP + IPP** | **FPP + IPP** |
| - | - | - | - |

| **IDS assays** | **Substrates** | | |
| --- | --- | --- | --- |
| **Compound** | **DMAPP + IPP** | **GPP + IPP** | **FPP + IPP** |
| Nerol | 0.0 ± 0.0 | *N/A* | *N/A* |
| Geraniol | 0.0 ± 0.0 | *N/A* | *N/A* |
| (*Z*,*E*)-farnesol | 0.0 ± 0.0 | 0.0 ± 0.0 | *N/A* |
| (*E*,*E*)-farnesol | 0.0 ± 0.0 | 0.0 ± 0.0 | *N/A* |
| Geranylgeraniol | 0.0 ± 0.0 | 0.0 ± 0.0 | 0.0 ± 0.0 |

**Table S48. Instances of agreement between observed *in vitro* enzyme products with the reported chemical phenotypes of species in which the enzymes occur.**

| Species | Reported terpene | Life stage | Sex | Source | Function | Citation |
|---|---|---|---|---|---|---|
| *Heliconius melpomene* | β-myrcene (HmTPS1) | Adult | Male | Abdominal gland | | 19, 20, 22 |
| | (*E*)-β-ocimene (HmelOS) | Adult | Male | Abdominal gland | Anti-aphrodisiac | 23 |
| | *(E,E*)-α-farnesene (HmelOS) | Adult | Male | Abdominal gland | | 20 |
| *Leptidea sinapis* | (*E*)-β-ocimene (LsTPS1, LsTPS5) | Adult | Female | Unknown | | 41 |
| | (*Z*)-β-ocimene (LsTPS2) | Adult | Female | | | 41 |
| *Papilio bianor* | β-myrcene (PbTPS1, PbTPS4, PbTPS5, PbTPS6) | Larvae | | Osmeterium | Defense | 32 |
| | Limonene (PbTPS3, PbTPS4, PbTPS6) | Larvae | | Osmeterium | Defense | 32 |
| | (*Z*)-β-ocimene (PbTPS1, PbTPS2, PbTPS5, PbTPS6) | Larvae | | Osmeterium | Defense | 32 |
| | (*E*)-β-ocimene (PbTPS1, PbTPS5, PbTPS6) | Larvae | | Osmeterium | Defense | 32 |
| | β-caryophyllene (PbTPS6) | Larvae | | Osmeterium | Defense | 32 |
| | (*E,E*)-α-farnesene (PbTPS1, PbTPS5) | Larvae | | Osmeterium | Defense | 32 |
| | Germacrene B (PbTPS6) | Larvae | | Osmeterium | Defense | 32 |
| *Pieris napi* | Linalool (PnTPS1, PnTPS2) | Adult | Male | Androconia | | 45 |
| *Pyrgus malvae* | Linalool (PmTPS1, PmTPS2, PmTPS3, PmTPS4) | Adult | Male | Androconia | | 1 |
| | (*E*)-β-farnesene (PmTPS1, PmTPS2, PmTPS3, PmTPS4) | Adult | Male | Tibial tufts | | 1 |
| | (*Z,E*)-α-farnesene (PmTPS3) | Adult | Male | Tibial tufts | | 1 |
| | (*E,E*)-α-farnesene (PmTPS3, PmTPS4) | Adult | Male | Tibial tufts | | 1 |
| | β-bisabolene (PmTPS2) | Adult | Male | Tibial tufts | | 1 |
| | Nerolidol (PmTPS1, PmTPS2, PmTPS3, PmTPS4) | Adult | Male | Tibial tufts | | 1 |
| | Farnesol (PmTPS1, PmTPS2, PmTPS3) | Adult | Male | Tibial tufts | | 1 |
| *Sericinius montela* | β-myrcene (SmTPS1, SmTPS2) | Larvae | | Osmeterium | Defense | 28 |
| | Limonene (SmTPS1, SmTPS2) | Larvae | | Osmeterium | Defense | 28 |

**Table S49. Information on expression constructs used in this study.** Protein accessions refer to those used in our annotation dataset. N-terminal protein fusions for recombinant proteins are abbreviated as follows: 6xHis, 6x polyhistidine-tag; 10xHis, 10x polyhistidine tag; MBP, maltose-binding protein; TEVrec, Tobacco Etch Virus protease recognition sequence. The column “Active” indicates whether recombinant proteins exhibited detectable TPS or IDS activity under assay conditions.

| Species | Protein name | Protein accession | Plasmid backbone | N-terminal fusion(s) | Active |
| --- | --- | --- | --- | --- | --- |
| *Danaus chrysippus* | DcTPS1 | CAG9559894.1 | pET19b | 10xHis | Yes |
| *Danaus chrysippus* | DcTPS2 | CAG9559896.1 | pET19b | 10xHis | Yes |
| *Danaus chrysippus* | DcTPS3 | CAG9559897.1 | pET19b | 10xHis | Yes |
| *Danaus chrysippus* | DcTPS4 | CAG9559898.1 | pET19b | 10xHis | Yes |
| *Danaus chrysippus* | DcTPS5 | Dchyrs_CAKASE010000044.1_000387.1 | pET19b | 10xHis | Yes |
| *Danaus chrysippus* | DcTPS6 | Dchyrs_CAKASE010000050.1_000761.1 | pET19b | 10xHis | Yes |
| *Danaus chrysippus* | DcTPS-like | Dchyrs_CAKASE010000045.1_000680.1 | pET19b | 10xHis | No |
| *Iphiclides podalirius* | IpTPS1 | CAH2042181.1 | pDEST-HisMBP | 6xHis, MBP, TEVrec | Yes |
| *Iphiclides podalirius* | IpTPS2 | CAH2042339.1 | pDEST-HisMBP | 6xHis, MBP, TEVrec | Yes |
| *Iphiclides podalirius* | IpTPS3 | CAH2042347.1 | pDEST-HisMBP | 6xHis, MBP, TEVrec | Yes |
| *Iphiclides podalirius* | IpTPS4 | CAH2042349.1 | pDEST-HisMBP | 6xHis, MBP, TEVrec | Yes |
| *Iphiclides podalirius* | IpTPS5 | Iph_pod_OW152826.1_000095.1 | pDEST-HisMBP | 6xHis, MBP, TEVrec | Yes |
| *Iphiclides podalirius* | IpTPS6 | Iph_pod_OW152826.1_000098.1 | pDEST-HisMBP | 6xHis, MBP, TEVrec | Yes |
| *Iphiclides podalirius* | IpTPS7 | Iph_pod_OW152826.1_000481.1 | pDEST-HisMBP | 6xHis, MBP, TEVrec | Yes |
| *Heliconius melpomene* | HmOS | HmelOS | pET19b | 10xHis | Yes |
| *Heliconius melpomene* | HmTPS1 | HMEL037105 | pET19b | 10xHis | Yes |
| *Heliconius melpomene* | HmTPS-like | HMEL037107 | pET19b | 10xHis | No |
| *Leptidea sinapis* | LsTPS1 | XP_050664112.1 | pET19b | 10xHis | Yes |
| *Leptidea sinapis* | LsTPS2 | XP_050664115.1 | pET19b | 10xHis | Yes |
| *Leptidea sinapis* | LsTPS3 | XP_050664802.1 | pET19b | 10xHis | Yes |
| *Leptidea sinapis* | LsTPS4 | XP_050669645.1 | pET19b | 10xHis | Yes |
| *Leptidea sinapis* | LsTPS5 | XP_050685546.1 | pET19b | 10xHis | Yes |
| *Leptidea sinapis* | LsTPS-like | XP_050669640.1 | pET19b | 10xHis | No |
| *Papilio bianor* | PbTPS1 | Pb_08994b | pDEST-HisMBP | 6xHis, MBP, TEVrec | Yes |

| | | | | | |
|---|---|---|---|---|---|
| *Papilio bianor* | PbTPS2 | Pb_09073 | pDEST-HisMBP | 6xHis, MBP, TEVrec | Yes |
| *Papilio bianor* | PbTPS3 | Pb_09079c | pDEST-HisMBP | 6xHis, MBP, TEVrec | Yes |
| *Papilio bianor* | PbTPS4 | Pb_09079d | pDEST-HisMBP | 6xHis, MBP, TEVrec | Yes |
| *Papilio bianor* | PbTPS5 | Pb_09080b | pDEST-HisMBP | 6xHis, MBP, TEVrec | Yes |
| *Papilio bianor* | PbTPS6 | Pb_09081 | pDEST-HisMBP | 6xHis, MBP, TEVrec | Yes |
| *Pyrgus malvae* | PmTPS1 | Py_ma_4.1_1 | pET19b | 10xHis | Yes |
| *Pyrgus malvae* | PmTPS2 | ENSPMVP00005003736.1 | pET19b | 10xHis | Yes |
| *Pyrgus malvae* | PmTPS3 | ENSPMVP00005003895.1 | pET19b | 10xHis | Yes |
| *Pyrgus malvae* | PmTPS4 | ENSPMVP00005005485.1 | pET19b | 10xHis | Yes |
| *Pieris napi* | PnTPS1 | XP_047526114.1 | pET19b | 10xHis | Yes |
| *Pieris napi* | PnTPS2 | XP_047506576.1 | pET19b | 10xHis | Yes |
| *Sericinus montela* | SmTPS1 | JAGSMR010000049.1_000062.1 | pDEST-HisMBP | 6xHis, MBP, TEVrec | Yes |
| *Sericinus montela* | SmTPS2 | JAGSMR010000049.1_000075.1 | pDEST-HisMBP | 6xHis, MBP, TEVrec | Yes |
| *Sericinus montela* | SmTPS3 | JAGSMR010000049.1_000077.1 | pDEST-HisMBP | 6xHis, MBP, TEVrec | Yes |
| *Thymelicus sylvestris* | TsTPS1 | ENSTEVP00005005247.1 | pET19b | 10xHis | Yes |
| *Thymelicus sylvestris* | TsTPS2 | ENSTEVP00005013275.1 | pET19b | 10xHis | Yes |
| *Thymelicus sylvestris* | TsTPS3 | ENSTEVP00005018207.1 | pET19b | 10xHis | Yes |
| *Thymelicus sylvestris* | TsTPS-like | ThysylOU426894.1000586.1 | pET19b | 10xHis | No |
| *Polyommatus icarus* | PiTPS1 | ENSIPOP00000016546.1 | pET19b | 10xHis | Yes |
| *Polyommatus icarus* | PiTPS2 | ENSIPOP00000018028.1 | pET19b | 10xHis | Yes |
| *Polyommatus icarus* | PiTPS3 | ENSIPOP00000018711.1 | pET19b | 10xHis | Yes |
| *Polyommatus icarus* | PiTPS-like1 | Pol_ica_OW569325.1_000641.1 | pET19b | 10xHis | No |
| *Polyommatus icarus* | PiTPS-like2 | Pol_ica_OW569325.1_000656.1 | pET19b | 10xHis | No |
| *Polyommatus icarus* | PiTPS-like3 | Pol_ica_OW569325.1_000197.1 | pET19b | 10xHis | No |

**Table S50. Enzymatic products detected from TPS and IDS assays with ASR F1.** Product abundance is shown in ng and standard deviation (±) is shown for three technical replicates.

| **TPS assays** | **Substrates** | | |
| --- | --- | --- | --- |
| **Compound** | **DMAPP + IPP** | **GPP + IPP** | **FPP + IPP** |
| Linalool | 0.0 ± 0.0 | 8.0 ± 0.9 | 0.0 ± 0.0 |
| α-terpineol | 19.8 ± 4.6 | 3.5 ± 1.2 | 0.0 ± 0.0 |
| Geraniol | 312.4 ± 26.4 | 720.2 ± 20.3 | 0.0 ± 0.0 |
| (*E*,*E*)-farnesol | 16.9 ± 5.4 | 175.2 ± 18.7 | 212.7 ± 35.6 |

| **IDS assays** | **Substrates** | | |
| --- | --- | --- | --- |
| **Compound** | **DMAPP + IPP** | **GPP + IPP** | **FPP + IPP** |
| Nerol | 0.0 ± 0.0 | *N/A* | *N/A* |
| Geraniol | 305.6 ± 37.8 | *N/A* | *N/A* |
| (*Z*,*E*)-farnesol | 0.0 ± 0.0 | 0.0 ± 0.0 | *N/A* |
| (*E*,*E*)-farnesol | 19.4 ± 3.6 | 329.5 ± 30.9 | *N/A* |
| Geranylgeraniol | 0.0 ± 0.0 | 0.0 ± 0.0 | 0.4 ± 0.1 |

**Table S51. Enzymatic products detected from TPS and IDS assays with ASR G1.** Product abundance is shown in ng and standard deviation (±) is shown for three technical replicates.

| **TPS assays** | **Substrates** | | |
| --- | --- | --- | --- |
| **Compound** | **DMAPP + IPP** | **GPP + IPP** | **FPP + IPP** |
| Linalool | 0.0 ± 0.0 | 16.4 ± 5.2 | 0.0 ± 0.0 |
| Geraniol | 0.0 ± 0.0 | 10.5 ± 1.4 | 0.0 ± 0.0 |
| Nerolidol | 0.0 ± 0.0 | 0.0 ± 0.0 | 18.4 ± 3.2 |
| (*E*,*E*)-farnesol | 0.0 ± 0.0 | 0.0 ± 0.0 | 4.8 ± 3.6 |

| **IDS assays** | **Substrates** | | |
| --- | --- | --- | --- |
| **Compound** | **DMAPP + IPP** | **GPP + IPP** | **FPP + IPP** |
| Nerol | 0.0 ± 0.0 | *N/A* | *N/A* |
| Geraniol | 0.0 ± 0.0 | *N/A* | *N/A* |
| (*Z*,*E*)-farnesol | 0.0 ± 0.0 | 0.0 ± 0.0 | *N/A* |
| (*E*,*E*)-farnesol | 0.0 ± 0.0 | 0.0 ± 0.0 | *N/A* |
| Geranylgeraniol | 0.0 ± 0.0 | 0.0 ± 0.0 | 43.9 ± 11.1 |

**Table S52. Enzymatic products detected from TPS and IDS assays with ASR F2.** Product abundance is shown in ng and standard deviation (±) is shown for three technical replicates.

| **TPS assays** | **Substrates** | | |
| --- | --- | --- | --- |
| **Compound** | **DMAPP + IPP** | **GPP + IPP** | **FPP + IPP** |
| β-myrcene | 0.0 ± 0.0 | 19.4 ± 3.4 | 0.0 ± 0.0 |
| *(Z)*-β-ocimene | 0.0 ± 0.0 | 2.9 ± 0.7 | 0.0 ± 0.0 |
| *(E)*-β-ocimene | 0.0 ± 0.0 | 3.1 ± 0.4 | 0.0 ± 0.0 |
| Linalool | 0.0 ± 0.0 | 54.5 ± 2.1 | 0.0 ± 0.0 |
| α-terpineol | 0.0 ± 0.0 | 2.7 ± 0.3 | 0.0 ± 0.0 |
| Geraniol | 0.0 ± 0.0 | 80.9 ± 3.2 | 0.0 ± 0.0 |
| *(E)*-β-farnesene | 0.0 ± 0.0 | 0.0 ± 0.0 | 4.8 ± 2.1 |
| Nerolidol | 0.0 ± 0.0 | 0.0 ± 0.0 | 105.8 ± 1.6 |
| *(E,E)*-farnesol | 0.0 ± 0.0 | 0.0 ± 0.0 | 253.2 ± 17.0 |

| **IDS assays** | **Substrates** | | |
| --- | --- | --- | --- |
| **Compound** | **DMAPP + IPP** | **GPP + IPP** | **FPP + IPP** |
| Nerol | 0.0 ± 0.0 | *N/A* | *N/A* |
| Geraniol | 0.0 ± 0.0 | *N/A* | *N/A* |
| *(Z,E)*-farnesol | 0.0 ± 0.0 | 0.0 ± 0.0 | *N/A* |
| *(E,E)*-farnesol | 0.0 ± 0.0 | 0.0 ± 0.0 | *N/A* |
| Geranylgeraniol | 0.0 ± 0.0 | 0.0 ± 0.0 | 0.0 ± 0.0 |

**Table S53. Enzymatic products detected from TPS and IDS assays with ASR G2.** Product abundance is shown in ng and standard deviation (±) is shown for three technical replicates. †, putatively identified via comparisons to Wiley Registry/NIST EI mass spectral library entries.

| **TPS assays** | **Substrates** | | |
| --- | --- | --- | --- |
| **Compound** | **DMAPP + IPP** | **GPP + IPP** | **FPP + IPP** |
| *(E)*-β-ocimene | 0.0 ± 0.0 | 16.8 ± 3.4 | 0.0 ± 0.0 |
| Linalool | 0.0 ± 0.0 | 27.2 ± 0.8 | 0.0 ± 0.0 |
| Geraniol | 0.0 ± 0.0 | 53.5 ± 11.2 | 0.0 ± 0.0 |
| (*E*,*E*)-α-farnesene (RI=1514.3) † | 0.0 ± 0.0 | 0.0 ± 0.0 | 11.2 ± 8.5 |
| Nerolidol | 0.0 ± 0.0 | 0.0 ± 0.0 | 35.8 ± 4.6 |
| (*E*,*E*)-farnesol | 0.0 ± 0.0 | 0.0 ± 0.0 | 132.7 ± 25.6 |

| **IDS assays** | **Substrates** | | |
| --- | --- | --- | --- |
| **Compound** | **DMAPP + IPP** | **GPP + IPP** | **FPP + IPP** |
| Nerol | 0.0 ± 0.0 | *N/A* | *N/A* |
| Geraniol | 0.0 ± 0.0 | *N/A* | *N/A* |
| (*Z*,*E*)-farnesol | 0.0 ± 0.0 | 0.0 ± 0.0 | *N/A* |
| (*E*,*E*)-farnesol | 0.0 ± 0.0 | 0.0 ± 0.0 | *N/A* |
| Geranylgeraniol | 0.0 ± 0.0 | 0.0 ± 0.0 | 1.0 ± 0.4 |

**Table S54. Enzymatic products detected from TPS and IDS assays with ASR F1 mutant R81Q.** Product abundance is shown in ng and standard deviation (±) is shown for three technical replicates. †, putatively identified via comparisons to Wiley Registry/NIST EI mass spectral library entries.

| **TPS assays** | **Substrates** | | |
| --- | --- | --- | --- |
| **Compound** | **DMAPP + IPP** | **GPP + IPP** | **FPP + IPP** |
| β-myrcene | 0.0 ± 0.0 | 26.1 ± 0.5 | 0.0 ± 0.0 |
| Limonene | 0.0 ± 0.0 | 4.9 ± 0.9 | 0.0 ± 0.0 |
| (*Z*)-β-ocimene | 0.0 ± 0.0 | 20.0 ± 0.8 | 0.0 ± 0.0 |
| (*E*)-β-ocimene | 0.0 ± 0.0 | 6.9 ± 0.2 | 0.0 ± 0.0 |
| Linalool | 0.0 ± 0.0 | 126.2 ± 2.6 | 0.0 ± 0.0 |
| α-terpineol | 0.0 ± 0.0 | 9.4 ± 0.2 | 0.0 ± 0.0 |
| Geraniol | 0.0 ± 0.0 | 326.6 ± 25.7 | 0.0 ± 0.0 |
| β-elemene | 0.0 ± 0.0 | 0.0 ± 0.0 | 4.6 ± 1.2 |
| (*E*)-β-farnesene | 0.0 ± 0.0 | 0.0 ± 0.0 | 5.1 ± 1.2 |
| (*E,E*)-α- farnesene (RI=1514.3) † | 0.0 ± 0.0 | 0.0 ± 0. | 1.0 ± 0.4 |
| Nerolidol | 0.0 ± 0.0 | 0.0 ± 0.0 | 24.7 ± 5.0 |
| (*E*,*E*)-farnesol | 0.0 ± 0.0 | 0.0 ± 0.0 | 656.0 ± 96.3 |

| **IDS assays** | **Substrates** | | |
| --- | --- | --- | --- |
| **Compound** | **DMAPP + IPP** | **GPP + IPP** | **FPP + IPP** |
| Nerol | 0.0 ± 0.0 | *N/A* | *N/A* |
| Geraniol | 0.0 ± 0.0 | *N/A* | *N/A* |
| (*Z*,*E*)-farnesol | 0.0 ± 0.0 | 0.0 ± 0.0 | *N/A* |
| (*E*,*E*)-farnesol | 0.0 ± 0.0 | 0.0 ± 0.0 | *N/A* |
| Geranylgeraniol | 0.0 ± 0.0 | 0.0 ± 0.0 | 0.0 ± 0.0 |

**Table S55. Enzymatic products detected from TPS and IDS assays with ASR F1 mutant R134C.** Product abundance is shown in ng and standard deviation (±) is shown for three technical replicates. †, putatively identified via comparisons to Wiley Registry/NIST EI mass spectral library entries.

| **TPS assays** | **Substrates** | | |
| --- | --- | --- | --- |
| **Compound** | **DMAPP + IPP** | **GPP + IPP** | **FPP + IPP** |
| β-myrcene | 0.0 ± 0.0 | 5.3 ± 0.3 | 0.0 ± 0.0 |
| Limonene | 0.0 ± 0.0 | 5.8 ± 0.7 | 0.0 ± 0.0 |
| (*Z*)-β-ocimene | 0.0 ± 0.0 | 10.2 ± 0.8 | 0.0 ± 0.0 |
| (*E*)-β-ocimene | 0.0 ± 0.0 | 1.1 ± 0.8 | 0.0 ± 0.0 |
| Linalool | 0.0 ± 0.0 | 77.8 ± 4.1 | 0.0 ± 0.0 |
| α-terpineol | 0.0 ± 0.0 | 9.0 ± 1.4 | 0.0 ± 0.0 |
| Geraniol | 0.0 ± 0.0 | 299.8 ± 21.3 | 0.0 ± 0.0 |
| (*E*)-β-farnesene | 0.0 ± 0.0 | 0.0 ± 0.0 | 1.7 ± 0.4 |
| (*E,E*)-α- farnesene (RI=1514.3) † | 0.0 ± 0.0 | 0.0 ± 0.0 | 0.6 ± 0.4 |
| Nerolidol | 0.0 ± 0.0 | 0.0 ± 0.0 | 6.7 ± 2.2 |
| (*Z*,*E*)-farnesol | 0.0 ± 0.0 | 0.0 ± 0.0 | 0.7 ± 0.2 |
| (*E*,*E*)-farnesol | 0.0 ± 0.0 | 0.0 ± 0.0 | 202.2 ± 5.9 |

| **IDS assays** | **Substrates** | | |
| --- | --- | --- | --- |
| **Compound** | **DMAPP + IPP** | **GPP + IPP** | **FPP + IPP** |
| Nerol | 0.0 ± 0.0 | *N/A* | *N/A* |
| Geraniol | 0.0 ± 0.0 | *N/A* | *N/A* |
| (*Z*,*E*)-farnesol | 0.0 ± 0.0 | 0.0 ± 0.0 | *N/A* |
| (*E*,*E*)-farnesol | 0.0 ± 0.0 | 0.0 ± 0.0 | *N/A* |
| Geranylgeraniol | 0.0 ± 0.0 | 0.0 ± 0.0 | 0.0 ± 0.0 |

**Table S56. Enzymatic products detected from TPS and IDS assays with ASR F1 double mutant R81Q/R134C.** Product abundance is shown in ng and standard deviation (±) is shown for three technical replicates. †, putatively identified via comparisons to Wiley Registry/NIST EI mass spectral library entries.

| **TPS assays** | **Substrates** | | |
| --- | --- | --- | --- |
| **Compound** | **DMAPP + IPP** | **GPP + IPP** | **FPP + IPP** |
| β-myrcene | 0.0 ± 0.0 | 14.8 ± 1.6 | 0.0 ± 0.0 |
| Limonene | 0.0 ± 0.0 | 3.9 ± 0.3 | 0.0 ± 0.0 |
| (*Z*)-β-ocimene | 0.0 ± 0.0 | 11.7 ± 0.7 | 0.0 ± 0.0 |
| (*E*)-β-ocimene | 0.0 ± 0.0 | 4.0 ± 0.8 | 0.0 ± 0.0 |
| Linalool | 0.0 ± 0.0 | 73.6 ± 1.7 | 0.0 ± 0.0 |
| α-terpineol | 0.0 ± 0.0 | 8.2 ± 0.1 | 0.0 ± 0.0 |
| Geraniol | 0.0 ± 0.0 | 192.0 ± 1.7 | 0.0 ± 0.0 |
| β-elemene | 0.0 ± 0.0 | 0.0 ± 0.0 | 6.1 ± 0.6 |
| (*E*)-β-farnesene | 0.0 ± 0.0 | 0.0 ± 0.0 | 13.1 ± 1.3 |
| (*E*,*E*)-α-farnesene (RI=1514.3) † | 0.0 ± 0.0 | 0.0 ± 0.0 | 4.0 ± 1.1 |
| Nerolidol | 0.0 ± 0.0 | 0.0 ± 0.0 | 24.3 ± 4.3 |
| (*E*,*E*)-farnesol | 0.0 ± 0.0 | 2.5 ± 0.9 | 448.0 ± 30.2 |

| **IDS assays** | **Substrates** | | |
| --- | --- | --- | --- |
| **Compound** | **DMAPP + IPP** | **GPP + IPP** | **FPP + IPP** |
| Nerol | 0.0 ± 0.0 | *N/A* | *N/A* |
| Geraniol | 0.0 ± 0.0 | *N/A* | *N/A* |
| (*Z*,*E*)-farnesol | 0.0 ± 0.0 | 0.0 ± 0.0 | *N/A* |
| (*E*,*E*)-farnesol | 0.0 ± 0.0 | 0.0 ± 0.0 | *N/A* |
| Geranylgeraniol | 0.0 ± 0.0 | 0.0 ± 0.0 | 0.0 ± 0.0 |

**Table S57. Enzymatic products detected from TPS and IDS assays with ASR G1 triple mutant L127V/E134D/L160M.** Product abundance is shown in ng and standard deviation (±) is shown for three technical replicates.

| **TPS assays** | **Substrates** | | |
| --- | --- | --- | --- |
| **Compound** | **DMAPP + IPP** | **GPP + IPP** | **FPP + IPP** |
| Linalool | 0.0 ± 0.0 | 17.9 ± 0.6 | 0.0 ± 0.0 |
| Geraniol | 0.0 ± 0.0 | 3.8 ± 1.9 | 0.0 ± 0.0 |
| (*E*)-β-farnesene | 0.0 ± 0.0 | 0.6 ± 0.5 | 0.0 ± 0.0 |
| Nerolidol | 0.0 ± 0.0 | 0.0 ± 0.0 | 8.1 ± 2.5 |
| (*E*,*E*)-farnesol | 0.0 ± 0.0 | 0.0 ± 0.0 | 13.3 ± 7.5 |

| **IDS assays** | **Substrates** | | |
| --- | --- | --- | --- |
| **Compound** | **DMAPP + IPP** | **GPP + IPP** | **FPP + IPP** |
| Nerol | 0.0 ± 0.0 | *N/A* | *N/A* |
| Geraniol | 0.0 ± 0.0 | *N/A* | *N/A* |
| (*Z*,*E*)-farnesol | 0.0 ± 0.0 | 0.0 ± 0.0 | *N/A* |
| (*E*,*E*)-farnesol | 0.0 ± 0.0 | 10.3 ± 3.4 | *N/A* |
| Geranylgeraniol | 0.0 ± 0.0 | 0.0 ± 0.0 | 1.5 ± 0.5 |

**Table S58. Enzymatic products detected from TPS and IDS assays with ASR G1 mutant L127V.** Product abundance is shown in ng and standard deviation (±) is shown for three technical replicates. [†], putatively identified via comparisons to Wiley Registry/NIST EI mass spectral library entries.

| **TPS assays** | **Substrates** | | |
| --- | --- | --- | --- |
| **Compound** | **DMAPP + IPP** | **GPP + IPP** | **FPP + IPP** |
| β-myrcene | 0.0 ± 0.0 | 3.0 ± 0.6 | 0.0 ± 0.0 |
| (*E*)-β-ocimene | 0.0 ± 0.0 | 1.7 ± 0.2 | 0.0 ± 0.0 |
| Linalool | 0.0 ± 0.0 | 51.8 ± 7.8 | 0.0 ± 0.0 |
| Geraniol | 0.0 ± 0.0 | 15.5 ± 5.5 | 0.0 ± 0.0 |
| (*E*)-β-farnesene | 0.0 ± 0.0 | 0.0 ± 0.0 | 2.2 ± 0.4 |
| (*Z*,*E*)-α-farnesene (RI=1499.4) [†] | 0.0 ± 0.0 | 0.0 ± 0.0 | 4.6 ± 0.5 |
| (*E*,*E*)-α-farnesene (RI=1514.3) [†] | 0.0 ± 0.0 | 0.0 ± 0.0 | 0.8 ± 1.0 |
| Nerolidol | 0.0 ± 0.0 | 0.0 ± 0.0 | 109.5 ± 6.0 |
| (*E*,*E*)-farnesol | 0.0 ± 0.0 | 0.0 ± 0.0 | 12.1 ± 4.8 |

| **IDS assays** | **Substrates** | | |
| --- | --- | --- | --- |
| **Compound** | **DMAPP + IPP** | **GPP + IPP** | **FPP + IPP** |
| Nerol | 0.0 ± 0.0 | *N/A* | *N/A* |
| Geraniol | 0.0 ± 0.0 | *N/A* | *N/A* |
| (*Z*,*E*)-farnesol | 0.0 ± 0.0 | 0.0 ± 0.0 | *N/A* |
| (*E*,*E*)-farnesol | 0.0 ± 0.0 | 0.0 ± 0.0 | *N/A* |
| Geranylgeraniol | 0.0 ± 0.0 | 10.7 ± 3.1 | 17.6 ± 4.6 |

**Table S59. Enzymatic products detected from TPS and IDS assays with ASR G1 mutant E134D.** Product abundance is shown in ng and standard deviation (±) is shown for three technical replicates.

| **TPS assays** | **Substrates** | | |
|---|---|---|---|
| **Compound** | **DMAPP + IPP** | **GPP + IPP** | **FPP + IPP** |
| Linalool | 0.0 ± 0.0 | 19.8 ± 0.8 | 0.0 ± 0.0 |
| Geraniol | 0.0 ± 0.0 | 2.5 ± 3.5 | 0.0 ± 0.0 |
| (*E*,*E*)-farnesol | 0.0 ± 0.0 | 0.0 ± 0.0 | 1.6 ± 1.3 |

| **IDS assays** | **Substrates** | | |
|---|---|---|---|
| **Compound** | **DMAPP + IPP** | **GPP + IPP** | **FPP + IPP** |
| Nerol | 0.0 ± 0.0 | *N/A* | *N/A* |
| Geraniol | 0.2 ± 0.3 | *N/A* | *N/A* |
| (*Z*,*E*)-farnesol | 0.0 ± 0.0 | 0.0 ± 0.0 | *N/A* |
| (*E*,*E*)-farnesol | 0.0 ± 0.0 | 0.0 ± 0.0 | *N/A* |
| Geranylgeraniol | 0.0 ± 0.0 | 8.6 ± 2.7 | 10.0 ± 2.9 |

**Table S60. Enzymatic products detected from TPS and IDS assays with ASR G1 mutant L160M.** Product abundance is shown in ng and standard deviation (±) is shown for three technical replicates.

| **TPS assays** | **Substrates** | | |
| --- | --- | --- | --- |
| **Compound** | **DMAPP + IPP** | **GPP + IPP** | **FPP + IPP** |
| (*E*)-β-ocimene | 0.0 ± 0.0 | 1.7 ± 0.6 | 0.0 ± 0.0 |
| Linalool | 0.0 ± 0.0 | 28.3 ± 3.0 | 0.0 ± 0.0 |
| Geraniol | 0.0 ± 0.0 | 14.9 ± 10.1 | 0.0 ± 0.0 |
| Nerolidol | 0.0 ± 0.0 | 3.3 ± 1.7 | 4.6 ± 3.6 |
| (*E*,*E*)-farnesol | 0.0 ± 0.0 | 1.8 ± 1.5 | 8.6 ± 7.6 |
| Geranylgeraniol | 0.0 ± 0.0 | 4.3 ± 3.1 | 0.0 ± 0.0 |

| **IDS assays** | **Substrates** | | |
| --- | --- | --- | --- |
| **Compound** | **DMAPP + IPP** | **GPP + IPP** | **FPP + IPP** |
| Nerol | 0.0 ± 0.0 | *N/A* | *N/A* |
| Geraniol | 0.0 ± 0.0 | *N/A* | *N/A* |
| (*Z*,*E*)-farnesol | 0.0 ± 0.0 | 0.0 ± 0.0 | *N/A* |
| (*E*,*E*)-farnesol | 0.0 ± 0.0 | 3.3 ± 3.8 | *N/A* |
| Geranylgeraniol | 0.0 ± 0.0 | 10.9 ± 8.4 | 21.0 ± 8.3 |

**Table S61. Genbank accessions for additional protein sequences used in Figure S2 phylogenies.**

| Phylogeny | Order | Species | Genbank protein accession |
|---|---|---|---|
| FPPS | Primates | *Homo sapiens* | NP_001129293.1 |
| FPPS | Coleoptera | *Anthonomus grandis* | AAX78434.1 |
| FPPS | Coleoptera | *Dalotia coriaria* | XP_065169091.1 |
| FPPS | Coleoptera | *Dendroctonus ponderosae* | AFI45068.1 |
| FPPS | Coleoptera | *Ips pini* | AAX55631.1 |
| FPPS | Coleoptera | *Ips pini* | AAX55632.1 |
| FPPS | Coleoptera | *Phyllotreta armoraciae* | ALL35401 |
| FPPS | Coleoptera | *Phyllotreta armoraciae* | ALL35404 |
| FPPS | Coleoptera | *Phyllotreta armoraciae* | ALL35407 |
| FPPS | Coleoptera | *Phyllotreta armoraciae* | ALL35412 |
| FPPS | Coleoptera | *Phyllotreta armoraciae* | ALL35415 |
| FPPS | Coleoptera | *Phyllotreta armoraciae* | ALL35418 |
| FPPS | Coleoptera | *Phyllotreta armoraciae* | ALL35421 |
| FPPS | Coleoptera | *Phyllotreta armoraciae* | ALL35424 |
| FPPS | Coleoptera | *Phyllotreta striolata* | ALL35400.1 |
| FPPS | Coleoptera | *Phyllotreta striolata* | ALL35403.1 |
| FPPS | Coleoptera | *Phyllotreta striolata* | ALL35411.1 |
| FPPS | Coleoptera | *Phyllotreta striolata* | ALL35414.1 |
| FPPS | Coleoptera | *Phyllotreta striolata* | ALL35417.1 |
| FPPS | Coleoptera | *Phyllotreta striolata* | ALL35406.1 |
| FPPS | Coleoptera | *Phyllotreta striolata* | ALL35420.1 |
| FPPS | Coleoptera | *Phyllotreta striolata* | ALL35423.1 |
| FPPS | Coleoptera | *Psylliodes chrysocephala* | ALL35402 |
| FPPS | Coleoptera | *Psylliodes chrysocephala* | ALL35405 |
| FPPS | Coleoptera | *Psylliodes chrysocephala* | ALL35408 |
| FPPS | Coleoptera | *Psylliodes chrysocephala* | ALL35413 |
| FPPS | Coleoptera | *Psylliodes chrysocephala* | ALL35416 |
| FPPS | Coleoptera | *Psylliodes chrysocephala* | ALL35419 |
| FPPS | Coleoptera | *Psylliodes chrysocephala* | ALL35422 |
| FPPS | Coleoptera | *Tribolium castaneum* | NP_001164089.1 |
| FPPS | Diptera | *Aedes aegypti* | XP_001663796.1 |
| FPPS | Diptera | *Aedes albopictus* | XP_062708021.1 |
| FPPS | Diptera | *Anopheles gambiae* | XP_308653.5 |
| FPPS | Diptera | *Drosophila melanogaster* | AAF58670.1 |
| FPPS | Diptera | *Lutzomyia longipalpis* | XP_055677521.1 |
| FPPS | Diptera | *Lutzomyia longipalpis* | XP_055691875.1 |

| | | | |
|---|---|---|---|
| FPPS | Diptera | *Phlebotomus argentipes* | XP_059619924.1 |
| FPPS | Diptera | *Phlebotomus argentipes* | XP_059622877.1 |
| FPPS | Diptera | *Phlebotomus papatasi* | XP_055716295.1 |
| FPPS | Diptera | *Phlebotomus papatasi* | XP_055701857.1 |
| FPPS | Hemiptera | *Acyrthosiphon pisum* | NP_001119633.3 |
| FPPS | Hemiptera | *Apolygus lucorum* | KAF6216198.1 |
| FPPS | Hemiptera | *Apolygus lucorum* | KAF6206840.1 |
| FPPS | Hemiptera | *Bemisia tabaci* | XP_018908377.2 |
| FPPS | Hemiptera | *Bemisia tabaci* | XP_018909103.1 |
| FPPS | Hemiptera | *Cimex lectularius* | XP_014243529.1 |
| FPPS | Hemiptera | *Empoasca onukii* | QAX24806.1 |
| FPPS | Hemiptera | *Empoasca onukii* | QAX24807.1 |
| FPPS | Hemiptera | *Halyomorpha halys* | QBA82489.1 |
| FPPS | Hemiptera | *Halyomorpha halys* | QBK50746.1 |
| FPPS | Hemiptera | *Halyomorpha halys* | QBA82488.1 |
| FPPS | Hemiptera | *Murgantia histrionica* | AVZ23978.1 |
| FPPS | Hemiptera | *Murgantia histrionica* | AVZ23977.1 |
| FPPS | Hemiptera | *Myzus persicae* | ABY19312.1 |
| FPPS | Hemiptera | *Myzus persicae* | ABY19313.1 |
| FPPS | Hemiptera | *Nesidiocoris tenuis* | BES90833.1 |
| FPPS | Hemiptera | *Nesidiocoris tenuis* | BES92071.1 |
| FPPS | Hemiptera | *Nesidiocoris tenuis* | BES95116.1 |
| FPPS | Hemiptera | *Nezara viridula* | AYD76070.1 |
| FPPS | Hemiptera | *Nezara viridula* | AYD76069.1 |
| FPPS | Hemiptera | *Nezara viridula* | WBV93233.1 |
| FPPS | Lepidoptera | *Bombyx mori* | NP_001036889.1 |
| FPPS | Lepidoptera | *Bombyx mori* | NP_001093301.1 |
| FPPS | Lepidoptera | *Bombyx mori* | NP_001093302.1 |
| FPPS | Lepidoptera | *Manduca sexta* | XP_030026494.1 |
| FPPS | Lepidoptera | *Manduca sexta* | XP_030026508.2 |
| FPPS | Lepidoptera | *Manduca sexta* | XP_030026507.2 |
| FPPS | Lepidoptera | *Choristoneura fumiferana* | AAY33485.1 |
| FPPS | Lepidoptera | *Choristoneura fumiferana* | AAY33486.1 |
| GGPPS | Primates | *Homo sapiens* | NP_001358406.1 |
| GGPPS | Blattodea | *Blattella germanica* | PSN41558.1 |
| GGPPS | Blattodea | *Cryptotermes secundus* | XP_023718032.1 |
| GGPPS | Blattodea | *Embiratermes neotenicus* | YCJ50548.1 |
| GGPPS | Blattodea | *Embiratermes neotenicus* | YCJ50549.1 |
| GGPPS | Blattodea | *Embiratermes neotenicus* | YCJ50550.1 |

| | | | |
| --- | --- | --- | --- |
| GGPPS | Blattodea | *Embiratermes neotenicus* | YCJ50551.1 |
| GGPPS | Blattodea | *Embiratermes neotenicus* | YCJ50552.1 |
| GGPPS | Blattodea | *Embiratermes neotenicus* | YCJ50553.1 |
| GGPPS | Blattodea | *Embiratermes neotenicus* | YCJ50554.1 |
| GGPPS | Blattodea | *Embiratermes neotenicus* | YCJ50555.1 |
| GGPPS | Blattodea | *Embiratermes neotenicus* | YCJ50556.1 |
| GGPPS | Blattodea | *Embiratermes neotenicus* | YCJ50557.1 |
| GGPPS | Blattodea | *Embiratermes neotenicus* | YCJ50558.1 |
| GGPPS | Blattodea | *Embiratermes neotenicus* | YCJ50559.1 |
| GGPPS | Blattodea | *Embiratermes neotenicus* | YCJ50560.1 |
| GGPPS | Blattodea | *Embiratermes neotenicus* | YCJ50546.1 |
| GGPPS | Blattodea | *Embiratermes neotenicus* | YCJ50547.1 |
| GGPPS | Blattodea | *Nasutitermes takasagoensis* | BAF42690.1 |
| GGPPS | Blattodea | *Nasutitermes takasagoensis* | BAF42692.1 |
| GGPPS | Blattodea | *Nasutitermes takasagoensis* | BAF42693.1 |
| GGPPS | Blattodea | *Nasutitermes takasagoensis* | BBH72802.1 |
| GGPPS | Blattodea | *Nasutitermes takasagoensis* | BBH72803.1 |
| GGPPS | Blattodea | *Nasutitermes takasagoensis* | BBH72805.1 |
| GGPPS | Blattodea | *Nasutitermes takasagoensis* | BBH72804.1 |
| GGPPS | Blattodea | *Periplaneta americana* | XP_069695703.1 |
| GGPPS | Blattodea | *Zootermopsis nevadensis* | XP_021933767.1 |
| GGPPS | Lepidoptera | *Bombyx mori* | XP_004931181.1 |
| GGPPS | Lepidoptera | *Manduca sexta* | XP_030020925.1 |
| GGPPS | Lepidoptera | *Choristoneura fumiferana* | AGW99945.1 |

37. Ômura, H., Yanai, N. & Honda, K. Sexual Dimorphism in Scent Substances and Cuticular Lipids of Adult *Papilio protenor* Butterflies.

38. Honda, K. Volatile constituents of larval osmeterial secretions in *Papilio protenor demetrius*. *Journal of Insect Physiology* **26**, 39–45 (1980).

39. Martínez, L. C. *et al.* Morphology, ultrastructure, and chemical compounds of the osmeterium of *Heraclides thoas* (Lepidoptera: Papilionidae). *Protoplasma* **255**, 1693–1702 (2018).

40. Rocha, J. R. da. Identification, evaluation of activity and synthesis of semiochemicals for agricultural pest controll. (Universidade Federal de Alagoas, Maceió, Brazil, 2021).
